# AMORA: a controlled AI agent for traceable multi-omics analysis

**DOI:** 10.64898/2026.11.29.770075

**Authors:** Xin Lin, Yilin Liu, Xinyue Guo, Haomiao Sun, Huan Peng, Zhenjia Guo, Pengyuan Du, Liyuan Fan, Ziqian Hao

## Abstract

Biomedical applications of natural-language agents require accuracy, reproducibility and traceability. We present the Agent-Mediated Omics Research and Analysis tool (AMORA), a desktop platform integrating controlled agent execution, multi-omics analysis and figure preparation. AMORA maps natural-language requests to predefined analytical functions and records inputs, parameters, intermediate results and outputs for inspection. Among agents evaluated on 154 BixBench questions, AMORA achieved the highest accuracy on answered items. Results were reproducible across runs, environments, models and request formulations. Real-world analyses demonstrated that AMORA could prioritize prognostic candidates across cohorts and integrate multi-omics data. AMORA thus makes reliable, traceable multi-omics analysis more accessible.

## Background

Disease and gene interpretation increasingly begins with large-scale molecular screens. A single study produces ranked candidates from transcriptomic, proteomic, metabolomic or chromatin-accessibility measurements[1–3]. These results often converge on candidate gene lists derived from differential expression analyses, molecular annotations or manual curation. Investigators then retrieve disease-association evidence from resources such as DisGeNET[4], interpret pathways[5–7], and examine interaction networks[8, 9]. and examine interaction networks[10, 11].

Individual analytical steps are well supported, but the overall workflow remains fragmented. iDEP[12] combines differential expression and enrichment analysis, whereas SRplot[13], Hiplot[14], and OmicStudio[15] provide data processing and visualization tools. The Analyst suite[16] and Profiler[17] offer graphical interfaces for multi-omics analysis, and DisGeNET[4] supports structured disease-association queries. Nextflow[18] and Snakemake[19] provide scalable workflow execution and provenance tracking, but generally require command-line expertise and additional resources for biological interpretation. Consequently, gene--disease studies often span separate applications for disease queries, differential analysis, enrichment, network interpretation and figure preparation. Transfers between applications sometimes introduce inconsistent gene symbols, undocumented thresholds, manual filtering and discrepancies between figures and source data. Few environments connect these steps within a single traceable workflow.

Increasing data scale makes this fragmentation increasingly costly. The Molecular Transducers of Physical Activity Consortium (MoTrPAC), for example, integrates nine omics types across 19 tissues and multiple time points[3]. Frameworks such as anvi’o[20]and Omics Notebook[21] coordinate data structures, workflows and reports to support reproducible integration. However, many target-particular modality combinations or require programming expertise, thus requiring accessible workflows linking multi-omics inputs to traceable results and figures.

Large language model (LLM) agents combine natural-language interfaces with reasoning, tool selection and iterative correction[22]. Biomedical agents such as Biomni[23] and BioMedAgent[24] assemble tools, databases and analytical procedures for heterogeneous research tasks. OmicOS[25] focuses on executable omics workflows. Curated collections, including Scientific Agent Skills[26] (K-Dense-AI) and the medical-research-skills[27], package domain procedures into reusable modules.

Such libraries still require an execution environment and provenance records to support reproducibility. LLM sampling often produces different outputs from identical requests, while conversational descriptions alone may not expose the underlying analytical operations. Reliable analysis therefore depends on the model, orchestration environment and available methods. Preparing figures adds further requirements, including consistent styling, editable vector graphics, source data and records linking each output to its analysis.

In this work, we developed Agent-Mediated Omics Research and Analysis tool (AMORA) to integrate bulk and multi-omics gene-disease analysis within a bounded, agent-orchestrated environment.

AMORA connects disease-association retrieval, differential expression analysis, enrichment analysis, network interpretation and figure preparation, supported by curated skills and execution records. We evaluated analytical concordance against stepwise R analyses, task performance against other agents, and reproducibility across repeated runs and LLMs. We then assessed question-level performance on a defined subset of BixBench[28]. Applications to independent lung adenocarcinoma (LUAD) cohorts and MoTrPAC datasets[3] illustrate how the platform supports biological interpretation. These evaluations establish the research scope of AMORA and illustrate that AMORA is a powerful research tool for multi-omics analysis.

## Results

### AMORA links requests to traceable analytical workflows

AMORA combines an analysis engine, a controlled AI agent layer, visualization and PDF editing, file caching, logging and multi-format export. The agent maps natural-language requests to predefined operations for disease-gene evidence retrieval, differential analysis, pathway enrichment, result-level multi-omics integration and figure generation without unrestricted analytical code. Analytical procedures and software dependencies are described in Methods and Additional file 1, Table S1.

AMORA supports quantitative proteomics and post-translational modification (PTM) analyses, including phosphorylation, acetylation and ubiquitination. Supported modules also include RNA sequencing, ATAC-seq chromatin-accessibility measurements, and targeted or untargeted metabolomics. Integration functions cover ATAC-seq and RNA-seq regulatory networks, protein-PTM pathway analysis and pathway relationships across transcriptomic, proteomic and metabolomic results. Within these modules, AMORA analyses quantitative matrices and provides functional enrichment and other downstream tasks. The agent invokes the predefined functions available through the graphical interface, without developing new statistical methods during execution. Unsupported requests return a scope warning, and ambiguous or consequential settings require user confirmation. Project-specific conversation windows display plans and tool status, allowing researchers to inspect progress and provide further instructions. After each run, AMORA organizes inputs, result tables, figures, parameters, reports and execution logs in a local folder, and converts them to permanent project files (Fig. 1 and Additional file 1, Table S2). Each displayed result is thereby linked to its source file and recorded settings. Researchers remain responsible for assessing parameter choices and interpreting the biological results.

**Fig. 1:**
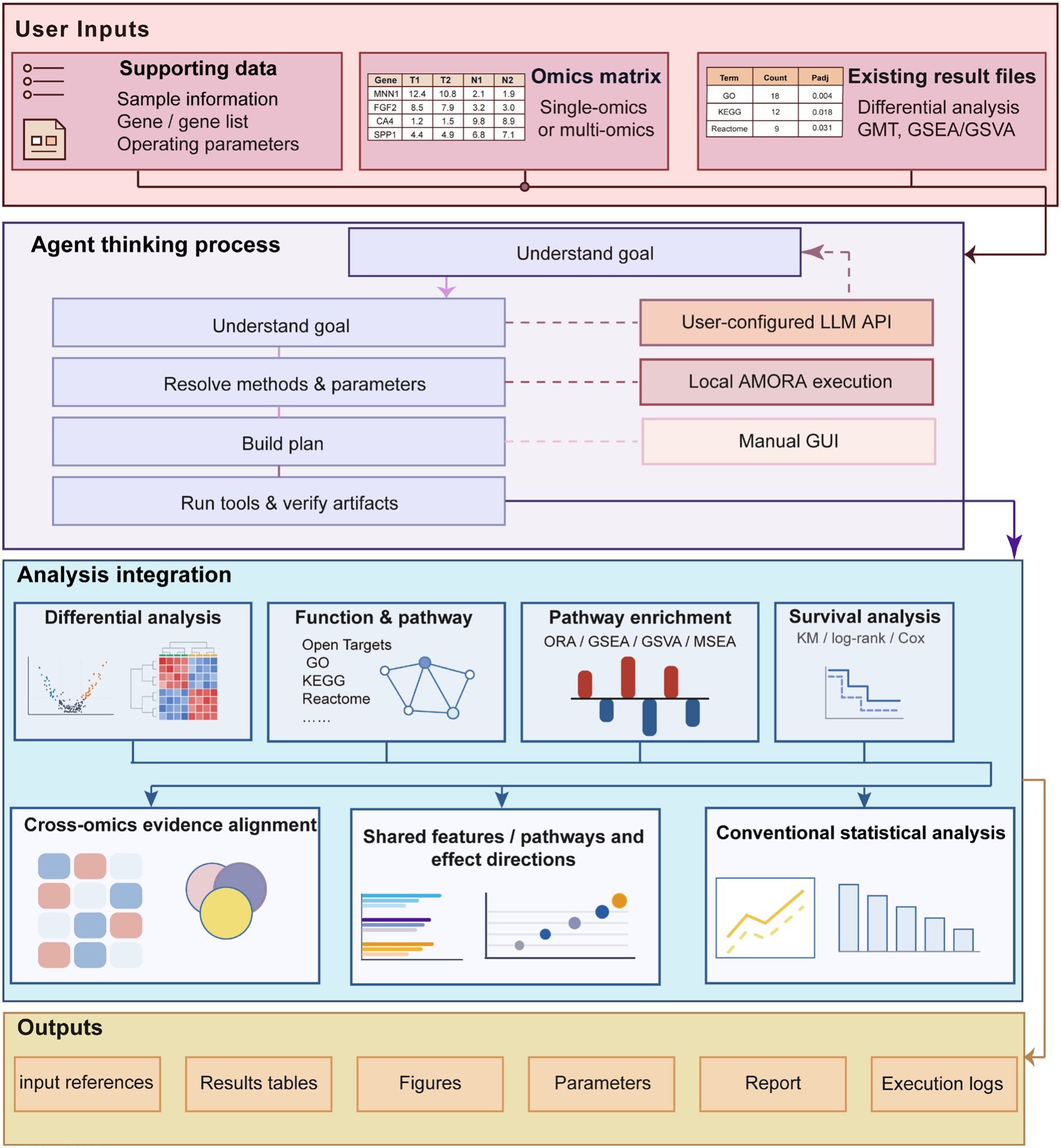
Controlled AI Agent architecture and traceable workflow of AMORA. Schematic overview of the end-to-end pipeline from user input to reproducible output. The upper panel shows three input types: disease or gene queries, single- or multi-omics data matrices, and pathways or prior result files. The middle panel depicts the controlled local AI Agent, the Agent maps natural language requests to predefined functional modules. Including, disease-gene queries, omics data analysis, pathway and disease context integration, visualization, and reporting, also records tool calls, input files, analysis parameters, output files, and execution logs, with manual review retained at critical steps. The lower panel shows outputs including result tables, candidate prioritizations, figures, and reports. The provenance layer sequentially archives inputs, fixed parameters, intermediate files, audit logs, manual review records, and reusable results.

The main page of the software links analytical outputs to figures (Additional file 1, Fig. S1a). In the same window, an agent dialogue interface converts natural language requests into predefined analytical operations under user supervision and returns the resulting tables and figures to a shared workspace (Additional file 1, Fig. S1b). Figures derived from result tables are cached and linked to their source analyses, with immediate preview of adjustments to labels, dimensions, colors and other graphical elements (Additional file 1, Fig. S1c). The Figure Composer arranges cached panels on a configurable grid and supports edits to panel labels, titles, positions, margins, scale and cropping; its integrated PDF editor allows text and color changes at the element level while preserving vector content (Additional file 1, Fig. S1d). Outputs can be exported as vector PDFs or high resolution raster images, linking natural language requests to analyses and figure preparation in a traceable workflow under user supervision.

### Analytical concordance with stepwise R workflows

To assess AMORA’s analytical accuracy, we compared its outputs with those obtained from stepwise R analyses under matched inputs and settings. We first analyzed GSE31210, a public LUAD microarray dataset comprising 226 tumor and 20 normal tissue samples. Differential expression, representative-gene survival analyses, pathway enrichment and Gene Ontology (GO) enrichment were completed in AMORA with their associated visualizations. At |log2FC| > 1 and adjusted *P* < 0.05, the analysis identified 1,873 differentially expressed genes, comprising 1,061 upregulated and 812 downregulated genes (Additional file 1, Fig. S2a-d). Exploratory Kaplan-Meier curves were generated for representative genes (Additional file 1, Fig. S2e, f). The candidate genes included functions related to extracellular-matrix organization, vascular biology and tissue structure, providing context for the LUAD expression patterns[29]. Enrichment analysis highlighted the cell cycle among KEGG pathways and several GO functional categories (Additional file 1, Fig. S2g, h). These patterns were consistent with proliferation and tissue remodeling in lung adenocarcinoma.

Under matched inputs and settings, differential-expression, Kaplan-Meier and enrichment outputs showed close agreement with the stepwise analyses (Additional file 2). Agreement was assessed at the level of analytical results, rather than inferred from the similarity of the displayed figures. Nine additional analytical inputs extended this comparison to ten dataset-layer analyses. Overall concordance was comparable high, although the limma-style implementation produced small differences for genes near the significance threshold, as described in Methods. The scripts, packages and corresponding results are provided in Additional file 2. Together, these comparisons confirm that AMORA integrates multiple analyses while maintaining close agreement with stepwise execution across the tested datasets under matched conditions.

### Reproducibility across runs and language models

AMORA produced highly reproducible analytical results across repeated runs and different language models under fixed computational conditions. We next evaluated task performance and reproducibility across repeated runs and LLMs. AMORA was compared with BioClaw[30], BioMedAgent[24], K-Dense-AI[26], medical-research-skills[27], OmicOS[25] and Biomni[23] (Additional file 1, Table S3). Hardware, prompts and task inputs were held constant, and no runtime limit was imposed. Under controlled conditions, the same computational workflow, including differential expression analysis of the GSE31210 dataset followed by functional enrichment analysis, was repeated 20 times on a single workstation (PC1). Two models, DeepSeek-v4-Pro and GPT-5.6 Sol, were evaluated, with each model executed 10 times. Mean AMORA runtimes were 4 min 29 s and 4 min 10 s, respectively, and were the shortest among the tested implementations (Fig. 2a). Pairwise comparisons of all AMORA runs returned identical sets of significant genes, enriched KEGG pathways and enriched GO terms, together with the expected output components (Fig. 2b). A file-level SHA-256 checksums comparison was conducted for the 4,540 output files generated from the 20 runs of AMORA (Additional file 3), demonstrating that the analytical content was identical across all runs and both LLMs under the fixed environment. Residual byte-level hash differences concerned run records, row ordering and graphical presentation and did not involve any analytical content. Thus, LLM variation did not change the analytical outputs of AMORA under these fixed conditions. Run-level results were provided in Additional file 3.

**Fig. 2:**
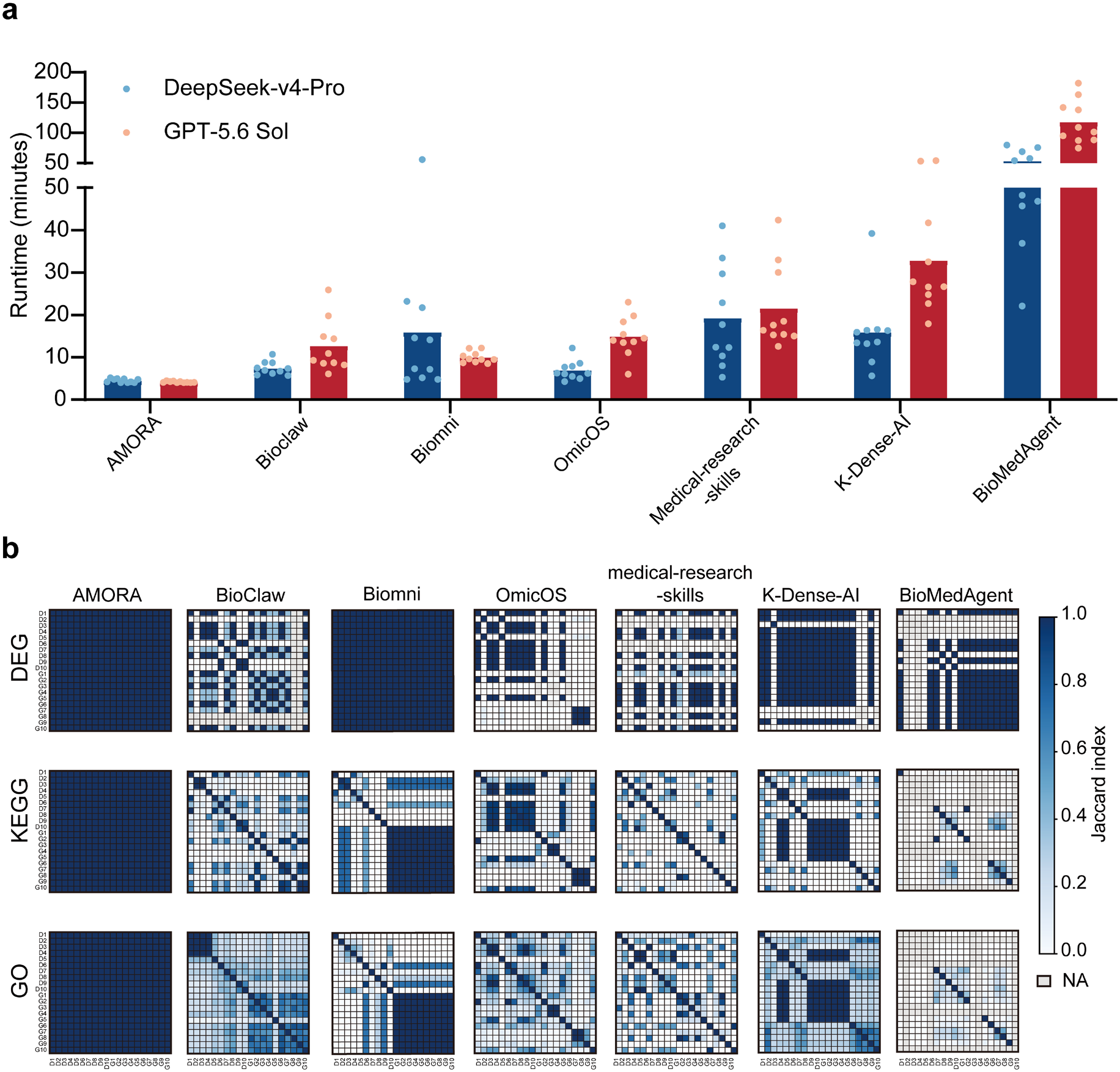
Reproducibility and runtime of the AMORA workflow. **a.** Running time of AMORA (DeepSeek-v4-Pro and GPT-5.6 Sol) and the compared biomedical agents on the same task under identical hardware conditions. **b.** On the GSE31210 dataset, twenty repeated runs with fixed inputs and analysis parameters (ten runs per model) showed that the consistency of AMORA outputs was reflected in the overlap of significantly differentially expressed gene sets (DEG), enriched KEGG pathways (KEGG), and enriched GO terms (GO) across runs. The Jaccard index scoring criteria are detailed in Additional file 3, where NA indicates missing data, 1.0 indicates completely identical results, and 0 indicates inconsistent results. D1-D10 represent the results of ten runs using the DeepSeek-v4-Pro model, and G1-G10 represent the results of ten runs using GPT-5.6 Sol.

### High accuracy on answered BixBench questions

Stability under repeated execution does not guarantee accuracy across heterogeneous analytical tasks. We therefore evaluated BixBench v1.5[28], which organizes computational biology questions into capsules containing input data, expert-annotated notebooks and reference results. The evaluation comprised 205 questions in 54 capsules, assigned to seven categories: differential expression (66), phylogenetics and evolution (51), statistical modelling and integration (23), genomics and variation (22), imaging (21), epigenomics (12) and functional genomics (10). Because the phylogenetics and evolution capsules requiring specialized workflows outside the scope of those AMORA was designed to execute, the primary comparison excluded the 51 questions in this category, leaving 154 questions across six categories (Fig. 3a and Additional file 4). All benchmark runs, including AMORA, the five biomedical agent implementations and the GPT-5.6 Sol baseline, were executed on the same workstation (PC1) under comparable hardware conditions, so that differences in accuracy and runtime could be attributed to the evaluated systems rather than to hardware variation.

**Fig. 3:**
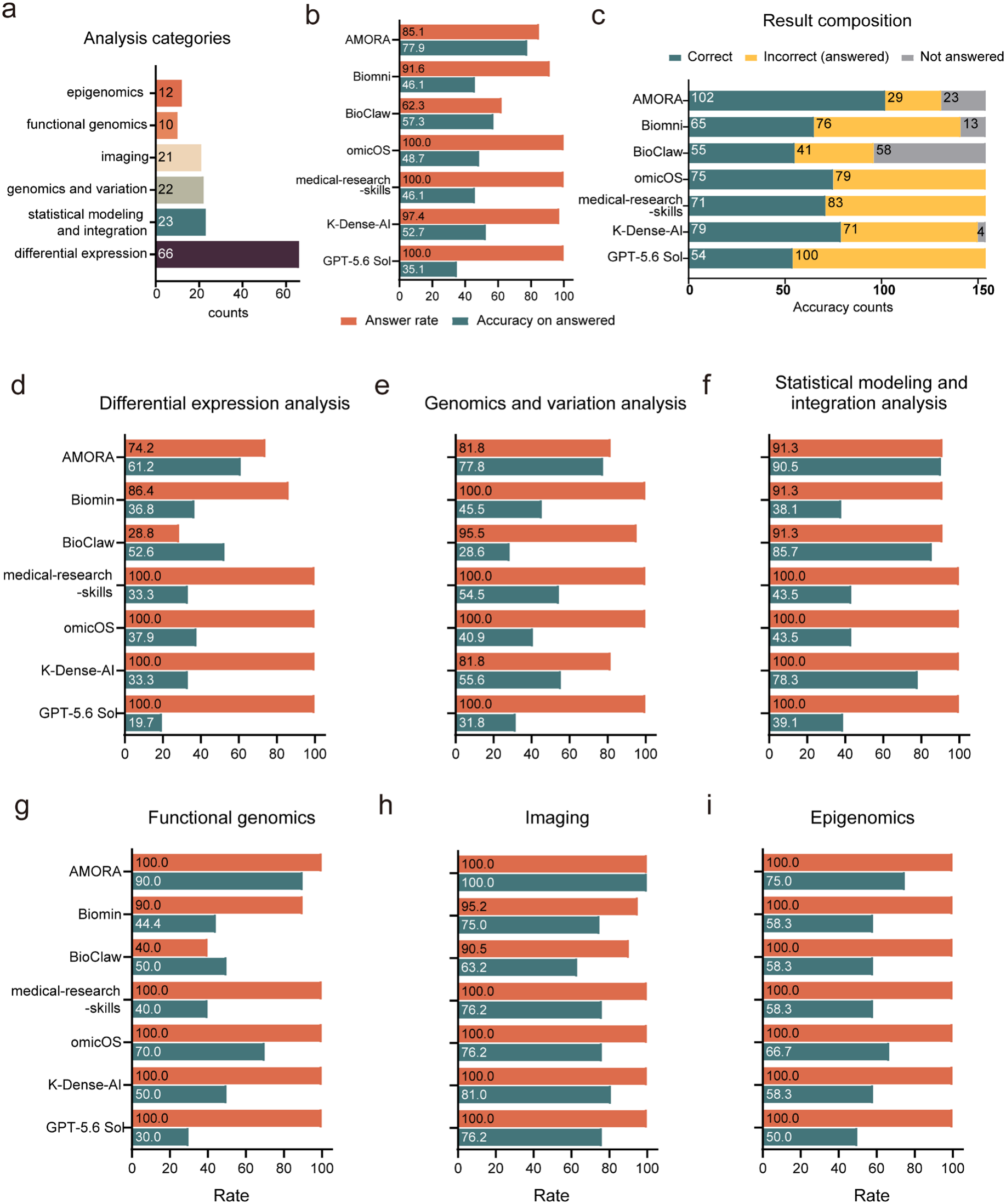
Answer coverage and accuracy on BixBench. **a.** Distribution of all 154 questions in BixBench v1.5[28] across six mutually exclusive analysis categories. The number of questions in each category is shown in the figure. **b.** Answer rate and accuracy of AMORA and the compared implementations, including GPT-5.6 Sol executed directly as an independent agent, on all 154 questions. **c.** The number of correct answers, incorrect answers, and unanswered questions among 154 questions. **d - i.** Answer rate and accuracy rate of each analysis category. All results shown in this figure were obtained on PC1.

AMORA answered 131 of the 154 questions, of which 102 were correct. These counts correspond to 85.1% coverage and 77.9% accuracy on answered questions (Fig. 3b), as well as 66.2% accuracy across the full 154-question subset. AMORA provided the largest number of correct answers (Fig. 3c) and the highest accuracy on answered questions (Fig. 3b, c) among the compared implementations. Coverage was not the highest, as AMORA left some questions unanswered that other implementations attempted. Performance varied across task categories (Fig. 3d-i and Additional file 1, Fig. S3a-f). Per-question results are provided in Additional file 4.

To assess model dependence, we also evaluated AMORA built on DeepSeek-v4-Pro, GPT-6 Sol and GPT-6.3 Astra, together with direct execution in Codex using the same models, on the same 154-question subset. Direct execution in Codex answered 107 of the 154 questions with 59 correct answers using GPT-6 Sol, compared with 154 questions with 54 correct answers using GPT-5.6 Sol; the GPT-6 Sol baseline thus yielded more correct answers and a higher accuracy on answered questions despite its lower coverage. Direct execution with GPT-6.3 Astra further increased the number of correct answers to 67, exceeding both earlier models (Additional file 1, Fig. S4). By contrast, the AMORA configurations built on DeepSeek-v4-Pro, GPT-6 Sol and GPT-6.3 Astra reproduced the analytical results obtained with GPT-5.6 Sol across all 154 questions (Additional file 5), suggesting that AMORA maintains analytical accuracy across the evaluated models. This robustness allows users to select lower-cost models instead of flagship alternatives and reduce inference costs, while also ensuring higher accuracy than native GPT models.

We next investigated why AMORA produced incorrect or unanswered responses. We applied predefined attribution rules to all failed and unanswered AMORA questions. These rules are implemented in the script bixbench_attribution.r, which, together with the Bixbench question detail table (Bixbench_Question_Details.csv), is provided in Additional file 5. The 66 differential-expression questions, a core platform use case, accounted for the largest share (36 of 51). The analysis identified several sources of disagreement with the reference answers. For bix-30-q1, the reference workflow excluded samples p3 and c18, and this preprocessing step was not specified in the question. After reproducing the exclusion, AMORA recovered the reference answer. For bix-26-q2 questions, requested bacterial KEGG annotations were not available in default pathway resources of AMORA, which cover human, mouse and rat. External pathway resources can be imported into AMORA, but this step was not a part of the evaluated default configuration. After adding requested bacterial KEGG annotations, AMORA also recovered the reference answer. Other discrepancies arose from pathway-database version mismatches: the reference workflows used gene-set releases such as Reactome_2022 and GO_Biological_Process_2021, whereas the releases bundled with AMORA differ, and the questions did not specify which release was expected. Using the corresponding release version of data, we obtained the correct answer. For bix-13, R execution matched the reference result, whereas the Python implementation used by AMORA produced a bit different results. Implemented import workflow of AMORA could not process the RDS inputs required for bix-46, and the six bix-61 questions required external sequencing tools outside AMORA’s supported scope. Of the 52 failed or unanswered questions, 38 stemmed from benchmark limitations, including unspecified preprocessing steps, undocumented tool and database versions (for example, pathway-database release mismatches), inconsistent tool selection and question definitions that left preprocessing or grouping ambiguous.

Eight from AMORA’s own reasoning or capability gaps, such as pausing for user confirmation of the grouping information in bix-7-q1, where the grouping metadata file was too complex to identify which control group to use, and being unable to execute the non-standard bootstrap-consensus train/test split requested by bix-27-q2, and six from out-of-scope external tools, disputed reference answers were verified by inspecting the corresponding reference notebooks provided with BixBench[28]. The attribution records are included in the question detail table in Additional file 5.

Overall, AMORA achieved the highest accuracy on answered questions and the largest number of correct answers among the evaluated agents on questions within its supported scope.

### Analytical consistency across hardware, LLM and request wording

To verify whether the preceding results depended on the computing environment or the operator, AMORA was evaluated by three independent workstation (PC1-PC3) each with a different hardware configuration (Additional file 5). Four language models (GPT-5.6 Sol, GPT-6 Sol, GPT-6.3 Astra and DeepSeek v4 pro) were used. All runs returned identical scoring verdicts, with 131 answered questions and 102 correct answers. Numerical answers were identical across workstations for 127 of the 131 answered questions. The four exceptions were differentially expressed gene count questions in capsule bix-3, with answers such as 833, 843 and 841 differing by at most ten genes, approximately 1%. Across different CPU models, small numerical differences can alter the classification of genes near statistical thresholds. Floating-point evaluation during dispersion estimation is one plausible explanation. Matrix multiplication and dot products depend on summation order, which can vary with thread count and CPU-specific BLAS kernels, and near a numerical decision boundary such differences may affect the selected dispersion estimate and propagate to downstream statistics. Pinning the thread count and the BLAS implementation may improve numerical consistency. We therefore assessed concordance at the level of analytical conclusions rather than bitwise ident. All values remained within the reference intervals, so the scoring verdicts were unaffected (Additional file 5). We next tested two additional workstations, PC4 and PC5, whose hardware configurations matched that of PC1, and their outputs were bitwise-identical to those of PC1. By contrast, direct execution in Codex was unstable across runs: repeating GPT-5.6 Sol, GPT-6 Sol and GPT-6.3 Astra with three accounts (one run each, six runs in total) yielded different numbers of answered and correctly answered questions, and the answered question identifiers differed across runs (Additional file 6).

To extend this comparison beyond BixBench, we additionally analyzed three bulk RNA-seq count-matrix datasets (GSE138202, GSE196006 and GSE10799) on PC1-PC3 using the AMORA DESeq2 workflow and compared the outputs across workstations. Both the number and the identity of differentially expressed genes were identical across workstations; the maximum absolute differences were 1.8 × 10^-9^ for |log2FC|, 1.2 × 10^-9^ for unadjusted *P* values and 4.4 × 10^-6^ for adjusted *P* values (Additional file 7). Five microarray datasets (GSE30784, GSE18842, GSE31210, GSE33356 and GSE50081) were analyzed with a limma-style workflow implemented in Python within AMORA. Across workstations, the maximum absolute gene-level differences were 5.3 × 10^-^¹⁵ for |log2FC|, 1.9 × 10^-15^ for adjusted *P* values and 5.6 × 10^-16^ for unadjusted *P* values, and median differences did not exceed 10⁻¹⁶, the level of machine precision (Additional file 7). The contrast between the two workflows was consistent with the mechanism proposed above, the iterative dispersion estimation in DESeq2 amplifies BLAS-level rounding differences, whereas the closed-form linear models in the limma-style workflow confined them to machine precision. These results supported the numerical stability of both workflows across the tested datasets and computing environments.

In real-world research collaborations, different users may express the same analytical results in different ways. We next examined whether equivalent requests yielded stable results when phrased differently. Five tasks were selected, three BixBench differential-expression questions and complete differential-expression, and enrichment workflows applied to GSE31210 and to the same dataset provided as a count matrix (labelled 31210count, following the study-wide naming convention). Five tasks were run three times by three operators, with each operator independently using a semantically equivalent but different worded formulation. AMORA automatically routed the processed microarray signals of GSE31210 to the limma-style module and the count-matrix input 31210count to the DESeq2 workflow (Methods). For each task, the three formulations produced identical differential-expression and pathway-enrichment results (Additional file 8), although the answers were different when the requested deliverable differed: one formulation asked for the complete workflow, another only for the most significant pathway. AMORA thus performed the same underlying analysis in both cases and reported the result with each request specified. These findings indicate that AMORA is robust to wording variation across data types and workflow, users obtained consistent analytical results from semantically equivalent requests, whether processing microarray signals or count matrices. This suggests that AMORA responds to analytical meaning rather than wording, without requiring specific prompting conventions. Combined with its traceable and reproducible design, this robustness lowers the barrier to use AMORA and reduces communication costs in collaborative research.

### Multi-cohort integration prioritizes MCM4 in LUAD

To evaluate whether AMORA can integrate evidence across multiple datasets from different sources, we applied it to four LUAD discovery cohorts: TCGA-LUAD, GSE31210, GSE30219 and GSE75037. The analysis proceeded in four steps: cohort-specific differential expression, meta-analysis, pathway enrichment and multi-cohort candidate filter (Fig. 4a; Methods).

**Fig. 4:**
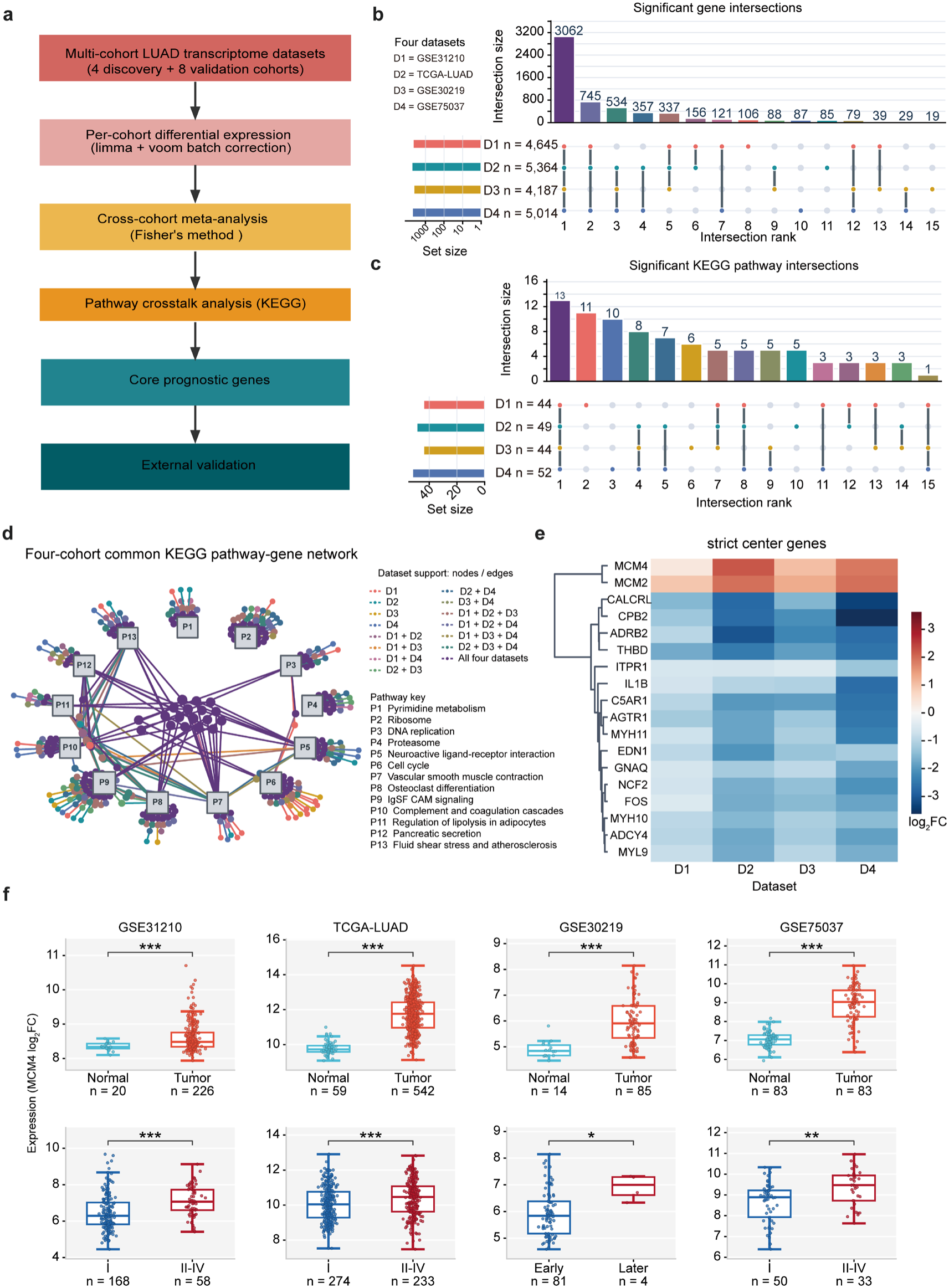
Reproducible prognostic candidate based on integrated multi-cohort LUAD transcriptome data. **a.** A schematic diagram of the AMORA multi-cohort analysis process, covering data type identification, differential expression analysis of each cohort, meta-analysis, pathway intersection analysis, prioritization of candidate genes, and clinical validation. **b.** An UpSet diagram of differentially expressed genes in four LUAD cohorts (GSE31210, TCGA-LUAD, GSE30219, and GSE75037), showing the number of common genes in the intersection of each cohort. **c.** An UpSet diagram of enriched pathways in the four cohorts, demonstrating the intersection of pathways between the cohorts. **d.** The intersection of genes included in the shared pathways. **e.** 18 candidate genes prioritized based on multiple pathway intersection. **f.** The above shows the differential expression of MCM4 between tumor tissues and normal tissues in four datasets, the below presents the differential expression of MCM4 in tumor samples from different clinical stages within the same dataset. \**P* < 0.05, \*\**P* < 0.01, \*\*\**P* < 0.001, the *P* value is calculated through the Mann-Whitney U test.

Tumor and normal tissues were compared within each cohort using the limma-style workflow (Fig. 4a). Genes were retained for cross-cohort integration only when they were commonly expressed, showed concordant up- or down-regulation, and had significant adjusted P values in all four cohorts; 3,062 genes satisfied these criteria (Fig. 4b). P values were combined across cohorts using Fisher’s method (Methods). The combined ranking was then subjected to KEGG-focused preranked GSEA, 13 pathways were enriched with significant *P* values and consistent directions in all four discovery cohorts (FDR < 0.05; Fig. 4c). Genes significant in multiple of these pathways were nominated as candidates, giving 18 genes (Fig. 4d, e). These candidates were screened against three criteria: tumor upregulation, stage association (stage I versus stage ≥ II) and survival association. MCM4 was the only candidate satisfying the combined criteria across the four discovery cohorts (Additional file 9). It was consistently upregulated in tumors, expressed at higher levels in advanced-stage tumors and associated with poorer survival.

MCM4 encodes a subunit of the MCM replicative helicase and belongs to the E2F-regulated DNA replication program, consistent with the proliferation-related pathways identified here. We next examined MCM4 in eight additional validation cohorts (12 cohorts in total), some of which lacked normal controls or clinical annotations (Additional file 9). MCM4 was upregulated in tumors in all eight cohorts with tumor-normal comparisons (four discovery and four validation cohorts) (Fig. 4f and Additional file 1, Fig. S5a). Among the nine cohorts with staging information (four discovery and five validation cohorts), MCM4 expression was higher in advanced-stage tumors (stage ≥ II versus stage I) in all eight (Mann-Whitney U test, Additional file 1, Fig. S5b). Survival associations were cohort-dependent: Kaplan-Meier analyses with median expression split showed significant separation in six of the nine cohorts with survival data, whereas GSE19188, GSE68571 and CPTAC RNA did not show significant separation (Additional file 1, Fig. S6).

Across the 12 cohorts, MCM4 showed the most consistent behavior among the 18 prioritized candidates: tumor upregulation in all eight cohorts with normal tissue, advanced-stage enrichment in all nine cohorts with staging information, and survival separation in six of nine cohorts with survival data. Because prognostic markers identified in a single cohort often fail to replicate, the multi-cohort integration layer of AMORA was designed to demand cross-cohort concordance before nominating candidates; MCM4 met this demand. These findings support further investigation of MCM4 as a replicable LUAD prognostic candidate, including experimental evaluation of its role in disease progression. The analysis also illustrates how AMORA consolidated evidence from multiple cohorts and molecular layers to prioritize prognostic candidates for biological and clinical validation.

### Multi-omics integration and focused gene set analysis

Endurance exercise induces coordinated molecular adaptations across organs, tissues and training durations. To evaluate whether AMORA supports such complex designs, we applied it to the MoTrPAC rat endurance-exercise resource [3], covering eight of its nine assay types (transcriptomics, proteomics, phosphoproteomics, ubiquitylation, acetylation, ATAC-seq, metabolomics, immunoassays) across four training durations (1, 2, 4 and 8 weeks); DNA methylation was excluded (Methods). Because the resource used independent hypothesis weighting (IHW), we reimplemented the published pipeline in AMORA and, in parallel, ran the native Benjamini-Hochberg (BH) workflow of AMORA (Additional file 10).

The reimplemented pipeline reproduced the published training-response counts (33,611 versus 33,909 significant features across 81 tissues × assay cells; ρ = 0.994), with 92.4% feature-level Jaccard concordance, and a 19-tissue RNA recount gave 18,899 of 18,901 reported genes (Jaccard 97.9%). Native BH branch of AMORA made 26.4% fewer calls (24,177 versus 32,831; ρ = 0.63), tracing the difference mainly to the multiple-testing procedure, as the published pipeline used IHW whereas AMORA applies BH correction by default; with official statistics, state assignments of AMORA matched official calls for 100% of features at every duration (Additional file 1, Fig. S7a and Additional file 10).The reimplemented branch yielded 6,670 training-responsive genes from 9,903 differential features across six deeply profiled tissues (gastrocnemius, heart, liver, white adipose tissue, lung and kidney), 67.6% of them tissue-specific (published: 66.8% of 7,115[3]; Additional file 1, Fig. S7c); white adipose tissue contributed the largest tissue-specific set.

Beyond these quantitative agreements, AMORA also reproduced the resource’s principal signaling findings[3], with AKT1, mTOR and MAPK signatures changed in a tissue-dependent manner, hepatic regeneration-associated signatures increased specifically in liver, and cardiac kinase signatures shifted in both directions, with increased SRC signalling among the up-regulated changes (Additional file 1, Fig. S7b).Genome-wide analyses can obscure genes of primary interest, so focused analysis is often required. Following Amar et al.[31], we analyzed MitoCarta 3.0 genes[32] in liver across layers and durations. Differences occurred mainly at the protein and PTM levels, with few transcriptional changes (Fig. 5a, b; Additional file 1, Fig. S7d-g), consistent with rapid hepatic mRNA turnover[31]. MitoCarta enrichment showed consistent upregulation of mitochondrial pathways (Fig. 5b), and mitochondrial acetylation accounted for over 60% of significant training-induced liver changes (Fig. 5b), with underlying protein abundances unchanged (Fig. 5c, d), indicating post-translational regulation[31]. Acetylation is primarily non-enzymatic and deacetylation enzymatic[31], and SIRT3, the mitochondrial NAD⁺-dependent deacetylase, rose modestly in males and at week 8 in females, while NAD⁺/NADH changed little 48 h after the last bout (Fig. 5e, f). Acetylation thus increased despite increased SIRT3, as observed by Amar et al.[31]. This application demonstrates ability of AMORA to perform focused analyses of predefined gene sets within complex multi-omics datasets.

**Fig. 5:**
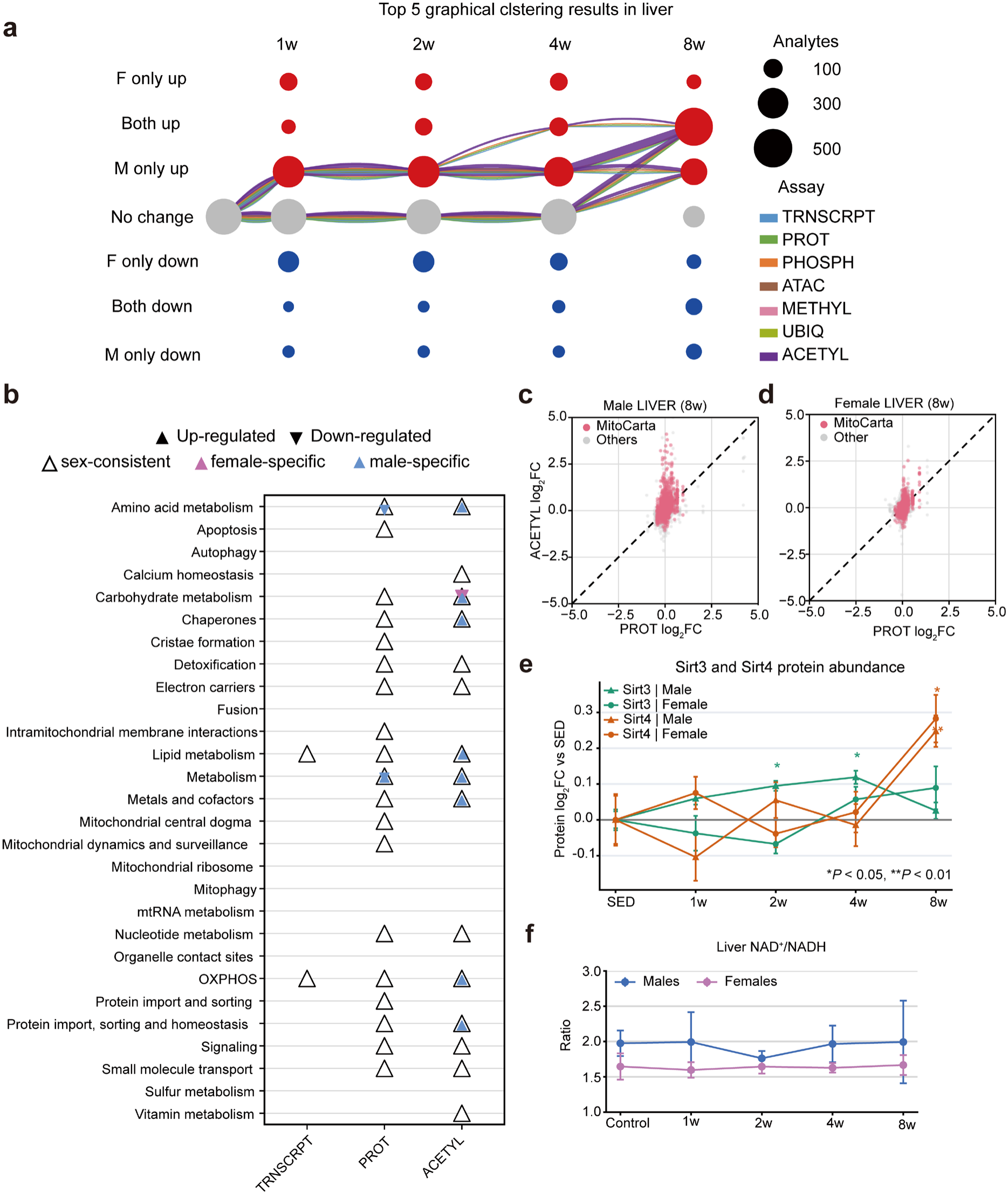
Multi-omics data analysis of training-induced mitochondrial adaptation in the liver. **a.** Graphical representation of mitochondrial-related training-differential analytes in the liver. Each node represents one of nine possible states (row labels, with F denoting females and M denoting males, showing seven states) at each training time point (column labels). Edges are drawn between nodes to illustrate the trajectory of differential analytes over the training period. This diagram includes the five largest trajectories. The sizes of both nodes and edges are directly proportional to the number of analytes they represent. **b.** Enrichment of the MitoCarta[32] pathway in liver tissue at the 8-week time point. **c.** Correlation between alterations in liver protein abundance and acetylation levels in males. Pink points indicate MitoCarta, while the gray ones represent other proteins. **d.** Corresponding correlation in females. **e.** Variations in Sirt3 and Sirt4 protein expression. Females are depicted with circles, and males with triangles. Data are presented as the mean ± standard error (SE) for each gene at each time point and gender. \**P* < 0.05, \*\**P* < 0.01, the *P* value is calculated through the Mann-Whitney U test. **f.** NAD^+^/NADH ratio calculated from liver metabolomic data. Data are shown as mean ± standard deviation, with males represented in blue and females in pink.

## Discussion

The MoTrPAC application illustrates AMORA analysis across omics layers, tissues and time points, both for genome-wide responses and for a predefined gene set. AMORA currently supports transcriptomics, global proteomics, PTMs including phosphorylation, ubiquitination and acetylation, metabolomics, and ATAC-seq result analysis. DNA methylation and homology analyses requiring sequence alignment are outside the implemented scope. AMORA thus supports a broad, but not unrestricted, range of multi-omics workflows.

Although AMORA is robust, different software versions and analytical strategies would introduce a little difference. The AMORA limma-style module is an independent Python implementation, rather than a wrapper of R package limma[33]. Across ten analytical inputs comprising of 168,172 input gene records, AMORA identified 107,353 significant records, 12 fewer than the R analyses. This discrepancy arose because the P-values for these 12 genes were close to the 0.05 significance threshold, slightly exceeding 0.05 in AMORA but approximately 0.049 in the R script. Similarly, the MoTrPAC reanalysis recovered the examined biological patterns despite differences in absolute feature counts. Software versions and multiple-testing choices may contribute to these discrepancies (Additional file 10). Because the differences were minimal, these limited discrepancies did not alter the biological conclusions examined.

The BixBench evaluation reveals a trade-off between coverage and accuracy among answered questions. After excluding 51 phylogenetics and evolution questions, the reported AMORA accuracy among answered questions was the highest among the tested implementations. Its restricted analytical scope also left some questions unanswered. For research applications, this trade-off favors accuracy over answer coverage. An incorrect answer from an analytical agent can be more damaging than no answer. It may mislead downstream experiments or force researchers to recheck every output, recreating the burden that a traceable platform aims to reduce. High accuracy among answered questions therefore directly reduces the burden of verifying analytical outputs.

The results support AMORA as an integrated environment for bulk and multi-omics gene-disease analysis with controlled execution and traceable reporting. Current limitations include the absence of single-cell analysis and DNA methylation workflows, and restricted access to some input formats and R-based functionality. Further endeavor will be made to extend these capabilities. Reproducibility was evaluated through fixed commands, predefined function calls, fresh sessions, default LLM sampling, multiple models and workstations, and a limited set of paraphrased tasks.

## Conclusions

AMORA enables researchers to perform complex multi-omics analyses through natural-language interactions while maintaining reproducibility and traceability. By separatingthe language model’s interpretation of requests from the execution of predefined analytical functions, AMORA provides a controlled framework for AI-assisted biomedical analysis. Benchmark evaluations demonstrated superior accuracy among the agents tested, while repeated analyses yielded consistent results across computing environments, language models and request formulations. Applications to real-world datasets further demonstrated the utility of AMORA for cross-cohort prioritization of prognostic candidates and large-scale multi-omics integration. By combining these capabilities with built-in figure preparation and comprehensive execution records, AMORA broadens access to multi-omics analysis while enabling researchers to independently inspect, verify and reproduce their findings.

## Methods

### Software architecture and implementation

AMORA is a local desktop application implemented in Python 3.10.11[34] with PyQt5[35]. It comprises an analysis engine, agent orchestration, visualization, PDF editing, file caching, logging and multi-format export. The analysis engine utilizes PyDESeq2[36] for count-based differential expression, pyComBat[37] for batch correction and GSEApy[38] for gene-set analysis. Supporting packages include pandas[39], NumPy[40], SciPy[41], statsmodels[42], patsy[43] and scikit-posthocs[44]. Disease-association queries employ a GraphQL interface[45], and pathway annotations use KEGG[6] and GO resources[6]. Identifier mapping adopts MyGene.py[46] and biothings-client[47], with Requests[48], HTTPX[49] and urllib3[50] supporting network access. Matplotlib[51], seaborn[52], adjustText[53] and NetworkX[54] generate figures and networks. File and document operations incorporate openpyxl[55], xlrd[56], Pillow[57] and PyMuPDF[58]. The interface supports Chinese and English and adjustable font sizes. joblib[59], tqdm[60] and Tomli[61] provide caching, progress reporting and configuration parsing. Package versions are listed in Additional file 1, Table S1.

### Agent orchestration and task execution

The local agent layer restricts execution to predefined analytical modules. Prompt documentation includes output examples to standardize file formats. Differential-expression and enrichment workflows create separate directories for inputs, results, figures, parameters, reports and logs. For supported requests, the agent calls functions also available through the graphical interface. Unsupported requests return an explanatory message. Conversation windows are grouped by project and display task plans and tool-call status. Researchers can inspect these records and provide additional instructions during execution. Language-model decisions concern request interpretation and tool selection; the selected modules perform the analytical computations, with user review retained for consequential settings.

### File caching and retention

AMORA loads retained cache files at startup and tracks temporary files generated during the session in a dedicated file index (temp_files_map), so that each intermediate artifact remains traceable. Through this index, imported data, query results, computational outputs and images can be recalled and displayed at any point during analysis; images are cached in both PNG and PDF formats. Users can rename, inspect or delete cached files, and the Temp Files menu converts selected temporary outputs into permanent files for later use Before shutdown, the application prompts users to save any remaining temporary files.

### Statistical tests and survival analysis

AMORA provides parametric and non-parametric tests for comparisons of individual genes or other variables. Independent-samples and paired t-tests were implemented by SciPy[41], and one-way analysis of variance by statsmodels[43] with formulas specified through patsy[43]. SciPy[41] also provides the Mann-Whitney U test, the paired Wilcoxon signed-rank test (for paired designs) and the Kruskal-Wallis test (for three or more groups). Post hoc options include Tukey’s honestly significant difference test (statsmodels)[44] and Games-Howell and Dunn tests (scikit-posthocs). Bonferroni and FDR adjustments are available through the multiple-testing functions of statsmodels and scikit-posthocs, as appropriate to the selected procedure.

Kaplan-Meier curves for user-defined high- and low-expression groups are estimated with statsmodels[42], and group differences are evaluated using its log-rank test. Curves are rendered in Matplotlib[51], with censoring marked at the corresponding times. Associations with continuous clinical or molecular variables are assessed using Pearson correlation, which captures linear association, and Spearman correlation which captures monotonic association and is robust to outliers. Both are computed with Pearson or Spearman correlation in SciPy[41], after data preparation with pandas[39]. Correlation coefficients are reported with two-sided P values, together with scatter plots and fitted regression lines generated with Matplotlib and seaborn[52].

### Differential analysis of omics matrices

AMORA imports one or more files containing the same data type, including raw count matrices or pre-normalized expression values. pandas[39] parses the input tables, and NumPy[40] performs numerical transformations. Input format and metadata determine the analysis route: raw counts enter the PyDESeq2[36] workflow, whereas pre-normalized data enter the independent limma-style linear-modelling module. Outputs include fold change and log2FC, with BH or Benjamini-Yekutieli (BY) adjustment for multiple testing. Batch handling can be specified before analysis, using pyComBat[37] or the PyDESeq2[36] design as appropriate. Results are exported as CSV files. The Threshold Settings interface controls whether all genes or only those meeting the selected adjusted-*P* value and log2FC criteria are exported.

Count matrices require finite, non-negative integers. By default, genes are retained if their total count across samples is at least 10 and t non-zero counts in at least max (2, design rank) samples. After DESeqDataSet construction, size factors, dispersions and Wald statistics are estimated in a single process, using α = 0.05 and BH adjustment. Fitted size factors and dispersions can be cached for additional contrasts under the same design. An alternative route invokes R/Bioconductor DESeq2 through Rscript.

The limma-style module does not call R limma[33]. It constructs a design matrix and fits feature-level linear models independently. Columns are ordered by intercept, standardized continuous covariates, categorical dummy variables and group indicators. The module checks column rank and residual degrees of freedom and records the condition number. Batch effects can enter the model as categorical fixed effects or be addressed beforehand using pyComBat[37]. Missing or non-finite covariates, zero-variance covariates and categorical levels represented by a single observation are rejected rather than imputed or silently removed.

Features are rejected when the effective design is rank-deficient, observations are insufficient for the model, or variance estimates are non-finite. A status code, including the sentinel value −1 where applicable, records the rejection, and the corresponding rows are excluded. Residual variances are moderated using empirical Bayes priors.

Under matched inputs, the implementation reproduced ordinary least-squares coefficients, residual variances and unscaled standard errors from R package limma[33]. Prior variance is estimated using closed-form moments rather than iterative estimation of the gamma intercept. It is therefore described as limma-style rather than numerically interchangeable with R limma, with minor differences in empirical-Bayes prior-scale estimation and without several advanced limma options.

We compared AMORA with native R limma[33] using identical input data and design matrices for ten dataset-layer analyses from nine source cohorts. These comprised eight GEO datasets, GSE18842, GSE30784, GSE31210, GSE33356, GSE53757, GSE19188, GSE54129 and GSE66229, and the RNA and protein layers of CPTAC LUAD. The CPTAC layers were treated as separate analytical inputs, not independent clinical cohorts.

At adjusted *P* < 0.05, differential-expression calls were identical in six inputs. The remaining four differed by one, one, two and eight genes, respectively. Coefficients agreed to machine precision, with absolute log2FC differences no greater than 2.1 × 10⁻¹⁵. All 12 discordant genes lay near the significance threshold. The largest discrepancy occurred in GSE31210, AMORA adjusted *P* values were 0.0502-0.0512, compared with 0.0488-0.0500 in R package limma. Differences in prior-scale estimation changed posterior variance by at most 0.008 and unadjusted P values by at most 1.2 × 10⁻³ (Additional file 2).

### Gene set enrichment and variation analysis

Users begin by selecting a gene-set collection or a custom GMT file. AMORA provides curated gene sets for human, mouse and rat from GO[5], KEGG[6], for human and mouse from Reactome version97[7] and the MSigDB Hallmark collection[62]. Custom GMT files can be generated from gene-set annotations or pathway-query results, or uploaded independently. Users then import a compatible file generated by the data-matrix analysis module or supplied independently, and select an analysis method and significance thresholds. Gene set enrichment analysis (GSEA)[38, 63] and gene set variation analysis (GSVA)[64] are implemented through GSEApy[38].

For preranked GSEA, gene identifiers and log2FC values are extracted by pandas[39], when a gene has multiple entries, the entry with the largest absolute log2FC is retained. Genes are ranked in descending order of signed log2FC, and the ranking is submitted to gseapy.prerank with 1,000 gene-set permutations. Enrichment results are reported in ascending order of FDR q-values. AMORA first attempts exact, case-sensitive matching to the gene sets and falls back to case-insensitive matching if the initial attempt fails; where this yields multiple hits, the entry with the largest absolute log2FC is retained.

### Multi-omics integration analysis

AMORA integrates differential-analysis tables from at least two omics levels (transcriptomics, proteomics or metabolomics), parsing CSV and Excel inputs with pandas[39], openpyxl[55] and xlrd[56]. Omics data types are determined from user specifications, file names, and column names. Predefined aliases are then used to map columns to feature identifiers, log2FC, *P* values, adjusted *P* values, statistics, ranks, differential status, comparison groups, and metabolomic variable importance in projection (VIP). Each table is converted to a common long format retaining source file and its row index in the imported table, together with the omics layer, original and standardized identifiers, test statistics, direction of change, and candidate and significance flags. AMORA matches records across layers by their standardized identifiers. A user-supplied mapping table can link a protein accession to its corresponding gene. For metabolites, AMORA records supplied mappings as annotations and retains the identifier of each measured metabolite. It records the source and status of each mapping. Reported significance are reported as adjusted *P* values by default. When adjusted *P* values are absent or recorded as zero, AMORA automatically reports unadjusted *P* values; in step-by-step mode, users can explicitly select which *P* value type to output. The default significance threshold is 0.05 and is user-configurable. AMORA retains features that the input table explicitly labels as significant or differential. It also selects features by applying the P-value threshold and, when a log2 fold change is available, the absolute log2 fold-change threshold. For metabolites with a reported VIP score, selection by these thresholds also requires a VIP score of at least 1.. Direction is taken from input status where available and otherwise assigned from log2FC by NumPy[40].

Standardized tables are joined across layers by feature key using pandas[39]. For each feature, AMORA records the number of observed, candidate and significant layers, the smallest P or adjusted P value and the maximum and mean absolute log2FC, together with layer-specific effect directions. Candidate-level counts and directional agreement define categories comprising consistent candidates across three omics layers, mixed-direction candidates across three omics layers, consistent candidates across two omics layers, mixed-direction candidates across two omics layers, single-omics significant candidates, single-omics candidates and background features. Integrated tables are exported as CSV format for visualization and reporting.

Four LUAD discovery cohorts (TCGA-LUAD, GSE31210, GSE30219, GSE75037) were analysed with the AMORA limma-style workflow (tumor versus normal). Genes commonly expressed, directionally concordant and significant (adjusted *P* < 0.05) in all four cohorts were retained, and cohort-level P values were combined by Fisher’s method. The combined statistics were used for preranked KEGG-focused GSEA, pathways with significant *P* values (FDR < 0.05) and concordant direction in all four cohorts were retained, and genes significant in multiple retained pathways were nominated as candidates. Candidates were evaluated for tumor upregulation, stage association (stage I versus stage ≥ II; two-sided Mann-Whitney U test) and survival association (Kaplan-Meier with median expression split and log-rank test). MCM4 was further examined in eight additional validation cohorts (Additional file 9).

### Visualization and figure composition

AMORA provides bar, line, pie, box and violin plots, together with visualizations for differential expression, matrix analysis, enrichment, multi-omics evidence and molecular networks, rendered with Matplotlib[51]and seaborn[52]. adjustText[53] reduces label overlap in densely annotated plots. Volcano plots show log2FC against −log_10_(adjusted *P*) or − log_10_(*P*), with user-defined thresholds classifying genes as upregulated, downregulated or non-significant and selected genes highlighted.

Heatmaps display differential genes, candidate sets or user-selected features, with optional row standardization and hierarchical clustering (SciPy[41]). Sample annotations can be entered manually or imported to link clustering with experimental groups. Box and violin plots summarize expression distributions for individual genes or small candidate sets. For uploaded expression matrices and numerical tables, AMORA provides PCA (NumPy[40] singular value decomposition), correlation plots, heatmaps, line and bar plots, supporting assessment of sample grouping, batch effects, outliers and trends across ordered conditions such as time or dose.

Enrichment visualizations support GO, KEGG, Reactome and custom gene sets: horizontal bars show enriched terms with gene counts or scores, GO terms can be grouped by ontology branch, and bubble plots combine pathway identity, enrichment score, significance and gene count (NES on the horizontal axis). Ridge plots summarize pathway-associated ranking distributions from GSEApy[38], up-down plots compare enrichment directions, and chord diagrams link genes to multiple enriched pathways. Multi-omics heatmaps arrange molecules against omics layers or evidence sources, and priority plots rank candidates by cross-layer occurrence, significance, directional agreement, pathway context and disease evidence. Venn diagrams support two to four sets, UpSet plots larger collections, and NetworkX[54] supports disease-association, functional-evidence, hub-gene and pathway networks. The Figure Composer combines plots into multi-panel figures whose panels remain linked to their input tables, intermediate results and plotting parameters, preserving the route from analytical results to figure. A built-in viewer supports previewing, scaling, panning and saving. Outputs include PNG files (Pillow[57]) and PDF files (PyMuPDF[58]) with vector content retained available.

### BixBench evaluation

AMORA and comparator implementations were evaluated using BixBench v1.5[28], comprising 54 capsules and 205 questions. All 205 questions received a scoring verdict. Phylogenetics and evolution questions, which lie outside the workflows AMORA designed to execute, were marked as out of scope and excluded from the primary metrics. A question was considered answered when an answer appeared in the task-answer log. Categorical answers were scored by exact-string matching and quantitative answers by numerical-interval matching against the official reference answers, using an automated scoring script provided in Additional file 4, with no manual scoring judgments. Coverage was defined as answered questions divided by evaluated questions; accuracy among answered questions as correct answers divided by answered questions. Overall accuracy harnessed all evaluated questions as the denominator. Primary metrics were reported on a 154-question subset. Full-benchmark results were retained separately.

### Comparisons across workstations

Three workstations with different hardware configurations (PC1-PC3) were used under a common protocol. For each of the four models-GPT-5.6 Sol, DeepSeek-v4-Pro, GPT-6 Sol, and GPT-6.3 Astra, AMORA was run three times on each of the three workstations, yielding 36 runs in total-. All AMORA evaluations used fresh agent sessions, default LLM sampling, no fixed random seed and identical prompts with no runtime limit. Run records and workstation configurations are provided in Additional file 5.

### Direct execution in Codex

The direct control executed the same task set with GPT-5.6 Sol, GPT-6 Sol and GPT-6.3 Astra in Codex, outside the AMORA orchestration layer, using three accounts with one run per model (nine runs in total). The result in Fig. 3 is the run on PC1. Because the compared implementations used different models, this comparison combines model and orchestration effects. Model-swapping analyses within AMORA are reported in Results. Codex run records are provided in Additional file 6.

### Comparison of repeated analysis outputs

Output files from repeated AMORA runs were compared using SHA-256 checksums. Identical checksums indicated byte-identical files. For differing files, analytical tables were aligned by feature or pathway identifier and compared numerically at full precision, whereas run-specific metadata, row ordering and graphical presentation were assessed separately from analytical content. This procedure was applied to the 20-run repeatability analysis (Additional file 3), the cross-workstation evaluations (Additional file 5 and 7) and the wording-robustness analysis (Additional file 8). Detailed procedures and the corresponding comparison scripts are included in each supplementary data package.

### Numerical stability across workstations

To assess numerical stability beyond BixBench, three bulk RNA-seq count-matrix datasets from colorectal cancer studies (GSE138202, GSE196006 and GSE10799) were analysed once per workstation with GPT-5.6 Sol on PC1-PC3 using the AMORA DESeq2 workflow (PyDESeq2 implementation), and five microarray datasets (GSE30784, GSE18842, GSE31210, GSE33356 and GSE50081) were analysed in parallel with the limma-style workflow. Gene-level log2FC, unadjusted *P* values and adjusted *P* values were compared across workstations; maximum and median absolute differences are reported in Additional file 7. All runs began in fresh agent sessions with default LLM sampling and no fixed random seed; the observed stability therefore reflects these default conditions.

### Wording-robustness analysis

Five tasks were selected, three BixBench differential-expression questions and complete differential-expression and enrichment workflows were applied to GSE31210 (processed microarray signals) and to the same dataset as a count matrix (31210count). For each task, three operators independently prepared semantically equivalent formulations varying in wording, detail and sentence structure (15 requests in total), all evaluated on one workstation. AMORA automatically routed microarray inputs to the limma-style module and count-matrix inputs to the DESeq2 workflow. Differential-expression and pathway-enrichment results were compared across formulations, with comparison records provided in Additional file 8.

### Documentation and interface customisation

Each interface page provides brief instructions and links to detailed documentation in the Help section. Figure-generation pages include reference input formats. Links connect functional pages with their corresponding help entries in both directions. Users can choose small, medium or large fonts from the sidebar and switch between Chinese and English.

## Declarations

### Ethics approval and consent to participate

We reanalyzed publicly available human datasets from GEO, TCGA, CPTAC and MoTrPAC. We did not recruit participants, collect new human samples or access information that could identify individual participants. We did not perform animal experiments.

## Consent for publication

Not applicable

## Availability of data and materials

AMORA is distributed free of charge as a standalone executable. Source code and documentation are available at https://github.com/AIEvoMed-china/AMORA. Example datasets are included in the distribution. Custom computational code, installation and execution instructions, tests, examples, input files and software-version records are provided.

This study reanalysed public datasets, including LUAD microarray and RNA-seq cohorts, CPTAC transcriptomic and proteomic data, and the MoTrPAC rat exercise resource. Dataset identifiers, repositories, sample sizes and measurement platforms are listed in Additional file 1, Table S4.

Additional dataset-level comparisons and benchmark records are described in Additional files 2-10. Detailed analysis results are deposited on Zenodo (https://zenodo.org/records/24635235). Also deposited on ScienceDB (https://www.scidb.cn/s/NvUfMz).

## Authors’ contributions

H.Z., D.P., F.L. and L.X. conceived the study. H.Z., D.P., F.L., L.Y. and L.X. designed the methods. L.Y., G.X., S.M., P.H. and G.Z. collected and analyzed the data. H.Z., G.X., L.Y. and L.X. wrote the initial manuscript and prepared the visualizations. H.Z., D.P., and F.L. and L.X. reviewed and edited the manuscript.

## Acknowledgements

We thank the Modern Educational Technology Center (Network Information Center) of Shandong First Medical University & Shandong Academy of Medical Sciences for providing the computing resources and technical support for this study.

## Additional files

**Additional file 1 (.docx). Supplementary figures and tables.** Supplementary Figures S1-S7 and their corresponding legends, covering the AMORA interface, analytical outputs, benchmarking results, lung adenocarcinoma analyses and MoTrPAC reanalysis. Supplementary Tables S1-S4 provide information on software dependencies, analysis output folders, comparisons of AI agents and public multi-omics validation datasets.

**Additional file 2 (.zip). Comparison of analyses performed with AMORA and native R scripts.** Comparative results and supporting scripts for evaluating analytical concordance between AMORA and stepwise R workflows, including differential expression and functional enrichment analyses.

**Additional file 3 (.zip). Comparison across repeated multi-agent runs.** Run-level results, pairwise Jaccard similarity matrices, file checksums and supporting scripts for evaluating execution time and analytical reproducibility across seven agent systems.

**Additional file 4 (.zip). Comparison of seven agent systems on BixBench.** Question-level answers, task classifications, evaluation matrices, performance summaries and supporting scripts for benchmarking seven agent systems on BixBench.

**Additional file 5 (.zip). Reproducibility of AMORA on BixBench.** Workstation configurations, model-specific evaluation results, question-level records, error attribution and supporting scripts for assessing AMORA reproducibility across computing environments and language models.

**Additional file 6 (.zip). Reproducibility of direct execution in Codex on BixBench.** Answer records and evaluation summaries for direct execution in Codex across different language models and repeated runs.

**Additional file 7 (.zip). Cross-computer reproducibility of differential expression analyses using GEO datasets.** Summary results, file checksums and a supporting script for comparing differential expression analyses of RNA-seq and microarray datasets across three workstations.

**Additional file 8 (.zip). Effect of request wording on automated analyses using AMORA.** Alternative formulations of five analytical tasks, corresponding answers, file checksums and annotated output differences for assessing robustness to changes in request wording.

**Additional file 9 (.zip). Multi-cohort analysis of lung adenocarcinoma.** Supporting data for cross-cohort differential expression analysis, pathway integration, candidate gene prioritization and the evaluation of MCM4 across lung adenocarcinoma cohorts.

**Additional file 10 (.zip). Reproduction of MoTrPAC multi-tissue and multi-omics analyses using AMORA.** Analytical results, task prompts, computational scripts and comparisons with the original publication, covering multi-tissue training responses and liver mitochondrial multi-omics analyses.

