## Additional file 8 for "AMORA: a controlled AI agent for traceable multi-omics analysis": File_Introduction.txt

Additional file 8
Effect of request wording on five AMORA tasks

1. Package contents
Three formulations of each of five tasks were evaluated on one workstation.
The workbook records the 15 requests and the common answer for each task.
The manifests and CSV tables document differences between output files.

  Five_Question\
    Five_Questions.xlsx                 five questions x three wordings + common answer
    Hash\
      SHA256SUMS_BIX3_Q1.txt             433 rows
      SHA256SUMS_BIX13_Q3.txt            328 rows
      SHA256SUMS_BIX53_Q2.txt            406 rows
      SHA256SUMS_GSE31210.txt          1,190 rows
      SHA256SUMS_31210count.txt        1,017 rows
    run_pairwise_diff.csv               15 variant-pair comparisons, 13 columns
    differing_files_annotated.csv    1,276 annotated file paths, 12 columns
  File_Introduction.txt                 this guide

In total 9 files: 1 XLSX, 6 TXT (five checksum manifests and this guide) and
2 CSV. The five manifests hold 3,374 rows in total.

2. The five questions and the workbook
Five_Questions.xlsx has three sheets. Sheet1 (6 x 5) has one header row -
Question, Wording 1, Wording 2, Wording 3, Common answer - and five rows:
BIX3_Q1, BIX13_Q3, BIX53_Q2, GSE31210 and 31210count. Sheet2 and Sheet3 are
empty. The common answers for the three BixBench tasks are 833 genes,
7 genes and an increase from 1,472 to 1,970 differentially expressed
genes after removing the third replicates under the raw P-value criteria.
For GSE31210 and 31210count, the workbook reports agreement in differential
expression and enrichment statistics across the three formulations.

3. Hash/ - per-question checksum manifests
Five SHA256SUMS_<question>.txt files, one per question, in
"<hash>  <relpath>" format with LF endings and rows sorted lexicographically
by relative path:

  SHA256SUMS_BIX3_Q1.txt          433 rows
  SHA256SUMS_BIX13_Q3.txt         328 rows
  SHA256SUMS_BIX53_Q2.txt         406 rows
  SHA256SUMS_GSE31210.txt       1,190 rows
  SHA256SUMS_31210count.txt     1,017 rows
  TOTAL                         3,374 rows

The three BIX questions use Variant_1 / Variant_2 / Variant_3 path prefixes
(e.g. Variant_1/08_detailed_record/artifact_index.csv); the two GSE31210
questions use timestamped run directories (e.g.
20261025_151031/08_detailed_record/steps/s0022/enrichment_source_input.csv.gz).

4. run_pairwise_diff.csv
15 data rows = 5 questions x 3 unordered pairs of the three variants, in 13
columns: group, run_a, run_b, n_files_a, n_files_b, n_common, same, diff,
only_a, only_b, union, diff_rate and jaccard. For each pair it counts how many
common files are byte-identical (same) or differ (diff), how many files exist
in only one variant, and the Jaccard overlap of the two file sets. The three
BIX questions label the variants Variant_1/2/3; the two GSE31210 questions
label them by run timestamp. Jaccard is computed on the file-path sets, so a
low value records that the two run trees contain many different paths, not
that the reported answers disagree.

5. differing_files_annotated.csv
1,276 data rows in 12 columns: group, relpath, category, n_runs, n_hashes,
present_in, mechanism, mechanism_label, file_role, why_different, evidence
and single_cause. Rows per question: BIX3_Q1 138, BIX13_Q3 141, BIX53_Q2 129,
GSE31210 501, 31210count 367. category splits into all_differ (647),
single_run_only (526) and partially_differ (103).

The mechanism codes are Q wording text (the experimental independent
variable), A runtime metadata (timestamps, absolute paths, PID, elapsed time,
container metadata), B worker-process status and logs, C algorithmic
non-determinism (GMT gene order, GO term labels, row order), D cache and
execution-plan state, E derived record indexes (artifact/step tables record
upstream file sizes and SHA256, so they change in cascade), F result-table
numeric or column-order difference with statistics unchanged, and S
single-run-only path. Counts are S 526, E 510, A 165, D 34, B 16, Q 12,
C 12 and F 1. The single_cause column names the specific single-run-only
sub-mechanisms S1-S7 where one cause explains the row; it is blank on 750
rows. All annotation fields are in English.

6. Interpreting the comparisons
Five_Questions.xlsx records agreement in the reported results for the
tested formulations. The two CSV tables compare the files generated by
each run. File differences include paths present in only one run (S),
derived indexes (E) and runtime metadata (A). The single row in category F
records a difference in a result table with unchanged statistics.
