## Additional file 9 for "AMORA: a controlled AI agent for traceable multi-omics analysis": File_Introduction.txt

Additional file 9
Multi-cohort analysis of lung adenocarcinoma and supporting data for MCM4

1. Scope and quantities
The 76 CSV files and this guide support the four discovery cohorts
and eight validation cohorts. Directory names follow the current
figure numbers; file names retain the original analysis labels.
Use the following table to locate the panels in the current
manuscript and Additional file 1.

  Directory                  Current figure      Contents
  Fig. 4/                    Fig. 4b-f           Four-cohort integration
  Fig.S5&S6/Fig.S5a&b/       Fig. S5a-b          Expression and stage
  Fig.S5&S6/Fig.S6a-i/       Fig. S6a-i          Survival analyses

File counts

  Fig. 4/                   53 CSV - four-cohort integration, MCM4 inputs and audits
  Fig.S5&S6/                23 CSV - cross-cohort MCM4 boxplot inputs
                                      (Fig.S5a&b, 20 CSV) and nine-panel survival
                                      analysis (Fig.S6a-i, 3 CSV)
  File_Introduction.txt      this guide

There are no executable scripts or raw sequencing data in this package: every data file is a CSV result or input
table. The four discovery cohorts are TCGA-LUAD (RNA-seq), GSE31210, GSE30219 and
GSE75037 (microarray). Seven further GEO cohorts and the RNA layer of one CPTAC
LUAD cohort serve as validation material. The CPTAC RNA layer is used for a
tumor-versus-normal and a stage contrast; these are separate analytical inputs,
not two independent clinical cohorts.

2. Fig. 4/: four-cohort integration and the MCM4 candidate
This directory contains 53 CSV files in seven groups.

2.1 Fig_2b_Gene_UpSet_intersections.csv
Quantity: 1 file. One row per intersection of the per-cohort significant-gene sets.
Columns: set_signature (the cohorts contributing to the intersection),
intersection_size, members (gene symbols), and one per-cohort count column. The
four-cohort intersection contains 3,062 genes, the number reported for Fig. 4b in
the main text. Use this file to reproduce the UpSet diagram or to extract the gene
list of any intersection.

2.2 Fig_2c_Pathway_UpSet_intersections.csv and upstream inputs
Fig_2c_Pathway_UpSet_intersections.csv: 1 file, one row per intersection of the
per-cohort enriched pathway sets (columns: set_signature, intersection_size,
members as KEGG pathway IDs).
Fig_2c_pathway_results/: 4 files, one per discovery cohort (columns: KEGG_ID,
Term). These are the enriched pathway lists per cohort before intersection.
Fig_2c_gene_rankings/: 4 files, one per cohort (columns: gene_name, log2fc,
pvalue, padj). These are the ranked gene lists used as GSEA pre-ranked input.
Fig_2c_gsea_table/: 4 files, one per cohort. Complete GSEA result tables with ES,
NES, p-value, FDR, leading-edge genes and pathway membership for every tested
gene set. Read the cohort name from the filename; each of the four cohorts has one
file in each of the three upstream folders.

2.3 Figure_2c-e_analysis_audit/: pathway-simplification audit tables
Quantity: 18 CSV files, four per cohort plus two network tables. Filename pattern:
<cohort>_<table>.csv, with <cohort> in {TCGA_LUAD, GSE31210, GSE30219,
GSE75037}. No separate JSON parameter files are shipped in this package.
<cohort>_DE_BH005.csv: the cohort-specific significant differential-expression
subset (BH-adjusted P < 0.05) used downstream.
<cohort>_clusters.csv, <cohort>_edges.csv, <cohort>_simplified.csv: the
redundancy-simplification of the pathway list into clusters, edges between similar
pathways, and the retained representative pathway table (simplified.csv carries
redundancy cluster and representative flags appended to the full GSEA schema).
The similarity method and cutoffs are recorded as columns inside clusters.csv and
edges.csv (for example similarity_to_representative and similarity_method), not in
standalone parameter records.
network_evidence.csv: one row per gene-pathway evidence pair (gene and pathway
statistics per dataset).
network_support.csv: the ordered per-pathway, per-dataset support summary
underlying the network panel.
These tables document how the cohort-specific pathway lists were reduced to the
shared-pathway network of Fig. 4d and the candidate set of Fig. 4e.

2.4 Fig_2c_centerGene.csv, Fig_2d_Network_pathway.csv, Fig_2d_networkEvident.csv
Fig_2c_centerGene.csv: 1 file with 18 rows plus header, one row per prioritized
candidate gene (columns: node, node_type, pathway_degree, dataset_support_count,
datasets, mean_log2fc, direction, best_fdr, mean_nes, selection_order,
strict_four_cohort_pathways). MCM4 is among the 18 genes; this table supports the
18-candidate heatmap of Fig. 4e.
Fig_2d_Network_pathway.csv: 1 file, the node table of the shared-pathway gene
network. Fig_2d_networkEvident.csv: 1 file, the gene-pathway edge table with
per-dataset support and evidence type. Together they support Fig. 4d.

2.5 Fig_2e-f_MCM4_four_cohort_Pvalues.csv and Fig_2e-f_MCM4_four_cohort_test.csv
Quantity: 2 files, one summary and one detailed table for MCM4 in the four
discovery cohorts. The P-value table has one row per cohort with NT_P, Stage_P and
OS_P. The detailed test table adds the BH-adjusted tumor-vs-normal P value, stage
group sizes (n_stage_I, n_stage_II_IV) and overall-survival sample and event
counts (n_OS, n_deaths). The comparison covers tumor expression,
stage and survival where available. GSE75037 has no OS_P value in the
summary table.

2.6 Fig_2f_MCM4_Tumor_vs_Normal/<cohort>/
Quantity: 8 files, one MCM4_expression.csv and one metadata.csv for each of
TCGA_LUAD, GSE31210, GSE30219 and GSE75037. MCM4_expression.csv is a single-row
expression matrix with sample IDs as columns; metadata.csv has one row per sample
(sample_id, group with Normal/Tumor labels). These are the exact inputs of the
tumor-vs-normal boxplots in Fig. 4f.

2.7 Fig_2f_MCM4_Stage1_vs_Stage2-4/<cohort>/
Quantity: 8 files, one Stage_expression.csv and one Stage_metadata.csv per cohort.
Stage_expression.csv is the single-row MCM4 expression matrix for the retained
tumor samples; Stage_metadata.csv has one row per tumor sample with original and
harmonized stage annotations (pathologic_stage_original, pathologic_stage,
stage_group with Stage_I / Stage_II_IV labels) plus clinical covariates and
survival fields. These are the inputs of the stage sub-panels in Fig. 4f.

3. Fig.S5&S6/Fig.S5a&b/ - validation cohorts in Fig. S5a-b
This directory contains 20 CSV files in ten cohort/contrast folders, each holding
MCM4_expression.csv (a single-row MCM4 matrix over the retained samples) and
all_sample_audit.csv (one row per source sample with group, pair ID, MCM4 value,
included flag, exclusion reason and the available clinical fields). The folders
are CPTAC_RNA_NT, CPTAC_RNA_Stage, GSE10799_NT, GSE13213_Stage, GSE19188_NT,
GSE41271_Stage, GSE42127_Stage, GSE68571_NT, GSE68571_Stage and GSE72094_Stage.
NT denotes a tumor-versus-normal contrast and Stage a stage I versus stage II-IV
contrast.

4. Fig.S5&S6/Fig.S6a-i/ - survival analyses in Fig. S6a-i

The three CSV files retain the FigS4_ prefix. The panel letters a-i
identify the cohorts shown in Fig. S6 of Additional file 1.
FigS4_survival_statistics_9_panels.csv: 9 rows x 19 columns, one row per panel,
with cohort/assay, omics type, total sample and death counts, high/low group sizes,
cutoff method and threshold, median overall survival, log-rank statistic and
P value, and the BH-adjusted q value across the nine tests.
FigS4_KM_curve_data_9_panels.csv: 1,668 rows x 11 columns, one row per
Kaplan-Meier curve step (panel, panel title, cohort/assay, gene, expression group
Low/High, time in days and years, number at risk, events, censored and survival
probability). These points regenerate the drawn curves.
FigS4_OS_patient_groups_7_displayed_cohorts.csv: 1,059 rows x 7 columns, one row
per retained sample for the seven panels covered by this file (c-i), with MCM4 expression,
Low/High group, OS time and event.
The nine panels cover GSE31210, TCGA-LUAD, GSE19188, GSE41271, GSE42127,
GSE72094, GSE13213, GSE68571 and CPTAC_RNA.

5. Sample counts and clinical availability
The normal/tumor input counts are 59/542 for TCGA_LUAD, 20/226 for GSE31210,
14/85 for GSE30219 and 83/83 for GSE75037. These are expression-sample counts, not
necessarily counts of unique patients. Clinical analyses use their own available
subsets, recorded per cohort in the audit tables. GSE75037 has stage information
but the retained inputs do not provide usable overall-survival times and outcomes,
so no GSE75037 survival panel appears in this folder. For the validation cohorts,
per-sample inclusion decisions, exclusion reasons and retained group sizes are
listed in the all_sample_audit.csv of each cohort folder.
