## Additional file 10 for "AMORA: a controlled AI agent for traceable multi-omics analysis": AMORA_AGENT_PROMPT.txt

# Path convention: file paths below are relative to the folder containing this prompt (the imported task folder). All plotting tables are in its data/ subfolder.
# Usage: import this Fig3a_b_MitoCarta_liver folder into the AMORA Agent and issue the two blocks below one panel at a time.
# The inputs are precomputed plotting tables. Do not write or run external Python/R/command-line scripts, and do not call create_custom_plot_template.
# Save each figure, the displayed-data audit table and the parameter record to the current Agent task directory.

check the inputs first, then call the built-in generate_visualization_plot.

plot_type: multiomics_state_trajectory
file_path: data/Fig3a_amora_liver_mitocarta_state_wide.csv
title: Top 5 graphical clustering results in liver - current AMORA
output_basename: Fig3a
export_formats: [png, pdf, svg]
dpi: 300

Reuse state_1w, state_2w, state_4w, state_8w, path and non_null_path; display the Top 5 trajectories plus No change; do not recompute the states. Fig3a_amora_path_ranking.csv and Fig3a_top5_path_assay_composition.csv and Fig3a_comparison_summary.json are supporting/verification tables - do not plot them.
Use the built-in plot type's Arial font and fixed layout; do not change any input values. Return the PNG, PDF, SVG, audit table and parameter record.

check the inputs first, then call the built-in generate_visualization_plot.

plot_type: multiomics_pathway_state_marker_matrix
file_path: data/Fig3b_amora_native_bh_liver_markers.csv
secondary_file: data/Fig3b_selected_pathways.csv
title: AMORA NODE BH
output_basename: Fig3b
export_formats: [png, pdf, svg]
dpi: 300

Select pathways by term_name from secondary_file; reuse the already computed NODE BH states; do not redo differential analysis or correction. Fig3b_comparison_exact_summary.csv is a verification table - do not plot it.
Use the built-in plot type's Arial font and fixed layout; do not change any input values. Return the PNG, PDF, SVG, audit table and parameter record.
