## Additional file 10 for "AMORA: a controlled AI agent for traceable multi-omics analysis": AMORA_AGENT_PROMPT.txt

# Path convention: file paths below are relative to the folder containing this prompt (the imported task folder). All plotting tables are in its data/ subfolder.
# Usage: import this Fig3c_d_ProteinAcetyl_scatter folder into the AMORA Agent and issue the two blocks below one panel at a time.
# The inputs are precomputed plotting tables. Do not write or run external Python/R/command-line scripts, and do not call create_custom_plot_template.
# Save each figure, the displayed-data audit table and the parameter record to the current Agent task directory.

check the inputs first, then call the built-in generate_visualization_plot.

plot_type: protein_acetylation_logfc_scatter_male
file_path: data/Fig3c_male_paired_sites.csv
output_basename: Fig3c
export_formats: [png, pdf, svg]
dpi: 300

Use protein_log2fc on x and acetyl_log2fc on y; MitoCarta in pink, all others in light grey; dashed y=x line; male axis range -6.5 to 6.5. Do not re-pair sites or drop points.
Use the built-in plot type's Arial font and fixed layout; do not change any input values. Return the PNG, PDF, SVG, audit table and parameter record.

check the inputs first, then call the built-in generate_visualization_plot.

plot_type: protein_acetylation_logfc_scatter_female
file_path: data/Fig3d_female_paired_sites.csv
output_basename: Fig3d
export_formats: [png, pdf, svg]
dpi: 300

Use protein_log2fc on x and acetyl_log2fc on y; MitoCarta in pink, all others in light grey; dashed y=x line; female axis range -5 to 5. Do not re-pair sites or drop points.
Use the built-in plot type's Arial font and fixed layout; do not change any input values. Return the PNG, PDF, SVG, audit table and parameter record.

Supporting table: data/Fig3cd_correlation_summary.csv holds the Pearson/Spearman/OLS values annotated on the panels - use it for the correlation annotations only; do not recompute the correlations.
