## Additional file 10 for "AMORA: a controlled AI agent for traceable multi-omics analysis": AMORA_AGENT_PROMPT.txt

# Path convention: file paths below are relative to the folder containing this prompt (the imported task folder). All plotting tables are in its data/ subfolder.
# Usage: import this Fig3e_SIRT3_SIRT4 folder into the AMORA Agent and issue the block below.
# The inputs are precomputed plotting tables. Do not write or run external Python/R/command-line scripts, and do not call create_custom_plot_template.
# Save the figure, the displayed-data audit table and the parameter record to the current Agent task directory.

check the inputs first, then call the built-in generate_visualization_plot.

plot_type: sirt3_sirt4_timecourse_with_significance
file_path: data/Fig3e_sirt3_sirt4_summary.csv
title: Sirt3 and Sirt4 protein abundance time course
output_basename: Fig3e
export_formats: [png, pdf, svg]
dpi: 300

Reuse the means, error bars and significance stars. The stars refer to historical nominal P values; all four starred points have padj > 0.05 and must not be described as FDR < 0.05. data/Fig3e_significant_points.csv lists the four starred points - use it to place the asterisks only.
Use the built-in plot type's Arial font and fixed layout; do not change any input values. Return the PNG, PDF, SVG, audit table and parameter record.
