## Additional file 10 for "AMORA: a controlled AI agent for traceable multi-omics analysis": AMORA_AGENT_PROMPT.txt

# Path convention: file paths below are relative to the folder containing this prompt (the imported task folder). All plotting tables are in its data/ subfolder.
# Usage: import this Fig3f_NAD_NADH_ratio folder into the AMORA Agent and issue the block below.
# The inputs are precomputed plotting tables. Do not write or run external Python/R/command-line scripts, and do not call create_custom_plot_template.
# Save the figure, the displayed-data audit table and the parameter record to the current Agent task directory.

check the inputs first, then call the built-in generate_visualization_plot.

plot_type: nad_nadh_ratio_timecourse
file_path: data/Fig3f_summary_mean_sd.csv
title: LIVER NAD+/NADH
output_basename: Fig3f
export_formats: [png, pdf, svg]
dpi: 300

Plot the male/female NAD+/NADH ratio time courses with error bars directly from mean and sd; do not fabricate per-sample data from the summary table. data/Fig3f_sample_ratios.csv holds the sample-level ratios for verification only - do not plot it.
Use the built-in plot type's Arial font and fixed layout; do not change any input values. Return the PNG, PDF, SVG, audit table and parameter record.

Note: PANEL_MAPPING.txt (in this folder) records the correspondence between the internal analysis numbering (figure7d) and the manuscript panel letter (Fig. 3f).
