## Additional file 10 for "AMORA: a controlled AI agent for traceable multi-omics analysis": AMORA_AGENT_PROMPT.txt

# Path convention: file paths below are relative to the folder containing this prompt (the imported task folder). All plotting tables are in its data/ subfolder.
# Usage: import this FigS5a_c_Tissue_assays folder into the AMORA Agent and issue the two blocks below one panel at a time.
# The inputs are precomputed plotting tables. Do not write or run external Python/R/command-line scripts, and do not call create_custom_plot_template.
# Save each figure, the displayed-data audit table and the parameter record to the current Agent task directory.

check the inputs first, then call the built-in generate_visualization_plot.

plot_type: assay_tissue_differential_analyte_matrix
file_path: data/FigS5a_recomputed_populated_cells.csv
output_basename: FigS5a
export_formats: [png, pdf, svg]
dpi: 300

Reuse the precomputed tissue-by-assay cell results and significant fractions; keep the built-in plot type's tissue and assay order and the point-area legend. data/FigS5a_recomputed_count_matrix.csv and data/FigS5a_recomputed_proportion_matrix.csv are matrix-form verification copies - do not plot them.
Use the built-in plot type's Arial font and fixed layout; do not change any input values. Return the PNG, PDF, SVG, audit table and parameter record.

check the inputs first, then call the built-in generate_visualization_plot.

plot_type: multi_tissue_differential_gene_upset
file_path: data/FigS5c_independent_intersection_counts.csv
title: Number of shared differential genes
output_basename: FigS5c
export_formats: [png, pdf, svg]
dpi: 300

Display the 40 combinations using data/FigS5c_displayed_intersections.csv (the published figure's displayed subset); the full table data/FigS5c_independent_intersection_counts.csv has 63 non-empty intersection patterns - the extra 23 patterns were computed but not displayed. Do not treat the intersection count table as an expression matrix and do not recompute differential genes. data/FigS5c_independent_gene_membership.csv and data/FigS5c_key_metrics.csv are verification tables - do not plot them.
Use the built-in plot type's Arial font and fixed layout; do not change any input values. Return the PNG, PDF, SVG, audit table and parameter record.
