## Additional file 10 for "AMORA: a controlled AI agent for traceable multi-omics analysis": apply_ihw_across_assay.R

```
#!/usr/bin/env Rscript

# Apply the paper's across-dataset IHW correction to newly recomputed omnibus
# p-values. This script never reads precomputed differential-analysis tables.

args <- commandArgs(trailingOnly = TRUE)
assay <- if (length(args) >= 1L) toupper(args[[1L]]) else stop("assay required")
input_root <- if (length(args) >= 2L) args[[2L]] else stop("input_root required")
out_dir <- if (length(args) >= 3L) args[[3L]] else stop("out_dir required")
lambda_arg <- if (length(args) >= 4L) args[[4L]] else "auto"
grenander_arg <- if (length(args) >= 5L) as.integer(args[[5L]]) else NA_integer_
.libPaths(c("E:/rat/paper_reproduction/R_library", .libPaths()))
suppressPackageStartupMessages(library(IHW))
suppressPackageStartupMessages(library(data.table))

tissue_dirs <- list.dirs(input_root, recursive = FALSE, full.names = TRUE)
tables <- list()
sources <- character()
for (directory in tissue_dirs) {
  tissue <- basename(directory)
  path <- file.path(directory, paste0(assay, "_", tissue, "_paper_method_recomputed.rds"))
  if (!file.exists(path)) next
  current <- readRDS(path)
  if (!"p_value" %in% names(current)) stop("Missing p_value in ", path)
  # IHW uses only the omnibus p-value and nominal dataset label.  Keep a row
  # index that maps every adjusted value back to the complete per-tissue RDS,
  # but do not duplicate model formulas and annotations for millions of peaks.
  tables[[tissue]] <- data.table(
    source_row_index = seq_len(nrow(current)),
    p_value = as.numeric(current$p_value),
    figure_tissue = tissue
  )
  sources <- c(sources, path)
  cat("loaded=", tissue, ";rows=", nrow(current), "\n", sep = "")
  flush.console()
}
if (!length(tables)) stop("No recomputed result RDS files found")
combined <- data.table::rbindlist(tables, fill = TRUE, use.names = TRUE)
combined$figure_tissue <- factor(combined$figure_tissue, levels = names(tables))
cat("combined_rows=", nrow(combined), ";datasets=", length(tables), "\n", sep = "")
flush.console()

finite <- is.finite(combined$p_value)
combined$paper_method_recomputed_ihw <- NA_real_
set.seed(1)
cat("ihw_begin;finite=", sum(finite), "\n", sep = "")
flush.console()
large_epigen_assay <- assay %in% c("ATAC", "METHYL")
grenander_binsize <- if (is.finite(grenander_arg)) grenander_arg else if (large_epigen_assay) 500L else 10L
lambda <- if (identical(tolower(lambda_arg), "auto")) "auto" else as.numeric(lambda_arg)
if (!identical(lambda, "auto") && (!is.finite(lambda) || lambda <= 0)) {
  stop("lambda must be 'auto' or a positive number")
}
ihw_fit <- IHW::ihw(
  pvalues = combined$p_value[finite],
  covariates = droplevels(combined$figure_tissue[finite]),
  alpha = 0.05,
  covariate_type = "nominal",
  # Larger Grenander pooling is a memory-safe approximation for millions of
  # epigenetic tests.  All p-values still enter the learned weights and final
  # weighted BH procedure; only the empirical-CDF constraint grid is pooled.
  grenander_binsize = grenander_binsize,
  lambdas = lambda,
  quiet = FALSE
)
cat("ihw_complete\n")
flush.console()
combined$paper_method_recomputed_ihw[finite] <- IHW::adj_pvalues(ihw_fit)

summary <- combined[, .(
  measured_features = .N,
  finite_p_values = sum(is.finite(p_value)),
  recomputed_ihw_lt_0_05 = sum(paper_method_recomputed_ihw < 0.05, na.rm = TRUE),
  recomputed_ihw_proportion = mean(paper_method_recomputed_ihw < 0.05, na.rm = TRUE)
), by = figure_tissue]
summary[, assay := assay]
data.table::setcolorder(summary, c("assay", "figure_tissue", setdiff(names(summary), c("assay", "figure_tissue"))))

dir.create(out_dir, recursive = TRUE, showWarnings = FALSE)
rds_path <- file.path(out_dir, paste0(assay, "_paper_method_recomputed_IHW.rds"))
csv_path <- file.path(out_dir, paste0(assay, "_paper_method_recomputed_IHW.csv.gz"))
summary_path <- file.path(out_dir, paste0(assay, "_paper_method_recomputed_IHW_summary.csv"))
fit_path <- file.path(out_dir, paste0(assay, "_paper_method_recomputed_IHW_fit.rds"))
manifest_path <- file.path(out_dir, paste0(assay, "_paper_method_recomputed_IHW_manifest.tsv"))
saveRDS(combined, rds_path, compress = "xz")
cat("saved_combined_rds\n")
flush.console()
saveRDS(ihw_fit, fit_path, compress = "xz")
data.table::fwrite(combined, csv_path, compress = "gzip", na = "")
cat("saved_combined_csv\n")
flush.console()
data.table::fwrite(summary, summary_path, na = "")

manifest <- data.frame(
  key = c(
    "assay", "method", "alpha", "random_seed", "covariate", "covariate_type",
    "grenander_binsize", "lambda", "datasets", "stored_columns",
    "total_tests", "finite_tests", "significant_tests", "IHW_version",
    "source_rds_files", "combined_rds", "combined_csv", "summary_csv", "fit_rds"
  ),
  value = c(
    assay, "IHW across all recomputed datasets within assay", "0.05", "1",
    "figure_tissue", "nominal", grenander_binsize, lambda, length(tables),
    paste(names(combined), collapse = ","), nrow(combined), sum(finite),
    sum(combined$paper_method_recomputed_ihw < 0.05, na.rm = TRUE),
    as.character(packageVersion("IHW")),
    paste(vapply(sources, normalizePath, character(1), winslash = "/"), collapse = ";"),
    normalizePath(rds_path, winslash = "/"), normalizePath(csv_path, winslash = "/"),
    normalizePath(summary_path, winslash = "/"), normalizePath(fit_path, winslash = "/")
  ),
  stringsAsFactors = FALSE
)
write.table(manifest, manifest_path, sep = "\t", row.names = FALSE, quote = FALSE)
print(summary)
cat("summary_path=", normalizePath(summary_path, winslash = "/"), "\n", sep = "")
```
