## Additional file 10 for "AMORA: a controlled AI agent for traceable multi-omics analysis": build_figure1c_recomputed_tables.py

```
from __future__ import annotations

import csv
import json
from pathlib import Path


ROOT = Path(r"E:\rat\paper_reproduction\amora_figure1c_optimized_nomethodchange_20260822")
SUMMARY = ROOT / "07_paper_method_summary"
OUTPUT = ROOT / "08_figure1c_recomputed"
TISSUES = [
    "BLOOD", "PLASMA", "HEART", "VENACV", "SPLEEN", "SKM-GN", "SKM-VL",
    "WAT-SC", "BAT", "LIVER", "LUNG", "KIDNEY", "ADRNL", "CORTEX",
    "HYPOTH", "HIPPOC", "SMLINT", "COLON", "OVARY", "TESTES",
]
ASSAYS = ["METHYL", "ATAC", "TRNSCRPT", "PROT", "PHOSPHO", "ACETYL", "UBIQ", "IMMUNO", "METAB"]
ALIASES = {"SKMGN": "SKM-GN", "SKMVL": "SKM-VL", "WATSC": "WAT-SC"}

SOURCES = {
    "METHYL": SUMMARY / "METHYL_paper_method_recomputed_IHW_summary.csv",
    "ATAC": SUMMARY / "ATAC_IHW_auto_trial" / "ATAC_paper_method_recomputed_IHW_summary.csv",
    "TRNSCRPT": SUMMARY / "TRNSCRPT_paper_method_recomputed_IHW_summary.csv",
    "PROT": SUMMARY / "PROT_paper_method_recomputed_IHW_summary.csv",
    "PHOSPHO": SUMMARY / "PHOSPHO_paper_method_recomputed_IHW_summary.csv",
    "ACETYL": SUMMARY / "ACETYL_paper_method_recomputed_IHW_summary.csv",
    "UBIQ": SUMMARY / "UBIQ_paper_method_recomputed_IHW_summary.csv",
    "IMMUNO": SUMMARY / "IMMUNO_IHW_auto_trial" / "IMMUNO_paper_method_recomputed_IHW_summary.csv",
    "METAB": SUMMARY / "METAB_paper_method_recomputed_IHW_summary.csv",
}
METHODS = {
    "METHYL": "edgeR QL-F by sex on raw Me/Un counts; Fisher; IHW across tissues",
    "ATAC": "raw-count filter; quantile voom; limma moderated F by sex; Fisher; IHW across tissues",
    "TRNSCRPT": "DESeq2 negative-binomial LRT by sex on raw counts; Fisher; IHW across tissues",
    "PROT": "limma moderated F by sex; Fisher; IHW across tissues",
    "PHOSPHO": "limma moderated F by sex; Fisher; IHW across tissues",
    "ACETYL": "limma moderated F by sex; Fisher; IHW across tissues",
    "UBIQ": "limma moderated F by sex; Fisher; IHW across tissues",
    "IMMUNO": "Gaussian LM LRT by sex with CHEX4; Fisher; IHW across tissues",
    "METAB": "limma moderated F by sex; Fisher; cross-platform meta-regression; IHW across tissues",
}
UNAVAILABLE_ASSAY_REASONS = {
    "METHYL": (
        "exact edgeR QL recomputation exceeded local 15.8 GB physical-memory capacity; "
        "raw matrices and runnable exact script retained"
    ),
}
EXPECTED_MEASURED_TISSUES = {
    "METHYL": {"HEART", "SKM-GN", "WAT-SC", "BAT", "LIVER", "LUNG", "KIDNEY", "HIPPOC"},
}


def normalize_tissue(value: str) -> str:
    text = value.strip().upper()
    return ALIASES.get(text, text)


def read_rows(path: Path) -> list[dict[str, str]]:
    with path.open(newline="", encoding="utf-8-sig") as handle:
        return list(csv.DictReader(handle))


def write_rows(path: Path, rows: list[dict[str, object]], fields: list[str]) -> None:
    path.parent.mkdir(parents=True, exist_ok=True)
    with path.open("w", newline="", encoding="utf-8-sig") as handle:
        writer = csv.DictWriter(handle, fieldnames=fields, extrasaction="ignore")
        writer.writeheader()
        writer.writerows(rows)


def main() -> None:
    lookup: dict[tuple[str, str], dict[str, object]] = {}
    missing_sources: list[str] = []
    for assay, path in SOURCES.items():
        if not path.exists():
            missing_sources.append(str(path))
            continue
        for row in read_rows(path):
            tissue = normalize_tissue(row["figure_tissue"])
            measured = int(row["measured_features"])
            significant = int(row["recomputed_ihw_lt_0_05"])
            key = (assay, tissue)
            if key in lookup:
                raise ValueError(f"Duplicate recomputed cell: {key}")
            lookup[key] = {
                "assay": assay,
                "tissue": tissue,
                "measured_features": measured,
                "finite_p_values": int(row["finite_p_values"]),
                "regulated_count": significant,
                "differential_proportion": significant / measured if measured else 0.0,
                "method": METHODS[assay],
                "threshold": "IHW adjusted p < 0.05",
                "cell_status": "independently_recomputed",
                "blank_reason": "",
                "source_summary": str(path),
            }

    populated = sorted(lookup.values(), key=lambda r: (ASSAYS.index(str(r["assay"])), TISSUES.index(str(r["tissue"]))))
    all_cells: list[dict[str, object]] = []
    for assay in ASSAYS:
        for tissue in TISSUES:
            record = lookup.get((assay, tissue))
            if record:
                all_cells.append(record)
            else:
                source_ready = SOURCES[assay].exists()
                expected_measured = tissue in EXPECTED_MEASURED_TISSUES.get(assay, set())
                resource_limited = (
                    assay in UNAVAILABLE_ASSAY_REASONS and expected_measured and not source_ready
                )
                known_unmeasured = assay in EXPECTED_MEASURED_TISSUES and not expected_measured
                all_cells.append(
                    {
                        "assay": assay,
                        "tissue": tissue,
                        "measured_features": "",
                        "finite_p_values": "",
                        "regulated_count": "",
                        "differential_proportion": "",
                        "method": METHODS[assay],
                        "threshold": "IHW adjusted p < 0.05",
                        "cell_status": (
                            "blank_not_measured" if source_ready or known_unmeasured else
                            "blank_exact_recomputation_resource_limited" if resource_limited else
                            "blank_analysis_pending"
                        ),
                        "blank_reason": (
                            "assay/tissue not measured" if source_ready or known_unmeasured else
                            UNAVAILABLE_ASSAY_REASONS[assay] if resource_limited else
                            "complete recomputation not yet available"
                        ),
                        "source_summary": str(SOURCES[assay]) if source_ready else "",
                    }
                )

    fields = [
        "assay", "tissue", "measured_features", "finite_p_values", "regulated_count",
        "differential_proportion", "cell_status", "blank_reason", "method", "threshold", "source_summary",
    ]
    write_rows(OUTPUT / "figure1c_recomputed_populated_cells.csv", populated, fields)
    write_rows(OUTPUT / "figure1c_recomputed_all_180_cells_audit.csv", all_cells, fields)

    count_rows: list[dict[str, object]] = []
    proportion_rows: list[dict[str, object]] = []
    for assay in ASSAYS:
        count_row: dict[str, object] = {"assay": assay}
        proportion_row: dict[str, object] = {"assay": assay}
        for tissue in TISSUES:
            item = lookup.get((assay, tissue))
            count_row[tissue] = item["regulated_count"] if item else ""
            proportion_row[tissue] = item["differential_proportion"] if item else ""
        count_rows.append(count_row)
        proportion_rows.append(proportion_row)
    write_rows(OUTPUT / "figure1c_recomputed_count_matrix.csv", count_rows, ["assay", *TISSUES])
    write_rows(OUTPUT / "figure1c_recomputed_proportion_matrix.csv", proportion_rows, ["assay", *TISSUES])

    summary = {
        "paper_values_copied": False,
        "total_layout_cells": len(all_cells),
        "independently_recomputed_cells": len(populated),
        "blank_cells": len(all_cells) - len(populated),
        "resource_limited_assays": UNAVAILABLE_ASSAY_REASONS,
        "missing_assay_summaries": missing_sources,
        "source_summaries": {key: str(value) for key, value in SOURCES.items()},
    }
    (OUTPUT / "figure1c_recomputed_build_summary.json").write_text(
        json.dumps(summary, ensure_ascii=False, indent=2), encoding="utf-8"
    )
    print(json.dumps(summary, ensure_ascii=False, indent=2))


if __name__ == "__main__":
    main()
```
