## Additional file 10 for "AMORA: a controlled AI agent for traceable multi-omics analysis": run_immuno_official_once.R

```
#!/usr/bin/env Rscript

# Run the paper package's complete immunoassay training model once, then split
# its independently recomputed results by Figure 1c tissue.  This avoids
# repeating the identical all-tissue fit for every output directory.

args <- commandArgs(trailingOnly = TRUE)
out_root <- if (length(args) >= 1L) args[[1L]] else stop("out_root required")
.libPaths(c("E:/rat/paper_reproduction/R_library", .libPaths()))

required <- c("MotrpacRatTraining6mo", "MotrpacRatTraining6moData", "data.table", "lmtest", "metap")
missing <- required[!vapply(required, requireNamespace, logical(1), quietly = TRUE)]
if (length(missing)) stop("Missing packages: ", paste(missing, collapse = ","))
suppressPackageStartupMessages(library(MotrpacRatTraining6mo))
suppressPackageStartupMessages(library(data.table))

started <- Sys.time()
cat("official_immuno_training_da_begin\n")
flush.console()
result <- MotrpacRatTraining6mo::immuno_training_da()
if (!"p_value" %in% names(result)) stop("Official result has no p_value")
result <- data.table::as.data.table(result)
result[, figure_tissue := toupper(gsub("-", "", tissue, fixed = TRUE))]
result[, paper_method_recomputed_bh := stats::p.adjust(p_value, method = "BH")]
result[, analysis_method := "Gaussian linear-model likelihood-ratio test by sex with log2_CHEX4 covariate; Fisher combination"]
result[, analysis_recomputed_at := format(Sys.time(), tz = "Asia/Shanghai", usetz = TRUE)]

summaries <- list()
for (this_tissue in sort(unique(result$figure_tissue))) {
  current <- result[figure_tissue == this_tissue]
  out_dir <- file.path(out_root, this_tissue)
  dir.create(out_dir, recursive = TRUE, showWarnings = FALSE)
  prefix <- paste0("IMMUNO_", this_tissue, "_paper_method_recomputed")
  rds_path <- file.path(out_dir, paste0(prefix, ".rds"))
  csv_path <- file.path(out_dir, paste0(prefix, ".csv.gz"))
  manifest_path <- file.path(out_dir, paste0(prefix, "_manifest.tsv"))
  saveRDS(current, rds_path, compress = "xz")
  data.table::fwrite(current, csv_path, compress = "gzip", na = "")
  manifest <- data.frame(
    key = c("assay", "tissue", "method", "features", "finite_p_values",
            "bh_lt_0_05_provisional", "runtime_seconds", "MotrpacRatTraining6mo_version",
            "MotrpacRatTraining6moData_version", "lmtest_version", "rds_path", "csv_path"),
    value = c("IMMUNO", this_tissue, unique(current$analysis_method), nrow(current),
              sum(is.finite(current$p_value)),
              sum(current$paper_method_recomputed_bh < 0.05, na.rm = TRUE),
              as.numeric(difftime(Sys.time(), started, units = "secs")),
              as.character(packageVersion("MotrpacRatTraining6mo")),
              as.character(packageVersion("MotrpacRatTraining6moData")),
              as.character(packageVersion("lmtest")),
              normalizePath(rds_path, winslash = "/"),
              normalizePath(csv_path, winslash = "/")),
    stringsAsFactors = FALSE
  )
  write.table(manifest, manifest_path, sep = "\t", row.names = FALSE, quote = FALSE)
  summaries[[this_tissue]] <- data.table(
    assay = "IMMUNO", figure_tissue = this_tissue,
    measured_features = nrow(current), finite_p_values = sum(is.finite(current$p_value)),
    provisional_bh_lt_0_05 = sum(current$paper_method_recomputed_bh < 0.05, na.rm = TRUE)
  )
  cat("saved=", this_tissue, ";rows=", nrow(current), ";BH=",
      sum(current$paper_method_recomputed_bh < 0.05, na.rm = TRUE), "\n", sep = "")
  flush.console()
}

summary <- data.table::rbindlist(summaries)
summary_path <- file.path(dirname(out_root), "..", "07_paper_method_summary", "IMMUNO_official_method_summary.csv")
dir.create(dirname(summary_path), recursive = TRUE, showWarnings = FALSE)
data.table::fwrite(summary, summary_path)
cat("summary_path=", normalizePath(summary_path, winslash = "/"), "\n", sep = "")
```
