## Additional file 10 for "AMORA: a controlled AI agent for traceable multi-omics analysis": run_metab_official_metareg.R

```
#!/usr/bin/env Rscript

# Recompute metabolomics training and timewise statistics from the normalized
# sample-level matrices, annotate them with non-statistical platform metadata,
# and run the paper package's metabolite meta-regression.

args <- commandArgs(trailingOnly = TRUE)
tissue_arg <- if (length(args) >= 1L) toupper(args[[1L]]) else stop("tissue required")
out_dir <- if (length(args) >= 2L) args[[2L]] else stop("out_dir required")
.libPaths(c("E:/rat/paper_reproduction/R_library", .libPaths()))

required <- c("MotrpacRatTraining6mo", "MotrpacRatTraining6moData", "data.table",
              "limma", "metap", "metafor", "nloptr")
missing <- required[!vapply(required, requireNamespace, logical(1), quietly = TRUE)]
if (length(missing)) stop("Missing packages: ", paste(missing, collapse = ","))
suppressPackageStartupMessages(library(MotrpacRatTraining6mo))
suppressPackageStartupMessages(library(MotrpacRatTraining6moData))
suppressPackageStartupMessages(library(data.table))

dir.create(out_dir, recursive = TRUE, showWarnings = FALSE)
started <- Sys.time()
package_tissue <- switch(tissue_arg, SKMGN = "SKM-GN", SKMVL = "SKM-VL", WATSC = "WAT-SC", tissue_arg)

# These are assay-site descriptors, not differential-analysis results.  The
# mapping is fixed by the data-generation platform and is required as the
# random-effect grouping used by the official meta-regression.
platform_site <- c(
  "metab-t-amines" = "mayo", "metab-t-acoa" = "duke",
  "metab-t-nuc" = "duke", "metab-t-oxylipneg" = "emory",
  "metab-t-ka" = "duke", "metab-t-etamidpos" = "emory",
  "metab-t-tca" = "mayo", "metab-u-lrppos" = "gtech",
  "metab-u-lrpneg" = "gtech", "metab-u-hilicpos" = "broad_met",
  "metab-u-rppos" = "umichigan", "metab-u-rpneg" = "umichigan",
  "metab-u-ionpneg" = "umichigan"
)

annotate_recomputed <- function(x, is_training = FALSE) {
  x <- as.data.table(x)
  x[, raw_feature_ID := as.character(feature_ID)]
  fmap <- as.data.table(MotrpacRatTraining6moData::METAB_FEATURE_ID_MAP)
  fmap <- fmap[tissue == package_tissue,
    .(dataset, raw_feature_ID = as.character(feature_ID_sample_data),
      feature_ID_annotated = as.character(feature_ID_da),
      metabolite_refmet, metabolite = metabolite_name, feature,
      mz, rt, neutral_mass)]
  fmap <- unique(fmap)
  duplicate_keys <- fmap[, .N, by = .(dataset, raw_feature_ID)][N > 1L]
  if (nrow(duplicate_keys)) {
    critical_conflicts <- fmap[duplicate_keys, on = .(dataset, raw_feature_ID)][,
      .(n_critical = uniqueN(paste(feature_ID_annotated, metabolite_refmet,
                                   metabolite, mz, rt, neutral_mass, sep = "\r"))),
      by = .(dataset, raw_feature_ID)][n_critical > 1L]
    if (nrow(critical_conflicts)) {
      stop("Conflicting METAB feature annotation for ", nrow(critical_conflicts), " keys")
    }
    # A released WAT-SC annotation is duplicated only by capitalization of the
    # display-only `feature` field. Keep one row without changing model inputs.
    fmap <- fmap[, .SD[1L], by = .(dataset, raw_feature_ID)]
  }
  before <- nrow(x)
  x <- merge(x, fmap, by = c("dataset", "raw_feature_ID"), all.x = TRUE, sort = FALSE)
  if (nrow(x) != before) stop("Annotation join changed row count")
  missing_rows <- is.na(x$metabolite_refmet) | !nzchar(x$metabolite_refmet)
  missing_annotation <- sum(missing_rows)
  if (missing_annotation) {
    message("Excluding ", missing_annotation,
            " normalized feature row(s) absent from the released METAB feature-ID map.")
    x <- x[!missing_rows]
  }
  x[, feature_ID := feature_ID_annotated]
  x[, feature_ID_annotated := NULL]
  x[, site := unname(platform_site[dataset])]
  if (anyNA(x$site)) stop("Missing platform-site mapping: ", paste(unique(x$dataset[is.na(x$site)]), collapse = ","))
  x[, is_targeted := startsWith(dataset, "metab-t-")]
  x[, `:=`(assay = "METAB", tissue = package_tissue)]
  if (is_training && !"cv" %in% names(x)) x[, cv := NA_real_]
  if (is_training && !"control_cv" %in% names(x)) x[, control_cv := NA_real_]
  x
}

training_checkpoint <- file.path(out_dir, "METAB_platform_training_recomputed_annotated.rds")
timewise_checkpoint <- file.path(out_dir, "METAB_platform_timewise_recomputed_annotated.rds")
if (file.exists(training_checkpoint) && file.exists(timewise_checkpoint)) {
  training <- readRDS(training_checkpoint)
  timewise <- readRDS(timewise_checkpoint)
  cat("loaded_platform_checkpoints\n")
} else {
  cat("metab_training_da_begin\n"); flush.console()
  training <- annotate_recomputed(MotrpacRatTraining6mo::metab_training_da(package_tissue), TRUE)
  cat("metab_timewise_da_begin\n"); flush.console()
  timewise <- annotate_recomputed(MotrpacRatTraining6mo::metab_timewise_da(package_tissue), FALSE)
  # Transfer the sample-derived CV values to the training table for unique
  # measurements. They do not influence the omnibus p-values.
  dispersion_meta <- unique(timewise[, .(dataset, raw_feature_ID, cv, control_cv)])
  training[, c("cv", "control_cv") := NULL]
  training <- merge(training, dispersion_meta, by = c("dataset", "raw_feature_ID"), all.x = TRUE, sort = FALSE)
  saveRDS(training, training_checkpoint, compress = "xz")
  saveRDS(timewise, timewise_checkpoint, compress = "xz")
  cat("saved_platform_checkpoints;training_rows=", nrow(training),
      ";timewise_rows=", nrow(timewise), "\n", sep = "")
}

diagnostic_pdf <- file.path(out_dir, "METAB_meta_regression_diagnostics.pdf")
grDevices::pdf(diagnostic_pdf)
on.exit(try(grDevices::dev.off(), silent = TRUE), add = TRUE)
cat("metab_meta_regression_begin\n"); flush.console()
# The released helper assumes its diagnostic model-count table always has a
# third row and can fail *after* all models have completed. Clone the official
# function in memory and guard only that row-label assignment; model calls and
# returned statistics are otherwise byte-for-byte the released expressions.
metareg_fn <- get("metab_meta_regression", envir = asNamespace("MotrpacRatTraining6mo"))
metareg_body <- as.list(body(metareg_fn))
diagnostic_line <- which(vapply(metareg_body, function(expr) {
  identical(paste(deparse(expr), collapse = " "), "rownames(metareg_run_table)[3] = \"FE\"")
}, logical(1)))
if (length(diagnostic_line) != 1L) stop("Could not locate official diagnostic row-name statement")
metareg_body[[diagnostic_line]] <- quote({
  if (nrow(metareg_run_table) >= 3L) rownames(metareg_run_table)[3] <- "FE"
})
body(metareg_fn) <- as.call(metareg_body)
# When a tissue has only one platform there are no cross-platform duplicate
# metabolites. The official function's intended output is therefore the
# unchanged recomputed training table, but its diagnostic plot calls log10()
# on an empty list before reaching that return path.
platform_presence <- table(timewise$metabolite_refmet, timewise$dataset)
redundant_metabolites <- rownames(platform_presence)[rowSums(platform_presence > 0) > 1L]
if (!length(redundant_metabolites)) {
  cat("no_cross_platform_duplicates;meta_regression_not_required\n")
  meta <- list(training_meta_regression = as.data.frame(training))
} else {
  meta <- metareg_fn(
    tissue = package_tissue,
    timewise_input = as.data.frame(timewise),
    training_input = as.data.frame(training)
  )
}
grDevices::dev.off()

result <- as.data.table(meta$training_meta_regression)
if (!"p_value" %in% names(result)) stop("Meta-regression result has no p_value")
result[, figure_tissue := tissue_arg]
result[, paper_method_recomputed_bh := stats::p.adjust(as.numeric(p_value), method = "BH")]
result[, analysis_method := "dataset-specific limma moderated F by sex; Fisher combination; official cross-platform metabolite meta-regression"]
result[, analysis_recomputed_at := format(Sys.time(), tz = "Asia/Shanghai", usetz = TRUE)]

prefix <- paste0("METAB_", tissue_arg, "_paper_method_recomputed")
rds_path <- file.path(out_dir, paste0(prefix, ".rds"))
csv_path <- file.path(out_dir, paste0(prefix, ".csv.gz"))
manifest_path <- file.path(out_dir, paste0(prefix, "_manifest.tsv"))
saveRDS(result, rds_path, compress = "xz")
fwrite(result, csv_path, compress = "gzip", na = "")

manifest <- data.frame(
  key = c("assay", "tissue", "method", "features", "finite_p_values",
          "bh_lt_0_05_provisional", "platform_training_rows", "platform_timewise_rows",
          "runtime_seconds", "MotrpacRatTraining6mo_version", "MotrpacRatTraining6moData_version",
          "limma_version", "metafor_version", "nloptr_version", "rds_path", "csv_path"),
  value = c("METAB", tissue_arg, unique(result$analysis_method), nrow(result),
            sum(is.finite(as.numeric(result$p_value))),
            sum(result$paper_method_recomputed_bh < 0.05, na.rm = TRUE),
            nrow(training), nrow(timewise), as.numeric(difftime(Sys.time(), started, units = "secs")),
            as.character(packageVersion("MotrpacRatTraining6mo")),
            as.character(packageVersion("MotrpacRatTraining6moData")),
            as.character(packageVersion("limma")), as.character(packageVersion("metafor")),
            as.character(packageVersion("nloptr")), normalizePath(rds_path, winslash = "/"),
            normalizePath(csv_path, winslash = "/")),
  stringsAsFactors = FALSE
)
write.table(manifest, manifest_path, sep = "\t", row.names = FALSE, quote = FALSE)
cat("features=", nrow(result), "\n", sep = "")
cat("bh_lt_0_05_provisional=", sum(result$paper_method_recomputed_bh < 0.05, na.rm = TRUE), "\n", sep = "")
cat("rds_path=", normalizePath(rds_path, winslash = "/"), "\n", sep = "")
```
