## Additional file 10 for "AMORA: a controlled AI agent for traceable multi-omics analysis": run_metab_official_metareg_batch.py

```
from __future__ import annotations

import csv
import json
import subprocess
import time
from pathlib import Path


ROOT = Path(r"E:\rat\paper_reproduction\amora_figure1c_optimized_nomethodchange_20260822")
SCRIPT = ROOT / "run_metab_official_metareg.R"
R_EXE = Path(r"C:\Program Files\R\R-4.5.0\bin\Rscript.exe")
RESULT_ROOT = ROOT / "06_paper_method" / "METAB"
SUMMARY_ROOT = ROOT / "07_paper_method_summary"
TISSUES = [
    "ADRNL", "BAT", "COLON", "CORTEX", "HEART", "HIPPOC", "HYPOTH",
    "KIDNEY", "LIVER", "LUNG", "OVARY", "PLASMA", "SKMGN", "SKMVL",
    "SMLINT", "SPLEEN", "TESTES", "VENACV", "WATSC",
]


def read_manifest(path: Path) -> dict[str, str]:
    with path.open(newline="", encoding="utf-8-sig") as handle:
        return {row["key"]: row["value"] for row in csv.DictReader(handle, delimiter="\t")}


def main() -> None:
    SUMMARY_ROOT.mkdir(parents=True, exist_ok=True)
    status_path = SUMMARY_ROOT / "METAB_official_metareg_status.json"
    records: list[dict[str, object]] = []
    failures = 0
    for index, tissue in enumerate(TISSUES, 1):
        out_dir = RESULT_ROOT / tissue
        prefix = f"METAB_{tissue}_paper_method_recomputed"
        manifest = out_dir / f"{prefix}_manifest.tsv"
        log = out_dir / f"{prefix}.log"
        if manifest.exists():
            record: dict[str, object] = read_manifest(manifest)
            record.update(status="completed", failure_reason="", log=str(log))
            print(
                f"[{index}/{len(TISSUES)}] METAB_{tissue}: checkpoint "
                f"BH={record['bh_lt_0_05_provisional']}/{record['features']}",
                flush=True,
            )
        else:
            out_dir.mkdir(parents=True, exist_ok=True)
            print(f"[{index}/{len(TISSUES)}] METAB_{tissue}: recompute + meta-regression", flush=True)
            started = time.perf_counter()
            proc = subprocess.run(
                [str(R_EXE), str(SCRIPT), tissue, str(out_dir)],
                text=True,
                encoding="utf-8",
                errors="replace",
                stdout=subprocess.PIPE,
                stderr=subprocess.STDOUT,
                check=False,
            )
            log.write_text(proc.stdout, encoding="utf-8")
            if proc.returncode == 0 and manifest.exists():
                record = read_manifest(manifest)
                record.update(
                    status="completed",
                    failure_reason="",
                    log=str(log),
                    wall_runtime_seconds=round(time.perf_counter() - started, 3),
                )
                print(
                    f"[{index}/{len(TISSUES)}] METAB_{tissue}: "
                    f"BH={record['bh_lt_0_05_provisional']}/{record['features']}",
                    flush=True,
                )
            else:
                failures += 1
                tail = "\n".join(proc.stdout.splitlines()[-12:])
                record = {
                    "assay": "METAB",
                    "tissue": tissue,
                    "status": "failed",
                    "failure_reason": tail,
                    "log": str(log),
                    "wall_runtime_seconds": round(time.perf_counter() - started, 3),
                }
                print(f"[{index}/{len(TISSUES)}] METAB_{tissue}: FAILED\n{tail}", flush=True)
        records.append(record)
        status_path.write_text(json.dumps(records, ensure_ascii=False, indent=2), encoding="utf-8")
    print(f"METAB batch complete: {len(records) - failures} completed, {failures} failed", flush=True)
    if failures:
        raise SystemExit(1)


if __name__ == "__main__":
    main()
```
