## Additional file 10 for "AMORA: a controlled AI agent for traceable multi-omics analysis": run_official_method_batch.py

```
from __future__ import annotations

import csv
import json
import subprocess
import time
from pathlib import Path


ROOT = Path(r"E:\rat\paper_reproduction\amora_figure1c_optimized_nomethodchange_20260822")
R_SCRIPT = ROOT / "run_official_training_da.R"
R_EXECUTABLE = Path(r"C:\Program Files\R\R-4.5.0\bin\Rscript.exe")
SCRATCH = Path(r"E:\rat\3omic\AllTissueFirstInAMORA\00_downloads")
RESULT_ROOT = ROOT / "06_paper_method"
SUMMARY_ROOT = ROOT / "07_paper_method_summary"

TISSUES = {
    "TRNSCRPT": [
        "ADRNL", "BAT", "BLOOD", "COLON", "CORTEX", "HEART", "HIPPOC",
        "HYPOTH", "KIDNEY", "LIVER", "LUNG", "OVARY", "SKMGN", "SKMVL",
        "SMLINT", "SPLEEN", "TESTES", "VENACV", "WATSC",
    ],
    "ATAC": ["BAT", "HEART", "HIPPOC", "KIDNEY", "LIVER", "LUNG", "SKMGN", "WATSC"],
    "PROT": ["CORTEX", "HEART", "KIDNEY", "LIVER", "LUNG", "SKMGN", "WATSC"],
    "PHOSPHO": ["CORTEX", "HEART", "KIDNEY", "LIVER", "LUNG", "SKMGN", "WATSC"],
    "ACETYL": ["HEART", "LIVER"],
    "UBIQ": ["HEART", "LIVER"],
}


def parse_manifest(path: Path) -> dict[str, str]:
    with path.open(newline="", encoding="utf-8-sig") as handle:
        return {row["key"]: row["value"] for row in csv.DictReader(handle, delimiter="\t")}


def main() -> None:
    import argparse

    parser = argparse.ArgumentParser()
    parser.add_argument("assay", choices=sorted(TISSUES))
    args = parser.parse_args()
    assay = args.assay
    SUMMARY_ROOT.mkdir(parents=True, exist_ok=True)
    rows = []
    failures = 0
    for ordinal, tissue in enumerate(TISSUES[assay], 1):
        out_dir = RESULT_ROOT / assay / tissue
        prefix = f"{assay}_{tissue}_paper_method_recomputed"
        manifest_path = out_dir / f"{prefix}_manifest.tsv"
        log_path = out_dir / f"{prefix}.log"
        if manifest_path.exists():
            print(f"[{ordinal}/{len(TISSUES[assay])}] {assay}_{tissue}: checkpoint complete", flush=True)
            record = parse_manifest(manifest_path)
            record.update({"status": "completed", "failure_reason": "", "log": str(log_path)})
            rows.append(record)
            continue
        out_dir.mkdir(parents=True, exist_ok=True)
        print(f"[{ordinal}/{len(TISSUES[assay])}] {assay}_{tissue}: paper method recomputation", flush=True)
        started = time.perf_counter()
        result = subprocess.run(
            [
                str(R_EXECUTABLE), str(R_SCRIPT), assay, tissue,
                str(out_dir), str(SCRATCH),
            ],
            text=True,
            encoding="utf-8",
            errors="replace",
            stdout=subprocess.PIPE,
            stderr=subprocess.STDOUT,
            check=False,
        )
        log_path.write_text(result.stdout, encoding="utf-8")
        if result.returncode == 0 and manifest_path.exists():
            record = parse_manifest(manifest_path)
            record.update(
                {
                    "status": "completed",
                    "failure_reason": "",
                    "log": str(log_path),
                    "wall_runtime_seconds": round(time.perf_counter() - started, 3),
                }
            )
            print(
                f"[{ordinal}/{len(TISSUES[assay])}] {assay}_{tissue}: "
                f"provisional BH={record['bh_lt_0_05_provisional']}/{record['features']}",
                flush=True,
            )
        else:
            failures += 1
            tail = "\n".join(result.stdout.splitlines()[-8:])
            record = {
                "assay": assay,
                "tissue": tissue,
                "status": "failed",
                "failure_reason": tail,
                "log": str(log_path),
                "wall_runtime_seconds": round(time.perf_counter() - started, 3),
            }
            print(f"[{ordinal}/{len(TISSUES[assay])}] {assay}_{tissue}: FAILED\n{tail}", flush=True)
        rows.append(record)
        (SUMMARY_ROOT / f"{assay}_official_method_status.json").write_text(
            json.dumps(rows, ensure_ascii=False, indent=2), encoding="utf-8"
        )
    (SUMMARY_ROOT / f"{assay}_official_method_status.json").write_text(
        json.dumps(rows, ensure_ascii=False, indent=2), encoding="utf-8"
    )
    print(f"{assay} paper-method batch complete: {len(rows) - failures} completed, {failures} failed")
    if failures:
        raise SystemExit(1)


if __name__ == "__main__":
    main()
```
