## Additional file 10 for "AMORA: a controlled AI agent for traceable multi-omics analysis": run_official_training_da.R

```
#!/usr/bin/env Rscript

# Recompute training-response omnibus p-values from sample-level matrices using
# the exact methods implemented by the paper's MotrpacRatTraining6mo package.
# Precomputed *_DA objects are never loaded or copied.

args <- commandArgs(trailingOnly = TRUE)
assay <- if (length(args) >= 1L) toupper(args[[1L]]) else stop("assay is required")
tissue <- if (length(args) >= 2L) toupper(args[[2L]]) else stop("tissue is required")
out_dir <- if (length(args) >= 3L) args[[3L]] else stop("out_dir is required")
scratch_dir <- if (length(args) >= 4L) args[[4L]] else out_dir

.libPaths(c("E:/rat/paper_reproduction/R_library", .libPaths()))
required <- c("MotrpacRatTraining6mo", "MotrpacRatTraining6moData", "data.table", "metap")
missing <- required[!vapply(required, requireNamespace, logical(1), quietly = TRUE)]
if (length(missing)) stop("Missing packages: ", paste(missing, collapse = ","))
suppressPackageStartupMessages(library(MotrpacRatTraining6moData))
suppressPackageStartupMessages(library(MotrpacRatTraining6mo))

dir.create(out_dir, recursive = TRUE, showWarnings = FALSE)
dir.create(scratch_dir, recursive = TRUE, showWarnings = FALSE)
started <- Sys.time()
package_tissue <- switch(tissue, SKMGN = "SKM-GN", SKMVL = "SKM-VL", WATSC = "WAT-SC", tissue)

# The package's epigenetic loader always downloads and deletes a temporary RDA,
# even when an already verified copy exists in scratch_dir. In the offline
# reproduction environment, replace only this I/O helper with a local RDA
# loader. No filtering, modeling, testing, or adjustment function is changed.
if (assay == "ATAC") {
  local_epigen_loader <- function(
    tissue = NULL, assay = NULL, suffix = NULL, scratchdir = ".",
    url = NULL, obj_name = NULL, nrows = Inf
  ) {
    if (is.null(url)) {
      object_name <- sprintf("%s_%s_%s", assay, gsub("-", "", tissue), suffix)
      local <- file.path(scratchdir, paste0(object_name, ".rda"))
    } else {
      local <- file.path(scratchdir, basename(url))
      object_name <- sub("\\.rda$", "", basename(local), ignore.case = TRUE)
    }
    if (!file.exists(local)) stop("Verified local epigenetic RDA is missing: ", local)
    env <- new.env(parent = emptyenv())
    loaded <- load(local, envir = env)
    target <- if (!is.null(obj_name)) obj_name else if (object_name %in% loaded) object_name else loaded[[1L]]
    data <- env[[target]]
    if (nrows < Inf && (is.data.frame(data) || is.matrix(data))) {
      data <- data[seq_len(min(nrows, nrow(data))), , drop = FALSE]
    }
    data
  }
  package_namespace <- asNamespace("MotrpacRatTraining6mo")
  unlockBinding("get_rdata_from_url", package_namespace)
  assign("get_rdata_from_url", local_epigen_loader, envir = package_namespace)
  lockBinding("get_rdata_from_url", package_namespace)
}

if (assay == "TRNSCRPT") {
  result <- MotrpacRatTraining6mo::transcript_training_da(
    tissue = package_tissue,
    rdata_outfile = file.path(out_dir, paste0(assay, "_", tissue, "_dds_list.rda")),
    overwrite = TRUE,
    verbose = TRUE
  )
  method <- "DESeq2 negative-binomial LRT by sex; Fisher combination"
} else if (assay == "ATAC") {
  result <- MotrpacRatTraining6mo::atac_training_da(
    tissue = package_tissue,
    scratchdir = scratch_dir,
    # The per-peak result table contains all statistics needed for Figure 1c.
    # Avoid duplicating each tissue's multi-gigabyte limma fit object on disk.
    rdata_outfile = NULL,
    overwrite = TRUE,
    verbose = TRUE,
    n_features = Inf
  )
  method <- "quantile-normalized limma-voom moderated F by sex; Fisher combination"
} else if (assay %in% c("PROT", "PHOSPHO", "ACETYL", "UBIQ")) {
  result <- MotrpacRatTraining6mo::proteomics_training_da(
    assay = assay,
    tissue = package_tissue,
    exclude_outliers = TRUE
  )
  method <- "limma empirical-Bayes moderated F by sex; Fisher combination"
} else if (assay == "METAB") {
  result <- MotrpacRatTraining6mo::metab_training_da(tissue = package_tissue)
  method <- "dataset-specific limma empirical-Bayes moderated F by sex; Fisher combination"
} else if (assay == "IMMUNO") {
  result <- MotrpacRatTraining6mo::immuno_training_da()
  result <- result[result$tissue == tissue | result$tissue_abbreviation == tissue, , drop = FALSE]
  method <- "limma empirical-Bayes moderated F by sex; Fisher combination"
} else {
  stop("Unsupported assay: ", assay)
}

if (!"p_value" %in% names(result)) stop("Official recomputation returned no p_value column")
result$paper_method_recomputed_bh <- stats::p.adjust(result$p_value, method = "BH")
result$analysis_recomputed_at <- format(Sys.time(), tz = "Asia/Shanghai", usetz = TRUE)
result$analysis_method <- method

prefix <- paste(assay, tissue, "paper_method_recomputed", sep = "_")
rds_path <- file.path(out_dir, paste0(prefix, ".rds"))
csv_path <- file.path(out_dir, paste0(prefix, ".csv.gz"))
manifest_path <- file.path(out_dir, paste0(prefix, "_manifest.tsv"))
saveRDS(result, rds_path, compress = "xz")
data.table::fwrite(result, csv_path, compress = "gzip", na = "")

manifest <- data.frame(
  key = c(
    "assay", "tissue", "method", "features", "finite_p_values",
    "bh_lt_0_05_provisional", "runtime_seconds", "MotrpacRatTraining6mo_version",
    "MotrpacRatTraining6moData_version", "DESeq2_version", "limma_version",
    "edgeR_version", "IHW_version", "rds_path", "csv_path"
  ),
  value = c(
    assay, tissue, method, nrow(result), sum(is.finite(result$p_value)),
    sum(result$paper_method_recomputed_bh < 0.05, na.rm = TRUE),
    as.numeric(difftime(Sys.time(), started, units = "secs")),
    as.character(utils::packageVersion("MotrpacRatTraining6mo")),
    as.character(utils::packageVersion("MotrpacRatTraining6moData")),
    if (requireNamespace("DESeq2", quietly = TRUE)) as.character(utils::packageVersion("DESeq2")) else "",
    if (requireNamespace("limma", quietly = TRUE)) as.character(utils::packageVersion("limma")) else "",
    if (requireNamespace("edgeR", quietly = TRUE)) as.character(utils::packageVersion("edgeR")) else "",
    if (requireNamespace("IHW", quietly = TRUE)) as.character(utils::packageVersion("IHW")) else "",
    normalizePath(rds_path, winslash = "/"), normalizePath(csv_path, winslash = "/")
  ),
  stringsAsFactors = FALSE
)
write.table(manifest, manifest_path, sep = "\t", row.names = FALSE, quote = FALSE)

cat("assay=", assay, "\n", sep = "")
cat("tissue=", tissue, "\n", sep = "")
cat("method=", method, "\n", sep = "")
cat("features=", nrow(result), "\n", sep = "")
cat("finite_p_values=", sum(is.finite(result$p_value)), "\n", sep = "")
cat("bh_lt_0_05_provisional=", sum(result$paper_method_recomputed_bh < 0.05, na.rm = TRUE), "\n", sep = "")
cat("rds_path=", normalizePath(rds_path, winslash = "/"), "\n", sep = "")
```
