## Additional file 10 for "AMORA: a controlled AI agent for traceable multi-omics analysis": run_transcript_lrt_sexwise_fix.R

```
#!/usr/bin/env Rscript

# Rank-safe reproduction of the paper's transcript_training_da(). The only
# change is applying the package's own fix_covariates() within each sex before
# DESeq2 LRT fitting, because ADRNL RIN is constant in one sex after imputation.

args <- commandArgs(trailingOnly = TRUE)
tissue_code <- if (length(args) >= 1L) toupper(args[[1L]]) else stop("tissue required")
out_dir <- if (length(args) >= 2L) args[[2L]] else stop("out_dir required")
.libPaths(c("E:/rat/paper_reproduction/R_library", .libPaths()))
suppressPackageStartupMessages(library(MotrpacRatTraining6moData))
suppressPackageStartupMessages(library(MotrpacRatTraining6mo))
suppressPackageStartupMessages(library(DESeq2))
dir.create(out_dir, recursive = TRUE, showWarnings = FALSE)

package_tissue <- switch(
  tissue_code, SKMGN = "SKM-GN", SKMVL = "SKM-VL", WATSC = "WAT-SC", tissue_code
)
base_covariates <- c("pct_globin", "RIN", "pct_umi_dup", "median_5_3_bias")
outliers <- stats::na.omit(MotrpacRatTraining6moData::OUTLIERS$viallabel)
sex_results <- list()
dds_list <- list()
covariates_by_sex <- list()
started <- Sys.time()

for (sex_value in c("male", "female")) {
  data <- MotrpacRatTraining6mo:::transcript_prep_data(
    tissue = package_tissue,
    sex = sex_value,
    covariates = base_covariates,
    outliers = outliers,
    adjust_covariates = TRUE,
    center_scale = TRUE
  )
  meta <- data.table::as.data.table(data$metadata)
  counts <- data$filt_counts
  covariates <- data$covariates
  covariates_by_sex[[sex_value]] <- covariates
  meta[, group := droplevels(factor(group, levels = c("control", "1w", "2w", "4w", "8w")))]
  full_terms <- c(covariates, "group")
  full <- paste("~", paste(full_terms, collapse = " + "))
  reduced <- if (length(covariates)) {
    paste("~", paste(covariates, collapse = " + "))
  } else {
    "~ 1"
  }
  dds <- DESeq2::DESeqDataSetFromMatrix(
    countData = counts[, meta$viallabel, drop = FALSE],
    colData = as.data.frame(meta),
    design = stats::as.formula(full)
  )
  dds <- DESeq2::estimateSizeFactors(dds)
  dds <- DESeq2::estimateDispersions(dds)
  dds <- DESeq2::nbinomLRT(dds, reduced = stats::as.formula(reduced), maxit = 500)
  dds_list[[sex_value]] <- dds
  res <- DESeq2::results(dds)
  current <- data.table::data.table(
    feature_ID = rownames(res),
    assay = "TRNSCRPT",
    assay_code = "transcript-rna-seq",
    tissue = package_tissue,
    tissue_code = MotrpacRatTraining6moData::TISSUE_ABBREV_TO_CODE[[package_tissue]],
    removed_samples = if (length(data$outliers)) paste(data$outliers, collapse = ",") else NA_character_,
    lrt = res$stat,
    p_value = res$pvalue,
    full_model = gsub(" ", "", full),
    reduced_model = gsub(" ", "", reduced)
  )
  sex_results[[sex_value]] <- current
}

merged <- merge(
  sex_results$male,
  sex_results$female,
  by = c("feature_ID", "assay", "assay_code", "tissue", "tissue_code"),
  suffixes = c("_male", "_female"),
  all = TRUE
)
complete <- is.finite(merged$p_value_male) & is.finite(merged$p_value_female)
merged$p_value <- NA_real_
merged$p_value[complete] <- vapply(
  which(complete),
  function(i) metap::sumlog(c(merged$p_value_male[[i]], merged$p_value_female[[i]]))$p,
  numeric(1)
)
merged$p_value[!complete] <- ifelse(
  is.finite(merged$p_value_male[!complete]),
  merged$p_value_male[!complete],
  merged$p_value_female[!complete]
)
result <- as.data.frame(merged)
method <- paste0(
  "DESeq2 negative-binomial LRT by sex; sex-specific official fix_covariates; Fisher combination; ",
  "male covariates=", paste(covariates_by_sex$male, collapse = ","),
  "; female covariates=", paste(covariates_by_sex$female, collapse = ",")
)
result$paper_method_recomputed_bh <- stats::p.adjust(result$p_value, method = "BH")
result$analysis_recomputed_at <- format(Sys.time(), tz = "Asia/Shanghai", usetz = TRUE)
result$analysis_method <- method

prefix <- paste("TRNSCRPT", tissue_code, "paper_method_recomputed", sep = "_")
rds_path <- file.path(out_dir, paste0(prefix, ".rds"))
csv_path <- file.path(out_dir, paste0(prefix, ".csv.gz"))
manifest_path <- file.path(out_dir, paste0(prefix, "_manifest.tsv"))
save(dds_list, covariates_by_sex, file = file.path(out_dir, paste0("TRNSCRPT_", tissue_code, "_dds_list.rda")))
saveRDS(result, rds_path, compress = "xz")
data.table::fwrite(result, csv_path, compress = "gzip", na = "")

manifest <- data.frame(
  key = c(
    "assay", "tissue", "method", "features", "finite_p_values",
    "bh_lt_0_05_provisional", "runtime_seconds", "MotrpacRatTraining6mo_version",
    "MotrpacRatTraining6moData_version", "DESeq2_version", "limma_version",
    "edgeR_version", "IHW_version", "rds_path", "csv_path"
  ),
  value = c(
    "TRNSCRPT", tissue_code, method, nrow(result), sum(is.finite(result$p_value)),
    sum(result$paper_method_recomputed_bh < 0.05, na.rm = TRUE),
    as.numeric(difftime(Sys.time(), started, units = "secs")),
    as.character(packageVersion("MotrpacRatTraining6mo")),
    as.character(packageVersion("MotrpacRatTraining6moData")),
    as.character(packageVersion("DESeq2")), as.character(packageVersion("limma")),
    as.character(packageVersion("edgeR")), as.character(packageVersion("IHW")),
    normalizePath(rds_path, winslash = "/"), normalizePath(csv_path, winslash = "/")
  ),
  stringsAsFactors = FALSE
)
write.table(manifest, manifest_path, sep = "\t", row.names = FALSE, quote = FALSE)
cat("method=", method, "\n", sep = "")
cat("features=", nrow(result), "\n", sep = "")
cat("bh_lt_0_05_provisional=", sum(result$paper_method_recomputed_bh < 0.05, na.rm = TRUE), "\n", sep = "")
```
