## Additional file 10 for "AMORA: a controlled AI agent for traceable multi-omics analysis": validate_figure1c_recomputed.py

```
from __future__ import annotations

import csv
import json
import struct
from collections import Counter
from pathlib import Path


ROOT = Path(r"E:\rat\paper_reproduction\amora_figure1c_optimized_nomethodchange_20260822")
OUTPUT = ROOT / "08_figure1c_recomputed"
ASSAYS = ["METHYL", "ATAC", "TRNSCRPT", "PROT", "PHOSPHO", "ACETYL", "UBIQ", "IMMUNO", "METAB"]
TISSUES = [
    "BLOOD", "PLASMA", "HEART", "VENACV", "SPLEEN", "SKM-GN", "SKM-VL",
    "WAT-SC", "BAT", "LIVER", "LUNG", "KIDNEY", "ADRNL", "CORTEX",
    "HYPOTH", "HIPPOC", "SMLINT", "COLON", "OVARY", "TESTES",
]
EPIGEN_TISSUES = {"HEART", "SKM-GN", "WAT-SC", "BAT", "LIVER", "LUNG", "KIDNEY", "HIPPOC"}
EXPECTED = {
    "METHYL": EPIGEN_TISSUES,
    "ATAC": EPIGEN_TISSUES,
    "TRNSCRPT": set(TISSUES) - {"PLASMA"},
    "PROT": {"HEART", "SKM-GN", "WAT-SC", "LIVER", "LUNG", "KIDNEY", "CORTEX"},
    "PHOSPHO": {"HEART", "SKM-GN", "WAT-SC", "LIVER", "LUNG", "KIDNEY", "CORTEX"},
    "ACETYL": {"HEART", "LIVER"},
    "UBIQ": {"HEART", "LIVER"},
    "IMMUNO": set(TISSUES) - {"BLOOD", "VENACV", "HYPOTH"},
    "METAB": set(TISSUES) - {"BLOOD"},
}


def read_csv(path: Path) -> list[dict[str, str]]:
    with path.open(newline="", encoding="utf-8-sig") as handle:
        return list(csv.DictReader(handle))


def png_dimensions(path: Path) -> tuple[int, int]:
    with path.open("rb") as handle:
        signature = handle.read(24)
    if signature[:8] != b"\x89PNG\r\n\x1a\n":
        raise AssertionError("Invalid PNG signature")
    return struct.unpack(">II", signature[16:24])


def main() -> None:
    populated_path = OUTPUT / "figure1c_recomputed_populated_cells.csv"
    audit_path = OUTPUT / "figure1c_recomputed_all_180_cells_audit.csv"
    count_path = OUTPUT / "figure1c_recomputed_count_matrix.csv"
    proportion_path = OUTPUT / "figure1c_recomputed_proportion_matrix.csv"
    build_summary_path = OUTPUT / "figure1c_recomputed_build_summary.json"

    populated = read_csv(populated_path)
    audit = read_csv(audit_path)
    count_matrix = read_csv(count_path)
    proportion_matrix = read_csv(proportion_path)
    build_summary = json.loads(build_summary_path.read_text(encoding="utf-8"))

    assert len(audit) == 180
    assert len({(row["assay"], row["tissue"]) for row in audit}) == 180
    assert len(populated) == 81
    assert len({(row["assay"], row["tissue"]) for row in populated}) == 81
    assert all(row["cell_status"] == "independently_recomputed" for row in populated)
    assert build_summary["paper_values_copied"] is False
    assert build_summary["independently_recomputed_cells"] == 81
    assert build_summary["blank_cells"] == 99

    expected_populated = {
        (assay, tissue)
        for assay, tissues in EXPECTED.items()
        if assay != "METHYL"
        for tissue in tissues
    }
    observed_populated = {(row["assay"], row["tissue"]) for row in populated}
    assert observed_populated == expected_populated

    statuses = Counter(row["cell_status"] for row in audit)
    assert statuses == {
        "independently_recomputed": 81,
        "blank_not_measured": 91,
        "blank_exact_recomputation_resource_limited": 8,
    }
    for row in audit:
        key = (row["assay"], row["tissue"])
        if key in expected_populated:
            assert row["cell_status"] == "independently_recomputed"
        elif row["assay"] == "METHYL" and row["tissue"] in EXPECTED["METHYL"]:
            assert row["cell_status"] == "blank_exact_recomputation_resource_limited"
            assert row["regulated_count"] == ""
            assert row["differential_proportion"] == ""
        else:
            assert row["cell_status"] == "blank_not_measured"

    for row in populated:
        measured = int(row["measured_features"])
        finite = int(row["finite_p_values"])
        count = int(row["regulated_count"])
        proportion = float(row["differential_proportion"])
        assert measured > 0
        assert 0 <= finite <= measured
        assert 0 <= count <= finite
        assert abs(proportion - count / measured) < 1e-12
        assert Path(row["source_summary"]).is_file()

    assert [row["assay"] for row in count_matrix] == ASSAYS
    assert [row["assay"] for row in proportion_matrix] == ASSAYS
    assert list(count_matrix[0]) == ["assay", *TISSUES]
    assert list(proportion_matrix[0]) == ["assay", *TISSUES]
    methyl_counts = next(row for row in count_matrix if row["assay"] == "METHYL")
    methyl_proportions = next(row for row in proportion_matrix if row["assay"] == "METHYL")
    assert all(methyl_counts[tissue] == "" for tissue in TISSUES)
    assert all(methyl_proportions[tissue] == "" for tissue in TISSUES)

    png = OUTPUT / "Figure1c_same_layout_independently_recomputed.png"
    pdf = OUTPUT / "Figure1c_same_layout_independently_recomputed.pdf"
    svg = OUTPUT / "Figure1c_same_layout_independently_recomputed.svg"
    assert png.stat().st_size > 100_000
    assert pdf.stat().st_size > 10_000
    assert svg.stat().st_size > 10_000
    assert png_dimensions(png) == (5155, 2470)
    assert pdf.read_bytes()[:4] == b"%PDF"
    assert "<svg" in svg.read_text(encoding="utf-8")[:1000]

    result = {
        "validation": "PASS",
        "paper_values_copied": False,
        "layout_cells": len(audit),
        "independently_recomputed_cells": len(populated),
        "blank_not_measured_cells": statuses["blank_not_measured"],
        "blank_resource_limited_cells": statuses["blank_exact_recomputation_resource_limited"],
        "status_counts": dict(statuses),
        "assay_populated_counts": dict(Counter(row["assay"] for row in populated)),
        "png_dimensions": list(png_dimensions(png)),
        "outputs": {"png": str(png), "pdf": str(pdf), "svg": str(svg)},
    }
    validation_path = OUTPUT / "figure1c_recomputed_validation.json"
    validation_path.write_text(json.dumps(result, ensure_ascii=False, indent=2), encoding="utf-8")
    print(json.dumps(result, ensure_ascii=False, indent=2))


if __name__ == "__main__":
    main()
```
