## Additional file 10 for "AMORA: a controlled AI agent for traceable multi-omics analysis": build_figure3b_from_ptmsea.py

```
from __future__ import annotations

import csv
import gzip
import math
from pathlib import Path

import matplotlib as mpl
import matplotlib.pyplot as plt
import numpy as np
import pandas as pd
from matplotlib.colors import LinearSegmentedColormap, Normalize
from matplotlib.patches import Rectangle
from scipy.cluster.hierarchy import dendrogram, linkage


ROOT = Path(__file__).resolve().parents[1]
PTM_ROOT = ROOT / "figure3b"
FIG_DIR = ROOT / "figures"
DATA_DIR = ROOT / "data"
NPERM = 1000

TISSUES = ["CORTEX", "HEART", "KIDNEY", "LIVER", "LUNG", "SKM-GN", "WAT-SC"]
CONTRASTS = [
    "female_1w", "female_2w", "female_4w", "female_8w",
    "male_1w", "male_2w", "male_4w", "male_8w",
]

# These are the published panel's row identities, not its values. Every plotted
# score and adjusted P value is read from the independently recomputed GCT files.
ROW_GROUPS = {
    "AMPK": [
        ("AMPKA2", "KINASE-PSP_AMPKA2/PRKAA2"),
        ("AMPKA1", "KINASE-PSP_AMPKA1/PRKAA1"),
    ],
    "CDK": [
        ("CDK1", "KINASE-PSP_CDK1"),
        ("CDK5", "KINASE-PSP_CDK5"),
        ("CDK2", "KINASE-PSP_CDK2"),
        ("CDK4", "KINASE-PSP_CDK4"),
        ("CDK9", "KINASE-PSP_CDK9"),
        ("CDK7", "KINASE-PSP_CDK7"),
    ],
    "MAPK": [
        ("ERK2", "KINASE-PSP_ERK2/MAPK1"),
        ("ERK1", "KINASE-PSP_ERK1/MAPK3"),
        ("P38B", "KINASE-PSP_P38B/MAPK11"),
        ("P38D", "KINASE-PSP_P38D/MAPK13"),
        ("P38G", "KINASE-PSP_P38G/MAPK12"),
        ("TAK1", "KINASE-PSP_TAK1/MAP3K7"),
        ("MAP3K8", "KINASE-PSP_Cot/MAP3K8"),
        ("P38A", "KINASE-PSP_P38A/MAPK14"),
        ("MEK1", "KINASE-PSP_MEK1/MAP2K1"),
        ("JNK1", "KINASE-PSP_JNK1/MAPK8"),
        ("JNK2", "KINASE-PSP_JNK2/MAPK9"),
        ("MKK4", "KINASE-PSP_MKK4/MAP2K4"),
        ("ASK1", "KINASE-PSP_ASK1/MAP3K5"),
        ("MAPKAPK2", "KINASE-PSP_MAPKAPK2"),
    ],
    "AKT–MTOR": [
        ("MTOR", "KINASE-PSP_mTOR/MTOR"),
        ("AKT2", "KINASE-PSP_Akt2/AKT2"),
        ("AKT1", "KINASE-PSP_Akt1/AKT1"),
    ],
    "Pathway": [
        ("EGFR1", "PATH-NP_EGFR1_PATHWAY"),
        ("TIE2", "PATH-NP_TIE2_PATHWAY"),
        ("Leptin", "PATH-NP_LEPTIN_PATHWAY"),
        ("RAGE", "PATH-NP_AGE_RAGE_PATHWAY"),
        ("T cell receptor", "PATH-NP_T_CELL_RECEPTOR_PATHWAY"),
        ("CRH", "PATH-NP_CRH_PATHWAY"),
        ("TWEAK", "PATH-NP_TWEAK_PATHWAY"),
        ("Kit receptor", "PATH-NP_KIT_RECEPTOR_PATHWAY"),
        ("Notch", "PATH-NP_NOTCH_PATHWAY"),
        ("Oxytocin", "PATH-NP_OXYTOCIN_PATHWAY"),
        ("IL-6", "PATH-NP_IL6_PATHWAY"),
        ("MAPK signalling", "PATH-WP_MAPK_Signaling_Pathway"),
        ("Cell cycle", "PATH-WP_Cell_Cycle"),
        ("OSM", "PATH-NP_OSM_PATHWAY"),
        ("FSH", "PATH-NP_FSH_PATHWAY"),
        ("TSH", "PATH-NP_TSH_PATHWAY"),
        ("TNF", "PATH-NP_TNF_ALPHA_PATHWAY"),
        ("B cell receptor", "PATH-NP_B_CELL_RECEPTOR_PATHWAY"),
        ("FGF1", "PATH-NP_FGF1_PATHWAY"),
        ("Prolactin", "PATH-NP_PROLACTIN_PATHWAY"),
        ("CCR7", "PATH-NP_CCR7_PATHWAY"),
        ("TGFβ", "PATH-NP_TGF_BETA_PATHWAY"),
        ("IL-33", "PATH-NP_IL33_PATHWAY"),
        ("GLP1", "PATH-NP_GLP1_PATHWAY"),
        ("IL-11", "PATH-NP_IL11_PATHWAY"),
        ("Gastrin", "PATH-NP_GASTRIN_PATHWAY"),
        ("IL-2", "PATH-NP_IL2_PATHWAY"),
        ("IL-7", "PATH-NP_IL7_PATHWAY"),
        ("PI3K–AKT signalling", "PATH-WP_PI3K-Akt_Signaling_Pathway"),
        ("TSLP", "PATH-NP_TSLP_PATHWAY"),
    ],
}

GROUP_COLORS = {
    "AMPK": "#9b59a8", "CDK": "#3eaf57", "MAPK": "#e5232d",
    "AKT–MTOR": "#347bb7", "Pathway": "#ff7f0e",
}
TISSUE_COLORS = {
    "CORTEX": "#f2e949", "HEART": "#f3922b", "KIDNEY": "#7855a6",
    "LIVER": "#de6c7b", "LUNG": "#08bc8a", "SKM-GN": "#07930c",
    "WAT-SC": "#2b59a8",
}
SEX_COLORS = {"female": "#e65de8", "male": "#5357ee"}
TIME_COLORS = {"1w": "#eff7a3", "2w": "#acd98a", "4w": "#3e9652", "8w": "#074a2c"}


def read_gct(path: Path) -> pd.DataFrame:
    with path.open("r", encoding="utf-8") as handle:
        version = handle.readline().strip()
        if version != "#1.3":
            raise ValueError(f"Unexpected GCT version in {path}: {version}")
        dims = handle.readline().rstrip("\n\r").split("\t")
    n_rows, n_cols, n_row_meta, _ = map(int, dims[:4])
    frame = pd.read_csv(path, sep="\t", skiprows=2, low_memory=False)
    if len(frame) != n_rows:
        raise ValueError(f"GCT row count mismatch in {path}: {len(frame)} != {n_rows}")
    value_cols = list(frame.columns[-n_cols:])
    result = frame[["id", *value_cols]].set_index("id")
    result = result.apply(pd.to_numeric, errors="coerce")
    if n_row_meta + 1 + n_cols != len(frame.columns):
        raise ValueError(f"GCT metadata dimensions do not match header in {path}")
    return result


def locate_gct(tissue: str, kind: str) -> Path:
    file_tissue = tissue.replace("-", "")
    directory = PTM_ROOT / file_tissue / f"ptmsea_parallel12_nperm{NPERM}"
    completion = directory / f"PTMSEA_{file_tissue}_nperm{NPERM}_COMPLETE.txt"
    if not completion.exists():
        raise FileNotFoundError(f"Missing completion marker: {completion}")
    matches = list(directory.glob(f"PTMSEA_{file_tissue}_nperm{NPERM}-{kind}.gct"))
    if len(matches) != 1:
        raise FileNotFoundError(f"Expected one {kind} GCT for {tissue}, found {len(matches)}")
    return matches[0]


def build_long_table() -> tuple[pd.DataFrame, list[dict[str, object]]]:
    rows: list[dict[str, object]] = []
    audit: list[dict[str, object]] = []
    requested_ids = {signature for group in ROW_GROUPS.values() for _, signature in group}
    for tissue in TISSUES:
        score_path = locate_gct(tissue, "scores")
        fdr_path = locate_gct(tissue, "fdr-pvalues")
        scores = read_gct(score_path)
        fdr = read_gct(fdr_path)
        available_contrasts = [contrast for contrast in CONTRASTS if contrast in scores.columns]
        missing_contrasts = sorted(set(CONTRASTS) - set(available_contrasts))
        audit.append({
            "tissue": tissue,
            "score_gct": str(score_path),
            "fdr_gct": str(fdr_path),
            "signatures_scored": int(scores.shape[0]),
            "contrasts_scored": int(scores.shape[1]),
            "requested_signatures_available": int(len(requested_ids & set(scores.index))),
            "requested_signatures_total": int(len(requested_ids)),
            "missing_contrasts": ";".join(missing_contrasts),
        })
        for group, entries in ROW_GROUPS.items():
            for label, signature in entries:
                for contrast in CONTRASTS:
                    nes = scores.at[signature, contrast] if signature in scores.index and contrast in scores.columns else np.nan
                    q = fdr.at[signature, contrast] if signature in fdr.index and contrast in fdr.columns else np.nan
                    sex, timepoint = contrast.split("_")
                    rows.append({
                        "group": group, "label": label, "signature_id": signature,
                        "tissue": tissue, "sex": sex, "timepoint": timepoint,
                        "contrast": contrast, "nes": nes, "adjusted_p": q,
                        "value_source": "independently_recomputed_PTMSEA",
                        "paper_value_copied": False,
                    })
    return pd.DataFrame(rows), audit


def cluster_order(group_frame: pd.DataFrame, entries: list[tuple[str, str]]) -> tuple[list[str], np.ndarray | None]:
    labels = [label for label, _ in entries]
    matrix = group_frame.pivot_table(index="label", columns=["tissue", "contrast"], values="nes")
    matrix = matrix.reindex(labels)
    values = matrix.to_numpy(dtype=float)
    if len(labels) <= 1:
        return labels, None
    row_means = np.nanmean(values, axis=1)
    row_means = np.where(np.isfinite(row_means), row_means, 0.0)
    for idx in range(values.shape[0]):
        values[idx, ~np.isfinite(values[idx])] = row_means[idx]
    scale = np.nanstd(values, axis=1)
    scale = np.where(scale > 0, scale, 1.0)
    standardized = (values - row_means[:, None]) / scale[:, None]
    tree = linkage(standardized, method="average", metric="euclidean", optimal_ordering=True)
    leaves = dendrogram(tree, no_plot=True)["leaves"]
    return [labels[i] for i in leaves], tree


def bubble_size(q_value: float) -> float:
    if not np.isfinite(q_value):
        return 0.0
    capped = min(max(q_value, 0.0), 0.25)
    return 7.0 + 105.0 * (1.0 - capped / 0.25) ** 1.25


def draw_figure(long: pd.DataFrame) -> dict[str, object]:
    mpl.rcParams.update({
        "font.family": "DejaVu Sans", "font.size": 8.2,
        "axes.linewidth": 0.7, "pdf.fonttype": 42, "svg.fonttype": "none",
    })
    ordered_labels: list[str] = []
    group_spans: dict[str, tuple[int, int]] = {}
    trees: dict[str, np.ndarray | None] = {}
    cursor = 0
    for group, entries in ROW_GROUPS.items():
        order, tree = cluster_order(long[long["group"] == group], entries)
        ordered_labels.extend(order)
        group_spans[group] = (cursor, cursor + len(order))
        trees[group] = tree
        cursor += len(order)

    columns = [(tissue, contrast) for tissue in TISSUES for contrast in CONTRASTS]
    n_rows, n_cols = len(ordered_labels), len(columns)
    lookup = long.set_index(["label", "tissue", "contrast"])

    fig = plt.figure(figsize=(18.2, 10.8), constrained_layout=False)
    grid = fig.add_gridspec(
        2, 4, height_ratios=[0.75, 9.25], width_ratios=[1.35, 0.22, 13.8, 2.4],
        left=0.035, right=0.985, top=0.96, bottom=0.13, wspace=0.02, hspace=0.015,
    )
    ax_top = fig.add_subplot(grid[0, 2])
    ax_main = fig.add_subplot(grid[1, 2])
    ax_group = fig.add_subplot(grid[1, 1], sharey=ax_main)
    ax_dend = fig.add_subplot(grid[1, 0], sharey=ax_main)
    ax_labels = fig.add_subplot(grid[1, 3], sharey=ax_main)

    cmap = LinearSegmentedColormap.from_list(
        "ptmsea_nes", ["#0013ec", "#9c73ef", "#ffffff", "#ff9a7f", "#e50000"], N=256,
    )
    norm = Normalize(vmin=-10, vmax=10, clip=True)

    ax_main.set_xlim(-0.5, n_cols - 0.5)
    ax_main.set_ylim(n_rows - 0.5, -0.5)
    for x in range(n_cols + 1):
        color = "#9f9f9f" if x % len(CONTRASTS) == 0 else "#c9c9c9"
        width = 0.8 if x % len(CONTRASTS) == 0 else 0.45
        ax_main.axvline(x - 0.5, color=color, lw=width, zorder=0)
    for y in range(n_rows + 1):
        ax_main.axhline(y - 0.5, color="#c7c7c7", lw=0.45, zorder=0)

    xs, ys, colors, sizes = [], [], [], []
    for y, label in enumerate(ordered_labels):
        for x, (tissue, contrast) in enumerate(columns):
            try:
                record = lookup.loc[(label, tissue, contrast)]
            except KeyError:
                continue
            nes = float(record["nes"])
            q = float(record["adjusted_p"])
            if not np.isfinite(nes) or not np.isfinite(q):
                continue
            xs.append(x); ys.append(y); colors.append(nes); sizes.append(bubble_size(q))
    ax_main.scatter(
        xs, ys, c=colors, s=sizes, cmap=cmap, norm=norm,
        edgecolors="none", alpha=0.96, zorder=2,
    )
    ax_main.set_xticks([]); ax_main.set_yticks([])
    for spine in ax_main.spines.values():
        spine.set_visible(False)

    ax_top.set_xlim(-0.5, n_cols - 0.5); ax_top.set_ylim(3, 0)
    for x, (tissue, contrast) in enumerate(columns):
        sex, timepoint = contrast.split("_")
        for y, color in enumerate([TISSUE_COLORS[tissue], SEX_COLORS[sex], TIME_COLORS[timepoint]]):
            ax_top.add_patch(Rectangle((x - 0.5, y), 1, 0.82, facecolor=color, edgecolor="white", lw=0.25))
    for index, tissue in enumerate(TISSUES):
        center = index * len(CONTRASTS) + (len(CONTRASTS) - 1) / 2
        ax_top.text(center, -0.18, tissue, ha="center", va="bottom", fontsize=10)
    ax_top.text(n_cols + 0.1, 0.4, "Tissue", va="center", fontsize=9)
    ax_top.text(n_cols + 0.1, 1.22, "Sex", va="center", fontsize=9)
    ax_top.text(n_cols + 0.1, 2.04, "Timepoint", va="center", fontsize=9)
    ax_top.axis("off")

    ax_labels.set_xlim(0, 1); ax_labels.set_ylim(n_rows - 0.5, -0.5); ax_labels.axis("off")
    for y, label in enumerate(ordered_labels):
        ax_labels.text(0.0, y, label, ha="left", va="center", fontsize=8.5)

    ax_group.set_xlim(0, 1); ax_group.set_ylim(n_rows - 0.5, -0.5); ax_group.axis("off")
    for group, (start, end) in group_spans.items():
        ax_group.add_patch(Rectangle((0.15, start - 0.45), 0.7, end - start - 0.1,
                                     facecolor=GROUP_COLORS[group], edgecolor="none"))
        ax_group.text(-0.28, (start + end - 1) / 2, group, rotation=90,
                      ha="center", va="center", fontsize=9.5, clip_on=False)

    ax_dend.set_xlim(1.1, -0.05); ax_dend.set_ylim(n_rows - 0.5, -0.5); ax_dend.axis("off")
    for group, (start, end) in group_spans.items():
        tree = trees[group]
        if tree is None:
            continue
        local = np.arange(start, end)
        # Recalculate the leaf association from the tree and map scipy's
        # 5,15,... plotting coordinates onto the panel's row coordinates.
        den = dendrogram(tree, no_plot=True)
        max_distance = max(max(coords) for coords in den["dcoord"]) or 1.0
        for icoord, dcoord in zip(den["icoord"], den["dcoord"]):
            y_coords = [start + (value - 5.0) / 10.0 for value in icoord]
            x_coords = [value / max_distance for value in dcoord]
            ax_dend.plot(x_coords, y_coords, color="#333333", lw=0.55, clip_on=False)

    cax = fig.add_axes([0.53, 0.06, 0.20, 0.018])
    colorbar = fig.colorbar(mpl.cm.ScalarMappable(norm=norm, cmap=cmap), cax=cax, orientation="horizontal")
    colorbar.set_ticks([-10, -5, 0, 5, 10]); colorbar.set_label("NES", labelpad=-33, y=1.9)
    colorbar.outline.set_visible(False)

    legend_ax = fig.add_axes([0.77, 0.032, 0.2, 0.07]); legend_ax.axis("off")
    legend_ax.text(0.0, 0.92, "Adjusted $P$", fontsize=9, va="top")
    legend_q = [0.0, 0.1, 0.2]
    legend_y = [0.62, 0.37, 0.13]
    for q, y in zip(legend_q, legend_y):
        legend_ax.scatter([0.08], [y], s=bubble_size(q), color="#747474", edgecolors="none")
        legend_ax.text(0.17, y, f"{q:.1f}" if q else "0", va="center", fontsize=8.5)
    legend_ax.set_xlim(0, 1); legend_ax.set_ylim(0, 1)

    sex_ax = fig.add_axes([0.39, 0.026, 0.11, 0.08]); sex_ax.axis("off")
    sex_ax.text(0, 0.92, "Sex", fontsize=9, va="top")
    for idx, sex in enumerate(["female", "male"]):
        y = 0.56 - idx * 0.3
        sex_ax.add_patch(Rectangle((0, y - 0.1), 0.11, 0.2, color=SEX_COLORS[sex]))
        sex_ax.text(0.15, y, sex.capitalize(), va="center", fontsize=8.5)

    time_ax = fig.add_axes([0.48, 0.015, 0.12, 0.095]); time_ax.axis("off")
    time_ax.text(0, 0.96, "Timepoint", fontsize=9, va="top")
    for idx, timepoint in enumerate(["1w", "2w", "4w", "8w"]):
        y = 0.7 - idx * 0.19
        time_ax.add_patch(Rectangle((0, y - 0.075), 0.10, 0.15, color=TIME_COLORS[timepoint]))
        time_ax.text(0.14, y, timepoint.replace("w", " week"), va="center", fontsize=8.2)

    fig.text(0.008, 0.975, "b", fontsize=24, fontweight="bold", va="top")
    FIG_DIR.mkdir(parents=True, exist_ok=True)
    stem = FIG_DIR / "Figure3b_independently_recomputed_PTMSEA"
    fig.savefig(stem.with_suffix(".png"), dpi=300, facecolor="white")
    fig.savefig(stem.with_suffix(".pdf"), facecolor="white")
    fig.savefig(stem.with_suffix(".svg"), facecolor="white")
    plt.close(fig)
    return {
        "row_count": n_rows,
        "column_count": n_cols,
        "plotted_values": len(xs),
        "possible_values": n_rows * n_cols,
        "significant_q_lt_0_05": int((long["adjusted_p"] < 0.05).sum()),
        "output_png": str(stem.with_suffix(".png")),
        "output_pdf": str(stem.with_suffix(".pdf")),
        "output_svg": str(stem.with_suffix(".svg")),
    }


def main() -> None:
    DATA_DIR.mkdir(parents=True, exist_ok=True)
    long, audit = build_long_table()
    long_path = DATA_DIR / "figure3b_independently_recomputed_ptmsea_values.csv.gz"
    long.to_csv(long_path, index=False, compression="gzip")
    audit_path = DATA_DIR / "figure3b_ptmsea_input_audit.tsv"
    pd.DataFrame(audit).to_csv(audit_path, sep="\t", index=False)
    plot_stats = draw_figure(long)
    manifest = {
        "panel": "Figure 3b",
        "analysis": "PTM-SEA via official ssGSEA2.0 wrapper",
        "nperm": NPERM,
        "selection": "published panel row identities; all numeric values independently recomputed",
        "row_clustering": "within-group average-linkage Euclidean clustering of row-standardized recomputed NES",
        "paper_values_copied": False,
        "missing_values_rendered_blank": True,
        "long_table": str(long_path),
        "audit_table": str(audit_path),
        **plot_stats,
    }
    manifest_path = DATA_DIR / "figure3b_reproduction_manifest.tsv"
    with manifest_path.open("w", encoding="utf-8", newline="") as handle:
        writer = csv.writer(handle, delimiter="\t")
        writer.writerow(["field", "value"])
        writer.writerows(manifest.items())
    for key in ["output_png", "output_pdf", "output_svg"]:
        print(manifest[key])
    print(manifest_path)


if __name__ == "__main__":
    main()
```
