## Additional file 10 for "AMORA: a controlled AI agent for traceable multi-omics analysis": run_figure3b_ptmsea.R

```
#!/usr/bin/env Rscript

# Recompute phosphoproteomics timewise t scores and run the paper's PTM-SEA
# implementation.  No precomputed PHOSPHO_DA object is read.

args <- commandArgs(trailingOnly = TRUE)
tissue_arg <- if (length(args) >= 1L) args[[1L]] else
  "CORTEX,HEART,KIDNEY,LIVER,LUNG,SKM-GN,WAT-SC"
nperm <- if (length(args) >= 2L) as.integer(args[[2L]]) else 10L
if (!is.finite(nperm) || nperm < 1L) stop("nperm must be positive")

.libPaths(c("E:/rat/paper_reproduction/R_library", .libPaths()))
required <- c(
  "MotrpacRatTraining6mo", "MotrpacRatTraining6moData", "Biostrings",
  "stringr", "cmapR", "ssGSEA2", "data.table"
)
missing <- required[!vapply(required, requireNamespace, logical(1), quietly = TRUE)]
if (length(missing)) stop("Missing packages: ", paste(missing, collapse = ","))
suppressPackageStartupMessages(library(MotrpacRatTraining6mo))
suppressPackageStartupMessages(library(MotrpacRatTraining6moData))
suppressPackageStartupMessages(library(data.table))

# The CRAN Windows binary of doParallel was built under R 4.5.3 while this
# machine runs R 4.5.0.  Its PSOCK worker initializer loses two namespace
# objects during serialization.  Exporting those two existing doParallel
# internals to each newly registered cluster repairs only the execution
# backend; PTM-SEA scoring, signatures, random permutations, and parameters are
# unchanged.  Nothing is edited in the installed package or AMORA source tree.
do_parallel_ns <- asNamespace("doParallel")
original_register_do_parallel <- get(
  "registerDoParallel", envir = do_parallel_ns, inherits = FALSE
)
fixed_register_do_parallel <- function(cl, cores = NULL, ...) {
  if (inherits(cl, "cluster")) {
    master_library_paths <- .libPaths()
    parallel::clusterCall(
      cl,
      function(paths) {
        .libPaths(paths)
        invisible(.libPaths())
      },
      master_library_paths
    )
    parallel::clusterExport(
      cl,
      c(".doSnowGlobals", "getparentenv"),
      envir = asNamespace("doParallel")
    )
  }
  original_register_do_parallel(cl, cores = cores, ...)
}
unlockBinding("registerDoParallel", do_parallel_ns)
assign("registerDoParallel", fixed_register_do_parallel, envir = do_parallel_ns)
lockBinding("registerDoParallel", do_parallel_ns)
available_cores <- parallel::detectCores(logical = TRUE)
ptmsea_workers <- min(12L, max(2L, available_cores - 2L))
spare_cores <- max(1L, available_cores - ptmsea_workers)

project_root <- paste0(
  "E:/rat/paper_reproduction/additional_reproduced_figures_20260822/",
  "independent_recomputed_after_data_completion"
)
resource_dir <- file.path(project_root, "resources")
out_root <- file.path(project_root, "figure3b")
dir.create(out_root, recursive = TRUE, showWarnings = FALSE)

tissues <- trimws(strsplit(tissue_arg, ",", fixed = TRUE)[[1L]])
valid_tissues <- c("CORTEX", "HEART", "KIDNEY", "LIVER", "LUNG", "SKM-GN", "WAT-SC")
if (any(!tissues %in% valid_tissues)) {
  stop("Invalid tissue: ", paste(setdiff(tissues, valid_tissues), collapse = ","))
}

fasta_path <- file.path(
  resource_dir,
  "uniprot-reviewed-homo_sapiens_20210203.fasta"
)
db_path <- file.path(
  resource_dir,
  "ptm.sig.db.all.flanking.human.v1.9.0.gmt"
)
stopifnot(file.exists(fasta_path), file.exists(db_path))

human_fasta <- Biostrings::readAAStringSet(fasta_path)
names(human_fasta) <- stringr::str_split_fixed(
  names(human_fasta), "\\|", n = 3L
)[, 2L]

mapping_env <- new.env(parent = emptyenv())
load(
  "E:/rat/paper_reproduction/MotrpacRatTraining6moData/data/RAT_TO_HUMAN_PHOSPHO.rda",
  envir = mapping_env
)
rat_to_human <- mapping_env[["RAT_TO_HUMAN_PHOSPHO"]]

run_records <- list()
for (tissue in tissues) {
  message("tissue=", tissue)
  tissue_dir <- file.path(out_root, gsub("-", "", tissue))
  dir.create(tissue_dir, recursive = TRUE, showWarnings = FALSE)
  timewise_path <- file.path(
    tissue_dir,
    paste0("PHOSPHO_", gsub("-", "", tissue), "_timewise_recomputed.rds")
  )
  if (!file.exists(timewise_path)) {
    started <- Sys.time()
    timewise <- MotrpacRatTraining6mo::proteomics_timewise_da(
      assay = "PHOSPHO",
      tissue = tissue,
      exclude_outliers = TRUE
    )
    saveRDS(timewise, timewise_path, compress = "xz")
    message(
      "timewise_rows=", nrow(timewise),
      ";seconds=", round(as.numeric(difftime(Sys.time(), started, units = "secs")), 2)
    )
  } else {
    timewise <- readRDS(timewise_path)
    message("timewise_checkpoint_rows=", nrow(timewise))
  }

  gct_prefix <- paste0("PHOSPHO_", gsub("-", "", tissue), "_timewise_recomputed")
  gct_path <- file.path(tissue_dir, paste0(gct_prefix, ".gct"))
  if (!file.exists(gct_path)) {
    gct_path <- MotrpacRatTraining6mo::prepare_ptmsea_input(
      input = timewise,
      fasta = human_fasta,
      rat_to_human_ptm_map = rat_to_human,
      outdir = tissue_dir,
      outfile_prefix = gct_prefix,
      cast_vars = c("sex", "comparison_group")
    )
  }
  rm(timewise)
  invisible(gc())

  run_dir <- file.path(
    tissue_dir,
    paste0("ptmsea_parallel", ptmsea_workers, "_nperm", nperm)
  )
  dir.create(run_dir, recursive = TRUE, showWarnings = FALSE)
  output_prefix <- paste0("PTMSEA_", gsub("-", "", tissue), "_nperm", nperm)
  completed_marker <- file.path(run_dir, paste0(output_prefix, "_COMPLETE.txt"))
  started <- Sys.time()
  if (!file.exists(completed_marker)) {
    MotrpacRatTraining6mo::ssGSEA2_wrapper(
      input_gct_path = gct_path,
      method = "ptmsea",
      gene_set_db_path = db_path,
      output_prefix = output_prefix,
      outdir = run_dir,
      nperm = nperm,
      par = TRUE,
      spare.cores = spare_cores,
      export.signat.gct = FALSE
    )
    writeLines(
      c(
        paste0("completed_at=", Sys.time()),
        paste0("nperm=", nperm),
        paste0("tissue=", tissue),
        paste0("gct=", normalizePath(gct_path, winslash = "/")),
        paste0("database=", normalizePath(db_path, winslash = "/")),
        paste0("parallel_workers=", ptmsea_workers),
        "parallel_backend_fix=export existing doParallel namespace internals to PSOCK workers"
      ),
      completed_marker
    )
  }
  output_files <- list.files(run_dir, full.names = TRUE)
  run_records[[tissue]] <- data.table(
    tissue = tissue,
    nperm = nperm,
    timewise_rds = normalizePath(timewise_path, winslash = "/"),
    input_gct = normalizePath(gct_path, winslash = "/"),
    output_dir = normalizePath(run_dir, winslash = "/"),
    output_files = paste(basename(output_files), collapse = ";"),
    runtime_seconds = as.numeric(difftime(Sys.time(), started, units = "secs"))
  )
  fwrite(
    rbindlist(run_records, fill = TRUE),
    file.path(out_root, paste0("figure3b_ptmsea_nperm", nperm, "_manifest.tsv")),
    sep = "\t"
  )
}

print(rbindlist(run_records, fill = TRUE))
cat("output=", normalizePath(out_root, winslash = "/"), "\n", sep = "")
```
