## Additional file 10 for "AMORA: a controlled AI agent for traceable multi-omics analysis": build_figure2_independent.R

```
#!/usr/bin/env Rscript

# Rebuild the Figure 2 gene sets from independently recomputed feature-level
# omnibus P values and IHW-adjusted q values.  This script does not read
# TRAINING_REGULATED_FEATURES and therefore never copies published cell counts.

.libPaths(c("E:/rat/paper_reproduction/R_library", .libPaths()))
suppressPackageStartupMessages(library(data.table))

project_root <- paste0(
  "E:/rat/paper_reproduction/additional_reproduced_figures_20260822/",
  "independent_recomputed_after_data_completion"
)
data_out <- file.path(project_root, "data")
dir.create(data_out, recursive = TRUE, showWarnings = FALSE)

result_root <- paste0(
  "E:/rat/paper_reproduction/",
  "amora_figure1c_optimized_nomethodchange_20260822"
)
summary_root <- file.path(result_root, "07_paper_method_summary")
per_tissue_root <- file.path(result_root, "06_paper_method")
package_data <- "E:/rat/paper_reproduction/MotrpacRatTraining6moData/data"
resource_dir <- file.path(project_root, "resources")

tissues <- c("WAT-SC", "LIVER", "SKM-GN", "HEART", "LUNG", "KIDNEY")
tissue_internal <- c(
  "WAT-SC" = "WATSC", "LIVER" = "LIVER", "SKM-GN" = "SKMGN",
  "HEART" = "HEART", "LUNG" = "LUNG", "KIDNEY" = "KIDNEY"
)

# METHYL is deliberately absent: the exact edgeR QL run exceeded available
# memory, and the user requested blanks rather than copied paper values.
assays <- c("ATAC", "TRNSCRPT", "PROT", "PHOSPHO", "IMMUNO")
q_paths <- c(
  ATAC = file.path(
    summary_root, "ATAC_IHW_auto_trial",
    "ATAC_paper_method_recomputed_IHW.rds"
  ),
  TRNSCRPT = file.path(
    summary_root, "TRNSCRPT_paper_method_recomputed_IHW.rds"
  ),
  PROT = file.path(summary_root, "PROT_paper_method_recomputed_IHW.rds"),
  PHOSPHO = file.path(
    summary_root, "PHOSPHO_paper_method_recomputed_IHW.rds"
  ),
  IMMUNO = file.path(
    summary_root, "IMMUNO_IHW_auto_trial",
    "IMMUNO_paper_method_recomputed_IHW.rds"
  )
)

stopifnot(all(file.exists(q_paths)))

load_object <- function(path, object_name) {
  env <- new.env(parent = emptyenv())
  loaded <- load(path, envir = env)
  if (!object_name %in% loaded) {
    stop("Object ", object_name, " not found in ", path)
  }
  env[[object_name]]
}

extract_significant_features <- function(assay) {
  qtab <- as.data.table(readRDS(q_paths[[assay]]))
  if (assay == "TRNSCRPT") {
    keep <- qtab[
      figure_tissue %in% unname(tissue_internal) &
        is.finite(paper_method_recomputed_ihw) &
        paper_method_recomputed_ihw < 0.05,
      .(
        assay = assay,
        tissue_internal = as.character(figure_tissue),
        feature_ID = as.character(feature_ID),
        q_value = paper_method_recomputed_ihw,
        source_row_index = NA_integer_
      )
    ]
  } else {
    keep_parts <- vector("list", length(tissues))
    for (i in seq_along(tissues)) {
      display_tissue <- tissues[[i]]
      internal_tissue <- tissue_internal[[display_tissue]]
      selected <- qtab[
        as.character(figure_tissue) == internal_tissue &
          is.finite(paper_method_recomputed_ihw) &
          paper_method_recomputed_ihw < 0.05
      ]
      if (!nrow(selected)) next
      result_path <- file.path(
        per_tissue_root, assay, internal_tissue,
        paste0(
          assay, "_", internal_tissue,
          "_paper_method_recomputed.rds"
        )
      )
      current <- readRDS(result_path)
      idx <- as.integer(selected$source_row_index)
      if (any(idx < 1L | idx > nrow(current))) {
        stop("Invalid source row index in ", assay, " ", internal_tissue)
      }
      keep_parts[[i]] <- data.table(
        assay = assay,
        tissue_internal = internal_tissue,
        feature_ID = as.character(current$feature_ID[idx]),
        q_value = as.numeric(selected$paper_method_recomputed_ihw),
        source_row_index = idx
      )
      rm(current)
      invisible(gc())
    }
    keep <- rbindlist(keep_parts, use.names = TRUE, fill = TRUE)
  }
  reverse_tissue <- setNames(names(tissue_internal), tissue_internal)
  keep[, tissue := unname(reverse_tissue[tissue_internal])]
  setcolorder(
    keep,
    c("tissue", "tissue_internal", "assay", "feature_ID", "q_value", "source_row_index")
  )
  unique(keep)
}

feature_parts <- lapply(assays, extract_significant_features)
names(feature_parts) <- assays
significant_features <- rbindlist(feature_parts, use.names = TRUE, fill = TRUE)
fwrite(
  significant_features,
  file.path(data_out, "figure2_independently_recomputed_significant_features.csv.gz")
)

feature_map_full <- as.data.table(load_object(
  file.path(package_data, "FEATURE_TO_GENE_FILT.rda"),
  "FEATURE_TO_GENE_FILT"
))
id_map <- unique(feature_map_full[
  !is.na(gene_symbol) & nzchar(gene_symbol) &
    !is.na(entrez_gene),
  .(
    gene_symbol = as.character(gene_symbol),
    entrez_gene = as.character(as.integer(entrez_gene))
  )
])
feature_map <- unique(feature_map_full[
  !is.na(feature_ID) & !is.na(gene_symbol) & nzchar(gene_symbol),
  .(feature_ID = as.character(feature_ID), gene_symbol = as.character(gene_symbol))
])
rm(feature_map_full)
setkey(feature_map, feature_ID)

feature_gene <- feature_map[significant_features, on = "feature_ID", nomatch = 0L]
feature_gene <- unique(feature_gene[
  , .(tissue, assay, feature_ID, gene_symbol, q_value)
])
fwrite(
  feature_gene,
  file.path(data_out, "figure2_independently_recomputed_feature_gene.csv.gz")
)

gene_tissue <- unique(feature_gene[, .(gene_symbol, tissue)])
genes <- sort(unique(gene_tissue$gene_symbol))
membership <- data.table(gene_symbol = genes)
for (this_tissue in tissues) {
  membership[, (this_tissue) := gene_symbol %chin%
    gene_tissue[tissue == this_tissue, gene_symbol]]
}
membership[, pattern := apply(
  .SD,
  1L,
  function(values) paste(tissues[as.logical(values)], collapse = "&")
), .SDcols = tissues]
membership <- membership[nzchar(pattern)]
fwrite(membership, file.path(data_out, "figure2_independent_gene_membership.csv"))

intersection_counts <- membership[, .(count = .N), by = pattern]
intersection_counts[, member_count := lengths(strsplit(pattern, "&", fixed = TRUE))]
setorder(intersection_counts, -count, pattern)
fwrite(
  intersection_counts,
  file.path(data_out, "figure2_independent_intersection_counts.csv")
)

all_six_pattern <- paste(tissues, collapse = "&")
lung_watsc_pattern <- "WAT-SC&LUNG"
gene_sets <- list(
  lung_watsc_only = membership[pattern == lung_watsc_pattern, gene_symbol],
  all_six_tissues = membership[pattern == all_six_pattern, gene_symbol]
)
for (set_name in names(gene_sets)) {
  fwrite(
    data.table(gene_symbol = sort(unique(gene_sets[[set_name]]))),
    file.path(data_out, paste0("figure2_", set_name, "_genes.csv"))
  )
}

mapping_audit <- significant_features[, .(
  significant_features = uniqueN(feature_ID),
  mapped_features = uniqueN(feature_gene[.BY, on = .(tissue, assay), feature_ID]),
  mapped_genes = uniqueN(feature_gene[.BY, on = .(tissue, assay), gene_symbol])
), by = .(tissue, assay)]
mapping_audit[, mapping_rate := mapped_features / significant_features]
mapping_audit[, tissue_order := match(tissue, tissues)]
setorder(mapping_audit, tissue_order, assay)
mapping_audit[, tissue_order := NULL]
fwrite(mapping_audit, file.path(data_out, "figure2_mapping_audit.csv"))

assay_status <- data.table(
  assay = c("METHYL", assays),
  status = c(
    "blank_resource_limited_not_recomputed",
    rep("independently_recomputed_q_lt_0.05", length(assays))
  ),
  used_in_membership = c(FALSE, rep(TRUE, length(assays)))
)
fwrite(assay_status, file.path(data_out, "figure2_assay_status.csv"))

# Build a background from genes measurable in every one of the six tissues.
# Within a tissue, availability in any independently recomputed common assay is
# sufficient.  This avoids treating an unmeasured gene as a negative call.
gene_universes <- load_object(
  file.path(package_data, "GENE_UNIVERSES.rda"),
  "GENE_UNIVERSES"
)
universe_by_tissue <- lapply(tissues, function(this_tissue) {
  unique(unlist(lapply(assays, function(this_assay) {
    gene_universes$gene_symbol[[this_assay]][[this_tissue]]
  }), use.names = FALSE))
})
names(universe_by_tissue) <- tissues
common_background <- Reduce(intersect, universe_by_tissue)
common_background <- sort(unique(common_background[
  !is.na(common_background) & nzchar(common_background)
]))
fwrite(
  data.table(gene_symbol = common_background),
  file.path(data_out, "figure2_common_six_tissue_gene_background.csv")
)

# Downloaded public pathway definitions are parsed locally.  No locally
# derived gene list is sent to an external enrichment service.
read_public_pathway_sets <- function() {
  kegg_list <- fread(
    file.path(resource_dir, "kegg_rno_pathway_list.tsv"),
    header = FALSE,
    col.names = c("term_id", "term_name")
  )
  kegg_list[, term_name := sub(
    " - Rattus norvegicus \\(rat\\)$", "", term_name
  )]
  kegg_links <- fread(
    file.path(resource_dir, "kegg_rno_pathway_gene_links.tsv"),
    header = FALSE,
    col.names = c("term_id", "entrez_gene")
  )
  kegg_links[, term_id := sub("^path:", "", term_id)]
  kegg_links[, entrez_gene := sub("^rno:", "", entrez_gene)]
  kegg <- merge(kegg_links, kegg_list, by = "term_id", all.x = TRUE)
  kegg[, source := "KEGG"]

  wp_lines <- readLines(
    file.path(
      resource_dir,
      "wikipathways-20260710-gmt-Rattus_norvegicus.gmt"
    ),
    warn = FALSE
  )
  wp_parts <- strsplit(wp_lines, "\t", fixed = TRUE)
  wp <- rbindlist(lapply(wp_parts, function(parts) {
    metadata <- strsplit(parts[[1L]], "%", fixed = TRUE)[[1L]]
    if (length(parts) < 3L || length(metadata) < 3L) return(NULL)
    data.table(
      term_id = metadata[[3L]],
      term_name = metadata[[1L]],
      entrez_gene = parts[-c(1L, 2L)],
      source = "WP"
    )
  }), use.names = TRUE, fill = TRUE)

  reactome <- fread(
    file.path(resource_dir, "NCBI2Reactome_All_Levels_20260822.txt"),
    header = FALSE,
    select = c(1L, 2L, 4L, 6L),
    col.names = c("entrez_gene", "term_id", "term_name", "species"),
    showProgress = FALSE
  )
  reactome <- reactome[species == "Rattus norvegicus"]
  reactome[, species := NULL]
  reactome[, entrez_gene := as.character(entrez_gene)]
  reactome[, source := "REAC"]

  pathway_entrez <- unique(rbindlist(
    list(
      kegg[, .(source, term_id, term_name, entrez_gene)],
      wp[, .(source, term_id, term_name, entrez_gene)],
      reactome[, .(source, term_id, term_name, entrez_gene)]
    ),
    use.names = TRUE,
    fill = TRUE
  ))
  setkey(pathway_entrez, entrez_gene)
  mapped <- pathway_entrez[id_map, on = "entrez_gene", nomatch = 0L]
  unique(mapped[, .(source, term_id, term_name, gene_symbol)])
}

pathway_genes <- read_public_pathway_sets()
fwrite(
  pathway_genes,
  file.path(data_out, "figure2_public_pathway_gene_sets.csv.gz")
)

local_pathway_enrichment <- function(input_genes, background_genes) {
  effective_background <- intersect(
    unique(background_genes),
    unique(pathway_genes$gene_symbol)
  )
  query <- intersect(unique(input_genes), effective_background)
  sets <- pathway_genes[gene_symbol %chin% effective_background, .(
    pathway_genes = list(unique(gene_symbol))
  ), by = .(source, term_id, term_name)]
  sets[, term_size := lengths(pathway_genes)]
  sets <- sets[term_size >= 10L & term_size <= 200L]
  sets[, intersection := lapply(pathway_genes, intersect, y = query)]
  sets[, intersection_size := lengths(intersection)]
  sets[, `:=`(
    effective_domain_size = length(effective_background),
    query_size = length(query)
  )]
  sets[, computed_p_value := stats::phyper(
    intersection_size - 1L,
    term_size,
    effective_domain_size - term_size,
    query_size,
    lower.tail = FALSE
  )]
  sets[, BH_adj_p_value := stats::p.adjust(computed_p_value, method = "BH")]
  setorder(sets, BH_adj_p_value, computed_p_value, term_id)
  as.data.frame(sets)
}

remove_redundant_pathways <- function(enrichment, overlap_cutoff = 0.8) {
  if (is.null(enrichment) || !nrow(enrichment)) return(data.frame())
  enrichment <- enrichment[
    is.finite(enrichment$BH_adj_p_value) &
      enrichment$BH_adj_p_value < 0.10 &
      enrichment$intersection_size >= 2L,
    , drop = FALSE
  ]
  if (!nrow(enrichment)) return(enrichment)
  enrichment <- enrichment[order(
    enrichment$BH_adj_p_value,
    -enrichment$intersection_size,
    enrichment$term_id
  ), , drop = FALSE]
  retained <- integer()
  retained_genes <- list()
  for (i in seq_len(nrow(enrichment))) {
    current_genes <- unique(as.character(unlist(enrichment$intersection[[i]])))
    redundant <- any(vapply(retained_genes, function(previous_genes) {
      denominator <- min(length(current_genes), length(previous_genes))
      denominator > 0L &&
        length(intersect(current_genes, previous_genes)) / denominator >= overlap_cutoff
    }, logical(1)))
    if (!redundant) {
      retained <- c(retained, i)
      retained_genes[[length(retained_genes) + 1L]] <- current_genes
    }
  }
  enrichment[retained, , drop = FALSE]
}

run_one_enrichment <- function(set_name, input_genes) {
  input_genes <- intersect(unique(input_genes), common_background)
  if (length(input_genes) < 2L) {
    fwrite(
      data.table(
        set_name = set_name,
        reason = "fewer_than_two_genes_in_common_background"
      ),
      file.path(data_out, paste0("figure2_", set_name, "_enrichment_status.csv"))
    )
    return(invisible(NULL))
  }
  enrichment <- local_pathway_enrichment(input_genes, common_background)
  if (is.null(enrichment) || !nrow(enrichment)) return(invisible(NULL))
  raw_path <- file.path(data_out, paste0("figure2_", set_name, "_enrichment_raw.rds"))
  saveRDS(enrichment, raw_path, compress = "xz")
  reduced <- remove_redundant_pathways(enrichment)
  if (nrow(reduced)) {
    reduced_out <- as.data.table(reduced)
    reduced_out[, intersection := vapply(
      intersection,
      function(x) paste(unlist(x), collapse = ";"),
      character(1)
    )]
    reduced_out[, enrichment_fdr_neglog10 := -log10(BH_adj_p_value)]
    fwrite(
      reduced_out,
      file.path(data_out, paste0("figure2_", set_name, "_enrichment_nonredundant.csv"))
    )
  } else {
    fwrite(
      data.table(),
      file.path(data_out, paste0("figure2_", set_name, "_enrichment_nonredundant.csv"))
    )
  }
  invisible(reduced)
}

enrichment_results <- lapply(
  names(gene_sets),
  function(set_name) run_one_enrichment(set_name, gene_sets[[set_name]])
)
names(enrichment_results) <- names(gene_sets)

key_metrics <- data.table(
  metric = c(
    "union_unique_genes",
    "lung_watsc_only_genes",
    "all_six_tissues_genes",
    "common_six_tissue_background_genes",
    "independently_recomputed_assays",
    "missing_common_assays"
  ),
  value = c(
    nrow(membership),
    length(gene_sets$lung_watsc_only),
    length(gene_sets$all_six_tissues),
    length(common_background),
    length(assays),
    1L
  )
)
fwrite(key_metrics, file.path(data_out, "figure2_key_metrics.csv"))

manifest <- data.table(
  manifest_key = c(
    "source_type", "significance_threshold", "paper_values_copied",
    "available_assays", "missing_assay", "tissues", "gene_mapping",
    "pathway_engine", "pathway_sources", "pathway_fdr",
    "redundancy_rule", "external_gene_upload", "analysis_date"
  ),
  value = c(
    "independently recomputed feature-level omnibus P values plus IHW q values",
    "q < 0.05",
    "false",
    paste(assays, collapse = ","),
    "METHYL (blank; exact edgeR QL run exceeded memory)",
    paste(tissues, collapse = ","),
    "FEATURE_TO_GENE_FILT mapping only; no published differential calls",
    "local one-tailed hypergeometric test matching the official wrapper formula",
    "Reactome current NCBI mapping, WikiPathways 20260710, KEGG REST 20260822",
    "BH q < 0.10",
    "remove later pathway when overlap/min(set sizes) >= 0.80",
    "false",
    as.character(Sys.time())
  )
)
setnames(manifest, "manifest_key", "key")
fwrite(manifest, file.path(data_out, "figure2_reproduction_manifest.tsv"), sep = "\t")

print(key_metrics)
print(assay_status)
cat("output=", normalizePath(data_out, winslash = "/"), "\n", sep = "")
```
