## Additional file 10 for "AMORA: a controlled AI agent for traceable multi-omics analysis": draw_figure2_independent.py

```
from __future__ import annotations

from pathlib import Path
import textwrap

import matplotlib.pyplot as plt
from matplotlib.patches import ConnectionPatch
import numpy as np
import pandas as pd


ROOT = Path(
    r"E:\rat\paper_reproduction\additional_reproduced_figures_20260822"
    r"\independent_recomputed_after_data_completion"
)
DATA = ROOT / "data"
FIGURES = ROOT / "figures"
FIGURES.mkdir(parents=True, exist_ok=True)

TISSUES = ["WAT-SC", "LIVER", "SKM-GN", "HEART", "LUNG", "KIDNEY"]
TISSUE_COLOURS = {
    "WAT-SC": "#2C4AA0",
    "LIVER": "#DE5575",
    "SKM-GN": "#249743",
    "HEART": "#F07A23",
    "LUNG": "#55C7A5",
    "KIDNEY": "#6C4B9B",
}
LUNG_WATSC = "#08A9DF"
ALL_SIX = "#D52739"
MULTI = "#444444"
INACTIVE = "#E7E7E7"


def canonical_members(pattern: str) -> tuple[str, ...]:
    present = set(str(pattern).split("&"))
    return tuple(tissue for tissue in TISSUES if tissue in present)


def choose_display_rows(counts: pd.DataFrame, n: int = 40) -> pd.DataFrame:
    counts = counts.sort_values(["count", "pattern"], ascending=[False, True]).copy()
    display = counts.head(n).copy()
    forced = ["WAT-SC&LUNG", "&".join(TISSUES)]
    for pattern in forced:
        if pattern not in set(display["pattern"]) and pattern in set(counts["pattern"]):
            display = pd.concat(
                [display.iloc[:-1], counts.loc[counts["pattern"].eq(pattern)].iloc[[0]]],
                ignore_index=True,
            )
            display = display.sort_values(
                ["count", "pattern"], ascending=[False, True]
            ).reset_index(drop=True)
    display["members"] = display["pattern"].map(canonical_members)
    return display.reset_index(drop=True)


def row_colour(members: tuple[str, ...]) -> str:
    if len(members) == 1:
        return TISSUE_COLOURS[members[0]]
    if set(members) == {"WAT-SC", "LUNG"}:
        return LUNG_WATSC
    if set(members) == {"SKM-GN", "HEART"}:
        return TISSUE_COLOURS["SKM-GN"]
    if members == tuple(TISSUES):
        return ALL_SIX
    return MULTI


def load_enrichment(name: str) -> pd.DataFrame:
    path = DATA / f"figure2_{name}_enrichment_nonredundant.csv"
    if not path.exists() or path.stat().st_size == 0:
        return pd.DataFrame()
    table = pd.read_csv(path)
    if table.empty:
        return table
    table = table.loc[
        pd.to_numeric(table["BH_adj_p_value"], errors="coerce").lt(0.10)
    ].copy()
    table["score"] = -np.log10(
        pd.to_numeric(table["BH_adj_p_value"], errors="coerce").clip(lower=1e-300)
    )
    return table.sort_values(["score", "term_name"], ascending=[False, True])


def wrap_label(label: str, width: int = 33) -> str:
    return "\n".join(
        textwrap.wrap(
            str(label),
            width=width,
            break_long_words=False,
            break_on_hyphens=False,
        )
    )


def draw_enrichment(ax: plt.Axes, table: pd.DataFrame, colour: str, max_rows: int) -> None:
    if table.empty:
        ax.text(0.02, 0.88, "No pathway reached 10% FDR", transform=ax.transAxes, fontsize=8)
        ax.set_xlim(0, 1)
        ax.set_ylim(0, max_rows)
        ax.set_yticks([])
    else:
        shown = table.head(max_rows).iloc[::-1].copy()
        offset = max_rows - len(shown)
        y = np.arange(len(shown)) + offset
        ax.barh(y, shown["score"], color=colour, height=0.90, edgecolor="white", linewidth=0.4)
        ax.set_yticks(y, [wrap_label(x) for x in shown["term_name"]])
        ax.tick_params(axis="y", labelsize=7.1, length=0, pad=3)
        xmax = max(float(shown["score"].max()) * 1.07, 1.0)
        ax.set_xlim(0, xmax)
        # Preserve the original panel footprint when fewer pathways are significant.
        if len(shown) < max_rows:
            ax.set_ylim(-0.5, max_rows - 0.5)
    ax.set_xlabel(r"Enrichment FDR ($-\log_{10}$)", fontsize=8.2, labelpad=3)
    ax.tick_params(axis="x", labelsize=7.2, direction="out", length=3)
    ax.spines["top"].set_visible(False)
    ax.spines["right"].set_visible(False)
    ax.spines["left"].set_linewidth(0.9)
    ax.spines["bottom"].set_linewidth(0.9)


counts = pd.read_csv(DATA / "figure2_independent_intersection_counts.csv")
display = choose_display_rows(counts, n=40)
display["colour"] = display["members"].map(row_colour)
enrichment_b = load_enrichment("lung_watsc_only")
enrichment_c = load_enrichment("all_six_tissues")

plt.rcParams.update(
    {
        "font.family": "DejaVu Sans",
        "font.size": 8,
        "axes.linewidth": 0.8,
        "pdf.fonttype": 42,
        "ps.fonttype": 42,
        "svg.fonttype": "none",
    }
)

fig = plt.figure(figsize=(7.3, 10.35), facecolor="white")
grid = fig.add_gridspec(
    24,
    18,
    left=0.025,
    right=0.985,
    bottom=0.035,
    top=0.94,
    wspace=0.06,
    hspace=0.52,
)
ax_matrix = fig.add_subplot(grid[:, 0:5])
ax_bar = fig.add_subplot(grid[:, 5:11], sharey=ax_matrix)
ax_b = fig.add_subplot(grid[7:14, 12:18])
ax_c = fig.add_subplot(grid[16:23, 12:18])

n_rows = len(display)
y = np.arange(n_rows)
x = np.arange(len(TISSUES))
for row_idx, members in enumerate(display["members"]):
    ax_matrix.scatter(
        x,
        np.full(len(x), row_idx),
        s=26,
        color=INACTIVE,
        edgecolors="none",
        zorder=1,
    )
    indices = [TISSUES.index(tissue) for tissue in members]
    colour = display.loc[row_idx, "colour"]
    if len(indices) > 1:
        ax_matrix.plot(
            [min(indices), max(indices)],
            [row_idx, row_idx],
            color=colour,
            linewidth=1.65,
            solid_capstyle="round",
            zorder=2,
        )
    ax_matrix.scatter(
        indices,
        np.full(len(indices), row_idx),
        s=34,
        color=colour,
        edgecolors="none",
        zorder=3,
    )

ax_matrix.set_xlim(-0.55, len(TISSUES) - 0.45)
ax_matrix.set_ylim(n_rows - 0.5, -0.5)
ax_matrix.set_xticks(x, TISSUES, rotation=90, va="bottom", ha="center")
ax_matrix.xaxis.tick_top()
ax_matrix.tick_params(axis="x", length=0, pad=7, labelsize=8.2)
ax_matrix.set_yticks([])
for spine in ax_matrix.spines.values():
    spine.set_visible(False)

ax_bar.barh(y, display["count"], color=display["colour"], height=0.67)
max_count = max(float(display["count"].max()), 1.0)
for row_idx, value in enumerate(display["count"]):
    ax_bar.text(
        float(value) + max_count * 0.015,
        row_idx,
        f"{int(value):,}",
        va="center",
        fontsize=7.6,
    )
ax_bar.set_xlim(0, max_count * 1.24)
ax_bar.set_ylim(n_rows - 0.5, -0.5)
ax_bar.set_yticks([])
ax_bar.xaxis.tick_top()
ax_bar.xaxis.set_label_position("top")
ax_bar.set_xlabel("Number of shared differential genes", fontsize=9, labelpad=9)
ax_bar.tick_params(axis="x", direction="out", length=3, labelsize=8)
ax_bar.spines["top"].set_position(("outward", 4))
for side in ("left", "right", "bottom"):
    ax_bar.spines[side].set_visible(False)

draw_enrichment(ax_b, enrichment_b, LUNG_WATSC, max_rows=10)
draw_enrichment(ax_c, enrichment_c, ALL_SIX, max_rows=8)

fig.text(0.008, 0.975, "a", fontsize=15, fontweight="bold", va="top")
fig.text(0.405, 0.655, "b", fontsize=15, fontweight="bold", va="top")
fig.text(0.405, 0.385, "c", fontsize=15, fontweight="bold", va="top")

patterns = display.set_index("pattern")
if "WAT-SC&LUNG" in patterns.index:
    source_row = int(display.index[display["pattern"].eq("WAT-SC&LUNG")][0])
    fig.add_artist(
        ConnectionPatch(
            xyA=(float(display.loc[source_row, "count"]), source_row),
            coordsA=ax_bar.transData,
            xyB=(0.0, 0.96),
            coordsB=ax_b.transAxes,
            arrowstyle="-|>",
            connectionstyle="angle3,angleA=0,angleB=90",
            color=LUNG_WATSC,
            linewidth=1.15,
            mutation_scale=9,
        )
    )
all_six_pattern = "&".join(TISSUES)
if all_six_pattern in patterns.index:
    source_row = int(display.index[display["pattern"].eq(all_six_pattern)][0])
    fig.add_artist(
        ConnectionPatch(
            xyA=(float(display.loc[source_row, "count"]), source_row),
            coordsA=ax_bar.transData,
            xyB=(0.0, 0.96),
            coordsB=ax_c.transAxes,
            arrowstyle="-|>",
            connectionstyle="angle3,angleA=0,angleB=90",
            color=ALL_SIX,
            linewidth=1.15,
            mutation_scale=9,
        )
    )

stem = FIGURES / "Figure2_independently_recomputed_available_omes"
fig.savefig(stem.with_suffix(".png"), dpi=320, facecolor="white")
fig.savefig(stem.with_suffix(".pdf"), facecolor="white")
fig.savefig(stem.with_suffix(".svg"), facecolor="white")
plt.close(fig)

print(stem.with_suffix(".png"))
print(stem.with_suffix(".pdf"))
print(stem.with_suffix(".svg"))
```
