## Additional file 10 for "AMORA: a controlled AI agent for traceable multi-omics analysis": AMORA_AGENT_PROMPT.txt

# Path convention: file paths below are relative to the folder containing this prompt (the imported task folder). All plotting tables are in its data/ subfolder.
# Usage: import this FigS5b_PTMSEA_kinase folder into the AMORA Agent and issue the block below.
# The inputs are precomputed plotting tables. Do not write or run external Python/R/command-line scripts, and do not call create_custom_plot_template.
# Save the figure, the displayed-data audit table and the parameter record to the current Agent task directory.

check the inputs first, then call the built-in generate_visualization_plot.

plot_type: ptmsea_enrichment_bubble_matrix
file_path: data/FigS5b_recomputed_ptmsea_values.csv.gz
output_basename: FigS5b
export_formats: [png, pdf, svg]
dpi: 300

Read the gzip long table; map NES to colour and adjusted_p to point size; reuse the sex, time and tissue annotations; do not rerun PTM-SEA. Display only the kinases or pathways significant in at least one tissue/gender/time point (q < 0.05), as in the published panel.
Use the built-in plot type's Arial font and fixed layout; do not change any input values. Return the PNG, PDF, SVG, audit table and parameter record.
