## Additional file 10 for "AMORA: a controlled AI agent for traceable multi-omics analysis": AMORA_AGENT_PROMPT.txt

# Path convention: file paths below are relative to the folder containing this prompt (the imported task folder). All plotting tables are in its data/ subfolder.
# Usage: import this FigS5d_g_Pathway_scatter folder into the AMORA Agent and issue the four blocks below one panel at a time.
# The inputs are precomputed plotting tables. Do not write or run external Python/R/command-line scripts, and do not call create_custom_plot_template.
# Save each figure, the displayed-data audit table and the parameter record to the current Agent task directory.

check the inputs first, then call the built-in generate_visualization_plot.

plot_type: common_direction_pathway_scatter
file_path: data/FigS5d_proteome_vs_metabolome_common_direction_points.csv
title: Common-direction proteome vs metabolome pathway scores
output_basename: FigS5d
export_formats: [png, pdf, svg]
dpi: 300

x = proteome, y = metabolome. This package retains the 53 common-direction points (47 up, 6 down); the all-direction audit table is not included. Plot all 53 points, reuse the recorded Spearman statistics (rho = 0.1904761918697157, p = 0.17188663516669475) and keep the published fixed axis range; do not recompute the all-direction statistics.
Use the built-in plot type's Arial font and fixed layout; do not change any input values. Return the PNG, PDF, SVG, audit table and parameter record.

check the inputs first, then call the built-in generate_visualization_plot.

plot_type: common_direction_pathway_scatter
file_path: data/FigS5e_transcriptome_vs_proteome_common_direction_points.csv
title: Common-direction transcriptome vs proteome pathway scores
output_basename: FigS5e
export_formats: [png, pdf, svg]
dpi: 300

x = transcriptome, y = proteome. This package retains the 278 common-direction points (258 up, 20 down); the all-direction audit table is not included. Plot all 278 points, reuse the recorded Spearman statistics (rho = 0.3280551522448048, p = 2.132541659372912e-08) and keep the published fixed axis range; do not recompute the all-direction statistics.
Use the built-in plot type's Arial font and fixed layout; do not change any input values. Return the PNG, PDF, SVG, audit table and parameter record.

check the inputs first, then call the built-in generate_visualization_plot.

plot_type: common_direction_proteome_acetylome_scatter
file_path: data/FigS5f_proteome_vs_acetylome_common_direction_points.csv
title: AMORA liver 8w | Proteome vs acetylome
output_basename: FigS5f
export_formats: [png, pdf, svg]
dpi: 300

Common up-regulation in red, common down-regulation in blue; do not label pathway names. Fix both axes at -2 to 2 with tick interval 1; show y=x, the linear fit, n, Spearman rho and p. Use all 138 common-direction points for the statistics and do not filter points by the axis range first; 27 of them fall outside the range and are clipped as in the historical plot.
Use the built-in plot type's Arial font and fixed layout; do not change any input values. Return the PNG, PDF, SVG, audit table and parameter record.

check the inputs first, then call the built-in generate_visualization_plot.

plot_type: common_direction_metabolome_transcriptome_scatter
file_path: data/FigS5g_metabolome_vs_transcriptome_common_direction_points.csv
title: Common-direction metabolome vs transcriptome pathway scores
output_basename: FigS5g
export_formats: [png, pdf, svg]
dpi: 300

Common up-regulation in red, common down-regulation in blue; do not label pathway names. Fix both axes at -2 to 2 with tick interval 1; show y=x, n=56, Spearman rho and p; do not add a linear fit.
Use the built-in plot type's Arial font and fixed layout; do not change any input values. Return the PNG, PDF, SVG, audit table and parameter record.

Supporting tables: data/FigS5de_common_direction_summary.csv (Spearman rho/p for panels d-e) and data/FigS5fg_axis_minus2_to2_plot_summary.csv (axis range, clipped-point counts and correlation values for panels f-g) are the annotation sources - use them for annotations only; do not recompute the statistics. PANEL_MAPPING.txt (in this folder) records the correspondence between the internal analysis numbering and the manuscript panel letters.
