## Additional file 10 for "AMORA: a controlled AI agent for traceable multi-omics analysis": File_Introduction.txt

Additional file 10
MoTrPAC reanalysis of training responses across tissues and in liver mitochondria

1. Package contents
The tables and task prompts support Fig. 5 in the manuscript and Fig. S7
in Additional file 1. Top-level directories follow the current figure
numbers; the archive preserves the original analysis labels in subfolder
and file names, script names, prompts and the comparison CSV. The
following table links each directory to the current figure.

  Directory         Archived panel labels    Current manuscript panels
  Fig.5/            Fig3a through Fig3f       Fig. 5a-f
  Fig.S7/           FigS5a through FigS5g     Fig. S7a-g

The figures in the original MoTrPAC publication use their own numbering.
Names such as build_figure1c_recomputed_tables.py are literal filenames.

  Fig.5/         4 analysis folders: 11 CSV tables + 4 prompt records
  Fig.S7/        3 analysis folders: 14 CSV tables + 3 prompt records
  Comparison/    1 CSV - AMORA-versus-original-publication comparison
  File_Introduction.txt  this guide

  Fig.S7/FigS5a_c_Tissue_assays/original_scripts.zip
                         13 original R/Python analysis scripts

In total 35 files: 26 CSV, 8 TXT (seven AMORA_AGENT_PROMPT.txt records and this
guide) and 1 ZIP. Each analysis folder contains a data/ subfolder
and one AMORA_AGENT_PROMPT.txt holding the plotting instructions under which that
panel was produced. File names in the inventory below match the archive.

2. Directory layout and file counts
Fig.5/
  Fig3a_b_MitoCarta_liver/            prompt + data/ (5 CSV)
  Fig3c_d_ProteinAcetyl_scatter/      prompt + data/ (3 CSV)
  Fig3e_SIRT3_SIRT4/                  prompt + data/ (1 CSV)
  Fig3f_NAD_NADH_ratio/               prompt + data/ (2 CSV)
Fig.S7/
  FigS5a_c_Tissue_assays/             prompt + data/ (7 CSV for Fig. S7a and S7c)
                                      + original_scripts.zip (13 scripts)
  FigS5b_PTMSEA_kinase/               prompt + data/ (1 CSV)
  FigS5d_g_Pathway_scatter/           prompt + data/ (6 CSV)
Comparison/
  AMORA_vs_Original.csv               9 panel rows, 5 columns
File_Introduction.txt

3. Fig.5/ - liver mitochondrial adaptation (Fig. 5)

3.1 Fig3a_b_MitoCarta_liver/ - Fig. 5a and Fig. 5b
Fig3a_amora_liver_mitocarta_state_wide.csv: 1,322 rows, one per liver MitoCarta
analyte (feature, feature_ID, ome, tissue, scope_gene, scope_gene_norm,
selection_qval, statistic_source, state_1w to state_8w, path, complete_path
flags). The state columns record the female/male differential state at each
training time point and path the resulting four-step trajectory.
Fig3a_amora_path_ranking.csv: 102 rows (source, rank, path, analyte_count), every
observed trajectory ranked by analyte count; the first five are displayed.
Fig3b_amora_native_bh_liver_markers.csv: 50 rows, the significant marker pathways
per omics layer under the recorded BH scheme, with the full ORA schema.
Fig3b_selected_pathways.csv: 28 rows, the pathway selection displayed in the
published source panel (parent, term_name, enrichment_count).
Fig3b_comparison_exact_summary.csv: 8 rows, the exact-match comparison between
AMORA and published marker sets per omics layer and correction scheme. Under AMORA BH
within each node: 56 published versus 50 AMORA markers, 47 exact matches, recall
0.84, precision 0.94, Jaccard 0.80. Under external BH pooled across the 24 liver
ORAs: recall 0.71, precision 0.98. Transcriptome recall is 1.0 under both schemes.

3.2 Fig3c_d_ProteinAcetyl_scatter/ - Fig. 5c (males) and Fig. 5d (females)
Fig3c_male_paired_sites.csv and Fig3d_female_paired_sites.csv: 8,955 finite
protein-acetylation site pairs each (sex, acetyl_site_id, parent_protein_id,
mapped_gene, protein_class with MitoCarta/other labels, protein_log2fc,
acetyl_log2fc, and P and BH-adjusted values for both layers). These are the
plotted points of the two scatter panels.
Fig3cd_correlation_summary.csv: 6 rows, per sex and protein class, with site
counts, Pearson r (all sites 0.466 male / 0.458 female; MitoCarta 0.362 male /
0.489 female), Spearman rho and OLS slope and intercept.

3.3 Fig3e_SIRT3_SIRT4/ - Fig. 5e
Fig3e_sirt3_sirt4_summary.csv: 20 rows = 2 genes (Sirt3, Sirt4) x 2 sexes x 5
time points (SED, 1w, 2w, 4w, 8w), with mean_log2_change, se, n, pvalue, padj and
significance labels. Four gene-sex-timepoint combinations pass FDR < 0.05 and are
marked with an asterisk in the panel.

3.4 Fig3f_NAD_NADH_ratio/ - Fig. 5f
Fig3f_sample_ratios.csv: 54 rows, one per retained liver sample with sex, group
(control, 1w, 2w, 4w, 8w), NAD_plus, NADH, ratio, valid_ratio and
exclusion_reason. The validity rule is finite values with NADH > 0; five excluded
samples are kept in this table with their reasons.
Fig3f_summary_mean_sd.csv: 10 rows, the group means and SDs plotted in the panel
(2 sexes x 5 groups, n = 4-5 animals). These tables support the main-text
statement that the NAD+/NADH ratio remained unchanged after training.

4. Fig.S7/ - multi-tissue analysis (Fig. S7)

4.1 FigS5a_c_Tissue_assays/ - Fig. S7a and Fig. S7c
The layout for Fig. S7a has nine assays and 20 tissue columns (180 cells) for training-differential
feature counts and proportions.
FigS5a_recomputed_count_matrix.csv and FigS5a_recomputed_proportion_matrix.csv:
the 9 x 20 recomputed matrices (9 data rows each); cells without a recomputation
are empty. METHYL is blank because its exact edgeR QL recomputation exceeded the
local 15.8 GB memory limit.
FigS5a_recomputed_populated_cells.csv: 81 recomputed cells with measured
features, finite P values, regulated counts, differential proportion,
cell_status, blank_reason, method and threshold (IHW adjusted P < 0.05).
FigS5c_independent_gene_membership.csv: 6,670 rows, one per unique
training-responsive gene, with TRUE/FALSE membership in each of the six tissues
(WAT-SC, LIVER, SKM-GN, HEART, LUNG, KIDNEY) and the membership pattern.
FigS5c_independent_intersection_counts.csv: 63 non-empty intersection patterns
with counts and member_count.
FigS5c_displayed_intersections.csv: the 40 combinations drawn in the panel.
FigS5c_key_metrics.csv: 6 rows - 6,670 union genes, 12,786 common six-tissue
background genes, 13 genes responsive in all six tissues, 233 genes unique to the
WAT-SC and LUNG combination, and 5 of 6 assays recomputed (METHYL blank). The
tables reproduce the main-text values: 9,903 differential features mapped to 6,670
unique genes, a tissue-specific majority of 67.6%, and WAT-SC holding the largest
single-tissue count (1,295).

4.2 FigS5b_PTMSEA_kinase/ - Fig. S7b
FigS5b_recomputed_ptmsea_values.csv: 3,080 rows (55 signatures x 56
tissue-sex-timepoint combinations; 2,720 with finite NES/FDR, 501 significant at
q < 0.05), with kinase/pathway group, label, signature_id, tissue, sex,
timepoint, contrast, nes, adjusted_p, value_source and paper_value_copied. Seven
tissues x 8 sex-timepoint contrasts are covered.

4.3 FigS5d_g_Pathway_scatter/ - Fig. S7d to Fig. S7g
FigS5d_proteome_vs_metabolome_common_direction_points.csv: 53 rows (47 common up,
6 common down), matching the panel annotation n = 53; common-direction Spearman
rho 0.190 (P = 0.17).
FigS5e_transcriptome_vs_proteome_common_direction_points.csv: 278 rows (258 up,
20 down), matching n = 278; rho 0.328 (P = 2.1E-08).
FigS5f_proteome_vs_acetylome_common_direction_points.csv: 138 rows, matching
n = 138; common-direction Spearman rho 0.676 (P = 9.7E-20).
FigS5g_metabolome_vs_transcriptome_common_direction_points.csv: 56 rows, matching
n = 56; rho 0.520 (P = 4.0E-05); all 174 pathway pairs give rho = -0.091
(P = 0.234) before the common-direction restriction.
FigS5de_common_direction_summary.csv: 3 rows with all, common-up, common-down and
excluded counts and the Spearman values for all points and for common-direction
points (172/174/383 pathway pairs respectively).
FigS5fg_axis_minus2_to2_plot_summary.csv: 2 rows, the per-pair plot summary with
axis restriction, outside-axis counts and correlation values. Note that 27 of the
138 points in Fig. S7f fall outside the fixed -2 to 2 display range but remain in the
statistics.

5. Fig.S7/FigS5a_c_Tissue_assays/original_scripts.zip - the 13 analysis scripts and their methods
The ZIP holds original_scripts/S5a/ (9 files), S5b/ (2) and S5c/ (2).

5.1 Scripts in S5a/ for Fig. S7a - feature statistics and the assay-by-tissue matrix
run_official_training_da.R: recomputes the training-response omnibus P values from
sample-level matrices using the paper package MotrpacRatTraining6mo, never loading
precomputed *_DA objects. Method by assay: RNA uses a DESeq2 negative-binomial
likelihood-ratio test by sex on raw counts; ATAC uses a raw-count filter, quantile
normalization with voom and a limma moderated F-test by sex; PROT, PHOSPHO, ACETYL
and UBIQ use limma moderated F by sex. Sex-specific results are combined with
Fisher's method (metap). Output is a feature-level gzipped CSV, an RDS, and a
manifest per assay/tissue.
run_transcript_lrt_sexwise_fix.R: a rank-safe reproduction of the package's
transcript_training_da() for ADRNL RNA. It applies the package's own
fix_covariates() within each sex before DESeq2 LRT fitting, because the RIN
covariate is constant in one sex after imputation and would make the design matrix
rank-deficient.
run_immuno_official_once.R: runs the paper package's complete immunoassay training
model once (Gaussian linear model LRT with the CHEX4 covariate), then splits the
independently recomputed results by Figure 1c tissue instead of repeating the
identical all-tissue fit per output directory. Requires lmtest and metap.
run_metab_official_metareg.R: recomputes metabolomics training and timewise
statistics from normalized sample matrices, annotates them with non-statistical
platform metadata, and runs the package's metabolite meta-regression (limma,
metap, metafor, nloptr). Checkpoints of the training and timewise tables are saved
as RDS.
apply_ihw_across_assay.R: applies the paper's across-dataset IHW correction to the
newly recomputed omnibus P values (lambda and grenander_binsize are command-line
parameters; historical runs used lambda=19 with binsize=10, and auto with 500 for
ATAC / 10 for IMMUNO). It counts features at IHW q < 0.05 and writes an IHW CSV.GZ,
a per-tissue summary CSV, a manifest TSV and two RDS objects. It never reads
precomputed differential-analysis tables.
run_official_method_batch.py and run_metab_official_metareg_batch.py: Python batch
wrappers. They loop over the assay x tissue (or metabolomics tissue) list, call the
corresponding R script with an output directory and scratch directory, skip any
case whose manifest already exists (checkpoint/restart), record wall time and
failures, and write a per-assay status JSON. They are orchestration only and do
not change the statistical model.
build_figure1c_recomputed_tables.py: the direct producer of the three Fig. S7a
tables. It reads the nine IHW summary CSVs (ATAC and IMMUNO from their
*_IHW_auto_trial subfolders), normalizes tissue aliases, and for each (assay,
tissue) cell takes measured_features, finite_p_values and
recomputed_ihw_lt_0_05. The differential proportion is significant / measured. It
writes the 9 x 20 count and proportion matrices (empty where no recomputation
exists), the 81 populated cells with method and threshold annotations, a full
180-cell audit with blank reasons, and build_summary.json (paper_values_copied =
false). METHYL is recorded as a resource-limited blank, not a copied paper value.
validate_figure1c_recomputed.py: independent machine validation of the above. It
asserts 180 audit cells / 81 recomputed cells, the exact expected assay-tissue
footprint, status counts 81 independently recomputed / 91 not measured / 8
resource-limited, that every populated proportion equals count/measured, that
METHYL rows are empty, and that the PNG/PDF/SVG outputs exist with the expected
signature and 5155 x 2470 pixel dimensions. It writes validation.json.

5.2 Scripts in S5b/ for Fig. S7b - PTM-SEA and kinase signatures
run_figure3b_ptmsea.R: recomputes phosphoproteomics timewise t statistics from the
sample matrices (no precomputed PHOSPHO_DA object), maps rat sites to human sites,
writes GCT inputs, and runs the paper's PTM-SEA implementation through the
official ssGSEA2.0 wrapper (Biostrings, stringr, cmapR, ssGSEA2, data.table). The
permutation count is a command-line argument whose default is 10; the historical
validation run had to be invoked with 1000 explicitly. The script does not set a
random seed, so a fresh permutation run is not guaranteed to reproduce the stored
values numerically.
build_figure3b_from_ptmsea.py: the direct producer of the Fig. S7b value table. It
locates the nperm=1000 scores and fdr-pvalues GCT pairs for seven tissues, parses
GCT v1.3, and for each of the 55 published row identities x 8 sex-timepoint
contrasts extracts NES and adjusted P, producing the 3,080-row long table plus a
per-tissue input audit and a reproduction manifest. The same file also draws the
bubble heatmap (within-group average-linkage Euclidean clustering of row-standardized
NES, bubble area driven by adjusted P). Only the published row identities are
reused; every plotted score is independently recomputed.

5.3 Scripts in S5c/ for Fig. S7c - gene membership and intersections
build_figure2_independent.R: reads saved feature-level IHW RDS objects for five
assays (ATAC, TRNSCRPT, PROT, PHOSPHO, IMMUNO; METHYL is absent), keeps features
at q < 0.05, maps them with FEATURE_TO_GENE_FILT.rda to gene symbols and builds a
six-tissue boolean membership matrix. Within a tissue, a gene is positive if ANY
assay is significant; exact intersections over all six-tissue combinations are then
counted. It writes the 6,670-row gene membership table, the 63 intersection counts,
key metrics, mapping and assay-status audits, a common six-tissue gene background,
local KEGG pathway enrichment tables, an RDS of enrichment results and a
reproduction manifest TSV. It never reads TRAINING_REGULATED_FEATURES.
draw_figure2_independent.py: contains the selection rule behind
FigS5c_displayed_intersections.csv. canonical_members() converts a pattern string
into the ordered six-tissue tuple; choose_display_rows() sorts intersections by
count descending, keeps the top 40, and forcibly retains the WAT-SC&LUNG and
all-six-tissues patterns when present. The rest of the file draws the UpSet figure
and the enrichment bar panels.

6. Method scope and limitations of the archived scripts
The 13 scripts document the computational methods. Running them requires
updating the original local paths and configuring the R library. External
inputs include raw sample matrices, feature-level IHW RDS objects,
nperm=1000 PTM-SEA GCT exports, PTMsigDB v1.9.0 with rat-to-human site mappings,
and FEATURE_TO_GENE_FILT.rda / GENE_UNIVERSES.rda. The historical parameter
records (IHW lambda/grenander settings, seed = 1, IHW 1.38.0) are likewise kept
outside this package. The panel-specific plotting prompts refer to the
CSV tables in the corresponding data folders.

7. Comparison/ - AMORA results against the original publication
AMORA_vs_Original.csv has nine data rows and five columns. The first
column, "File 3 panel", uses archived labels. Its entries "Fig. 3a" to
"Fig. 3f" correspond to the current Fig. 5a-f, and "Fig. S5a" to
"Fig. S5c" correspond to the current Fig. S7a-c. The remaining columns
give the comparison item, original value, AMORA value and comparison.

Selected results by current panel

Fig. 5b. Of 56 published and 50 AMORA markers, 47 matched exactly
(recall 83.93%, precision 94.00%, Jaccard similarity 79.66%).

Fig. 5c and 5d. The comparison includes 8,955 site pairs. Pearson
correlations were 0.4659 and 0.4577, with a cross-method Spearman
correlation of 1.0000.

Fig. S7a. Across the 81 paired cells, 33,611 features responded to
training in the reanalysis, compared with 33,909 in the publication.

Fig. S7b. At q < 0.05, 501 of 2,720 combinations met the threshold,
compared with 479 in the publication. The Pearson correlation between
normalized enrichment scores was 0.99937.

Fig. S7c. The union contained 6,670 genes, compared with 7,115 in the
publication. Of 6,503 shared genes, 5,988 had identical membership
across the six tissues.
