## Additional file 1 for "AMORA: a controlled AI agent for traceable multi-omics analysis"

Email: Xin Lin, linxin@sdfmu.edu.cn

Yilin Liu, 20252120165@email.sdfmu.edu.cn

Xinyue Guo, guoxinyue@email.sdfmu.edu.cn

Haomiao Sun, 20252110183@email.sdfmu.edu.cn

Huan Peng, penghuan0513@163.com

Zhenjia Guo, 3070132646@qq.com

* Correspondence: Ziqian Hao, haoziqian@sdfmu.edu.cn

Liyuan Fan, flyfan0607@163.com

Pengyuan Du, dpy201100090111@163.com

### Supplementary Figures and Tables

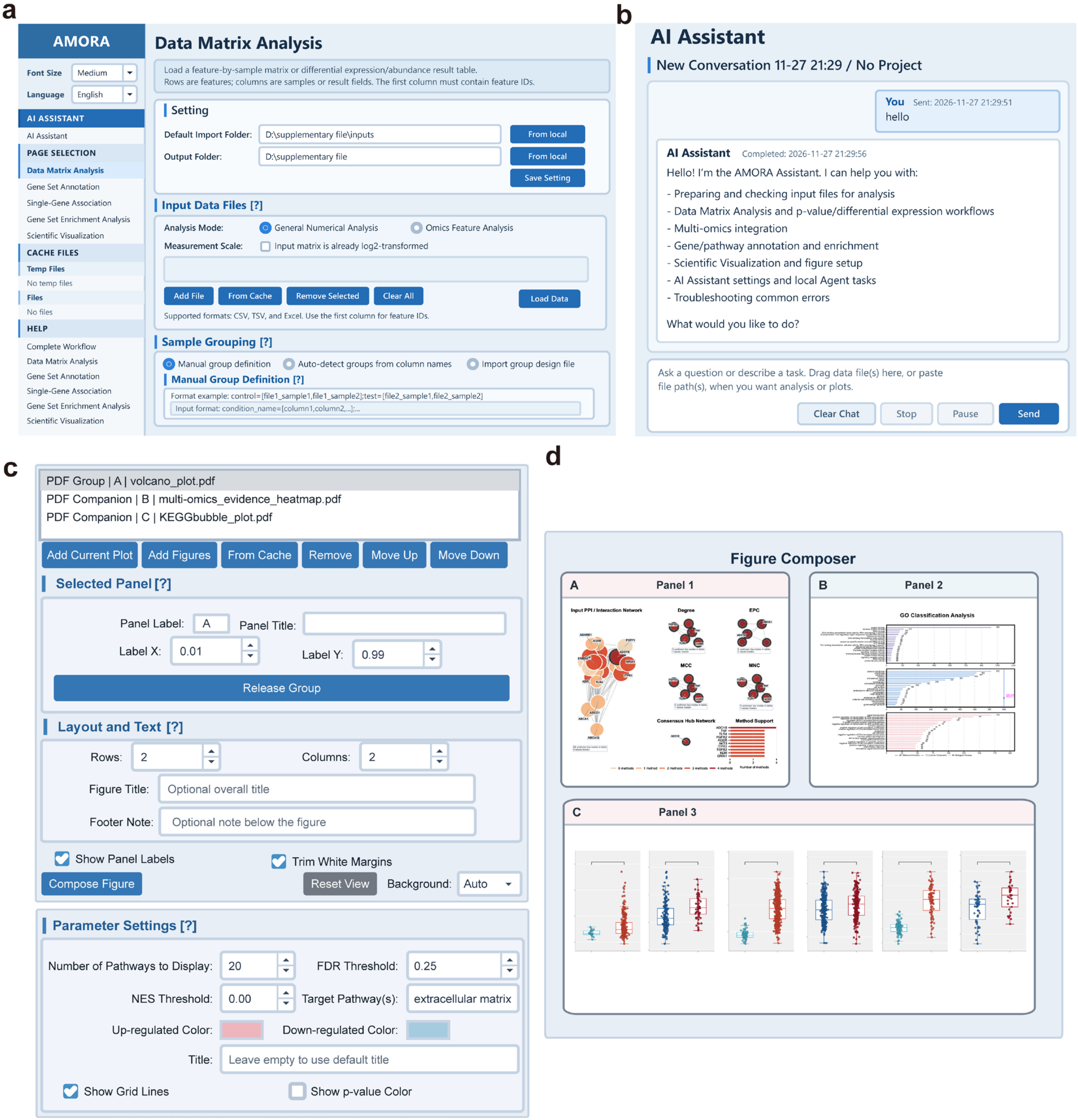



**Fig. S1. Visualization image editing interface.**

**a.** Data Matrix Analysis interface for selecting input files and defining sample groups. **b.** AI Assistant conversation window. **c.** Figure Composer interface for importing project or cached panels, defining rows and columns, adding panel labels, titles, or footnotes, and adjusting order and margins. **d.** Example multi-panel composition assembled from DS1 outputs and exportable as PDF or a high-resolution raster image.

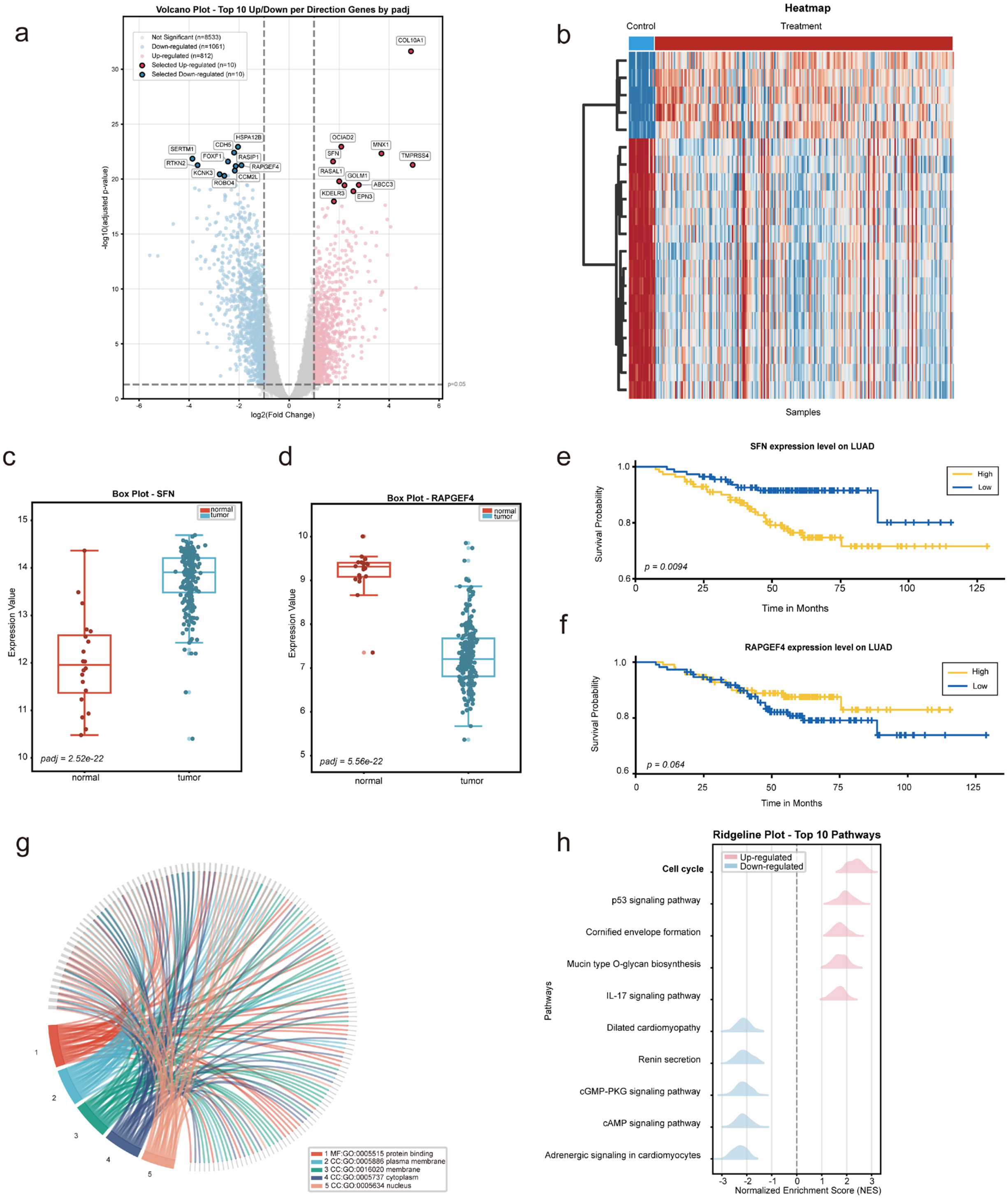


**Fig. S2. Differential-expression and pathway outputs for GSE31210**

**a.** Volcano plot of $\log_2$ fold change (log2FC) versus –log10 adjusted $P$ value, with significantly upregulated and downregulated genes highlighted. **b.** Heatmap of selected differentially expressed genes (DEGs) across tumor and normal samples after row-wise Z-score scaling and hierarchical clustering. **c.** Box plot showing SFN expression. **d.** Box plot showing RAPGEF4 expression. In **c.** and **d.,** each point represents one sample, and $P$ values were calculated using the Mann–Whitney U test. **e.** and **f.** Exploratory Kaplan–Meier curves for the genes shown in **c.** and **d**. **g**. Chord diagram linking enriched Gene Ontology (GO) terms to their member genes. **h**. Ridge plot of the top ten Kyoto Encyclopedia of Genes and Genomes (KEGG) gene sets, with normalized enrichment score (NES) on the horizontal axis and color indicating enrichment direction.

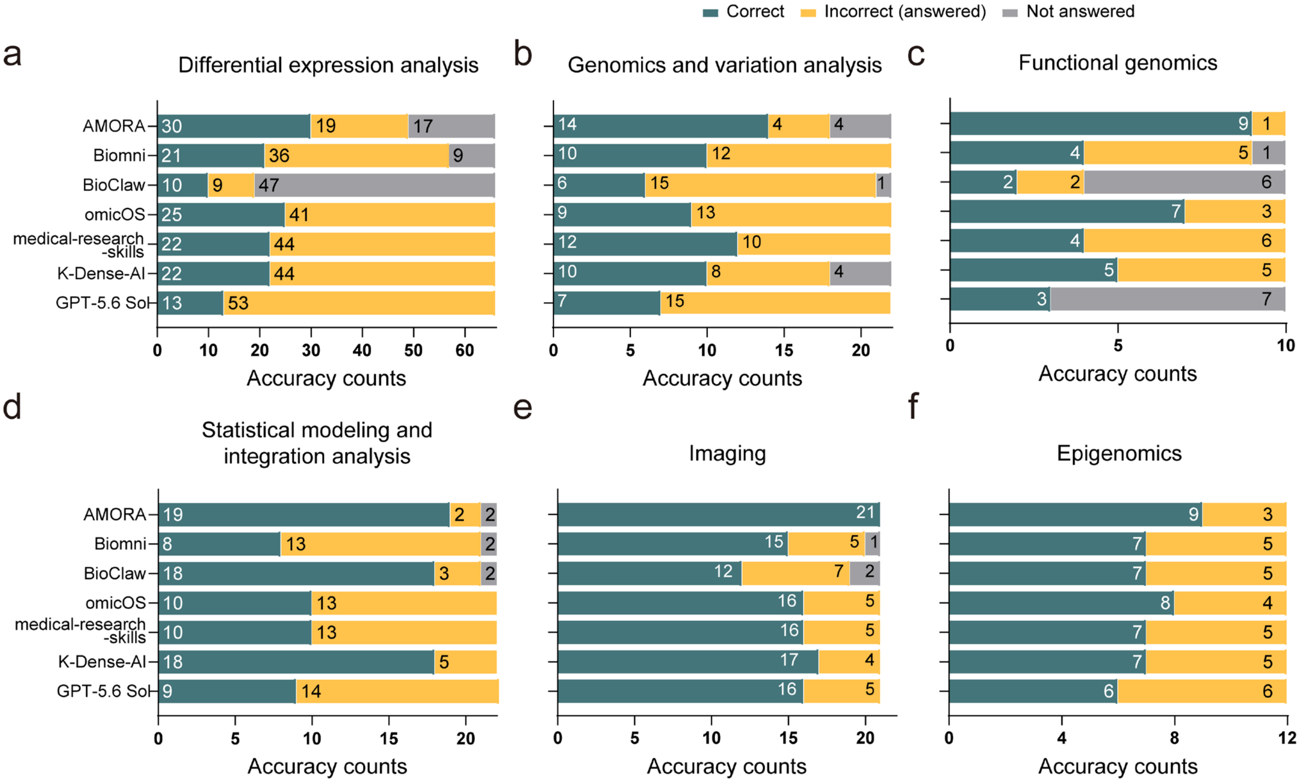



**Fig. S3. Distribution of response situations for each of the six analysis categories.**

Each panel shows the response and judgment situation of each question within the category. **a.** Differential expression analysis, **b.** Genomics and variation analysis, **c.** Functional genomics, **d.** Statistical modeling and integration analysis, **e.** Imaging, and **f.** Epigenomics.

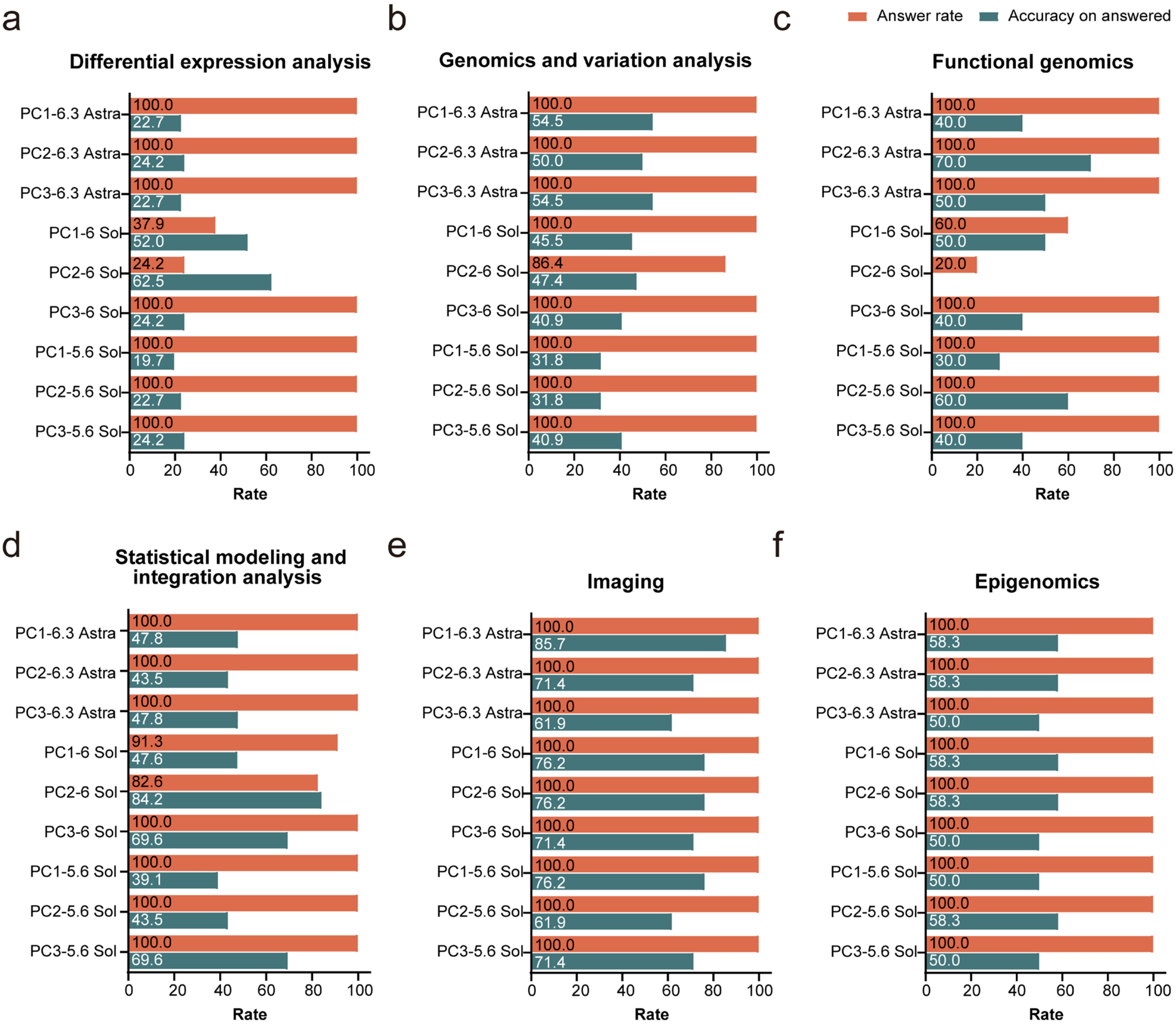


**Fig. S4. Accuracy and response rates for answers in six analysis categories in Codex.**

Each panel shows the response and judgment situation of each question within the category. **a.** Differential expression analysis, **b.** Genomics and variation analysis, **c.** Functional genomics, **d.** Statistical modeling and integration analysis, **e.** Imaging, and **f.** Epigenomics.

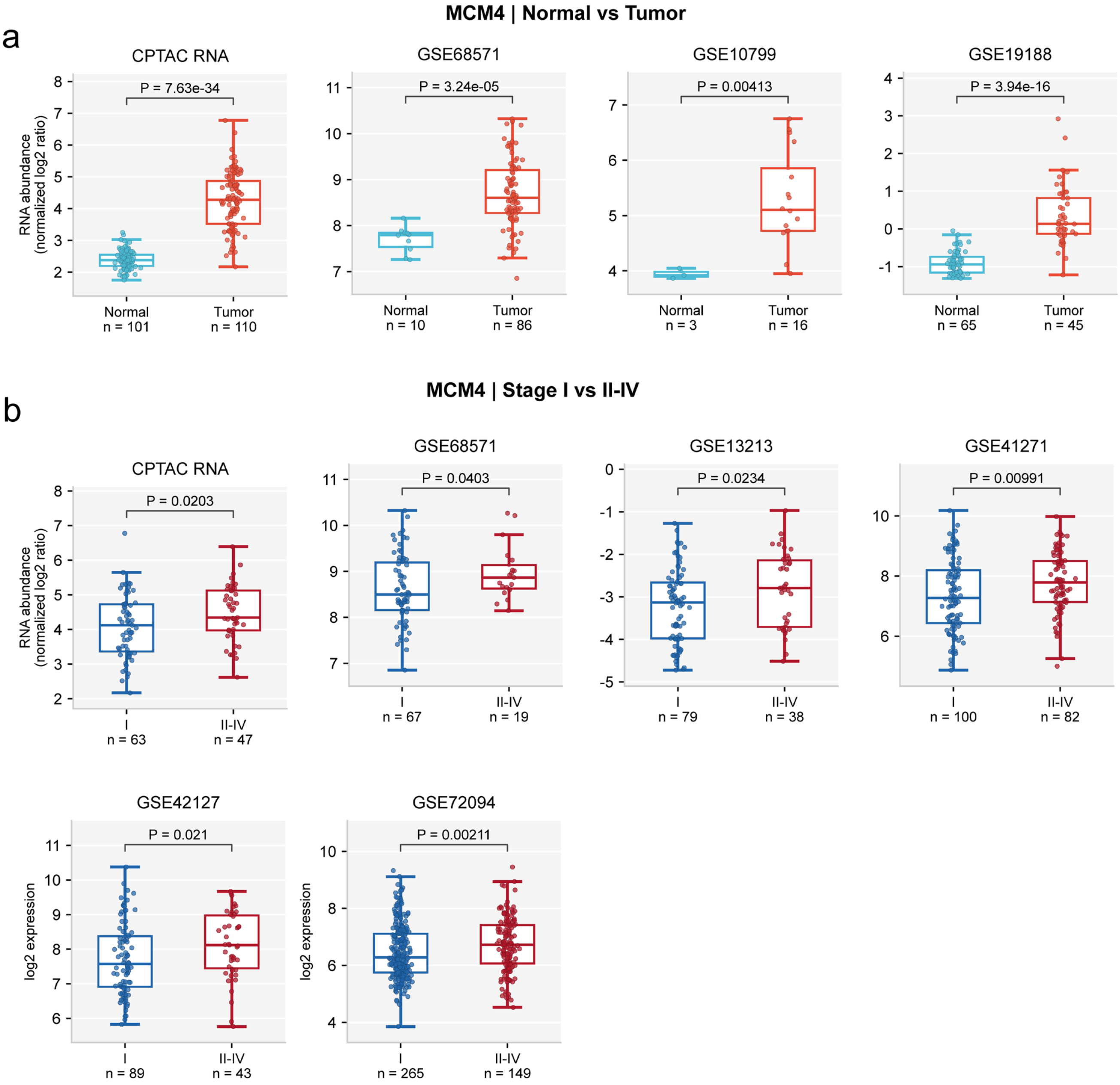


**Fig. S5. Analysis of gene co-expression associations**

**a.** The box plot shows the expression levels of MCM4 in normal and tumor tissues in multiple validation datasets. **b.** It shows the differential expression levels of MCM4 in tumor tissues according to clinical stages**.** The $P$ value is calculated through the Mann-Whitney U test.

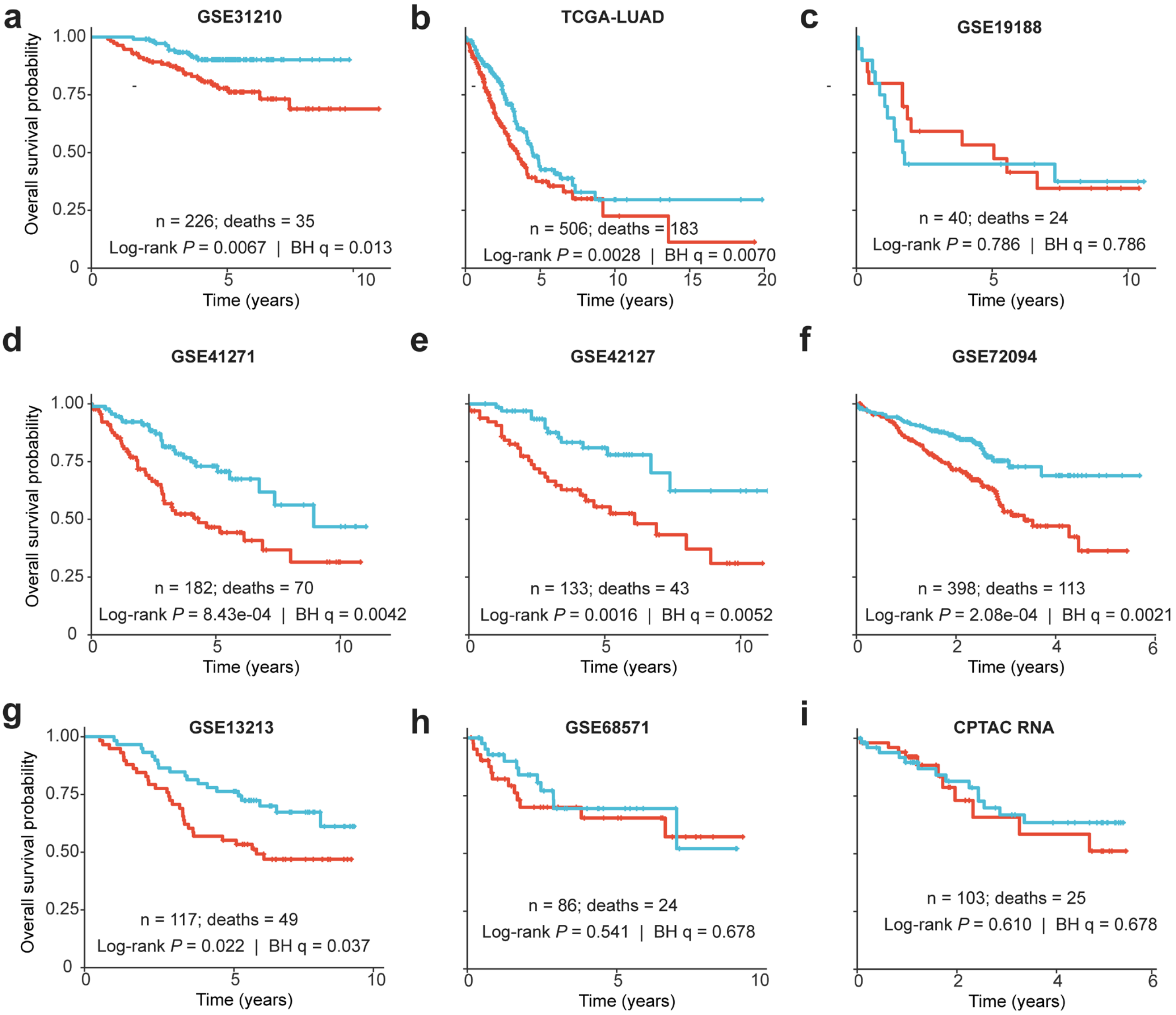


**Fig. S6. The survival curves of MCM4 in LUAD datasets**

Exploratory Kaplan–Meier curves of overall survival for MCM4, measured at the transcriptomic (RNA) level in nine lung adenocarcinoma cohorts with evaluable survival data. **a.** GSE31210; **b.** TCGA-LUAD. **c.** GSE19188, **d.** GSE41271, **e.** GSE42127, **f.** GSE72094, **g.** GSE13213, **h.** GSE68571, **i.** CPTAC-LUAD RNA layer. Within each cohort, patients were dichotomised at the cohort-specific median MCM4 expression into high (red; expression > median) and low (blue; expression ≤ median) groups of equal or near-equal size.

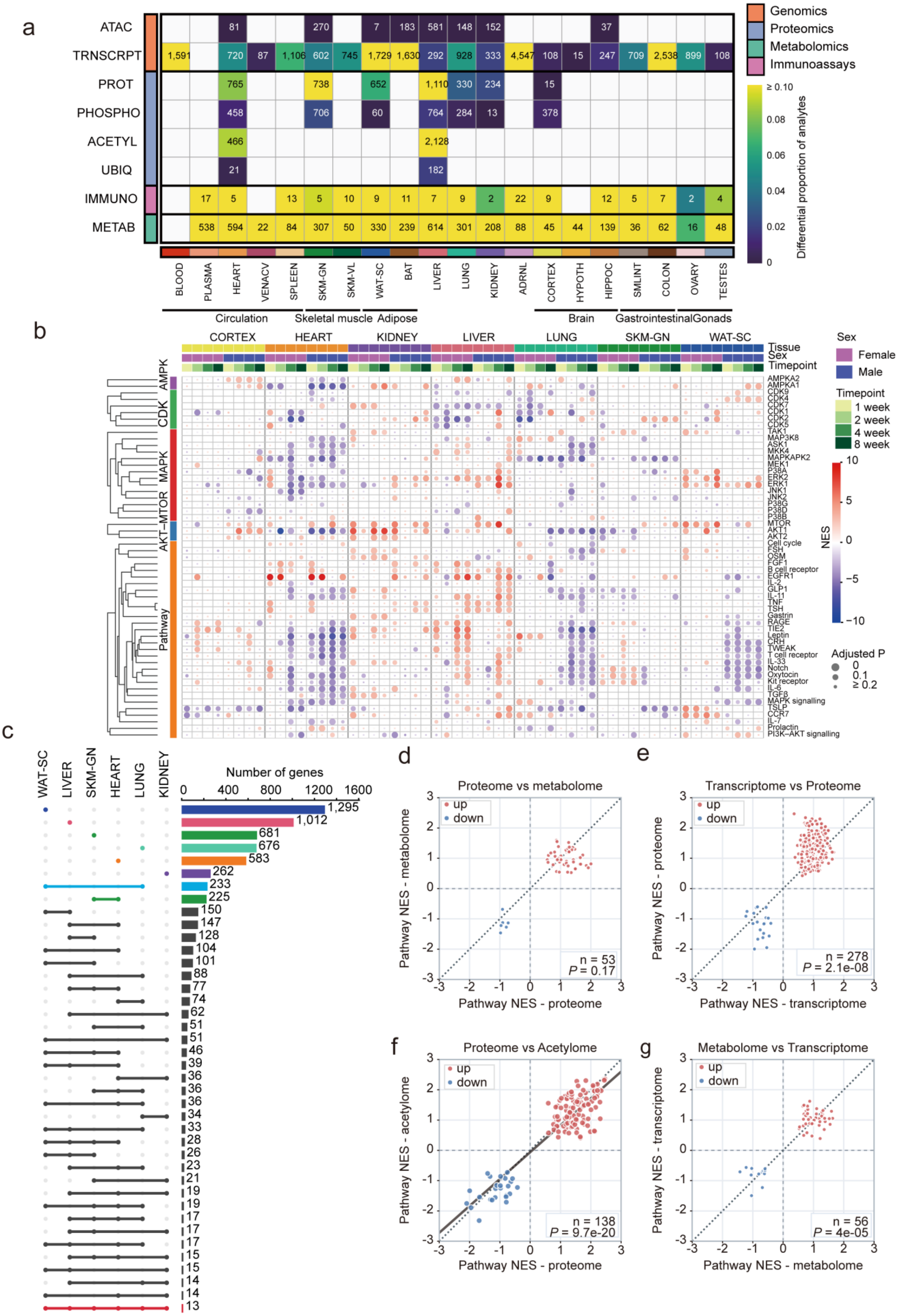

a
ATAC 81 270 7 183 581 148 152 37
TRNSCRPT 1,591 720 87 1,106 602 745 1,729 1,630 292 928 333 4,547 108 15 247 709 2,538 899 108
PROT 765 738 652 1,110 330 234 15
PHOSPHO 458 706 60 764 284 13 378
ACETYL 466 2,128
UBIQ 21 182
IMMUNO 17 5 13 5 10 9 11 7 9 2 22 9 12 5 7 2 4
METAB 538 594 22 84 307 50 330 239 614 301 208 88 45 44 139 36 62 16 48
BLOOD PLASMA HEART VENACV SPLEEN SKM-GN SKM-VL WAT-SC BAT LIVER LUNG KIDNEY ADRNL CORTEX HYPOTH HIPPOC SMLINT COLON OVARY TESTES
Circulation
Skeletal muscle
Adipose
Brain
Gastrointestinal
Gonads
Genomics
Proteomics
Metabolomics
Immunoassays
Differential proportion of analytes
≥ 0.10
0.08
0.06
0.04
0.02
0
b
CORTEX HEART KIDNEY LIVER LUNG SKM-GN WAT-SC
Tissue
Sex
Timepoint
AMPK
CDK
MAPK
AKT–MTOR
Pathway
AMPKA2
AMPKA1
CDK9
CDK4
CDK7
CDK1
CDK2
CDK5
TAK1
MAP3K8
ASK1
MKK4
MAPKAPK2
MEK1
P38A
ERK2
ERK1
JNK1
JNK2
P38G
P38D
P38B
MTOR
AKT1
AKT2
Cell cycle
FSH
OSM
FGF1
B cell receptor
EGFR1
IL-2
GLP1
IL-11
TNF
TSH
Gastrin
RAGE
TIE2
Leptin
CRH
TWEAK
T cell receptor
IL-33
Notch
Oxytocin
Kit receptor
IL-6
TGFβ
MAPK signalling
TSLP
CCR7
IL-7
Prolactin
PI3K–AKT signalling
Sex
Female
Male
Timepoint
1 week
2 week
4 week
8 week
NES
10
5
0
−5
−10
Adjusted P
0
0.1
≥ 0.2
c
WAT-SC LIVER SKM-GN HEART LUNG KIDNEY
Number of genes
0 400 800 1200 1600
1,295
1,012
681
676
583
262
233
225
150
147
128
104
101
88
77
74
62
51
51
46
39
36
36
36
34
33
28
26
23
21
19
19
17
17
17
15
15
14
14
13
d
Proteome vs metabolome
up
down
Pathway NES - metabolome
3 2 1 0 -1 -2 -3
n = 53
*P* = 0.17
-3 -2 -1 0 1 2 3
Pathway NES - proteome
e
Transcriptome vs Proteome
up
down
Pathway NES - proteome
3 2 1 0 -1 -2 -3
n = 278
*P* = 2.1e-08
-3 -2 -1 0 1 2 3
Pathway NES - transcriptome
f
Proteome vs Acetylome
up
down
Pathway NES - acetylome
3 2 1 0 -1 -2 -3
n = 138
*P* = 9.7e-20
-3 -2 -1 0 1 2 3
Pathway NES - proteome
g
Metabolome vs Transcriptome
up
down
Pathway NES - transcriptome
3 2 1 0 -1 -2 -3
n = 56
*P* = 4e-05
-3 -2 -1 0 1 2 3
Pathway NES - metabolome

**Fig. S7. Summary of the multi-omics dataset from MoTrPAC.**

**a.** The number of training regulatory features in the MoTrPAC original text, with IHW-adjusted $P < 0.05$. Each cell represents the results of a single tissue and data type. The color indicates the proportion of differentiation in the measured features. **b.** The activity changes of the selected kinases and signaling pathways were estimated by using the PTM feature enrichment analysis in the phosphatase omics data. Only the kinases or pathways that show significant differences in at least one organization, gender or time point (q value $< 0.05$) are displayed. The heatmap shows the normalized enrichment score (NES) in color; the tissue, gender and time point groups are used as columns, and the kinases or pathways as rows. Kinases are classified by family; the rows are hierarchically clustered within each group. **c.** UpSet plot showing the gene sets associated with each tissue for training regulation. The stripes and dots representing tissue-specific differential genes are colored according to the tissue color. **d.-g.** Intersection diagram of pathway enrichment results between proteomics and acetylation, as well as transcriptomics and metabolomics, in the liver.

**Table S1. Software packages used in AMORA**

| Functional | Package | Version | Function |
| --- | --- | --- | --- |
| GUI | Python | 3.10.11 | Core runtime environment for the application |
| | PyQt5 | 5.15.9 | Graphical user interface framework; windowing, widgets, and event handling |
| Data processing | pandas | 2.2.0 | Tabular data manipulation, merging, and file merging workflows |
| | NumPy | 1.26.4 | Numerical array operations underlying all computational modules |
| | SciPy | 1.15.3 | Scientific computing routines and statistical tests |
| Statistics | PyDESeq2 | 0.5.2 | Differential expression analysis of raw count data |
| | statsmodels | 0.14.6 | Statistical models, hypothesis testing, and multiple-testing correction |
| | patsy | 1.0.2 | Formula-based design-matrix specification for statistical models |
| | scikit-posthocs | 0.13.0 | Post hoc pairwise comparison tests |
| Batch correction and enrichment | pyComBat | 0.20 | Batch effect removal (ComBat) across datasets |
| | GSEApy | 1.1.11 | Gene set enrichment analysis (GSEA) and pathway enrichment |
| Visualization | Matplotlib | 3.8.3 | Core plotting engine for result figure generation |
| | seaborn | 0.13.2 | Statistical graphics built on Matplotlib |
| | adjustText | 1.3.0 | Automatic label placement to avoid overlapping text in plots |
| | NetworkX | 3.4.2 | Graph construction and layout for network and pathway visualizations |
| File Input/Output and Documents | openpyxl | 3.1.5 | Reading and writing Excel (.xlsx) result files |
| | xlrd | 2.0.2 | Reading legacy Excel (.xls) files |
| | Pillow | 10.2.0 | Raster image loading, processing, and export |
| | PyMuPDF | 1.27.2.3 | PDF rendering and editing in the integrated PDF editor |
| APIs | MyGene.py | 3.2.2 | Gene identifier mapping and annotation queries |
| | biothings-client | 0.4.1 | Client framework for BioThings API services |
| HTTP networking | Requests | 2.34.2 | Synchronous HTTP requests to REST APIs |
| | HTTPX | 0.28.1 | HTTP client supporting asynchronous requests |
| | urllib3 | 2.7.0 | Low-level connection pooling, retries, and TLS |
| Utilities | joblib | 1.5.2 | Parallel execution and caching of computational results |
| | tqdm | 4.67.1 | Progress bars for long-running analyses |
| | tomli | 2.3.0 | Parsing of TOML configuration files |

**Table S2. Contents of the result folder from differential and enrichment analysis**

| Folder/File Name | Content |
| --- | --- |
| 01_inputs | Input data files used by each module |
| 02_results | Result data files generated by each module's analysis |
| 03_figures | Figures generated from the result files |
| 04_parameters | Parameters and method descriptions for each analysis |
| 05_reports | AI-generated result reports |
| 06_logs | Runtime logs |
| 07_tasks | Per-question detailed-record directories for multi-question batch tasks |
| 08_detailed_record | Step-by-step detailed process records (auto/detailed record mode) |
| 99_other | Uncommon files not covered by the categories above |
| README.txt | README file describing the contents of the other folders |

**Table S3. Comparison of AI Agents**

| Agent | Deployment and Interaction | Functional Support |
| --- | --- | --- |
| AMORA | Local desktop application with integrated controlled AI Agent and GUI | Covers evidence retrieval, matrix analysis, pathway analysis, multi-omics integration, visualization, and plate composition |
| BioMedAgent | Primarily command-line operation; requires additional environment and cache management before and after runs | Can complete some machine learning or omics analysis tasks |
| Bioclaw | Built on a Node.js orchestrator with isolated Docker-containerized execution, it supports group-chat interaction and dual model backends. | Completes differential expression and GO/KEGG/GSEA enrichment analyses, returning figures and structured result files. |
| K-Dense-AI | Depends on models or platforms supporting Skills; toolset-oriented | Rich differential analysis figures, generates multiple result file types |
| Medical-research-skill | Depends on models or platforms supporting Skills; toolset-oriented | Can complete differential analysis, GO/KEGG enrichment, and figure generation |
| OmicOS | Supports client-side operation as a desktop application; allows file import for direct invocation. | Supports answering biomedical and omics-related questions via natural language, but has a limited free quota and requires payment for continued use. |
| Biomni | Supports running via command line in WSL or through a web interface. | Supports a broad range of biomedical questions and covers tasks across multiple domains. |

**Table S4. Public multi-omics validation datasets**

| Dataset | Research focus | Sample size | Omics type | Source | Platform | NT | Stage | OS |
| --- | --- | --- | --- | --- | --- | --- | --- | --- |
| GSE31210 | Lung adenocarcinoma (LUAD) | 20/226 (normal/tumor) | Trans | GEO | Affymetrix HG-U133 Plus 2.0 (GPL570) | 1 | 1 | 1 |
| GSE10799 | Lung adenocarcinoma (LUAD) | 3/16 (normal/tumor) | Trans | GEO | Affymetrix HG-U133 Plus 2.0 (GPL570) | 1 | 0 | 0 |
| TCGA-LUAD | Lung adenocarcinoma (LUAD) | 59/542 (normal/tumor) | Trans | GDC | RNA sequencing | 1 | 1 | 1 |
| GSE68571 | Lung adenocarcinoma (LUAD) | 10/86 (normal/tumor) | Trans | GEO | Affymetrix Human Full Length HuGeneFL Array (GPL80) | 1 | 1 | 1 |
| GSE19188 | Lung adenocarcinoma (LUAD) | 65/45 (normal/tumor) | Trans | GEO | Affymetrix Human Genome U133 Plus 2.0 Array (GPL570) | 1 | 0 | 1 |
| GSE30219 | Lung adenocarcinoma (LUAD) | 14/85 (normal/tumor) | Trans | GEO | Affymetrix Human Genome U133 Plus 2.0 Array (GPL570) | 1 | 1 | 1 |
| GSE75037 | Lung adenocarcinoma (LUAD) | 83/83 (normal/tumor) | Trans | GEO | Illumina HumanWG-6 v3.0 Expression BeadChip (GPL6884) | 1 | 1 | 0 |
| phs001287.v10.p5 | Lung adenocarcinoma (LUAD) | 101/110 (normal/tumor) | Trans | GDC | RNA-seq (HiSeq4000) | 1 | 1 | 1 |
| PDC000153 | | | PROT | CPTAC | Mass Spectrometry | 1 | 1 | 0 |
| GSE242357 | exercise training across rat tissues | 19 tissues in male and female rats trained for 1, 2, 4 or 8 weeks. | ATAC | GEO | Illumina NovaSeq 6000 (GPL25947) | 0 | 0 | 0 |
| GSE242354 | | | Trans | GEO | Illumina NovaSeq 6000 (GPL25947) | 0 | 0 | 0 |
| MSV000092911 | | | PROT | MassIVE | LC–MS/MS | 0 | 0 | 0 |
| MSV000092925 | | | PHOSPHO | MassIVE | LC–MS/MS | 0 | 0 | 0 |
| MSV000092924 | | | ACETYL | MassIVE | LC–MS/MS | 0 | 0 | 0 |
| MSV000092931 | | | UBIQ | MassIVE | LC–MS/MS | 0 | 0 | 0 |
| SDY2193 | | | IMMUNO | ImmPort | Luminex multiplexed immunoassays | 0 | 0 | 0 |

| Dataset | Research focus | Sample size | Omics type | Source | Platform | NT | Stage | OS |
| --- | --- | --- | --- | --- | --- | --- | --- | --- |
| PR001020 | | | METAB | MW | Multiple targeted | 0 | 0 | 0 |
| GSE18842 | Non-small-cell lung cancer | 45/46 (normal/tumor) | Trans | GEO | Affymetrix Human Genome U133 Plus 2.0 Array (GPL570) | 1 | 0 | 0 |
| GSE30784 | Oral squamous cell carcinoma | 45/167 (normal/tumor) | Trans | GEO | Affymetrix Human Genome U133 Plus 2.0 Array (GPL570) | 1 | 0 | 0 |
| GSE33356 | Lung cancer in Taiwanese women who never smoked | 60/60 (normal/tumor) | Trans | GEO | Affymetrix Human Genome U133 Plus 2.0 Array (GPL570) | 1 | 1 | 0 |
| GSE53757 | Clear cell renal cell carcinoma | 72/72 (normal/tumor) | Trans | GEO | Affymetrix Human Genome U133 Plus 2.0 Array (GPL570) | 1 | 1 | 0 |
| GSE54129 | Gastric cancer | 21/111 (normal/tumor) | Trans | GEO | Affymetrix Human Genome U133 Plus 2.0 Array (GPL570) | 1 | 0 | 0 |
| GSE66229 | Gastric cancer (ACRG cohort) | 100/300 (normal/tumor) | Trans | GEO | Affymetrix Human Genome U133 Plus 2.0 Array (GPL570) | 1 | 0 | 0 |
| GSE138202 | Colorectal cancer | 8/8 (normal/tumor) | Trans | GEO | Illumina HiSeq X Ten (GPL20795) | 1 | 0 | 0 |
| GSE196006 | Early-onset colorectal cancer | 21/21 (normal/tumor) | Trans | GEO | Illumina MiSeq (GPL15520) | 1 | 1 | 0 |
| GSE251845 | Later-onset colorectal cancer | 22/22 (normal/tumor) | Trans | GEO | Illumina NovaSeq 6000 (GPL24676) | 1 | 1 | 0 |
| GSE13213 | Lung adenocarcinoma (LUAD) | 117 (tumor) | Trans | GEO | Agilent-014850 Whole Human Genome Microarray 4x44K G4112F (GPL6480) | 0 | 1 | 1 |
| GSE41271 | Non-small-cell lung cancer (NSCLC) | 275 (tumor) | Trans | GEO | Illumina HumanWG-6 v3.0 Expression BeadChip (GPL6884) | 0 | 1 | 1 |
| GSE42127 | Non-small-cell lung cancer (NSCLC) | 176 (tumor) | Trans | GEO | Illumina HumanWG-6 v3.0 Expression BeadChip (GPL6884) | 0 | 1 | 1 |
| GSE72094 | Lung adenocarcinoma (LUAD) | 442 (tumor) | Trans | GEO | Rosetta/Merck Human RSTA Custom Affymetrix 2.0 microarray (GPL15048) | 0 | 1 | 1 |

**Omics type：** Trans, transcriptomics. ATAC, assay for transposase-accessible chromatin. PROT, proteomics. PHOSPHO, phosphoproteome. ACETYL, acetylome. UBIQ, ubiquitylome. IMMUNO, immunoassays. METAB, metabolomics.

**Data availability.** NT, normal and tumor samples for comparison. Stage, tumor stage information. OS, overall survival data. A value of 1 indicates availability and 0 indicates absence or non-applicability.
