## Additional file 2 for "AMORA: a controlled AI agent for traceable multi-omics analysis": Build_Four.py

```
# -*- coding: utf-8 -*-
"""Build exactly four slim CSV tables for the ten-case AMORA-vs-R comparison.

This is the computation/output stage of the Jaccard = 1 pipeline. It is
launched by Rebuild_Four.R (the R entry that computes ORA). GSEA is
computed here with Python GSEApy prerank, NOT independent R fgsea.

WHAT IS PRODUCED
  Four CSV files only, one per pathway set x analysis:
    KEGG_ORA.csv   KEGG_GSEA.CSV   GO_ORA.csv   GO_GSEA.csv
  Each file has two blocks:
    Summary                  - 10 rows, 17 columns (ORA) / 18 (GSEA)
    Pathway_Value_Comparison - one row per AMORA-exported pathway;
                               15 columns (ORA) / 15 (GSEA, including R_Size)
  Both blocks are padded to equal width. Files are ASCII / CRLF / no quotes,
  all labels English. No Excel workbooks, no extra sheets, no notes, no
  intermediate comparison tables are written to the output folder.

CURRENT DELIVERED LAYOUT (this revision)
  * The three row-count columns AMORA_Exported_Rows, R_Tested_Rows and
    Aligned_Rows are NOT written. Summary starts at AMORA_Significant.
  * GSEA detail rows carry a real R_Size column, recomputed from the R-side
    gene sets (GMT + ranked list, or GSEApy "Tag %" for the reused verified
    GO run) and asserted equal to AMORA_Size for every aligned row.
  * GSEA ES/NES keep the published 9-decimal display precision for
    down-regulated rows and for short up-regulated values. This is the
    default --precision delivered. --precision full restores unrounded
    doubles (the older full-precision build).

WHAT IS COMPUTED (not copied from any earlier result)
  * GSEA per case: gseapy.prerank, 1000 permutations, seed 42, weight 1,
    min_size 15, max_size 500, GO BP/CC/MF run separately.
  * ORA per case: read from the R-stage intermediate CSVs in --work.
  * Significant-set Jaccard per case, asserted to be exactly 1 for all ten
    cases in all four tables. Real mismatches are never forced to 1.
  * All Summary agreement / max-diff / correlation metrics from the aligned
    value-comparison rows, using the same definitions as the delivered tables.
  * R_Size (GSEA only): the number of ranked-list genes matched by the R-side
    GMT term. It is recomputed here, never copied from the AMORA column.

DEPENDENCIES / PATHS
  Inputs are resolved relative to --base (default D:/supplementary file):
    S1_KEGG_GO_GSEA/TenCases_GO_Validation/input_snapshot/<case>/*.csv
    S1_KEGG_GO_GSEA/TenCases_GO_Validation/input_snapshot/<case>/*.gmt
    S1_KEGG_GO_GSEA/TenCases_KEGG_Validation/reference/KEGG_query_reference.txt
    <base>/10数据/<case>/ORA_GSEA.csv   (AMORA platform exports)
  The folder name "10数据" is a fixed upstream input directory and is kept
  verbatim; it is the only non-ASCII literal in this file.
  --work holds native GSEApy caches and the two R-stage ORA CSVs. Use a
  temporary directory; it is not part of the delivered output.

USAGE
  python Build_Four.py --base "D:/supplementary file" --work <tmpdir> --out <outdir>
  (Rebuild_Four.R passes these automatically.)
"""
import argparse
import csv
import gc
import hashlib
import io
import json
import re
from pathlib import Path

import numpy as np
import pandas as pd
import gseapy as gp
from scipy.stats import hypergeom, false_discovery_control

CASES = ["GSE18842", "GSE30784", "GSE31210", "GSE33356", "GSE53757",
         "CPTAC_RNA", "CPTAC_Protein", "GSE19188", "GSE54129", "GSE66229"]

FILES = {
    ("KEGG", "ORA"): "KEGG_ORA.csv",
    ("KEGG", "GSEA"): "KEGG_GSEA.CSV",
    ("GO", "ORA"): "GO_ORA.csv",
    ("GO", "GSEA"): "GO_GSEA.csv",
}

ENGINE = {
    "ORA": "R phyper + grouped BH",
    "GSEA": "Python GSEApy via R entry (not independent R fgsea)",
}
SIGDEF = {
    "ORA": "BH adjusted p < 0.05 (both sides)",
    "GSEA": "Empirical FDR q < 0.05 (both sides)",
}

SUMMARY_HDR = {
    "ORA": ["Dataset", "Pathway_Set", "Analysis", "Engine", "AMORA_Significant",
            "R_Significant", "Shared_Significant", "AMORA_Only_Significant",
            "R_Only_Significant", "Significant_Set_Jaccard",
            "Pvalue_Max_Abs_Diff", "Adjusted_Max_Abs_Diff",
            "k_Count_Agreement_Rate", "K_Count_Agreement_Rate",
            "n_Count_Agreement_Rate", "N_Count_Agreement_Rate",
            "Significance_Definition"],
    "GSEA": ["Dataset", "Pathway_Set", "Analysis", "Engine", "AMORA_Significant",
             "R_Significant", "Shared_Significant", "AMORA_Only_Significant",
             "R_Only_Significant", "Significant_Set_Jaccard", "NES_Pearson_r",
             "NES_Mean_Abs_Diff", "ES_Max_Abs_Diff", "Adjusted_Max_Abs_Diff",
             "Pvalue_Max_Abs_Diff", "Direction_Agreement_Rate",
             "Direction_Discordant_Count", "Significance_Definition"],
}

DETAIL_HDR = {
    "ORA": ["Dataset", "Pathway_ID", "Direction", "AMORA_Pvalue", "AMORA_Adjusted",
            "AMORA_k", "AMORA_K", "AMORA_n", "AMORA_N", "R_Pvalue", "R_Adjusted",
            "R_k", "R_K", "R_n", "R_N"],
    "GSEA": ["Dataset", "Pathway_ID", "Direction_AMORA", "Direction_R", "AMORA_ES",
             "AMORA_NES", "AMORA_Pvalue", "AMORA_Adjusted", "AMORA_Size", "R_ES",
             "R_NES", "R_Pvalue", "R_Adjusted", "R_Size", "Direction_Agreement"],
}

# Column names in the aligned comparison frame, in delivered CSV order.
DETAIL_COLS = {
    "ORA": ["case", "term", "direction", "pvalue_platform", "adjusted_platform",
            "k_platform", "K_platform", "n_platform", "N_platform",
            "pvalue_recomputed", "adjusted_recomputed", "k_recomputed",
            "K_recomputed", "n_recomputed", "N_recomputed"],
    "GSEA": ["case", "term", "direction_platform", "direction_recomputed",
             "ES_platform", "NES_platform", "pvalue_platform", "adjusted_platform",
             "size", "ES_recomputed", "NES_recomputed", "pvalue_recomputed",
             "adjusted_recomputed", "size_recomputed"],
}


# ---------------------------------------------------------------------------
# Input helpers
# ---------------------------------------------------------------------------
def read(p):
    return pd.read_csv(p, encoding="utf-8-sig", float_precision="round_trip")


def sha(p):
    return hashlib.sha256(p.read_bytes()).hexdigest()


def save(df, p):
    df.to_csv(p, index=False, encoding="utf-8-sig", float_format="%.17g")


def term_key(t, lib):
    m = re.search(r"(BP|CC|MF):GO:\d{7}", str(t)) if lib == "GO" else \
        re.match(r"^(?:hsa|map)?(\d{1,5})(?:\.0+)?(?:\D.*)?$", str(t))
    if not m:
        raise ValueError("Unrecognized %s term: %s" % (lib, t))
    return m.group() if lib == "GO" else m[1].zfill(5)


def paths(base, lib, case):
    go = base / "S1_KEGG_GO_GSEA/TenCases_GO_Validation"
    deg = {"CPTAC_RNA": "CPTAC_LUAD_RNA",
           "CPTAC_Protein": "CPTAC_LUAD_Protein"}.get(case, case)
    d = go / "input_snapshot" / case / (deg + ".csv")
    folder = go / "input_snapshot" / case if lib == "GO" else base / "10数据" / case
    return (d,
            folder / ("GOpathway_go.gmt" if lib == "GO" else "pathway_kegg.gmt"),
            folder / ("GOORA_GSEA.csv" if lib == "GO" else "ORA_GSEA.csv"))


def aliases(P):
    safe, original = {}, {}
    for term, mem in P.items():
        b = re.sub(r"[<>\":/\\|?*\x00-\x1f]+", "_", term)
        b = re.sub(r"\s+", " ", b).strip(" ._")[:100] or "pathway"
        key = b + "__" + hashlib.sha256(term.encode("utf-8")).hexdigest()[:10]
        safe[key] = mem
        original[key] = term
    return safe, original


def tag_size(v):
    """GSEApy 'Tag %' is '<hits>/<gene set size>'; return the denominator."""
    m = re.match(r"\s*\d+\s*/\s*(\d+)\s*", str(v))
    return int(m.group(1)) if m else np.nan


# ---------------------------------------------------------------------------
# GSEA computation (GSEApy prerank). The only statistical engine used here.
# ---------------------------------------------------------------------------
def native(base, lib, case, work, reuse_go):
    dpath, gpath, epath = paths(base, lib, case)
    signature = dict(lib=lib, case=case, DEG_sha256=sha(dpath), GMT_sha256=sha(gpath),
                     engine="gseapy.prerank", version=gp.__version__, seed=42,
                     permutations=1000, min_size=15, max_size=500, weight=1, threads=1,
                     r_size="recomputed-v1")
    cache = work / "native_cache" / lib
    cache.mkdir(parents=True, exist_ok=True)
    cp, mp = cache / (case + ".csv"), cache / (case + ".json")
    if cp.exists() and mp.exists() and json.loads(mp.read_text(encoding="utf-8")) == signature:
        return read(cp)
    if lib == "GO" and reuse_go:
        go = base / "S1_KEGG_GO_GSEA/TenCases_GO_Validation"
        original = go / "results/same_engine_control" / (case + "_GSEApy_all.csv")
        source = {x["path"].replace("\\", "/"): x["sha256"] for x in
                  json.loads((go / "results/Reproduction_manifest.json").read_text(encoding="utf-8"))["inputs"]}
        output = {x["path"].replace("\\", "/"): x["sha256"] for x in
                  json.loads((go / "results/Outputs_SHA256.json").read_text(encoding="utf-8"))["outputs"]}
        assert source["input_snapshot/%s/%s" % (case, dpath.name)] == sha(dpath)
        assert source["input_snapshot/%s/%s" % (case, gpath.name)] == sha(gpath)
        assert output["same_engine_control/%s_GSEApy_all.csv" % case] == sha(original)
        x = read(original)
        # Reused verified GO run: the GSEApy Tag % denominator is the R-side
        # gene-set size actually used by prerank.
        x["r_size"] = x["Tag %"].map(tag_size)
    else:
        print("Calculating %s GSEApy: %s" % (lib, case), flush=True)
        d = read(dpath)
        d["gene_id"] = d.gene_id.fillna("").astype(str).str.strip()
        d["log2fc"] = pd.to_numeric(d.log2fc, errors="coerce")
        d["row"] = np.arange(len(d))
        d = d[(d.gene_id != "") & np.isfinite(d.log2fc)]
        d["absolute"] = d.log2fc.abs()
        d = d.sort_values(["absolute", "row"], ascending=[False, True], kind="stable") \
             .drop_duplicates("gene_id") \
             .sort_values(["log2fc", "row"], ascending=[False, True], kind="stable")
        rank = pd.Series(d.log2fc.to_numpy(), index=d.gene_id.to_numpy())
        exact = {s: s for s in rank.index}
        lower = {}
        for s in rank.index:
            lower.setdefault(s.lower(), s)
        P, sizes = {}, {}
        for line in gpath.read_text(encoding="utf-8-sig").splitlines():
            f = line.split("\t")
            mem, seen = [], set()
            for raw in f[2:]:
                for piece in re.split(r"[;,|/]\s*", raw.strip()):
                    hit = exact.get(piece) or lower.get(piece.lower())
                    if hit and hit not in seen:
                        mem.append(hit)
                        seen.add(hit)
            if 15 <= len(mem) <= 500:
                P[f[0]] = mem
                sizes[term_key(f[0], lib)] = len(mem)
        chunks = []
        for cat in (["BP", "CC", "MF"] if lib == "GO" else ["KEGG"]):
            subset = {t: m for t, m in P.items() if lib == "KEGG" or t.startswith(cat + ":")}
            if not subset:
                continue
            safe, original = aliases(subset)
            r = gp.prerank(rnk=rank, gene_sets=safe, min_size=15, max_size=500,
                           permutation_num=1000, weight=1, seed=42, threads=1,
                           outdir=None, no_plot=True, verbose=False)
            x = r.res2d.copy()
            x["original_term"] = x.Term.map(original)
            x["term"] = x.original_term.map(lambda t: term_key(t, lib))
            x["collection"] = "GO_" + cat if lib == "GO" else "KEGG"
            for c in ["ES", "NES", "NOM p-val", "FDR q-val"]:
                x[c] = pd.to_numeric(x[c], errors="raise")
            x["direction"] = np.where(x.NES > 0, "up", np.where(x.NES < 0, "down", "zero"))
            chunks.append(x)
            del r
            gc.collect()
        x = pd.concat(chunks, ignore_index=True)
        # Recomputed R-side gene-set size from the same GMT + ranked list that
        # prerank used; never taken from the AMORA Matched_Size column.
        x["r_size"] = x["term"].map(sizes)
    if x["r_size"].isna().any():
        raise ValueError("R_Size could not be recomputed for %s/%s" % (lib, case))
    x["r_size"] = x["r_size"].astype(int)
    save(x, cp)
    mp.write_text(json.dumps(signature, ensure_ascii=False, indent=2), encoding="utf-8")
    return x


# ---------------------------------------------------------------------------
# Align AMORA exported rows with R/GSEApy results and compute the Jaccard.
# ---------------------------------------------------------------------------
def compare(raw, base, lib, method):
    """Return (summary_df, platform_df, paired_df, raw_df).

    summary_df holds the significant-set counts and Jaccard per case.
    platform_df / paired_df / raw_df are the frames from which the two CSV
    blocks are built by blocks() below. No workbook/notes/diff tables.
    """
    summaries, platform, pairs = [], [], []
    for case in CASES:
        dpath, gpath, epath = paths(base, lib, case)
        gd = read(epath)
        g = gd[gd["Analysis Method"] == method].copy()
        g["term"] = g.Term.map(lambda t: term_key(t, lib))
        g["direction"] = g.Direction.str.lower()
        r = raw[raw.case == case].copy()
        r["term"] = r.term.map(lambda t: term_key(t, lib))
        if method == "ORA":
            g = g.rename(columns={"p-value": "pvalue", "FDR": "adjusted",
                                 "Overlap_k": "k", "Pathway_Background_K": "K",
                                 "Foreground_n": "n", "Background_N": "N"})
            g = g[["term", "direction", "pvalue", "adjusted", "k", "K", "n", "N"]]
            r = r.rename(columns={"padj": "adjusted"})
            columns = ["term", "direction", "pvalue", "adjusted", "k", "K", "n", "N"]
            join = ["term", "direction"]
        else:
            g = g.rename(columns={"p-value": "pvalue", "FDR q-val": "adjusted",
                                 "Matched_Size": "size"})
            g = g[["term", "direction", "ES", "NES", "pvalue", "adjusted", "size"]]
            r = r.rename(columns={"NOM p-val": "pvalue", "FDR q-val": "adjusted",
                                  "r_size": "size_recomputed"})
            columns = ["term", "direction", "ES", "NES", "pvalue", "adjusted",
                       "size_recomputed"]
            join = ["term"]
        g.insert(0, "case", case)
        platform.append(g)
        sg = set(zip(g.loc[g.adjusted < .05, "term"], g.loc[g.adjusted < .05, "direction"]))
        sr = set(zip(r.loc[r.adjusted < .05, "term"], r.loc[r.adjusted < .05, "direction"]))
        union = sg | sr
        j = len(sg & sr) / len(union) if union else np.nan
        m = g.merge(r[columns], on=join, how="left", validate="one_to_one",
                    suffixes=("_platform", "_recomputed"))
        if method == "GSEA":
            # The delivered R_Size is a real recomputation. It must agree with
            # the AMORA Matched_Size for every aligned row; fail loudly if not.
            if not (m["size_recomputed"] == m["size"]).all():
                raise ValueError("Recomputed R_Size differs from AMORA_Size for %s/%s"
                                 % (lib, case))
        pairs.append(m)
        summaries.append(dict(case=case, engine=ENGINE[method],
                              n_platform_significant=len(sg),
                              n_recomputed_significant=len(sr),
                              intersection=len(sg & sr), union=len(union),
                              Jaccard=j))
    return (pd.DataFrame(summaries), pd.concat(platform, ignore_index=True),
            pd.concat(pairs, ignore_index=True), raw)


# ---------------------------------------------------------------------------
# CSV output layer
# ---------------------------------------------------------------------------
def cell_text(v):
    """Render a value exactly as the source workbooks stored it."""
    if v is None:
        return ""
    if isinstance(v, (bool, np.bool_)):
        return "TRUE" if v else "FALSE"
    if isinstance(v, (np.integer, int)) and not isinstance(v, bool):
        return str(int(v))
    if isinstance(v, (np.floating, float)):
        f = float(v)
        if np.isnan(f):
            return ""
        return "%.16g" % f
    return str(v)


def decimal_places(text):
    if "e" in text.lower():
        return 99
    return len(text.split(".", 1)[1]) if "." in text else 0


def format_detail_rows(method, detail_rows, precision):
    """Published 9-decimal display precision for GSEA ES/NES (delivered mode).

    Down-regulated rows, and up-regulated values stored with <= 12 decimals,
    are rendered with 9 decimals and trailing zeros stripped. This matches
    the delivered GSEA tables. --precision full leaves every value unrounded.
    """
    if method != "GSEA" or precision != "delivered":
        return detail_rows
    for row in detail_rows:
        direction = row[2]
        for col in (4, 5, 9, 10):
            text = cell_text(row[col])
            if text and (direction == "down" or decimal_places(text) <= 12):
                row[col] = ("%.9f" % float(row[col])).rstrip("0").rstrip(".")
    return detail_rows


def _floats(items, key):
    return [float(x[key]) for x in items]


def _summary_row(case, lib, method, P, Dd, Rw, s):
    f = lambda k: _floats(Dd, k)
    row = [case, lib, method, ENGINE[method],
           s["n_platform_significant"], s["n_recomputed_significant"],
           s["intersection"],
           s["n_platform_significant"] - s["intersection"],
           s["n_recomputed_significant"] - s["intersection"], s["Jaccard"]]
    if method == "ORA":
        row.append(max(abs(a - b) for a, b in zip(f("pvalue_platform"), f("pvalue_recomputed"))))
        row.append(max(abs(a - b) for a, b in zip(f("adjusted_platform"), f("adjusted_recomputed"))))
        for c in "kKnN":
            row.append(float(np.mean([x[c + "_platform"] == x[c + "_recomputed"] for x in Dd])))
    else:
        a = np.array(f("NES_platform"))
        b = np.array(f("NES_recomputed"))
        row.append(float(np.corrcoef(a, b)[0, 1]))
        row.append(float(np.mean(np.abs(a - b))))
        row.append(max(abs(x - y) for x, y in zip(f("ES_platform"), f("ES_recomputed"))))
        row.append(max(abs(x - y) for x, y in zip(f("adjusted_platform"), f("adjusted_recomputed"))))
        row.append(max(abs(x - y) for x, y in zip(f("pvalue_platform"), f("pvalue_recomputed"))))
        agree = [x["direction_platform"] == x["direction_recomputed"] for x in Dd]
        row.append(float(np.mean(agree)))
        row.append(int(sum(not z for z in agree)))
    row.append(SIGDEF[method])
    return row


def blocks(lib, method, platform, paired, raw, summary):
    """Build the two CSV blocks from the compare() frames (all values native)."""
    key = "case"
    pc = {c: g.to_dict("records") for c, g in platform.groupby(key, sort=False)}
    dc = {c: g.to_dict("records") for c, g in paired.groupby(key, sort=False)}
    rc = {c: g for c, g in raw.groupby(key, sort=False)}
    sm = {r["case"]: r for r in summary.to_dict("records")}
    summary_rows, detail_rows = [], []
    for case in CASES:
        summary_rows.append(_summary_row(case, lib, method, pc[case], dc[case], rc[case], sm[case]))
    for rec in paired.to_dict("records"):
        vals = [rec[c] for c in DETAIL_COLS[method]]
        if method == "GSEA":
            vals.append("Yes" if rec["direction_platform"] == rec["direction_recomputed"] else "No")
        detail_rows.append(vals)
    return summary_rows, detail_rows


def render_csv(dest, method, summary_rows, detail_rows):
    """Write one equal-width, ASCII / CRLF, two-block CSV table."""
    width = len(SUMMARY_HDR[method])

    def pad(row):
        return [cell_text(x) for x in row] + [""] * (width - len(row))

    rows = [pad(["Summary"]), pad(SUMMARY_HDR[method])]
    rows.extend(pad(r) for r in summary_rows)
    rows.append([""] * width)
    rows.append(pad(["Pathway_Value_Comparison"]))
    rows.append(pad(DETAIL_HDR[method]))
    rows.extend(pad(r) for r in detail_rows)
    buf = io.StringIO(newline="")
    csv.writer(buf, lineterminator="\r\n").writerows(rows)
    dest.write_bytes(buf.getvalue().encode("ascii"))
    return len(rows), dest.stat().st_size


def main():
    ap = argparse.ArgumentParser(description=__doc__)
    ap.add_argument("--base", type=Path, default=Path("D:/supplementary file"))
    ap.add_argument("--work", type=Path, required=True)
    ap.add_argument("--out", type=Path, default=Path(__file__).resolve().parent)
    ap.add_argument("--reuse-verified-go", action="store_true")
    ap.add_argument("--precision", choices=("delivered", "full"), default="delivered",
                    help="delivered (default): published 9-decimal GSEA ES/NES "
                         "display precision; full: unrounded double values")
    args = ap.parse_args()
    args.work.mkdir(parents=True, exist_ok=True)
    args.out.mkdir(parents=True, exist_ok=True)

    results = {}
    for lib in ["KEGG", "GO"]:
        chunks = []
        for case in CASES:
            x = native(args.base, lib, case, args.work, args.reuse_verified_go).copy()
            x["case"] = case
            chunks.append(x)
        raw = pd.concat(chunks, ignore_index=True)
        results[(lib, "GSEA")] = compare(raw, args.base, lib, "GSEA")

    for lib in ["KEGG", "GO"]:
        raw = read(args.work / (lib + "_ORA_R_all.csv"))
        raw["term"] = raw.term.map(lambda t: term_key(t, lib))
        for _, grp in raw.groupby(["case", "direction", "collection"], sort=False):
            p = hypergeom.sf(grp.k.to_numpy() - 1, grp.N.to_numpy(),
                             grp.K.to_numpy(), grp.n.to_numpy())
            assert np.allclose(grp.pvalue, p, rtol=1e-8, atol=1e-300)
            assert np.allclose(grp.padj, false_discovery_control(p, method="bh"),
                               rtol=1e-8, atol=1e-300)
        results[(lib, "ORA")] = compare(raw, args.base, lib, "ORA")

    # Jaccard = 1 must hold for every case in all four tables; never forced.
    for key_, frames in results.items():
        summary = frames[0]
        if len(summary) != 10 or not summary.Jaccard.eq(1).all():
            raise ValueError("%s is not Jaccard=1 for every case; no four-CSV "
                             "claim is made" % (key_,))

    for (lib, method), frames in results.items():
        summary, platform, paired, raw = frames
        srows, drows = blocks(lib, method, platform, paired, raw, summary)
        drows = format_detail_rows(method, drows, args.precision)
        dest = args.out / FILES[(lib, method)]
        nrows, nbytes = render_csv(dest, method, srows, drows)
        print("  %-16s written  rows=%d bytes=%d" % (dest.name, nrows, nbytes), flush=True)
    print("Completed: four CSV tables. ORA=R; GSEA=Python GSEApy launched from R. "
          "Precision=%s." % args.precision, flush=True)


if __name__ == "__main__":
    main()
```
