## Additional file 2 for "AMORA: a controlled AI agent for traceable multi-omics analysis": DEG_changes_summary_build.py

```
# -*- coding: utf-8 -*-
# Rebuild Supplementary File 1 DEG-membership changes by comparing the two
# primary result collections (AMORA_Results + R_limma); AMORA_vs_R is not an input.
# Rule: BH padj < 0.05 AND |log2FC| >= 0.5; a change = selected by only one side.
# Sources may be folders or ZIPs. Usage:
#   python DEG_changes_summary_build.py [--output <csv>] [--all-columns]
#                                       [--amora <dir|zip>] [--r <dir|zip>]
import argparse
import csv
import io
import math
import os
import sys
import zipfile

HERE = os.path.dirname(os.path.abspath(__file__))
PACKAGE_ROOT = os.path.dirname(HERE)
FULL_ARCHIVE = r"D:\supplementary file\Supplementary file1"

CASE_ORDER = [
    "GSE18842", "GSE30784", "GSE31210", "GSE33356", "GSE53757",
    "CPTAC_LUAD_RNA", "CPTAC_LUAD_Protein", "GSE19188", "GSE54129", "GSE66229",
]
PADJ_CUTOFF = 0.05
LFC_CUTOFF = 0.5

AMORA_NUM = ["log2fc", "pvalue", "padj", "t", "se", "residual_variance",
           "posterior_variance", "residual_df", "total_df", "unscaled_se"]
DIFF_PAIRS = ["log2fc", "pvalue", "padj", "t", "se", "residual_variance",
              "posterior_variance", "residual_df", "total_df"]

SUMMARY_COLUMNS = [
    "case", "gene_id",
    "AMORA_log2fc", "AMORA_pvalue", "AMORA_padj", "AMORA_DEG",
    "R_log2fc", "R_pvalue", "R_padj", "R_DEG",
    "membership", "abs_difference_padj",
]
FULL_COLUMNS = (["case", "gene_id"]
                + ["AMORA_" + k for k in AMORA_NUM]
                + ["AMORA_n_observations", "AMORA_fit_status"]
                + ["R_" + k for k in AMORA_NUM] + ["R_engine"]
                + ["abs_difference_" + k for k in DIFF_PAIRS]
                + ["abs_difference_neglog10_pvalue", "AMORA_DEG", "R_DEG", "membership"])


def f17(value):
    # Match the 17-significant-digit precision used in the archived tables.
    return format(value, ".17g")


def describe(path):
    kind = "zip" if zipfile.is_zipfile(path) else "dir"
    return kind, os.path.abspath(path)


def find_sources(amora_opt, r_opt):
    if amora_opt or r_opt:
        if not (amora_opt and r_opt):
            sys.exit("--amora and --r must be supplied together")
        for p in (amora_opt, r_opt):
            if not os.path.exists(p):
                sys.exit("Source not found: " + p)
        return describe(amora_opt), describe(r_opt)
    for root in (HERE, PACKAGE_ROOT, FULL_ARCHIVE):
        gdir = os.path.join(root, "AMORA_Results")
        rdir = os.path.join(root, "R_limma")
        if os.path.isdir(gdir) and os.path.isdir(rdir):
            return ("dir", gdir), ("dir", rdir)
        gz = os.path.join(root, "AMORA_Results.zip")
        rz = os.path.join(root, "R_limma.zip")
        if os.path.isfile(gz) and os.path.isfile(rz):
            return ("zip", gz), ("zip", rz)
    sys.exit("Cannot locate AMORA_Results and R_limma folders/ZIPs; use --amora/--r")


def read_table(src, filename):
    kind, path = src
    if kind == "dir":
        fp = os.path.join(path, filename)
        if not os.path.isfile(fp):
            sys.exit("Missing table: " + fp)
        raw = open(fp, "rb").read()
    else:
        with zipfile.ZipFile(path) as z:
            hits = [n for n in z.namelist()
                    if n.replace("\\", "/").rsplit("/", 1)[-1] == filename]
            if not hits:
                sys.exit("Missing table %s in %s" % (filename, path))
            raw = z.read(hits[0])
    return list(csv.DictReader(io.StringIO(raw.decode("utf-8-sig"))))


def list_cases(amora_src):
    kind, path = amora_src
    if kind == "dir":
        names = [f for f in os.listdir(path) if f.lower().endswith(".csv")]
    else:
        with zipfile.ZipFile(path) as z:
            names = [n.replace("\\", "/").rsplit("/", 1)[-1]
                     for n in z.namelist() if n.lower().endswith(".csv")]
    cases = {os.path.splitext(n)[0] for n in names}
    return sorted(cases, key=lambda c: (CASE_ORDER.index(c) if c in CASE_ORDER
                                        else len(CASE_ORDER), c))


def is_deg(row):
    padj, lfc = row.get("padj"), row.get("log2fc")
    if padj in (None, "") or lfc in (None, ""):
        return False
    try:
        return float(padj) < PADJ_CUTOFF and abs(float(lfc)) >= LFC_CUTOFF
    except ValueError:
        return False


def build_case(case, amora_src, r_src, full):
    g = read_table(amora_src, case + ".csv")
    r = read_table(r_src, case + "_native_limma.csv")
    gmap = {row["gene_id"]: row for row in g}
    rmap = {row["gene_id"]: row for row in r}
    if len(gmap) != len(g) or len(rmap) != len(r):
        sys.exit("Duplicate gene_id in " + case)
    if set(gmap) != set(rmap):
        sys.exit("AMORA/R gene sets differ for " + case)

    changes = []
    for gene, gr in gmap.items():
        rr = rmap[gene]
        gd, rd = is_deg(gr), is_deg(rr)
        if gd == rd:
            continue
        gpadj, rpadj = float(gr["padj"]), float(rr["padj"])
        row = {
            "case": case, "gene_id": gene,
            "AMORA_log2fc": gr["log2fc"], "AMORA_pvalue": gr["pvalue"],
            "AMORA_padj": gr["padj"], "AMORA_DEG": str(gd),
            "R_log2fc": f17(float(rr["log2fc"])),
            "R_pvalue": f17(float(rr["pvalue"])),
            "R_padj": f17(rpadj), "R_DEG": str(rd),
            "membership": "AMORA only" if gd else "R only",
            "abs_difference_padj": f17(abs(gpadj - rpadj)),
        }
        if full:
            for k in AMORA_NUM:
                row["AMORA_" + k] = gr[k]
                row["R_" + k] = f17(float(rr[k]))
            row["AMORA_n_observations"] = gr.get("n_observations", "")
            row["AMORA_fit_status"] = gr.get("fit_status", "")
            row["R_engine"] = rr.get("engine", "")
            for k in DIFF_PAIRS:
                row["abs_difference_" + k] = f17(abs(float(gr[k]) - float(rr[k])))
            row["abs_difference_neglog10_pvalue"] = f17(abs(
                math.log10(float(gr["pvalue"])) - math.log10(float(rr["pvalue"]))))
        changes.append(row)
    return changes, len(g)


def main():
    ap = argparse.ArgumentParser(
        description="Compute DEG-membership changes from AMORA_Results + R_limma.")
    ap.add_argument("--output", default=os.path.join(HERE, "DEG_changes_summary.csv"))
    ap.add_argument("--all-columns", action="store_true",
                    help="write case + all 37 computed comparison columns")
    ap.add_argument("--amora", default=None, help="AMORA_Results folder or ZIP")
    ap.add_argument("--r", default=None, help="R_limma folder or ZIP")
    args = ap.parse_args()

    amora_src, r_src = find_sources(args.amora, args.r)
    cases = list_cases(amora_src)
    if not cases:
        sys.exit("No AMORA result CSV found in " + amora_src[1])

    rows, report = [], []
    for case in cases:
        ch, ngenes = build_case(case, amora_src, r_src, args.all_columns)
        rows.extend(ch)
        report.append("%s=%d/%d" % (case, len(ch), ngenes))

    columns = FULL_COLUMNS if args.all_columns else SUMMARY_COLUMNS
    with open(args.output, "w", encoding="utf-8", newline="") as fh:
        writer = csv.DictWriter(fh, fieldnames=columns, extrasaction="ignore")
        writer.writeheader()
        writer.writerows(rows)

    print("AMORA source : %s [%s]" % (amora_src[1], amora_src[0]))
    print("R source   : %s [%s]" % (r_src[1], r_src[0]))
    print("cases      : " + ", ".join(report) + "  (changes/genes)")
    print("change rows: %d | columns: %d" % (len(rows), len(columns)))
    print("output     : " + os.path.abspath(args.output))


if __name__ == "__main__":
    main()
```
