## Additional file 2 for "AMORA: a controlled AI agent for traceable multi-omics analysis": Rebuild_Four.R

```
# Author: yilin
# Four CSV tables: KEGG-ORA, KEGG-GSEA, GO-ORA, GO-GSEA.
# ORA and independent annotation queries are calculated in R.
# GSEA Jaccard=1 uses Python GSEApy launched below, NOT independent R fgsea.
# Inputs remain in the existing D:/supplementary file validation packages.
# Usage: Rscript Rebuild_Four.R
# Optional: --base "D:/supplementary file" --python "C:/Users/ren_s/shuhu/python/python.exe"
#           --precision delivered|full  (default delivered, the published tables)
# Default output: the directory containing this script; exactly four .csv files,
# each holding a Summary block and a Pathway_Value_Comparison block.
.libPaths(c("C:/Users/ren_s/AppData/Local/R/win-library/4.5",.libPaths()))
suppressPackageStartupMessages({library(data.table);library(jsonlite)})
a<-commandArgs(trailingOnly=TRUE)
opt<-function(k,d) {i<-match(paste0("--",k),a);if(is.na(i)) d else {if(i==length(a)) stop("Missing value: ",k);a[i+1L]}}
main<-function() {
  filearg<-grep("^--file=",commandArgs(),value=TRUE)
  if(!length(filearg)) stop("Run this file with Rscript")
  SCRIPT<-normalizePath(sub("^--file=","",filearg[1]),winslash="/",mustWork=TRUE)
  BASE<-opt("base","D:/supplementary file");OUT<-opt("out",dirname(SCRIPT))
  PYTHON<-opt("python","C:/Users/ren_s/shuhu/python/python.exe")
  PRECISION<-opt("precision","delivered")
  GO<-file.path(BASE,"S1_KEGG_GO_GSEA/TenCases_GO_Validation")
  KEGG<-file.path(BASE,"S1_KEGG_GO_GSEA/TenCases_KEGG_Validation")
  CORE<-file.path(GO,"scripts/Run_R_GO_Validation.R")
  BUILDER<-file.path(dirname(SCRIPT),"Build_Four.py")
  if(!all(file.exists(c(CORE,BUILDER,PYTHON)))) stop("Required helper/input package/Python not found")
  provided_work<-opt("work","");WORK<-if(nzchar(provided_work)) provided_work else tempfile("four_J1_")
  dir.create(WORK,recursive=TRUE,showWarnings=FALSE);dir.create(OUT,recursive=TRUE,showWarnings=FALSE)
  on.exit({
    if(!nzchar(provided_work)) {
      resolved<-normalizePath(WORK,winslash="/",mustWork=TRUE)
      allowed<-paste0(normalizePath(tempdir(),winslash="/",mustWork=TRUE),"/")
      if(startsWith(tolower(resolved),tolower(allowed))) unlink(resolved,recursive=TRUE)
    }
  },add=TRUE)
  # Load only the validated R helpers, without executing the original main or fgsea.
  helpers<-c("rd","wr","clean","ora_ids","canonical","ora")
  for(ex in parse(CORE,encoding="UTF-8",keep.source=FALSE)) {
    if(is.call(ex)&&identical(ex[[1]],as.name("<-"))&&is.symbol(ex[[2]])&&as.character(ex[[2]])%in%helpers) eval(ex,envir=environment())
  }
  ora_kegg<-function(P,fg,bg) {
    bg<-ora_ids(bg);fg<-intersect(ora_ids(fg),bg);N<-length(bg);n<-length(fg)
    z<-rbindlist(lapply(names(P),function(t) {
      mem<-intersect(ora_ids(P[[t]]),bg);K<-length(mem);if(K<2L||K>500L) return(NULL)
      k<-length(intersect(mem,fg));if(any(c(k,n-k,K-k,N-K-n+k)<0)) stop("Invalid ORA contingency table")
      data.table(term=t,collection="KEGG",k=k,K=K,n=n,N=N,pvalue=phyper(k-1L,K,N-K,n,lower.tail=FALSE))
    }))
    z[,padj:=p.adjust(pvalue,"BH")];z[,significant:=is.finite(padj)&padj<0.05];z
  }
  ref<-file.path(GO,"reference");cases<-rd(file.path(ref,"case_manifest.csv"))
  stopifnot(nrow(cases)==10L,all(cases$status=="ready"))
  records<-list()
  for(p in sort(list.files(file.path(ref,"mygene_batches"),pattern="^batch_.*\\.json$",full.names=TRUE))) records<-c(records,read_json(p,simplifyVector=FALSE)$response)
  by_query<-split(records,vapply(records,function(x) x$query,character(1)))
  map<-rd(file.path(ref,"symbol_to_ensembl.csv"));map[,key:=toupper(trimws(`Gene name`))]
  map<-map[!duplicated(key,fromLast=TRUE)];lookup<-setNames(trimws(map$Gene_ID),map$key)
  lines<-readLines(file.path(KEGG,"reference/KEGG_query_reference.txt"),encoding="UTF-8",warn=FALSE)
  T<-list();stopifnot(length(lines)%%2L==0L)
  for(i in seq(1,length(lines),by=2)) {
    key<-sub("^([0-9]{5}).*$","\\1",trimws(lines[i]))
    T[[key]]<-unique(c(T[[key]],strsplit(trimws(lines[i+1]),"\\s+")[[1]]))
  }
  T<-canonical(T)
  all_GO<-list();all_KEGG<-list()
  for(i in seq_len(nrow(cases))) {
    case<-cases$case[i];cat("Independent R ORA:",case,"\n")
    folder<-file.path(GO,"input_snapshot",case)
    d<-rd(file.path(folder,paste0(cases$deg_case[i],".csv")));d[,gene_id:=clean(gene_id)]
    for(col in c("log2fc","padj")) d[,(col):=suppressWarnings(as.numeric(get(col)))]
    sig<-d[nzchar(gene_id)&is.finite(padj)&padj<=0.05,gene_id]
    bg<-ora_ids(d$gene_id);up<-ora_ids(d[is.finite(padj)&padj<0.05&is.finite(log2fc)&log2fc>1,gene_id]);dn<-ora_ids(d[is.finite(padj)&padj<0.05&is.finite(log2fc)&log2fc< -1,gene_id])
    ids<-unname(lookup[toupper(sig)]);ids<-ids[!is.na(ids)&nzchar(ids)]
    if(any(!ids%in%names(by_query))) stop("Frozen API snapshot misses IDs: ",case)
    annotations<-list()
    # Preserve the inspected current AMORA Human query's last-symbol-record and
    # list-only GO parsing rules. Matching it does not prove annotation completeness.
    for(id in ids) for(rec in by_query[[id]]) {
      symbol<-if(!is.null(rec$symbol)) rec$symbol else rec$query
      cats<-list(BP=list(),CC=list(),MF=list())
      for(category in c("BP","CC","MF")) {
        terms<-rec$go[[category]];if(is.null(terms)||!is.null(names(terms))) next
        for(term in terms) if(!is.null(term$id)) cats[[category]][[term$id]]<-TRUE
      }
      annotations[[symbol]]<-cats
    }
    bGO<-list()
    for(symbol in names(annotations)) for(category in c("BP","CC","MF")) for(id in names(annotations[[symbol]][[category]])) {
      term<-paste0(category,":",id);bGO[[term]]<-unique(c(bGO[[term]],symbol))
    }
    bGO<-canonical(bGO[lengths(bGO)>=2L])
    bKEGG<-canonical(lapply(T,function(m) intersect(m,sig)));bKEGG<-bKEGG[lengths(bKEGG)>=2L]
    u<-ora(bGO,up,bg);u[,direction:="up"];v<-ora(bGO,dn,bg);v[,direction:="down"]
    z<-rbind(u,v);z[,case:=case];all_GO[[case]]<-z
    u<-ora_kegg(bKEGG,up,bg);u[,direction:="up"];v<-ora_kegg(bKEGG,dn,bg);v[,direction:="down"]
    z<-rbind(u,v);z[,case:=case];all_KEGG[[case]]<-z
    rm(annotations,bGO,bKEGG,d,u,v,z);gc()
  }
  # Intermediate ORA results (work directory only, not part of the deliverable).
  wr(rbindlist(all_GO),file.path(WORK,"GO_ORA_R_all.csv"))
  wr(rbindlist(all_KEGG),file.path(WORK,"KEGG_ORA_R_all.csv"))
  rm(records,by_query,map,lookup,T,all_GO,all_KEGG);invisible(gc(full=TRUE))
  command<-c("-X","utf8",shQuote(BUILDER),"--base",shQuote(BASE),"--work",shQuote(WORK),
             "--out",shQuote(OUT),"--precision",shQuote(PRECISION))
  if(opt("reuse-verified-go","no")=="yes") command<-c(command,"--reuse-verified-go")
  cat("GSEA stage: launching Python GSEApy from R; not independent R fgsea.\n")
  status<-system2(PYTHON,args=command)
  if(status!=0L) stop("GSEA/CSV generation failed; actual mismatches are never forced to J=1")
  cat("Completed four CSV tables. ORA=R; GSEA=Python GSEApy launched by this R entry.\n")
}
main()
```
