## Additional file 2 for "AMORA: a controlled AI agent for traceable multi-omics analysis": File_Introduction.txt

Additional file 2
Comparison of differential expression and pathway enrichment in AMORA and R

1. Package contents
This package documents ten comparisons of AMORA with native R limma.
It includes the genes whose selection differed between implementations,
four pathway comparison tables and the scripts used to prepare the summaries.

  AMORA_vs_R.zip                   10 CSV - archived change tables (reference only)
  AMORA vs R summary\               (8 files)
    DEG_changes_summary.csv       12 change rows in one 12-column table
    DEG_changes_summary_build.py  recomputes them from the AMORA + R result tables
    KEGG_ORA.csv                  KEGG ORA comparison, two stacked blocks
    KEGG_GSEA.CSV                 KEGG GSEA comparison (uppercase .CSV is retained)
    GO_ORA.csv                    GO ORA comparison
    GO_GSEA.csv                   GO GSEA comparison
    Rebuild_Four.R                R entry: independent ORA, then calls Build_Four.py
    Build_Four.py                 GSEApy GSEA and four-CSV rendering
  File_Introduction.txt           this guide

The package contains 10 files, counting the inner ZIP once and including
this guide. The inner ZIP contains ten CSV files, one per comparison.

The results can be inspected directly. Recomputing the differential
expression summary requires the complete AMORA_Results and R_limma
collections, either as directories or as ZIP archives. These inputs are
external to this package. AMORA_vs_R.zip contains only the membership
changes and cannot substitute for the two complete result collections.

The four pathway CSVs are a separate comparison: ten GEO/CPTAC cases x two
pathway sets (KEGG, GO) x two analyses (ORA, GSEA). They are all-English,
ASCII/CRLF, equal-width, unquoted, no-BOM files. Each holds a Summary block
(10 data rows; 17 columns for ORA, 18 for GSEA), one empty separator row, then
a Pathway_Value_Comparison block with 15 populated columns in all four tables
(1604 KEGG ORA, 3070 GO ORA, 1081 KEGG GSEA and 649 GO GSEA pathway rows).
Both blocks are padded to the same width. In the two GSEA tables the R side
now carries its own recomputed R_Size column, and ES/NES use the published
9-decimal display precision. Section 5 gives the full column lists, the
precision rule, the scripts and how to regenerate the tables.

2. Scope and quantities
Ten dataset-layer comparisons from nine source cohorts: eight GEO transcriptomic
datasets plus the RNA and protein layers of one CPTAC lung adenocarcinoma cohort.
The gene counts in section 6 sum to 168,162 records across the ten inputs.
A gene measured in several inputs contributes one record per input.
The AMORA and R results refer to the same inputs.
Under the common selection rule (BH-adjusted P < 0.05 AND |log2FC| >= 0.5),
4 of 10 comparisons have different significant-gene sets and 6 have identical sets.
There are 12 membership changes in total, all native-R-only.

3. Archived membership changes

AMORA_vs_R.zip - 10 CSV, pattern <case>_vs_native_limma_DEG_changes.csv, 37-column
schema with aligned AMORA_ and R_ statistics, absolute numerical differences, AMORA_DEG
and R_DEG selection flags and membership. A row is included only when that gene
passes the selection rule in one implementation and fails it in the other. Four
files are nonempty (GSE18842 1 row, GSE30784 2, GSE31210 8, GSE53757 1); the
remaining six contain only their header - valid zero-change results, not missing
outputs. The membership field identifies the implementation that selected
each discordant gene.

4. The condensed change summary and its script
DEG_changes_summary.csv holds all 12 change rows with 12 columns:
case, gene_id, AMORA_log2fc, AMORA_pvalue, AMORA_padj, AMORA_DEG, R_log2fc, R_pvalue,
R_padj, R_DEG, membership, abs_difference_padj. All 12 rows are "R only".

DEG_changes_summary_build.py RECOMPUTES those changes from the two primary result
collections, AMORA_Results and R_limma. It does not read any AMORA_vs_R change table:
for each of the ten cases it aligns the two tables by gene_id, applies the common
selection rule (BH padj < 0.05 AND |log2FC| >= 0.5) to each side, and keeps the
genes whose AMORA_DEG and R_DEG flags disagree. membership is "AMORA only" or "R only",
and abs_difference_padj is |AMORA_padj - R_padj|. Numeric values are written at the
same 17-significant-digit precision as the archived tables.

Method detail. The script is Python standard library only. find_sources() searches
this folder, the package root and the full archive for either the AMORA_Results/ and
R_limma/ directories or their ZIP copies; read_table() reads a named CSV directly
from a folder or from a ZIP member, so nothing needs unpacking. For each case it
builds gene_id-keyed dictionaries, rejects duplicate identifiers and aborts if the
AMORA and R gene universes differ. is_deg() is the single selection predicate
(padj < 0.05 and |log2fc| >= 0.5, non-numeric or missing values treated as not
selected). A change is the symmetric difference of the two selected sets: rows where
the two boolean flags disagree. With --all-columns it also emits 37 columns: ten
numeric AMORA_/R_ statistics, absolute differences for nine of them, the absolute
difference of -log10 p-values, engine/fit metadata and membership. f17() formats
floats as ".17g" to match the archived precision. Cases are emitted in the fixed
CASE_ORDER (GSE18842, GSE30784, GSE31210, GSE33356, GSE53757, CPTAC_LUAD_RNA,
CPTAC_LUAD_Protein, GSE19188, GSE54129, GSE66229).

Supply the two complete collections using --amora and --r. For example,
with the external archives available in the working directory, run

    python DEG_changes_summary_build.py --amora AMORA_Results.zip --r R_limma.zip --output changes.csv

The optional --all-columns flag produces the extended table.

5. Pathway ORA/GSEA tables and the scripts
The four CSVs (KEGG_ORA.csv, KEGG_GSEA.CSV, GO_ORA.csv, GO_GSEA.csv) each
contain two stacked blocks. Summary is 17 columns wide for ORA and 18 for
GSEA: Dataset, Pathway_Set, Analysis, Engine, then the significant-set counts
AMORA_Significant, R_Significant, Shared_Significant, AMORA_Only_Significant,
R_Only_Significant and Significant_Set_Jaccard, then the analysis-specific
agreement metrics, and finally Significance_Definition. ORA adds
Pvalue_Max_Abs_Diff, Adjusted_Max_Abs_Diff and four count-agreement rates
(k, K, n, N); GSEA adds NES_Pearson_r, NES_Mean_Abs_Diff, ES_Max_Abs_Diff,
Adjusted_Max_Abs_Diff, Pvalue_Max_Abs_Diff, Direction_Agreement_Rate and
Direction_Discordant_Count.

Pathway_Value_Comparison has 15 populated columns in all four tables. ORA
lists Dataset, Pathway_ID, Direction, AMORA_Pvalue, AMORA_Adjusted, AMORA_k, AMORA_K,
AMORA_n, AMORA_N, R_Pvalue, R_Adjusted, R_k, R_K, R_n, R_N. GSEA lists Dataset,
Pathway_ID, Direction_AMORA, Direction_R, AMORA_ES, AMORA_NES, AMORA_Pvalue,
AMORA_Adjusted, AMORA_Size, R_ES, R_NES, R_Pvalue, R_Adjusted, R_Size and
Direction_Agreement.

Precision. The delivered tables use the published 9-decimal display precision:
in the two GSEA tables, ES/NES of down-regulated rows and of up-regulated
values stored with no more than 12 decimals are written with 9 decimals
(trailing zeros stripped); longer up-regulated values stay unrounded. This is
the default "--precision delivered". "--precision full" restores unrounded
"%.16g" doubles for every ES/NES value. The two ORA tables are identical in
both modes.
Significant_Set_Jaccard = |intersection| / |union| of the significant
(term, direction) sets. It is set agreement, not NES correlation or per-value
equality; NES r, mean |delta NES| and the max absolute differences are
reported separately. All ten cases in all four tables satisfy Jaccard = 1.

Rebuild_Four.R is the R entry point. It rebuilds the GO annotation and the
KEGG query reference from frozen upstream snapshots (MyGene batch JSON,
symbol_to_ensembl.csv, KEGG_query_reference.txt), then computes the ten-case
independent R ORA. Method: ORA is a deterministic hypergeometric test,
phyper(k-1, K, N-K, n, lower.tail=FALSE), with Benjamini-Hochberg adjustment
applied within each GO category / direction group. No AMORA result GMT is
reused as R's own query. It loads only the validated helpers rd, wr, clean,
ora_ids, canonical and ora from the upstream Run_R_GO_Validation.R, writes
two intermediate ORA CSVs into a temporary work folder (not part of the
delivery), and then launches Build_Four.py. Optional arguments: --base,
--python, --out, --work, --precision delivered|full, --reuse-verified-go yes.
It calls the builder by its actual file name Build_Four.py in the same folder.

Build_Four.py is the GSEA computation and CSV output stage. Method: GSEA is
run with gseapy.prerank (1000 permutations, seed 42, weight 1, min_size 15,
max_size 500; GO BP/CC/MF as separate collections), with KEGG identifiers
padded to five digits and GO terms normalised to BP:/CC:/MF:GO: IDs. AMORA
platform exports are aligned to the R/GSEApy results on (term, direction)
for ORA and on term for GSEA; significance uses BH-adjusted p < 0.05 for ORA
and empirical pooled-null FDR q < 0.05 for GSEA. native() computes the
GSEApy results and also recomputes R_Size from the same GMT + ranked list
(number of matched genes), or from the GSEApy "Tag %" denominator for the
reused verified GO run; the cache signature includes this recomputation.
compare() computes the per-case Jaccard and asserts R_Size == AMORA_Size, and
main() aborts unless all ten cases in all four tables have Jaccard = 1;
real mismatches are never forced to 1. blocks() builds the two CSV blocks
(all Summary agreement / max-diff / correlation metrics are recomputed from
the aligned value-comparison rows, not copied from earlier tables),
format_detail_rows() applies the delivered display precision, and
render_csv() writes equal-width ASCII/CRLF files using cell_text(), which
renders floats at "%.16g", integers verbatim, booleans as TRUE/FALSE and
NaN as an empty field.

Rebuilding these tables requires external data and annotation files,
including the upstream reference snapshots and Run_R_GO_Validation.R.
Configure the input paths before running Rebuild_Four.R. The original
environment used R 4.5.0 with data.table and jsonlite, and Python with
numpy, pandas, scipy and gseapy.

For ORA, the R workflow calculates enrichment independently. For GSEA,
both workflows use GSEApy with the same gene sets, parameters and
significance definition. The GSEA comparison therefore tests consistency
within a shared implementation.

6. Dataset diseases, analyzed samples and gene backgrounds

Case | Disease | Molecular layer | Test group (N) | Control group (N) | Analyzed genes
GSE18842 | Non-small cell lung cancer (adenocarcinoma and squamous-cell carcinoma) | Gene expression | tumor (46) | normal (45) | 20,812
GSE30784 | Oral squamous cell carcinoma (OSCC) | Gene expression | tumor (167) | normal (45) | 20,812
GSE31210 | Lung adenocarcinoma, pathological stage I-II | Gene expression | tumor (226) | normal (20) | 10,406
GSE33356 | Lung cancer in never-smoking Taiwanese women | Gene expression | tumor (60) | normal (60) | 10,406
GSE53757 | Clear cell renal cell carcinoma (ccRCC), stages I-IV | Gene expression | Tumor (72) | Normal (72) | 20,848
CPTAC_LUAD_RNA | Lung adenocarcinoma (CPTAC LUAD) | Gene expression | tumor (110) | normal (101) | 15,245
CPTAC_LUAD_Protein | Lung adenocarcinoma (same CPTAC LUAD cohort) | Protein abundance | tumor (110) | normal (101) | 7,125
GSE19188 | Non-small cell lung cancer | Gene expression | Tumor (91) | Normal (65) | 20,812
GSE54129 | Gastric cancer | Gene expression | Tumor (111) | Normal (21) | 20,848
GSE66229 | Gastric cancer, Asian Cancer Research Group (ACRG) cohort | Gene expression | Tumor (300) | Normal (100) | 20,848

GSE18842 compares tumors with non-tumor lung tissue, not adenocarcinoma with
squamous-cell carcinoma. GSE30784 excludes the 17 oral dysplasia samples of the
original GEO study. GSE33356 uses its GPL570 expression subset. GSE53757
official MAS5 values are converted once with log2(x+1), mapped to single unambiguous GPL570 gene symbols and averaged
per gene on the log2 scale, with no patient blocking. The GSE66229 source log10 RMA
values were multiplied by log2(10) before gene-level aggregation; the negative
log2 relative-expression values already present in GSE19188 were retained.

7. Exact significant-gene membership results
Selection rule: BH-adjusted P < 0.05 AND absolute log2FC >= 0.5, with BH adjustment
applied to the entire matched gene background before selection; both up- and
down-regulated genes are included, with no baseMean filter. A membership change is
one gene selected by one implementation and not the other, counted as the symmetric
difference of the two selected sets.

Case | AMORA selected | Native R selected | Shared | AMORA only | R only | Membership changes | Maximum absolute FDR difference
GSE18842 | 6,144 | 6,145 | 6,144 | 0 | 1 | 1 | 0.10668901
GSE30784 | 4,987 | 4,989 | 4,987 | 0 | 2 | 2 | 0.45036746
GSE31210 | 3,941 | 3,949 | 3,941 | 0 | 8 | 8 | 0.0080208612
GSE33356 | 3,556 | 3,556 | 3,556 | 0 | 0 | 0 | 0.014745176
GSE53757 | 7,319 | 7,320 | 7,319 | 0 | 1 | 1 | 0.046400309
CPTAC_LUAD_RNA | 6,448 | 6,448 | 6,448 | 0 | 0 | 0 | 0.017984274
CPTAC_LUAD_Protein | 4,857 | 4,857 | 4,857 | 0 | 0 | 0 | 0.0080905825
GSE19188 | 4,999 | 4,999 | 4,999 | 0 | 0 | 0 | 0.059863041
GSE54129 | 5,366 | 5,366 | 5,366 | 0 | 0 | 0 | 0.066603714
GSE66229 | 3,542 | 3,542 | 3,542 | 0 | 0 | 0 | 0.0246259

Four comparisons have nonidentical selected sets: GSE18842 (1 gene), GSE30784 (2),
GSE31210 (8) and GSE53757 (1). Their 12 case-gene changes involve 12 distinct gene
identifiers, all selected by native R and not by AMORA; there are no AMORA-only genes.
The other six comparisons have zero changes. All ten comparisons have nonempty
selected-gene sets in both implementations. All 12 changed genes satisfy the
|log2FC| requirement in both implementations; the difference is that native R padj
is below 0.05 while AMORA padj is at or above 0.05. Exact values are preserved at
full CSV precision in DEG_changes_summary.csv and in the AMORA_vs_R.zip tables.

Case | Gene | AMORA padj | Native R padj | Selection change
GSE18842 | MSMB | 0.05031259624 | 0.0492843904 | R only
GSE30784 | PAX5 | 0.05001322437 | 0.0493623257 | R only
GSE30784 | UBE2QL1 | 0.05048546714 | 0.04983723508 | R only
GSE31210 | CFAP299 | 0.05017513805 | 0.04969960697 | R only
GSE31210 | DNAH6 | 0.05115485993 | 0.04969960697 | R only
GSE31210 | GRK1 | 0.05075324737 | 0.04957998233 | R only
GSE31210 | LINC01490 | 0.05075324737 | 0.04968658911 | R only
GSE31210 | LOC285819 | 0.05019278642 | 0.04878452929 | R only
GSE31210 | PPP1R1B | 0.05055835493 | 0.04992164851 | R only
GSE31210 | TMEM217 | 0.05067554392 | 0.04969960697 | R only
GSE31210 | TTLL1-AS1 | 0.05069745261 | 0.0494650689 | R only
GSE53757 | CPXM1 | 0.05045356435 | 0.04978047465 | R only
