## Additional file 3 for "AMORA: a controlled AI agent for traceable multi-omics analysis": File_Introduction.txt

Additional file 3
Reproducibility and runtime across seven agent systems

1. Package contents
The files support the runtime comparison in Fig. 2a and the pairwise
Jaccard heatmaps in Fig. 2b. The runtime values summarized in section 2
are medians. The main text reports means for AMORA.

  Runs_7_Agents\
    7_Agent\                             7 per-agent tables + pairwise_jaccard.csv
    jaccard_matrices_from_pairwise\      21 pairwise Jaccard matrices
    Hash\                                7 per-agent checksum files (26,779 rows)
                                         + SHA256SUMS_Scripts_20261127.zip
    Agent_Jaccard.py                     rebuilds the 21 matrices from pairwise_jaccard.csv
    analyze_amora_run_diff.py            analyses the 20 AMORA run manifests
    run_pairwise_diff.csv                190 AMORA run-pair file comparisons
    differing_files_annotated.csv        79 annotated differing file paths
    runtime.txt                          140 wall-clock records
  File_Introduction.txt                  this guide

In total 43 files: 31 CSV, 2 Python scripts, 9 TXT and 1 ZIP.
Two Python scripts are shipped: Agent_Jaccard.py reconstructs the 21 Jaccard
matrices (section 4) and analyze_amora_run_diff.py reconstructs the two
run-difference CSVs (section 6).

2. The seven agents and the recorded runs
Each of the seven systems was evaluated in 20 fresh sessions on the same
GSE31210 differential expression and enrichment task. The 140 runs comprise
ten DeepSeek runs and ten GPT runs per system.

Agent                    Median runtime (DeepSeek / GPT)
AMORA                    4.5 min / 4.1 min
BioClaw                  7.2 min / 10.1 min
BioMedAgent              51.4 min / 105.4 min
Biomni                   10.7 min / 9.6 min
K-Dense-AI               14.7 min / 27.3 min
medical-research-skills  15.0 min / 17.0 min
omicOS                   6.2 min / 14.2 min

The systems in the repeated-run experiment differ from those in the
BixBench comparison (Additional file 4). BioMedAgent was included in this
experiment. The BixBench comparison instead includes direct execution in
Codex as a baseline.

3. 7_Agent/: per-version set sizes and pairwise data
Seven tables (<Agent>.csv, 20 data rows each) with columns agent, version, model,
DEG_set_size, KEGG_set_size, GO_set_size and the three matching status columns.
These tables record set sizes and status (ok / missing_file / empty_after_filter) only -
they contain neither set members nor pairwise values.

pairwise_jaccard.csv holds 3,990 upper-triangle pairs with columns agent, metric,
version_a, version_b, n_a, n_b, intersection, union, jaccard,
overlap_coefficient, status and source_agent. It covers 7 agents x 3 metrics
(DEG, KEGG, GO) x 190 version pairs. This pairwise table is the minimum necessary
data for reproducing the Fig. 2b heatmaps; the seven per-agent tables alone cannot
reproduce the figure. KEGG/GO use the full ORA result sets (AMORA 166 / 2390), not
the significant subsets; NA cells are missing_file or both_empty.

3.1. What is compared
For one agent and one metric, let S_i be the set of distinct result identifiers
from run i, and S_j the corresponding set from run j. DEG compares gene sets;
KEGG and GO compare the sets of pathway/term identifiers represented in the
exported ORA results. These are three separate comparisons: genes are never
compared with pathway or GO identifiers. Each identifier is counted once in a
set; row order, duplicated entries, expression magnitude, fold change, P-values
and pathway ranking do not enter the Jaccard formula.

The KEGG/GO comparison here includes the full exported ORA result sets, rather
than selecting only statistically significant rows. For example, each AMORA run
has 166 KEGG identifiers and 2,390 GO identifiers in this comparison. The compact
package stores the set sizes and pairwise overlap counts, not the identifier
lists or the original filtering/identifier-conversion steps. Agent_Jaccard.py
does not extract genes, apply a new DEG cutoff, rerun ORA or harmonize identifiers.
Reconstructing or auditing those upstream steps requires the original run files
and extraction records; a common, newly assumed significance cutoff must not be
imposed when reproducing the supplied matrices.

3.2. Jaccard formula and the stored counts
For two available sets A = S_i and B = S_j, define:

  a = |A|                     number of distinct identifiers in run i
  b = |B|                     number of distinct identifiers in run j
  c = |A intersection B|      number of identifiers shared by both runs
  u = |A union B| = a + b - c
  J(A, B) = c / u             provided u > 0 and both inputs are available

The columns n_a, n_b, intersection and union store a, b, c and u respectively;
jaccard stores J. The subtraction of c prevents shared identifiers from being
counted twice in the union. J ranges from 0 to 1: 1 means identical nonempty
sets, while 0 means no shared identifiers when the union is nonempty. Equal set
sizes alone do not imply J = 1, because membership can differ.

Conceptually, calculation from the original identifier sets is:

  A = set(identifiers extracted from run i for this metric)
  B = set(identifiers extracted from run j for this metric)
  if either required result file is unavailable: status = missing_file; J = NA
  else:
      c = len(A & B); u = len(A | B)
      if u == 0: status = both_empty; J = NA
      else: status = ok; J = c / u

This is the definition of the pairwise statistic. The distributed script begins
after this stage: it reads the already computed jaccard column and reconstructs
the matrices. The counts allow c / (a + b - c) to be checked independently, but
they do not reveal which individual identifiers formed the intersection.

3.3. Empty results, missing files and the diagonal
Missing output is not treated as evidence of biological disagreement. A pair
marked missing_file is represented as NA, irrespective of the numerical count
fields. If both available sets are empty, the union is zero and the pair is
marked both_empty and represented as NA; this package does not assign 0 or 1 to
the undefined ratio 0/0. If exactly one available set is empty and the other is
nonempty, the union is positive and the valid pair has J = 0.

Per-run status labels and pairwise status labels are different. The per-agent
tables use ok, missing_file and empty_after_filter. The pairwise table uses ok,
missing_file and both_empty. In matrix reconstruction, only pairwise rows with
status = ok supply numerical off-diagonal entries. The diagonal is set to 1 only
when that run's status for that metric is ok; missing_file or empty_after_filter
gives an NA diagonal. NA is written as an empty CSV field, not as a numeric zero.

There are 3,714 valid pairwise rows, 214 missing_file rows and 62 both_empty rows.
After reflecting off-diagonal pairs into both matrix triangles and adding the
diagonals, the 21 matrices contain 8,400 data positions: 7,806 values and 594
NA positions. The latter comprise 552 off-diagonal positions and 42 diagonals.

3.4. Pair selection and construction of Fig. 2b matrices
All comparisons are between repeated runs of the same agent and the same metric;
this table does not calculate AMORA-versus-another-agent similarities. For each
agent, the 20 versions comprise ten DeepSeek runs and ten GPT runs. There are
20 x 19 / 2 = 190 unordered pairs per metric: 45 within DeepSeek, 45 within GPT
and 100 between the two model series. Across seven agents and three metrics,
this gives 7 x 3 x 190 = 3,990 pairwise rows.

For each of the 21 agent/metric combinations, Agent_Jaccard.py orders DeepSeek
v1-v10 followed by GPT v1-v10 using the numeric version suffix. It initializes a
20 x 20 matrix, places each valid pair's J at both [i,j] and [j,i], and adds the
status-dependent diagonal described above. Thus M[i,j] = M[j,i]. CSV files are
21 rows x 21 columns only because they also contain a header row and label
column; the data matrix itself is 20 x 20. The heatmap uses these J values.

3.5. Worked examples and the overlap coefficient
A small illustrative example is A = {g1, g2, g3} and B = {g2, g3, g4, g5}.
Here a = 3, b = 4, c = 2, u = 3 + 4 - 2 = 5, so J = 2/5 = 0.4.

A recorded example is K-Dense-AI, DEG, DeepSeek-v1 versus DeepSeek-v3:

  n_a = 1,876; n_b = 12; intersection = 12; union = 1,876
  J = 12 / (1,876 + 12 - 12) = 12 / 1,876 = 0.00639659 (rounded)

Although all 12 identifiers of the smaller set occur in the larger set, the
overall result sets differ substantially. The auxiliary overlap_coefficient
column equals c / min(a,b) when both sets are nonempty. It is 1 in this example,
whereas Jaccard is about 0.0064. Fig. 2b uses jaccard, not overlap_coefficient.

For AMORA, all 20 runs have the recorded sizes DEG = 1,873, KEGG = 166 and GO =
2,390, and every one of the 570 supplied pairwise J values is 1. This records
identical membership for the compared sets. Jaccard measures reproducibility
of membership, not correctness against a reference answer, runtime, equality of
P-values/effect sizes, or similarity of pathway rankings. The Hash/ checksum
files are a separate integrity record and do not enter the Jaccard calculation.

4. jaccard_matrices_from_pairwise/ and Agent_Jaccard.py
Twenty-one matrices (7 agents x 3 metrics), each 21 x 21: one header row plus 20
version rows, and one label column plus 20 version columns. Agent_Jaccard.py reads
7_Agent/ and rebuilds them.
Run it as:

  python Agent_Jaccard.py [--data <7_Agent dir>] [--out <dir>] [--check <dir>]

--out defaults to this folder. When --check is pointed at the author's original
matrix directory, all 8,400 cells (including 594 NA cells) match with zero
differences.

Method detail. The script is Python standard library only. It reads
pairwise_jaccard.csv into a (agent, metric) -> rows dictionary, and reads the
seven <Agent>.csv files to build a diagonal lookup: diag[(agent, version)][metric]
is True only when that run's <metric>_status equals "ok". norm() maps a version
label to (family, number) with family 0 for DeepSeek and 1 for GPT, extracting
the integer after "v"; ordered_versions() sorts on that key, which places
DeepSeek-v1..v10 before GPT-v1..v10 regardless of the literal label spelling.
For each of the 21 agent/metric combinations it allocates a 20 x 20 matrix of
None, then for every pairwise row takes float(jaccard) only when status == "ok"
and writes it to both [i,j] and [j,i], keeping the matrix symmetric; all other
off-diagonal cells stay None. The diagonal is set to 1.0 only when the
per-run status is ok. Values are serialized with repr(float) and NA cells as
empty CSV fields, so an NA is never stored as 0. The OmicOS agent is emitted
under the lowercase prefix omicOS via MAT_PREFIX. With --check, the script loads
the reference matrices, aligns rows and columns by norm(version) rather than by
position, and compares all 8,400 cells with a 1e-9 numeric tolerance; two NA
cells count as a match, an NA against a number is a mismatch, and it prints the
total, the number of matched NA cells and up to eight mismatches. The script
never extracts identifiers, applies a new DEG cutoff, reruns ORA, harmonizes
identifiers or draws a heatmap: every J value it writes was computed upstream and
is read from pairwise_jaccard.csv.

5. runtime.txt and Hash/
runtime.txt gives the elapsed times for 140 runs, grouped by agent and
model. The headers identify the systems and the run labels identify
the individual repetitions.

Hash/ holds seven per-agent checksum files named SHA256SUMS_<Agent>.txt, one per
system, in "<hash>  <relpath>" format with LF endings, UTF-8, no BOM and rows
sorted lexicographically by relative path:

  SHA256SUMS_AMORA.txt                     4,540 rows
  SHA256SUMS_BioClaw.txt                   1,408
  SHA256SUMS_BioMedAgent.txt               1,200
  SHA256SUMS_Biomni.txt                    1,993
  SHA256SUMS_K-Dense-AI.txt               14,826
  SHA256SUMS_medical-research-skills.txt   1,727
  SHA256SUMS_omicOS.txt                    1,085
  TOTAL                                    26,779 rows / 3,877,935 bytes

SHA256SUMS_AMORA.txt contains 4,540 file checksums from 20 AMORA runs.

SHA256SUMS_Scripts_20261127.zip contains build_agent_sha256sums.py, README.txt,
VERIFICATION.txt and byte-identical copies of all seven checksum files. Its
README documents the naming rule and the seven row counts above; VERIFICATION.txt
records a 2026-11-27 regeneration of all seven files from the 140 original run
folders (about 25 GiB) with a byte-for-byte comparison, 7/7 PASS. The checksums
are an integrity record of the full archive - the run files themselves are not
shipped here - and, as noted in section 3.5, they do not enter the Jaccard
calculation.

6. AMORA run-difference analysis (Runs_7_Agents\)
analyze_amora_run_diff.py compares SHA-256 manifests across the 20 AMORA
runs. The two CSV files below are its default outputs. Extended comparisons
can require the original output files, openpyxl and PyMuPDF. The --all
option produces the additional reports.
--manifest <SHA256SUMS_AMORA.txt>, --out <dir>, --all and --runs-root <run root>.

run_pairwise_diff.csv holds 190 run pairs (20 x 19 / 2) in 14 columns:
run_a, run_b, series_a, series_b, n_files_a, n_files_b, n_common, same, diff,
only_a, only_b, union, diff_rate and jaccard. For each pair it counts how many
of the common files are byte-identical (same) or differ (diff), how many files
exist in only one run, and the resulting Jaccard overlap of the two file sets.
There is no group column; series_a / series_b carry the DeepSeek or GPT label.

differing_files_annotated.csv holds 79 annotated file paths in 11 columns:
relpath, top_dir, ext, n_runs, n_hashes, category, mechanism, mechanism_label,
file_role, why_different and evidence. All annotation fields are in English.
The annotations distinguish run-specific metadata, differences in file
packaging, ordering and graphical presentation. A different file hash
alone does not establish a change in the underlying analytical result.
Use the pairwise overlap data to compare the reported gene and pathway sets.
