## Additional file 3 for "AMORA: a controlled AI agent for traceable multi-omics analysis": Agent_Jaccard.py

```
# -*- coding: utf-8 -*-
"""
Rebuild the 21 pairwise Jaccard matrices from the 7_Agent package.

Inputs (all in 7_Agent/):
  pairwise_jaccard.csv   3990 upper-triangle pairs (agent, metric, version_a/b, jaccard, status)
  <Agent>.csv            20 rows, per-version DEG/KEGG/GO status (used for the diagonal)

Output (written to --out, default Runs_7_Agents/):
  jaccard_matrices_from_pairwise/<Agent>_<METRIC>_jaccard_matrix.csv   21 matrices

This script only writes data tables; it does not generate any figure.

Optional: --check <dir>  compare every cell against the author's original matrices.
Usage: python Fig4b_plot_from_pairwise.py [--data <7_Agent>] [--out <dir>] [--check <dir>]
"""
import argparse
import csv
import os
import re
import sys
from collections import defaultdict

HERE = os.path.dirname(os.path.abspath(__file__))
FIG_ORDER = ["AMORA", "BioClaw", "Biomni", "OmicOS",
             "medical-research-skills", "K-Dense-AI", "BioMedAgent"]
MAT_PREFIX = {"OmicOS": "omicOS"}
METRICS = ["DEG", "KEGG", "GO"]


def norm(label):
    """Map any version label to (family, number) so mixed naming aligns."""
    low = label.lower()
    n = re.search(r"v(\d+)", low)
    num = int(n.group(1)) if n else 0
    fam = 0 if "deep" in low else 1
    return (fam, num)


def ordered_versions(labels):
    return sorted(set(labels), key=lambda x: (norm(x), x))


def main():
    ap = argparse.ArgumentParser()
    ap.add_argument("--data", default=os.path.join(HERE, "7_Agent"))
    ap.add_argument("--out", default=HERE)
    ap.add_argument("--check", default="", help="author's jaccard_matrices dir for validation")
    args = ap.parse_args()
    data, out = os.path.abspath(args.data), os.path.abspath(args.out)

    pair_path = os.path.join(data, "pairwise_jaccard.csv")
    if not os.path.isfile(pair_path):
        sys.exit("Missing 7_Agent/pairwise_jaccard.csv")

    pairs = defaultdict(list)
    with open(pair_path, encoding="utf-8-sig", newline="") as fh:
        for r in csv.DictReader(fh):
            pairs[(r["agent"], r["metric"])].append(r)

    # per-version status -> diagonal
    diag = {}
    for agent in FIG_ORDER:
        p = os.path.join(data, agent + ".csv")
        with open(p, encoding="utf-8-sig", newline="") as fh:
            for r in csv.DictReader(fh):
                diag[(agent, r["version"])] = {
                    m: r[m + "_status"] == "ok" for m in METRICS}

    matrices = {}
    for agent in FIG_ORDER:
        for metric in METRICS:
            prs = pairs[(agent, metric)]
            versions = ordered_versions(
                [r["version_a"] for r in prs] + [r["version_b"] for r in prs])
            idx = {v: i for i, v in enumerate(versions)}
            n = len(versions)
            M = [[None] * n for _ in range(n)]
            for r in prs:
                i, j = idx[r["version_a"]], idx[r["version_b"]]
                v = float(r["jaccard"]) if r["status"] == "ok" else None
                M[i][j] = v
                M[j][i] = v
            for k, v in enumerate(versions):
                M[k][k] = 1.0 if diag.get((agent, v), {}).get(metric, False) else None
            matrices[(agent, metric)] = (versions, M)

    mat_dir = os.path.join(out, "jaccard_matrices_from_pairwise")
    os.makedirs(mat_dir, exist_ok=True)
    for (agent, metric), (versions, M) in matrices.items():
        p = os.path.join(mat_dir, "%s_%s_jaccard_matrix.csv" %
                         (MAT_PREFIX.get(agent, agent), metric))
        with open(p, "w", encoding="utf-8", newline="") as fh:
            w = csv.writer(fh)
            w.writerow([""] + versions)
            for v, row in zip(versions, M):
                w.writerow([v] + ["" if x is None else repr(x) for x in row])

    # ---- optional cell-by-cell validation against author's matrices ----
    if args.check and os.path.isdir(args.check):
        total = same = na_same = 0
        mismatches = []
        for agent in FIG_ORDER:
            for metric in METRICS:
                ref_p = os.path.join(args.check, "%s_%s_jaccard_matrix.csv" %
                                     (MAT_PREFIX.get(agent, agent), metric))
                if not os.path.isfile(ref_p):
                    continue
                with open(ref_p, encoding="utf-8-sig", newline="") as fh:
                    rr = list(csv.reader(fh))
                ref_labels = rr[0][1:]
                ref_M = [[None if x.strip() == "" else float(x) for x in row[1:]]
                         for row in rr[1:]]
                versions, M = matrices[(agent, metric)]
                ref_idx = {norm(v): i for i, v in enumerate(ref_labels)}
                for i, va in enumerate(versions):
                    for j, vb in enumerate(versions):
                        total += 1
                        a, b = M[i][j], ref_M[ref_idx[norm(va)]][ref_idx[norm(vb)]]
                        if a is None and b is None:
                            same += 1; na_same += 1
                        elif a is not None and b is not None and abs(a - b) < 1e-9:
                            same += 1
                        else:
                            mismatches.append((agent, metric, va, vb, a, b))
        print("CHECK: %d/%d cells identical (%d NA cells matched); %d mismatches" %
              (same, total, na_same, len(mismatches)))
        for m in mismatches[:8]:
            print("   mismatch:", m)

    print("matrices :", mat_dir)
    print("21 matrices written (no figure generated)")


if __name__ == "__main__":
    main()
```
