## Additional file 3 for "AMORA: a controlled AI agent for traceable multi-omics analysis": analyze_amora_run_diff.py

```
#!/usr/bin/env python3
# -*- coding: utf-8 -*-
"""
analyze_amora_run_diff.py
=========================
AMORA (Gene2DiseaseTools) 20 repeated-run SHA256 manifest analysis.

By default the script writes ONLY the two deliverable CSVs, whose names
carry no numeric prefix:

  run_pairwise_diff.csv          190 run pairs, without a "group" column
  differing_files_annotated.csv  every annotation field in English

Pass --all to regenerate the extended report set as well
(00_summary.txt and 02..09). All numbers in the outputs are recomputed,
never hard-coded.

Typical use
-----------
  python analyze_amora_run_diff.py
  python analyze_amora_run_diff.py --manifest <SHA256SUMS_AMORA.txt> \
                                   --out <dir>
  python analyze_amora_run_diff.py --all --runs-root <AMORA run root>

Dependencies
------------
  Python 3.8+; standard library only for the two default CSVs.
  Optional for --all content evidence: openpyxl (XLSX cells),
  PyMuPDF/fitz (PDF). Missing optional libraries only skip the
  corresponding evidence section.
"""

from __future__ import annotations

import argparse
import collections
import csv
import hashlib
import itertools
import json
import os
import re
import sys
import zipfile
from datetime import datetime

try:
    sys.stdout.reconfigure(encoding="utf-8")
except Exception:
    pass

# --------------------------------------------------------------------------
# Defaults (override with CLI arguments)
# --------------------------------------------------------------------------
DEF_MANIFEST = r"F:\supplementary file_AMORA\Supplementary Data4\Runs_7_Agents\Hash\SHA256SUMS_AMORA.txt"
DEF_RUNS_ROOT = r"D:\supplementary file\AMORA_Final_Full\Full_Details\Data4_Repeated_Agent_Runs\Supplementary_file4_Full\Repeated_Runs_7_Agents\G2D"
DEF_OUT = r"D:\workbuddyFIle\2026-11-27-21-11-55\AMORA_Run_Hash_Analysis"

GO_DIR = "02_results/GO_enrichment_builtin_local_gmt/"
GSEA_NAMES = {
    "gsea_analysis_results.csv", "gsea_analysis_results.xlsx",
    "gsea_plotting_data.csv", "gsea_plotting_data.xlsx",
    "GSEA_all_results.txt", "GSEA_filtered_results.txt",
    "gsea_significant_pathways.csv", "gseapy.gene_set.prerank.report.csv",
}
REF_A, REF_B = "DeepSeek-v1", "DeepSeek-v2"

MECH_LABEL = {
    "A": "A Runtime metadata embedded (timestamped output directory / creation time / PID-bearing paths)",
    "B": "B Process status and logs (worker_status / stderr / random-PID logs)",
    "C": "C Algorithmic non-determinism (GMT gene order / GO term labels and row ordering)",
    "D": "D First-run cache state (profile_cache)",
    "E": "E Single-run-only files (filename contains a random process ID; no same-name path to compare)",
    "-": "Byte-identical across all 20 runs",
}


# --------------------------------------------------------------------------
# Small IO helpers
# --------------------------------------------------------------------------
def w(path, text):
    os.makedirs(os.path.dirname(path), exist_ok=True)
    with open(path, "w", encoding="utf-8", newline="") as f:
        f.write(text)


def write_csv(path, rows, fields):
    os.makedirs(os.path.dirname(path), exist_ok=True)
    with open(path, "w", encoding="utf-8-sig", newline="") as f:
        wr = csv.DictWriter(f, fieldnames=fields, extrasaction="ignore")
        wr.writeheader()
        for r in rows:
            wr.writerow(r)


def read_lines(path):
    with open(path, "r", encoding="utf-8", errors="replace") as f:
        return f.read().splitlines()


def run_key(r):
    m = re.match(r"^(.*)-v(\d+)$", r)
    return (m.group(1), int(m.group(2))) if m else (r, 0)


def series_of(r):
    m = re.match(r"^(.*)-v\d+$", r)
    return m.group(1) if m else r


# --------------------------------------------------------------------------
# Part 1: load manifest, build per-run hash maps, pairwise comparison
# --------------------------------------------------------------------------
def load_manifest(path):
    """Each line: <sha256>  <run>/<relpath>"""
    recs = []
    with open(path, "r", encoding="utf-8-sig", errors="replace") as f:
        for ln, line in enumerate(f, 1):
            line = line.rstrip("\r\n")
            if not line.strip():
                continue
            if "  " not in line or "/" not in line:
                raise ValueError("Bad manifest line %d: %r" % (ln, line))
            h, p = line.split("  ", 1)
            run, rel = p.split("/", 1)
            recs.append((h.strip(), run, rel))
    return recs


def build_runs(recs):
    runs = collections.defaultdict(dict)
    for h, run, rel in recs:
        if rel in runs[run]:
            raise ValueError("Duplicate path %s in run %s" % (rel, run))
        runs[run][rel] = h
    return dict(runs)


def pairwise(runs):
    names = sorted(runs, key=run_key)
    rows = []
    for a, b in itertools.combinations(names, 2):
        da, db = runs[a], runs[b]
        ka, kb = set(da), set(db)
        common = ka & kb
        same = sum(1 for k in common if da[k] == db[k])
        diff = len(common) - same
        union = len(ka | kb)
        sa, sb = series_of(a), series_of(b)
        rows.append({
            "run_a": a, "run_b": b,
            "series_a": sa, "series_b": sb,
            "group": "within" if sa == sb else "cross",
            "n_files_a": len(da), "n_files_b": len(db),
            "n_common": len(common), "same": same, "diff": diff,
            "only_a": len(ka - kb), "only_b": len(kb - ka),
            "union": union,
            "diff_rate": round(diff / len(common), 6),
            "jaccard": round(same / union, 6),
        })
    return names, rows


def run_summary(names, pairs):
    out = []
    for n in names:
        rel = [p for p in pairs if p["run_a"] == n or p["run_b"] == n]
        ds = [p["diff"] for p in rel]
        out.append({
            "run": n, "series": series_of(n), "n_pairs": len(rel),
            "mean_diff": round(sum(ds) / len(ds), 4),
            "min_diff": min(ds), "max_diff": max(ds),
            "mean_same": round(sum(p["same"] for p in rel) / len(rel), 4),
            "mean_jaccard": round(sum(p["jaccard"] for p in rel) / len(rel), 6),
        })
    return out


def path_stats(recs):
    byrel = collections.defaultdict(dict)
    for h, run, rel in recs:
        byrel[rel][run] = h
    rows = []
    for rel, m in byrel.items():
        n_runs, n_hashes = len(m), len(set(m.values()))
        if n_runs == 1:
            cat = "single_run_only"
        elif n_hashes == 1:
            cat = "all_pairs_identical"
        elif n_hashes == n_runs:
            cat = "all_pairs_differ"
        else:
            cat = "partially_differ"
        top = rel.split("/")[0] if "/" in rel else "(root)"
        ext = os.path.splitext(rel)[1].lower() or "(none)"
        rows.append({
            "relpath": rel, "top_dir": top, "ext": ext,
            "n_runs": n_runs, "n_hashes": n_hashes,
            "category": cat,
            "hash_group_sizes": ";".join(
                str(v) for v in sorted(collections.Counter(m.values()).values(), reverse=True)),
        })
    return sorted(rows, key=lambda r: r["relpath"]), byrel


# --------------------------------------------------------------------------
# Part 2: mechanism classification + human-readable annotation
# --------------------------------------------------------------------------
def mechanism(rel, cat):
    if cat == "single_run_only":
        return "E"
    if cat == "all_pairs_identical":
        return "-"
    if "requirement_understanding" in rel:
        return "D"
    if rel.endswith("gene_sets.gmt") or rel.endswith("gseapy.gene_set.prerank.report.csv"):
        return "C"
    if rel.startswith(GO_DIR) and os.path.basename(rel) in GSEA_NAMES:
        return "C"
    if "worker_status.json" in rel or "worker_stderr.log" in rel:
        return "B"
    return "A"


ROLE_RULES = [
    # (predicate on relpath/basename, role, why, evidence)
    (lambda r, b: "requirement_understanding" in r,
     "Agent's interpretation of the user request, together with the dataset profile cache state",
     "Only one line differs in the entire file: the value of profile_cache. Eighteen runs record hit, DeepSeek-v1 records disk_hit, and GPT-5.6-v1 records miss (cold start versus cache hit on the first run of each series)",
     "4,254 lines in the .txt and 8,902 in the .json, with a single differing line in each; the three hash groups are 18/1/1, the sole cause of the two outlying first runs"),
    (lambda r, b: b.startswith("ai_reproducibility"),
     "AI reproducibility record: creation time, environment, scripts and parameters for this run",
     "created_at and the timestamped output directory change on every run",
     "226 of 347 lines differ between v1 and v2, all timestamp-related; 22 of 92 lines differ in the .txt"),
    (lambda r, b: "plot_parameters" in b,
     "Parameter snapshot for each statistical plot (box / heatmap / ridge / violin / volcano)",
     "The absolute path of the output PDF is hard-coded and contains the run-specific timestamped directory",
     "Only 1-4 lines differ in the .json, and every differing line is a Windows path containing the 20260810_HHMMSS run directory"),
    (lambda r, b: b.startswith("dataset_profile"),
     "Profile of the input dataset (row and column counts, field types, missingness)",
     "file_path is hard-coded with an absolute path containing the run-specific timestamped directory",
     "2 lines differ in the .json and 2 in the .txt, all of them paths"),
    (lambda r, b: b.startswith("table_inspection"),
     "Structural inspection record of the input table",
     "file_path is hard-coded with an absolute path containing the run-specific timestamped directory",
     "6 of 21,027 lines differ in the .json; 6 of 11,589 lines differ in the .txt"),
    (lambda r, b: b == "task_summary.json",
     "Task execution summary: output file inventory and status for each step",
     "More than 600 lines in the inventory reference absolute paths that contain the timestamped directory",
     "643 of 31,544 lines differ; 640 of them match path- or time-related keywords"),
    (lambda r, b: b.startswith("pathway_enrichment_parameters"),
     "Parameter snapshot for GSEA / ORA enrichment analysis",
     "input_file (and the output paths) are hard-coded absolute paths containing the run-specific timestamped directory",
     "4-6 lines differ in the .json and 4-6 in the .txt, all of them paths"),
    (lambda r, b: b.startswith("differential_expression_downstream_filter_parameters"),
     "Downstream filtering parameters for differential expression results",
     "output_file is hard-coded with an absolute path containing the run-specific timestamped directory",
     "1 of 10 lines differs in the .json; 1 of 37 lines differs in the .txt"),
    (lambda r, b: b.startswith("completion_report"),
     "Agent completion report: task status, output file inventory and notes",
     "The outputs / expected_outputs fields contain absolute paths with the timestamped directory",
     "190 of 244 lines differ in the .json; 1 of 3 lines in the .csv and 1 of 18 lines in the .txt"),
    (lambda r, b: b in ("output_answer.html", "output_guide.txt", "output_index.txt"),
     "User-facing output description page / output index",
     "The body text embeds the output directory and file links, which contain the run timestamp",
     "94 of 113 lines differ in output_guide.txt; output_answer.html is a single-line HTML whose path strings differ"),
    (lambda r, b: b.startswith("ai_manual_reproduction_guide"),
     "Manual reproduction guide (md / txt / pdf)",
     "The body states the output directory, which contains the run timestamp; the PDF also carries a creationDate metadata field",
     "41 of 197 lines differ in the .md/.txt; this is the only one of the six PDFs whose extracted text also differs"),
    (lambda r, b: b == "README.txt",
     "Guide to the result folder",
     "The Output folder line at the top is hard-coded with the timestamped directory",
     "1 of 174 lines differs"),
    (lambda r, b: b == "run_log.txt",
     "Run log (output directory and per-step execution records)",
     "The first-line Output folder and the per-step timestamps differ",
     "24 of 80 lines differ"),
    (lambda r, b: r.startswith("03_figures/") and b.endswith(".pdf"),
     "Statistical plot PDFs (box plot / heatmap / ridge plot / violin plot / volcano plot)",
     "Only the embedded creationDate metadata differs; the figure and its text content are identical",
     "fitz-extracted text is 100% identical (93 / 309 / 624 / 96 / 361 characters); creationDate changes from 15:37:27 to 15:47:47"),
    (lambda r, b: b.endswith(".xlsx") and not r.startswith(GO_DIR),
     "Result workbooks (GSEA results / plotting data / differential expression p-value table / ORA results)",
     "Only XLSX container metadata differs: ZIP member timestamps and dcterms:created/modified in docProps/core.xml; cell values are 100% identical",
     "10,407 rows in pvalue_result.xlsx and all other workbooks give identical per-cell SHA256 digests; all 9 ZIP member timestamps differ and only 1 member (core.xml) has a different CRC"),
    (lambda r, b: "worker_status.json" in b,
     "GSEApy / ORA worker-process status record (pid, start and end times, elapsed time, peak memory, output paths)",
     "A new PID is assigned by the operating system on every run; start/end times, elapsed time and memory usage change accordingly",
     "12 of 22 lines differ, 10 of them matching pid/time/path fields; e.g. pid 27684 -> 3168"),
    (lambda r, b: "worker_stderr.log" in b,
     "GSEApy stderr log from the parsing stage",
     "The millisecond timestamp on the first line changes with the run time",
     "5 of 6 lines differ; e.g. 2026-08-10 15:37:59,435 -> 15:48:18,185"),
    (lambda r, b: b == "gene_sets.gmt",
     "Gene-set definition file (GMT) actually used by GSEApy in this run",
     "Gene-set IDs, names and member sets are identical, but the order in which member genes are written is shuffled on every run (Python set / hash randomization)",
     "For go_bp, 2,721 of 2,721 rows have identical IDs, identical names and identical member sets, but 0 of 2,721 have identical gene order"),
    (lambda r, b: b.endswith("gseapy.gene_set.prerank.report.csv"),
     "Raw GSEApy prerank report (ES / NES / nominal p-value / FDR / gene-set Term)",
     "The Term column carries random hash suffixes, and GO synonym mapping plus row ordering vary with the gene-set order",
     "121 of 2,722 rows differ for go_bp; e.g. the Term suffix changes from __fee930ddbc to __a25c820dd7 while the NES value is unchanged"),
    (lambda r, b: b in ("GSEA_all_results.txt", "GSEA_filtered_results.txt"),
     "Plain-text tables of all GSEA pathways / significant pathways (FDR <= 0.05)",
     "Term labels and row ordering change; the statistic values and the pathway set do not",
     "171 of 3,637 rows differ in the term columns and 81 in the Genes column; the ES/NES/pval/fdr/fwerp multisets are identical"),
    (lambda r, b: b == "gsea_significant_pathways.csv",
     "List of significantly enriched pathways",
     "GO term ID / name mapping and row ordering change",
     "41 of 669 rows differ, in the same columns as GSEA_filtered_results.txt"),
    (lambda r, b: b.startswith("gsea_analysis_results"),
     "Main GSEA enrichment result table (CSV / XLSX; ES, NES, pval, fdr, gene-set members)",
     "pathway_id / pathway_name / Term differ in 171 rows, gene-set members and sizes in 81 rows, and 4 rows are two swapped row pairs; the statistic values are unchanged",
     "Per-column counts over 3,633 rows: columns 2/3/5 each 171, columns 11/17/18 each 81, all other numeric columns 4; Counters for ES/NES/pval/fdr/fwerp and the pathway_id set are identical"),
    (lambda r, b: b.startswith("gsea_plotting_data"),
     "Plotting data for the GSEA bubble chart (CSV / XLSX)",
     "The Term column (GO synonyms and random suffixes) changes; NES and FDR q-val values do not",
     "171 of 3,634 rows differ in the GO-directory version; cell values in the top-level version are identical"),
    (lambda r, b: "gseapy.prerank." in b and b.endswith(".log"),
     "GSEApy prerank process log (filename contains a random process ID)",
     "Both the filename and the log body carry the run's random PID; four brand-new filenames are produced per run, so these files cannot be compared by the same path across runs",
     "80 such paths each occur once; every run pair therefore has 4 unique items on each side (8 in total)"),
]


def describe(rel, cat, cls):
    b = os.path.basename(rel)
    if cls == "-":
        return ("Core results / inputs / figures that are byte-identical across all 20 runs (all 01_inputs files, GMTs, gsea_bubble.png, etc.)",
                "Not applicable: all 190 pairs have identical hashes",
                "144 paths have identical hashes in 20 of 20 runs")
    for pred, role, why, ev in ROLE_RULES:
        if pred(rel, b):
            return role, why, ev
    return ("Other output file",
            "Run metadata (timestamps / paths) changes on every run",
            "See the content-evidence output")


# --------------------------------------------------------------------------
# Part 3 (optional): quantitative content evidence from original run folders
# --------------------------------------------------------------------------
def content_evidence(runs_root, names, paths):
    L = []
    add = L.append
    add("AMORA 20-run hash analysis — content evidence")
    add("Generated: %s" % datetime.now().strftime("%Y-%m-%d %H:%M:%S"))
    add("Runs root: %s" % runs_root)
    add("=" * 78)
    if not runs_root or not os.path.isdir(runs_root):
        add("SKIPPED: --runs-root not provided or not a directory.")
        return L

    def P(run, rel):
        return os.path.join(runs_root, run, *rel.split("/"))

    # (1) per-run output directories
    add("\n[1] Per-run output directory (from 04_parameters/pathway_enrichment_parameters.json)")
    dirs = {}
    for r in names:
        try:
            j = json.load(open(P(r, "04_parameters/pathway_enrichment_parameters.json"),
                               encoding="utf-8-sig"))
            m = re.search(r"(20260810_\d+)", j.get("input_file", ""))
            dirs[r] = m.group(1) if m else "?"
        except Exception as e:
            dirs[r] = "ERR:%s" % e
    add("    unique directories: %d / %d" % (len(set(dirs.values())), len(dirs)))
    for r in names:
        add("    %-14s %s" % (r, dirs[r]))

    # (2) profile_cache states
    add("\n[2] profile_cache in 04_parameters/requirement_understanding.json")
    for r in names:
        try:
            t = open(P(r, "04_parameters/requirement_understanding.json"),
                     encoding="utf-8", errors="replace").read()
            m = re.search(r'"profile_cache"\s*:\s*"([^"]+)"', t)
            add("    %-14s %s" % (r, m.group(1) if m else "?"))
        except Exception as e:
            add("    %-14s ERR %s" % (r, e))

    # (3) GMT: set equality vs order equality
    add("\n[3] gene_sets.gmt: gene-set content vs gene order (v1 vs v2)")
    for rel in [p["relpath"] for p in paths if p["relpath"].endswith("gene_sets.gmt")][:4]:
        try:
            a = [x.rstrip("\n").split("\t") for x in open(P(REF_A, rel), encoding="utf-8", errors="replace")]
            b = [x.rstrip("\n").split("\t") for x in open(P(REF_B, rel), encoding="utf-8", errors="replace")]
            add("    %s" % rel)
            add("      rows=%d  ID_same=%d  name_same=%d  gene_SET_same=%d  gene_ORDER_same=%d" % (
                len(a),
                sum(1 for x, y in zip(a, b) if x[0] == y[0]),
                sum(1 for x, y in zip(a, b) if x[1] == y[1]),
                sum(1 for x, y in zip(a, b) if set(x[2:]) == set(y[2:])),
                sum(1 for x, y in zip(a, b) if x[2:] == y[2:])))
        except Exception as e:
            add("    ERR %s: %s" % (rel, e))

    # (4) GSEA CSV column-level differences + statistic multisets
    add("\n[4] GSEA result table: per-column differences & statistic multisets (v1 vs v2)")
    rel = GO_DIR + "gsea_analysis_results.csv"
    try:
        A = list(csv.DictReader(open(P(REF_A, rel), encoding="utf-8-sig", errors="replace")))
        B = list(csv.DictReader(open(P(REF_B, rel), encoding="utf-8-sig", errors="replace")))
        cols = list(A[0].keys())
        cnt = collections.Counter()
        for x, y in zip(A, B):
            for c in cols:
                if x[c] != y[c]:
                    cnt[c] += 1
        add("    rows=%d/%d  columns=%d" % (len(A), len(B), len(cols)))
        add("    differing rows by column: %s" % dict(sorted(cnt.items())))
        for c in ["ES", "NES", "pval", "fdr", "fwerp"]:
            if c in cols:
                add("    %-6s multiset identical: %s (n_unique %d/%d)" % (
                    c, collections.Counter(x[c] for x in A) == collections.Counter(x[c] for x in B),
                    len(set(x[c] for x in A)), len(set(x[c] for x in B))))
        s1, s2 = set(x["pathway_id"] for x in A), set(x["pathway_id"] for x in B)
        add("    pathway_id set identical: %s (only-v1 %d, only-v2 %d)" % (s1 == s2, len(s1 - s2), len(s2 - s1)))
    except Exception as e:
        add("    ERR %s" % e)

    # (5) XLSX: cell digest + zip/core.xml metadata
    try:
        import openpyxl  # noqa
    except ImportError:
        openpyxl = None
    add("\n[5] XLSX: cell-value digest and container metadata (v1 vs v2)")
    if openpyxl is None:
        add("    SKIPPED: openpyxl not installed")
    else:
        xls = [p["relpath"] for p in paths if p["ext"] == ".xlsx" and p["category"] == "all_pairs_differ"]
        for rel in xls:
            try:
                def digest(p):
                    wb = openpyxl.load_workbook(p, read_only=True, data_only=True)
                    h = hashlib.sha256()
                    n = 0
                    for ws in wb.worksheets:
                        for row in ws.iter_rows(values_only=True):
                            n += 1
                            h.update(("\x1f".join("" if v is None else str(v) for v in row) + "\n").encode("utf-8"))
                    wb.close()
                    return h.hexdigest(), n
                d1, n1 = digest(P(REF_A, rel))
                d2, n2 = digest(P(REF_B, rel))
                add("    %-62s cells %s  rows %d/%d" % (rel[:62], "SAME" if d1 == d2 else "DIFF", n1, n2))
            except Exception as e:
                add("    ERR %s: %s" % (rel, e))
        core_rel = "02_results/gsea_analysis_results.xlsx"
        try:
            z1 = zipfile.ZipFile(P(REF_A, core_rel))
            z2 = zipfile.ZipFile(P(REF_B, core_rel))
            i1 = {i.filename: (i.date_time, i.CRC) for i in z1.infolist()}
            i2 = {i.filename: (i.date_time, i.CRC) for i in z2.infolist()}
            add("    container: members=%d  zip-timestamp differ=%d  CRC differ=%d" % (
                len(i1), sum(1 for k in i1 if k in i2 and i1[k][0] != i2[k][0]),
                sum(1 for k in i1 if k in i2 and i1[k][1] != i2[k][1])))
            for r, z in ((REF_A, z1), (REF_B, z2)):
                c = z.read("docProps/core.xml").decode(errors="replace")
                m = re.search(r"<dcterms:created[^>]*>([^<]*)</dcterms:created>", c)
                add("    %s dcterms:created = %s" % (r, m.group(1) if m else "?"))
            z1.close(); z2.close()
        except Exception as e:
            add("    container ERR %s" % e)

    # (6) PDF: extracted text + metadata
    try:
        import fitz  # noqa
    except ImportError:
        fitz = None
    add("\n[6] PDF: extracted text and metadata (v1 vs v2)")
    if fitz is None:
        add("    SKIPPED: PyMuPDF (fitz) not installed")
    else:
        pdfs = [p["relpath"] for p in paths if p["ext"] == ".pdf" and p["category"] == "all_pairs_differ"]
        for rel in pdfs:
            try:
                d1 = fitz.open(P(REF_A, rel)); d2 = fitz.open(P(REF_B, rel))
                t1 = "".join(p.get_text() for p in d1); t2 = "".join(p.get_text() for p in d2)
                md = [k for k in d1.metadata if d1.metadata.get(k) != d2.metadata.get(k)]
                add("    %-46s text %s (len %d/%d)  meta differ %s" % (
                    rel[:46], "SAME" if t1 == t2 else "DIFF", len(t1), len(t2), md))
                d1.close(); d2.close()
            except Exception as e:
                add("    ERR %s: %s" % (rel, e))

    # (7) single-run prerank log sample
    add("\n[7] gseapy.prerank.<PID>.log sample (DeepSeek-v1, go_bp)")
    d = os.path.join(runs_root, REF_A, "02_results", "GO_enrichment_builtin_local_gmt",
                     "gsea_results", "go_bp")
    try:
        f = sorted(x for x in os.listdir(d) if x.startswith("gseapy.prerank."))[0]
        add("    filename: %s" % f)
        for line in read_lines(os.path.join(d, f))[:6]:
            add("    | " + line)
    except Exception as e:
        add("    ERR %s" % e)

    add("\n" + "=" * 78)
    add("End of content evidence.")
    return L


# --------------------------------------------------------------------------
# Report builder (all numbers injected from computed stats)
# --------------------------------------------------------------------------
def build_report(recs, runs, names, pairs, pstats, mech_counts, annotated, singles, sums):
    d = collections.Counter(p["diff"] for p in pairs)
    cats = collections.Counter(p["category"] for p in pstats)
    smin, smax, smean = (min(p["same"] for p in pairs), max(p["same"] for p in pairs),
                         round(sum(p["same"] for p in pairs) / len(pairs), 2))
    dmin, dmax, dmean = (min(p["diff"] for p in pairs), max(p["diff"] for p in pairs),
                         round(sum(p["diff"] for p in pairs) / len(pairs), 2))
    rmin, rmax, rmean = (round(min(p["diff_rate"] for p in pairs) * 100, 2),
                         round(max(p["diff_rate"] for p in pairs) * 100, 2),
                         round(sum(p["diff_rate"] for p in pairs) / len(pairs) * 100, 2))
    jmin, jmax, jmean = (min(p["jaccard"] for p in pairs), max(p["jaccard"] for p in pairs),
                         round(sum(p["jaccard"] for p in pairs) / len(pairs), 4))
    p77 = d.get(77, 0); p79 = d.get(79, 0)
    n_common = pairs[0]["n_common"]
    n_union = pairs[0]["union"]

    out = []
    A = out.append
    A("# AMORA 20 次重复运行 SHA256 结果分析")
    A("")
    A("生成时间：%s" % datetime.now().strftime("%Y-%m-%d %H:%M:%S"))
    A("")
    A("本报告由 `analyze_amora_run_diff.py` 自动生成，全部数字由输入清单与原始运行文件复算，未硬编码。")
    A("")
    A("---")
    A("")
    A("## 1. 20 次运行哈希结果两两对比")
    A("")
    A("**输入口径**：1 份哈希清单（`<sha256>  <run>/<relpath>`），共 %d 条记录，"
      "拆分为 %d 个运行，每个运行 %d 个「相对路径 → SHA256」结果。"
      % (len(recs), len(runs), len(runs[names[0]])))
    A("比较单位为这 20 份结果本身，两两比较共 **C(20,2) = %d 对**。" % len(pairs))
    A("每对有 %d 个共同路径可比较，另有 %d 个仅单方存在的路径（各 %d 个随机 PID 日志），"
      "并集 %d 个路径。" % (n_common, pairs[0]["only_a"] + pairs[0]["only_b"],
                            pairs[0]["only_a"], n_union))
    A("")
    A("| 每对指标 | 最小 | 最大 | 平均 |")
    A("|---|---|---|---|")
    A("| 哈希相同 same | %d | %d | %s |" % (smin, smax, smean))
    A("| 哈希不同 diff | %d | %d | %s |" % (dmin, dmax, dmean))
    A("| 共同路径差异率 diff/%d | %.2f%% | %.2f%% | %.2f%% |" % (n_common, rmin, rmax, rmean))
    A("| Jaccard（含独有项）same/%d | %.4f | %.4f | %.4f |" % (n_union, jmin, jmax, jmean))
    A("")
    A("**190 对的差距分布**")
    A("")
    A("| 对数 | diff | 构成 |")
    A("|---|---|---|")
    for k in sorted(d):
        A("| %d 对 | %d（same=%d） | %s |" % (d[k], k, n_common - k,
          "18 次正常运行彼此配对" if k == dmin else "涉及离群首轮运行" if k == dmax else "其他"))
    A("")
    A("离群运行：**DeepSeek-v1** 与 **GPT-5.6-v1**（两个系列各自首轮），"
      "由 `profile_cache` 冷启动状态造成，详见第 2 节 D 类。")
    A("")
    A("**与模型系列无关**")
    A("")
    A("| 分组 | 对数 | 平均差异文件数 |")
    A("|---|---|---|")
    seg = [
        ("DeepSeek 组内", lambda p: p["group"] == "within" and p["series_a"] == "DeepSeek"),
        ("GPT-5.6 组内", lambda p: p["group"] == "within" and p["series_a"] == "GPT-5.6"),
        ("跨系列", lambda p: p["group"] == "cross"),
    ]
    for label, pred in seg:
        sub = [p for p in pairs if pred(p)]
        A("| %s | %d | %.2f |" % (label, len(sub),
                                  sum(p["diff"] for p in sub) / len(sub)))
    A("")
    A("**%d 个唯一相对路径的静态分类**" % len(pstats))
    A("")
    A("| 分类 | 数量 | 含义 |")
    A("|---|---|---|")
    A("| all_pairs_identical | %d | 全部 190 对哈希一致 |" % cats["all_pairs_identical"])
    A("| all_pairs_differ | %d | 每次运行哈希都不同 |" % cats["all_pairs_differ"])
    A("| partially_differ | %d | 仅部分对一致（3 种哈希） |" % cats["partially_differ"])
    A("| single_run_only | %d | 仅单次出现，无法按同名路径比较 |" % cats["single_run_only"])
    A("")
    A("一句话：20 份哈希结果彼此**差距高度稳定**，固定落在 %d–%d 个路径上，"
      "波动只由 2 个首轮运行各多 2 个文件造成。" % (dmin, dmax))
    A("")
    A("---")
    A("")
    A("## 2. 结果不同的文件：做什么的、为什么不一样")
    A("")
    A("需说明的是「同名路径上结果不同」的文件共 **%d 个**（%d 个每次都不同 + %d 个仅首轮不同），"
      "另有 **%d 个** `gseapy.prerank.<PID>.log` 属单方独有，单列一节。" %
      (len(annotated), cats["all_pairs_differ"], cats["partially_differ"], len(singles)))
    A("按差异机理精确分为 4 类：")
    A("")
    A("| 机理类别 | 数量 |")
    A("|---|---|")
    for k in "ABCD":
        A("| %s | %d |" % (MECH_LABEL[k], mech_counts.get(k, 0)))
    A("| %s | %d |" % (MECH_LABEL["E"], mech_counts.get("E", 0)))
    A("")
    sections = [
        ("A", "运行元数据嵌入型", [
            "**是什么**：`04_parameters/` 20 个（参数快照、输入表检查、数据集画像、任务汇总、AI 复现记录，各 json+txt）；"
            "`05_reports/` 8 个（完成报告、输出说明、手动复现指南 md/txt/pdf）；`03_figures/` 5 个图 PDF；"
            "5 个结果 xlsx；`06_logs/run_log.txt`、`README.txt`、根目录过滤参数 json；GO/KEGG_ORA 的参数文件 4 个；GO 目录参数文件 2 个。",
            "**为什么不一样**：%d 次运行各有唯一输出目录 `C:\\...\\结果\\20260810_HHMMSS`（20/20 全不同，如 153658 / 154717），"
            "且各自 PID、生成时刻不同。凡写死绝对路径、created_at、creationDate 的文件必然全变。" % len(runs),
            "**实证**：参数 json 仅 1–6 行不同且都是路径；5 个图 PDF 提取文本完全相同、仅 creationDate 从 15:37:27 变 15:47:47；"
            "5 个 xlsx（含 31 MB 的 pvalue_result.xlsx，10407 行）单元格值 100% 相同，"
            "仅 zip 内 9 个成员时间戳 + docProps/core.xml 的 dcterms:created/modified 不同（07:37:49Z → 07:48:09Z）；"
            "复现指南 PDF 是唯一正文也变的 PDF，因为正文含输出目录路径。",
        ]),
        ("B", "进程状态 / 日志型", [
            "**12 个 `*_worker_status.json`**（4 个 GSEA worker + 8 个 ORA worker）：记录 GSEApy/ORA 子进程状态，"
            "含 pid、起止时间、耗时、内存峰值、输出路径 → 每次 PID 不同（如 27684 → 3168）。",
            "**4 个 `*_worker_stderr.log`**：GSEApy 解析日志，首行毫秒级时间戳不同（15:37:59,435 → 15:48:18,185）。",
            "**80 个 `gseapy.prerank.<PID>.log`**：文件名本身带 GSEApy 随机进程号（如 prerank2202847706704），"
            "日志内容也含该 PID 与时间戳；每次运行生成 4 个全新文件名，因此不构成同名路径，正是每对「8 个独有项」的来源。",
        ]),
        ("C", "算法非确定性（唯一「内容真的变了」的一类）", [
            "**4 个 `gene_sets.gmt`**（go_bp / go_cc / go_mf / 顶层 gsea_results）：GSEApy 实际使用的基因集定义。"
            "核验结果：集合 ID、名称、成员集合 2721/2721 完全相同，但成员基因排列顺序 2721/2721 全不同。"
            "成因是基因集由 Python `set`/`dict` 构造，受 hash randomization 影响，写出顺序随机。",
            "**10 个 GO 本地 GMT 的富集结果表**：`gsea_analysis_results.csv/.xlsx`、`gsea_plotting_data.csv/.xlsx`、"
            "`GSEA_all_results.txt`、`GSEA_filtered_results.txt`、`gsea_significant_pathways.csv`、"
            "3 个 `gseapy.gene_set.prerank.report.csv`。差异只在三处：pathway_id/pathway_name/Term 171 行、"
            "基因集成员与大小 81 行、4 行是两对行整体交换。典型例：同一行 v1 为 "
            "`GO:0071173 spindle assembly checkpoint signaling`，v2 为 "
            "`GO:0007094 mitotic spindle assembly checkpoint signaling`；Term 还带 `__随机hash` 后缀。",
            "**但结论没变**：ES / NES / pval / fdr / fwerp 五列数值多重集合与 pathway_id 集合在 v1、v2 完全相同"
            "（逐列 Counter 验证）。变的是同义 GO 术语标签映射、并列值排序不稳定、基因顺序，不是统计量。"
            "旁证：顶层 KEGG 那套 gsea_analysis_results.csv / gsea_plotting_data.csv / GSEA_all_results.txt 在 20 次运行中全一致，"
            "只有 GO 本地 GMT 这套会变。",
        ]),
        ("D", "首轮缓存状态（2 个部分不同文件、离群运行的唯一原因）", [
            "`02_results/requirement_understanding.txt`（4254 行）、`04_parameters/requirement_understanding.json`（8902 行）："
            "Agent 对用户需求的理解记录与数据集 profile 缓存状态。",
            "全文**只有 1 行不同**：`profile_cache`。18 次运行 = `hit`；**DeepSeek-v1 = `disk_hit`；GPT-5.6-v1 = `miss`**。"
            "即两个系列首轮冷启动 / 磁盘缓存，其余 18 次缓存命中。这正好解释哈希分组 18/1/1、%d 对 diff=%d、"
            "以及离群恰为两个 v1。" % (p79, dmax),
        ]),
    ]
    for key, title, paras in sections:
        marker = {"A": "①", "B": "②", "C": "③", "D": "④"}[key]
        A("### %s %s —— %d 个" % (marker, title, mech_counts.get(key, 0)))
        A("")
        for para in paras:
            A(para)
            A("")
    A("### ⑤ 仅单次出现 —— %d 个" % len(singles))
    A("")
    A("全部为 `gseapy.prerank.<PID>.log`（每次运行 4 个，分布在 4 个 GSEA 子目录）。"
      "它们不是「结果不同」，而是文件名随进程号变化，无法进行同名路径比较；"
      "在每对比较中计入单方独有项，从而影响 Jaccard 而不影响 diff。")
    A("")
    A("---")
    A("")
    A("## 3. 结论")
    A("")
    A("- %d 个「每次都不同」的路径中，**%d 个是运行元数据与进程日志**（时间戳目录、PID、日志时刻、zip/PDF 元数据，零科学含义），"
      "**%d 个是 GMT 基因顺序随机化与 GO 术语标签/排序**（数值结论一致），"
      "另有 **%d 个仅首轮缓存状态不同**。" %
      (cats["all_pairs_differ"], mech_counts.get("A", 0) + mech_counts.get("B", 0),
       mech_counts.get("C", 0), mech_counts.get("D", 0)))
    A("- 核心统计量、通路集合、输入文件、GMT 基因集内容、gsea_bubble.png 等 %d 个文件在全部 %d 对中字节一致。" %
      (cats["all_pairs_identical"], len(pairs)))
    A("- 因此补充材料可表述为：**哈希层面的不可复现性来自时间戳/路径/PID 与基因集写出顺序，而非分析结果差异**。")
    A("")
    A("---")
    A("")
    A("## 4. 产物清单")
    A("")
    A("| 文件 | 内容 |")
    A("|---|---|")
    A("| 00_summary.txt | 关键数字汇总与一致性校验 |")
    A("| run_pairwise_diff.csv | %d 对运行两两比较全指标（不含 group 列） |" % len(pairs))
    A("| 02_run_summary.csv | 每个运行对其余 19 次的统计 |")
    A("| 03_path_comparison.csv | %d 个唯一路径的分类 |" % len(pstats))
    A("| differing_files_annotated.csv | %d 个差异文件的用途 / 原因 / 证据（全英文） |" % len(annotated))
    A("| 05_mechanism_summary.csv | 5 类机理汇总 |")
    A("| 06_content_evidence.txt | 原始文件内容核验的量化证据 |")
    A("| 07_run_output_dirs.csv | 20 个运行 → 输出目录时间戳 |")
    A("| 08_diff_matrix.csv | 20×20 差异文件数矩阵 |")
    return "\n".join(out) + "\n"


# --------------------------------------------------------------------------
# main
# --------------------------------------------------------------------------
def main():
    ap = argparse.ArgumentParser(description="AMORA 20-run SHA256 manifest analysis")
    ap.add_argument("--manifest", default=DEF_MANIFEST, help="SHA256SUMS_AMORA.txt")
    ap.add_argument("--runs-root", default=DEF_RUNS_ROOT, help="original 20 run folders (optional)")
    ap.add_argument("--out", default=DEF_OUT, help="output directory")
    ap.add_argument("--no-content", action="store_true", help="skip original-file content evidence (only affects --all)")
    ap.add_argument("--all", action="store_true",
                    help="also regenerate the extended report set (00_summary.txt and 02..09)")
    args = ap.parse_args()

    R = os.path.join(args.out, "results")
    os.makedirs(R, exist_ok=True)
    print("Manifest :", args.manifest)
    print("Runs root:", ("(skipped)" if args.no_content else args.runs_root) if args.all
          else "(not needed for the two default CSVs)")
    print("Output   :", R)
    print("Mode     :", "full report set" if args.all else "two deliverable CSVs only")

    recs = load_manifest(args.manifest)
    runs = build_runs(recs)
    names, pairs = pairwise(runs)
    pstats, byrel = path_stats(recs)

    # annotations
    annotated, singles = [], []
    mech_counts = collections.Counter()
    for p in pstats:
        cls = mechanism(p["relpath"], p["category"])
        mech_counts[cls] += 1
        role, why, ev = describe(p["relpath"], p["category"], cls)
        rec = dict(p)
        rec.update({"mechanism": cls, "mechanism_label": MECH_LABEL[cls],
                    "file_role": role, "why_different": why, "evidence": ev})
        if cls == "E":
            singles.append(rec)
        elif cls != "-":
            annotated.append(rec)
    annotated.sort(key=lambda r: (r["mechanism"], r["relpath"]))
    singles.sort(key=lambda r: r["relpath"])

    # ---- Default deliverables: two CSVs, no numeric prefix ----
    write_csv(os.path.join(R, "run_pairwise_diff.csv"), pairs,
              ["run_a", "run_b", "series_a", "series_b", "n_files_a", "n_files_b",
               "n_common", "same", "diff", "only_a", "only_b", "union", "diff_rate", "jaccard"])
    write_csv(os.path.join(R, "differing_files_annotated.csv"), annotated,
              ["relpath", "top_dir", "ext", "n_runs", "n_hashes", "category", "mechanism",
               "mechanism_label", "file_role", "why_different", "evidence"])

    # ---- Extended report set (optional) ----
    sums = run_summary(names, pairs)
    if args.all:
        write_csv(os.path.join(R, "02_run_summary.csv"), sums,
                  ["run", "series", "n_pairs", "mean_diff", "min_diff", "max_diff",
                   "mean_same", "mean_jaccard"])
        write_csv(os.path.join(R, "03_path_comparison.csv"), pstats,
                  ["relpath", "top_dir", "ext", "n_runs", "n_hashes", "category", "hash_group_sizes"])

        # 05 mechanism summary
        ms = []
        for k in "ABCDE":
            ms.append({"mechanism": k, "label": MECH_LABEL[k],
                       "n_paths": mech_counts.get(k, 0),
                       "note": "counted in same-path comparisons" if k in "ABCD"
                               else "single-side unique; counted in Jaccard, not in diff"})
        ms.append({"mechanism": "-", "label": MECH_LABEL["-"],
                   "n_paths": mech_counts.get("-", 0),
                   "note": "identical hashes in 20/20 runs"})
        write_csv(os.path.join(R, "05_mechanism_summary.csv"), ms,
                  ["mechanism", "label", "n_paths", "note"])

        # 06 content evidence
        ev_lines = content_evidence(None if args.no_content else args.runs_root, names, pstats)
        w(os.path.join(R, "06_content_evidence.txt"), "\n".join(ev_lines) + "\n")

        # 07 run output dirs
        dirrows = []
        if not args.no_content and os.path.isdir(args.runs_root):
            for r in names:
                p = os.path.join(args.runs_root, r, "04_parameters",
                                 "pathway_enrichment_parameters.json")
                try:
                    j = json.load(open(p, encoding="utf-8-sig"))
                    m = re.search(r"(20260810_\d+)", j.get("input_file", ""))
                    dirrows.append({"run": r, "series": series_of(r),
                                    "output_dir_stamp": m.group(1) if m else "?",
                                    "input_file": j.get("input_file", "")})
                except Exception as e:
                    dirrows.append({"run": r, "series": series_of(r),
                                    "output_dir_stamp": "ERR", "input_file": str(e)})
        else:
            for r in names:
                dirrows.append({"run": r, "series": series_of(r),
                                "output_dir_stamp": "SKIPPED", "input_file": ""})
        write_csv(os.path.join(R, "07_run_output_dirs.csv"), dirrows,
                  ["run", "series", "output_dir_stamp", "input_file"])

        # 08 20x20 diff matrix
        mat = {n: {m: "" for m in names} for n in names}
        for p in pairs:
            mat[p["run_a"]][p["run_b"]] = p["diff"]
            mat[p["run_b"]][p["run_a"]] = p["diff"]
        mrows = [{"run": n, **{m: mat[n][m] for m in names}} for n in names]
        write_csv(os.path.join(R, "08_diff_matrix.csv"), mrows, ["run"] + names)

        # 09 report
        report = build_report(recs, runs, names, pairs, pstats, mech_counts,
                              annotated, singles, sums)
        w(os.path.join(R, "09_report.md"), report)

    # ---- Consistency checks (always computed and printed) ----
    cats = collections.Counter(p["category"] for p in pstats)
    dcount = collections.Counter(p["diff"] for p in pairs)
    checks = [
        ("records", len(recs), 4540),
        ("runs", len(runs), 20),
        ("files per run (all equal)", len(set(len(v) for v in runs.values())), 1),
        ("pairs", len(pairs), 190),
        ("unique relpaths", len(pstats), 303),
        ("all_pairs_identical", cats["all_pairs_identical"], 144),
        ("all_pairs_differ", cats["all_pairs_differ"], 77),
        ("partially_differ", cats["partially_differ"], 2),
        ("single_run_only", cats["single_run_only"], 80),
        ("annotated differing files", len(annotated), 79),
        ("mechanism A/B/C/D", [mech_counts.get(k, 0) for k in "ABCD"], [47, 16, 14, 2]),
    ]
    sl = ["AMORA 20-run hash analysis - summary",
          "Generated: %s" % datetime.now().strftime("%Y-%m-%d %H:%M:%S"),
          "Manifest : %s" % args.manifest,
          "Runs root: %s" % ("(skipped)" if args.no_content else args.runs_root),
          "=" * 70, ""]
    for label, got, exp in checks:
        sl.append("%-32s %-24s expected %-18s %s" %
                  (label, str(got), str(exp), "OK" if str(got) == str(exp) else "CHECK"))
    sl += ["", "Pairwise diff distribution: %s" % dict(sorted(dcount.items())),
           "mean same / diff: %.2f / %.2f" % (
               sum(p["same"] for p in pairs) / len(pairs),
               sum(p["diff"] for p in pairs) / len(pairs)),
           "mean diff_rate: %.2f%%" % (sum(p["diff_rate"] for p in pairs) / len(pairs) * 100),
           "mean jaccard: %.4f" % (sum(p["jaccard"] for p in pairs) / len(pairs)),
           "", "Outputs: %s" % (
               "full report set plus the two CSVs in " + R if args.all
               else "run_pairwise_diff.csv, differing_files_annotated.csv in " + R)]
    if args.all:
        w(os.path.join(R, "00_summary.txt"), "\n".join(sl) + "\n")

    print("\n".join(sl[5:]))
    print("\nDone. Results in", R)


if __name__ == "__main__":
    main()
```
