## Additional file 3 for "AMORA: a controlled AI agent for traceable multi-omics analysis": build_agent_sha256sums.py

```
#!/usr/bin/env python3
# -*- coding: utf-8 -*-
"""build_agent_sha256sums.py

Regenerate or verify the seven per-agent SHA256SUMS checksum files of
Supplementary File 4 (Runs_7_Agents/Hash). Standard library only; no
third-party dependencies.

Byte format is identical for all seven files::

    <64 lowercase hex>  <relative/path/with/forward/slashes>

Properties
---------
* LF line endings, UTF-8, no BOM, exactly two spaces between hash and path.
* Rows sorted lexicographically by relative path.
* Paths are relative to each agent's own run root (no agent-name prefix),
  as in the original AMORA SHA256SUMS.txt. To verify, run from that agent's
  run root (the folder holding DeepSeek-v* and GPT-* run folders).
* Every stored file of the agent's 20 runs is included, without filtering.
* File names are kept exactly as on disk, including non-ASCII characters.

Naming (current delivery)
-------------------------
All seven agents are named ``SHA256SUMS_<Agent>.txt``, including AMORA:
SHA256SUMS_AMORA.txt, SHA256SUMS_BioClaw.txt, SHA256SUMS_BioMedAgent.txt,
SHA256SUMS_Biomni.txt, SHA256SUMS_K-Dense-AI.txt,
SHA256SUMS_medical-research-skills.txt and SHA256SUMS_omicOS.txt.
The earlier AMORA name ``SHA256SUMS.txt`` is still present in the D-drive
mirror and in the full-archive root; ``--legacy-amora-name`` emits that name.

Examples
--------
Regenerate all seven into a temporary folder and compare byte-for-byte with
the delivered files without touching them::

    python build_agent_sha256sums.py ^
        --archive "D:\\supplementary file\\Supplementary file4\\Repeated_Runs_7_Agents" ^
        --out "C:\\temp\\regen" ^
        --compare-with "F:\\supplementary file\\supplementary file4\\Runs_7_Agents\\Hash"

Verify the delivered checksum files in place (recomputes every hash)::

    python build_agent_sha256sums.py ^
        --archive "D:\\supplementary file\\Supplementary file4\\Repeated_Runs_7_Agents" ^
        --out "F:\\supplementary file\\supplementary file4\\Runs_7_Agents\\Hash" ^
        --verify
"""
import argparse
import hashlib
import os
import re
import sys

DEFAULT_ARCHIVE = r"D:\supplementary file\Supplementary file4\Repeated_Runs_7_Agents"
AMORA = "AMORA"
COMPARATORS = [
    "BioClaw",
    "BioMedAgent",
    "Biomni",
    "K-Dense-AI",
    "medical-research-skills",
    "omicOS",
]
ALL_AGENTS = [AMORA] + COMPARATORS
CHUNK = 1 << 20
LINE_RE = re.compile(r"^([0-9a-f]{64})  (.+)$")


def sha256_of(path):
    """Stream a file through SHA-256 so large run outputs do not fill memory."""
    h = hashlib.sha256()
    with open(path, "rb") as fh:
        for block in iter(lambda: fh.read(CHUNK), b""):
            h.update(block)
    return h.hexdigest()


def filename_for(agent, legacy_amora=False):
    if agent == AMORA and legacy_amora:
        return "SHA256SUMS.txt"
    return "SHA256SUMS_%s.txt" % agent


def collect(archive, agent):
    """Return (sorted [(relpath, hash)], errors) for one agent's run root."""
    root = os.path.join(archive, agent)
    rows = []
    errors = []

    def on_walk_error(exc):
        errors.append("walk: %s" % exc)

    if not os.path.isdir(root):
        return rows, ["missing agent root: %s" % root]
    for dirpath, dirnames, filenames in os.walk(root, onerror=on_walk_error):
        for name in filenames:
            fp = os.path.join(dirpath, name)
            rel = os.path.relpath(fp, root).replace(os.sep, "/")
            try:
                rows.append((rel, sha256_of(fp)))
            except OSError as exc:
                errors.append("read: %s (%s)" % (rel, exc))
    rows.sort(key=lambda x: x[0])
    return rows, errors


def write_checksums(dest, rows):
    """Write in the delivered byte format (LF, UTF-8, no BOM)."""
    with open(dest, "w", encoding="utf-8", newline="\n") as fh:
        for rel, h in rows:
            fh.write("%s  %s\n" % (h, rel))


def compare_bytes(a, b):
    with open(a, "rb") as fa, open(b, "rb") as fb:
        return fa.read() == fb.read()


def verify(archive, agent, src):
    """Recompute every hash in src; return (n, ok, bad, missing, malformed)."""
    root = os.path.join(archive, agent)
    with open(src, "rb") as fh:
        raw = fh.read()
    if raw[:3] == b"\xef\xbb\xbf":
        return 0, 0, 0, 0, 1
    if b"\r" in raw:
        return 0, 0, 0, 0, 1
    lines = raw.decode("utf-8").split("\n")
    if lines and lines[-1] == "":
        lines.pop()
    n = ok = bad = missing = malformed = 0
    for line in lines:
        n += 1
        m = LINE_RE.match(line)
        if not m:
            malformed += 1
            continue
        expected, rel = m.group(1), m.group(2)
        fp = os.path.join(root, *rel.split("/"))
        if not os.path.isfile(fp):
            missing += 1
            continue
        try:
            if sha256_of(fp) == expected:
                ok += 1
            else:
                bad += 1
        except OSError:
            missing += 1
    return n, ok, bad, missing, malformed


def main(argv=None):
    ap = argparse.ArgumentParser(
        description="Regenerate or verify Supplementary File 4 agent checksum files."
    )
    ap.add_argument("--archive", default=DEFAULT_ARCHIVE,
                    help="root holding the 7 agent folders x 20 run folders")
    ap.add_argument("--out", default=".", help="output / verification directory")
    ap.add_argument("--agents", default=",".join(ALL_AGENTS),
                    help="comma-separated agent names (default: all seven)")
    ap.add_argument("--exclude-amora", action="store_true",
                    help="skip AMORA (generate only the six comparator agents)")
    ap.add_argument("--legacy-amora-name", action="store_true",
                    help="emit AMORA as SHA256SUMS.txt instead of SHA256SUMS_AMORA.txt")
    ap.add_argument("--verify", action="store_true",
                    help="verify existing checksum files in --out instead of writing")
    ap.add_argument("--compare-with", default=None,
                    help="after writing, compare byte-for-byte with same-named "
                         "files in this directory")
    args = ap.parse_args(argv)

    agents = [a.strip() for a in args.agents.split(",") if a.strip()]
    if args.exclude_amora:
        agents = [a for a in agents if a != AMORA]
    os.makedirs(args.out, exist_ok=True)

    overall = True
    for agent in agents:
        fname = filename_for(agent, args.legacy_amora_name)
        dest = os.path.join(args.out, fname)
        if args.verify:
            if not os.path.isfile(dest):
                print("MISSING  %s" % dest)
                overall = False
                continue
            n, ok, bad, missing, malformed = verify(args.archive, agent, dest)
            good = (n > 0 and ok == n and bad == 0 and missing == 0 and malformed == 0)
            overall = overall and good
            print("VERIFY   %-38s rows=%-6d ok=%-6d bad=%-4d missing=%-4d malformed=%-3d %s"
                  % (fname, n, ok, bad, missing, malformed, "PASS" if good else "FAIL"))
            continue

        rows, errors = collect(args.archive, agent)
        if errors:
            overall = False
            for e in errors[:5]:
                print("ERROR    %s: %s" % (agent, e))
            if len(errors) > 5:
                print("ERROR    %s: %d more" % (agent, len(errors) - 5))
        write_checksums(dest, rows)
        nonascii = sum(1 for rel, _ in rows if not rel.isascii())
        line = ("WRITE    %-38s rows=%-6d bytes=%-9d non_ascii_paths=%-5d"
                % (fname, len(rows), os.path.getsize(dest), nonascii))
        if args.compare_with:
            ref = os.path.join(args.compare_with, fname)
            same = os.path.isfile(ref) and compare_bytes(dest, ref)
            overall = overall and same
            line += "  byte_identical_to_delivered=%s" % same
        print(line)

    print("RESULT   %s" % ("ALL PASS" if overall else "FAILURES PRESENT"))
    return 0 if overall else 1


if __name__ == "__main__":
    sys.exit(main())
```
