## Additional file 3 for "AMORA: a controlled AI agent for traceable multi-omics analysis": README.txt

SUPPLEMENTARY FILE 4 - SHA256SUMS BUILD SCRIPT PACKAGE
Package assembled 2026-11-27


1. What is in this package

  build_agent_sha256sums.py   regenerate / verify the seven per-agent checksum files
  README.txt                  this guide
  VERIFICATION.txt            the recorded byte-for-byte reproduction result
  checksums/                  byte-identical copies of the seven delivered
                              SHA256SUMS_<Agent>.txt files

The script uses the Python standard library only (Python 3.7+). It does not
need numpy, pandas, R, gseapy or any other package.


2. The seven delivered checksum files

  File                                      Rows     Bytes
  SHA256SUMS_AMORA.txt                         4,540    680,664
  SHA256SUMS_BioClaw.txt                     1,408    199,375
  SHA256SUMS_BioMedAgent.txt                 1,200    151,470
  SHA256SUMS_Biomni.txt                      1,993    230,935
  SHA256SUMS_K-Dense-AI.txt                 14,826  2,280,340
  SHA256SUMS_medical-research-skills.txt     1,727    214,749
  SHA256SUMS_omicOS.txt                      1,085    120,402
  TOTAL                                     26,779  3,877,935

All seven live in F:/supplementary file/supplementary file4/Runs_7_Agents/Hash/
and share the naming rule SHA256SUMS_<Agent>.txt. The earlier AMORA name
SHA256SUMS.txt is retained only in the D-drive mirror
(D:/ultra supplementary file/supplementary file4/Runs_7_Agents/) and in the
full-archive root (D:/supplementary file/Supplementary file4/
Repeated_Runs_7_Agents/); its bytes are identical to SHA256SUMS_AMORA.txt.
Use --legacy-amora-name to emit that older file name.


3. Source data

  D:/supplementary file/Supplementary file4/Repeated_Runs_7_Agents/
    AMORA/, BioClaw/, BioMedAgent/, Biomni/, K-Dense-AI/,
    medical-research-skills/, omicOS/
    7 agents x 20 run folders = 140 stored runs, about 25 GiB total.

The F-drive delivery package does not contain these run files. The checksum
files are an integrity record of the full archive, so sha256sum -c must be run
from the corresponding agent's run root (the folder holding DeepSeek-v* and
GPT-* run folders), or --archive must point at the archive root.


4. Byte format, identical for all seven files

  <64 lowercase hex><two spaces><relative path with forward slashes>

  * LF line endings, UTF-8, no BOM.
  * Exactly two spaces between the hash and the path.
  * Rows sorted lexicographically by relative path.
  * Paths are relative to each agent's own run root, with no agent-name
    prefix, matching the original AMORA SHA256SUMS.txt.
  * Every stored file of the 20 runs is included; nothing is filtered,
    skipped, renamed or normalised.

Three of the files contain non-ASCII paths that must be kept exactly as on
disk for sha256sum -c to resolve them: BioClaw 268 rows, Biomni 30 rows and
medical-research-skills 3 rows (Chinese directory/file names and a private-use
colon character). These three files are therefore UTF-8 rather than pure
ASCII. The other four are pure ASCII.

Run-folder labels are recorded as-is: omicOS uses GPT-v8 / GPT-v9 (no "5.6"),
BioClaw has DeepSeeK-v7, and BioMedAgent has deepseek-v7 and GPT-5.6-sol-v9.
No label normalisation was applied.


5. Usage

Regenerate all seven into a temporary folder and compare byte-for-byte with
the delivered files WITHOUT touching them:

  python build_agent_sha256sums.py ^
      --archive "D:\supplementary file\Supplementary file4\Repeated_Runs_7_Agents" ^
      --out "C:\temp\regen" ^
      --compare-with "F:\supplementary file\supplementary file4\Runs_7_Agents\Hash"

Verify the delivered files in place (recomputes every hash, read-only):

  python build_agent_sha256sums.py ^
      --archive "D:\supplementary file\Supplementary file4\Repeated_Runs_7_Agents" ^
      --out "F:\supplementary file\supplementary file4\Runs_7_Agents\Hash" ^
      --verify

Options:
  --archive PATH         root holding the 7 agent folders (default: the path above)
  --out PATH             output or verification directory (default: current folder)
  --agents A,B,...       comma-separated subset of agent names
  --exclude-amora          generate only the six comparator agents
  --legacy-amora-name      emit AMORA as SHA256SUMS.txt instead of SHA256SUMS_AMORA.txt
  --verify               verify existing files instead of writing
  --compare-with PATH    byte-compare freshly written files with this directory

Exit code is 0 only when every requested agent passes. In --verify mode a PASS
requires every listed hash to match, with no missing files, no malformed rows,
no CR bytes and no BOM.

The script never modifies, renames or deletes any run file. It only reads the
archive and writes the seven checksum files into --out.


6. Reproduction result

See VERIFICATION.txt for the exact command, the per-file byte comparison and
the aggregate result recorded when this package was assembled.
