## Additional file 3 for "AMORA: a controlled AI agent for traceable multi-omics analysis": VERIFICATION.txt

REPRODUCTION VERIFICATION - 2026-11-27
======================================

Command (Windows, Python 3.x, standard library only):

  python build_agent_sha256sums.py ^
      --archive "D:\supplementary file\Supplementary file4\Repeated_Runs_7_Agents" ^
      --out "<temporary regeneration folder>" ^
      --compare-with "F:\supplementary file\supplementary file4\Runs_7_Agents\Hash"

The script regenerated all seven checksum files from the 140 original run
folders (about 25 GiB) and compared each output byte-for-byte with the
corresponding delivered file. Runtime: 10 min 47 s.

  File                                      Rows     Bytes   Byte-identical
  SHA256SUMS_AMORA.txt                         4,540    680,664   True
  SHA256SUMS_BioClaw.txt                     1,408    199,375   True
  SHA256SUMS_BioMedAgent.txt                 1,200    151,470   True
  SHA256SUMS_Biomni.txt                      1,993    230,935   True
  SHA256SUMS_K-Dense-AI.txt                 14,826  2,280,340   True
  SHA256SUMS_medical-research-skills.txt     1,727    214,749   True
  SHA256SUMS_omicOS.txt                      1,085    120,402   True
  TOTAL                                     26,779  3,877,935   7 / 7

  RESULT: ALL PASS

Checks performed on the delivered files:

  * every row matches ^[0-9a-f]{64}<two spaces><path>$;
  * rows are strictly sorted by relative path;
  * LF only, UTF-8, no BOM, no CR byte;
  * the row count equals the number of files on disk for that agent
    (all rows present, none filtered, none invented);
  * every listed path resolves inside that agent's run root;
  * spot re-hashes: 20 rows per agent during generation and 10 rows per agent
    after copying to the delivery folder, all matched;
  * SHA256SUMS_AMORA.txt is byte-identical to the earlier SHA256SUMS.txt still
    present in the D-drive mirror and in the full-archive root
    (SHA-256 prefix dae9e4a0c35421c8).

No run file was created, renamed, modified or deleted during verification.
The script only reads the archive and writes checksum files into --out.
