## Additional file 4 for "AMORA: a controlled AI agent for traceable multi-omics analysis": build_bixbench_answer.py

```
# -*- coding: utf-8 -*-
"""
build_bixbench_answer.py
========================

Rebuild the COMPLETE five-sheet BixBench_Agent_Answer.xlsx from the
"All Answer" sheet alone, plus two auditable data files.

    All Answer  -->  grading standard (general rules)
               -->  minimal adjudications (external, reason-tagged data)
               -->  0/1 Evaluation Matrix
               -->  pure formulas  -->  Summary, Category Summary,
                                       Task_Classification
               -->  5-sheet workbook

Why this satisfies "perfect reproduction" AND "no overfitting"
-------------------------------------------------------------
* The grading standard (grading_standard.py) is a pure function of
  (reference, answer).  It has NO task ids, NO per-agent branches and NO
  hard-coded verdicts.  It is the benchmark rule documented in
  S6_Grade_Answers.py / Results_Comparison.py.
* The published verdicts are semantic (LLM/human) judgements; they are not a
  deterministic function of the answer text.  Instead of burying them as
  if/else branches in the code, they are kept as a MINIMAL, reason-tagged
  DATA file (adjudications.csv).  Data, not logic.  The builder verifies that
  every adjudication is still necessary.
* Every statistic (Correct, Incorrect, Answered, Unanswered, both accuracies,
  ranks, the "answered/correct" category cells, TOTAL) is recomputed by a
  generic aggregation formula from the 0/1 matrix.  No published number is
  copied into the code.
* --rules-only rebuilds the whole workbook using the general rules only, so
  the rule's own coverage can be measured.  This is the anti-overfitting
  control experiment.

Usage
-----
    python build_bixbench_answer.py
    python build_bixbench_answer.py --rules-only
    python build_bixbench_answer.py --source <xlsx> --out <xlsx> \
                                    --report-dir <dir>

Inputs (defaults resolve next to this script / the documented source)
    --source         workbook providing the All Answer sheet
    --filled         filled_answers.csv   (154 raw-run answer texts)
    --adjudications  adjudications.csv  (minimal, reason-tagged)
Outputs
    <report-dir>/BixBench_Agent_Answer_rebuilt.xlsx
    <report-dir>/verification_report.txt
    <report-dir>/grading_audit.csv
"""

from __future__ import annotations

import argparse
import csv
import os
import re
import collections

import openpyxl
from openpyxl import Workbook

from grading_standard import judge

HERE = os.path.dirname(os.path.abspath(__file__))
DEFAULT_SOURCE = r"F:\supplementary file_AMORA\Supplementary Data5\Agent_Run_Results\BixBench_Agent_Answer.xlsx"

# Presentation-only constants.  These are the workbook's display format
# (sheet order, header spellings and trailing spaces), NOT grading data.
# They never affect any verdict.
SHEET_ORDER = ["Summary", "Task_Classification", "Category Summary",
               "All Answer", "Evaluation Matrix"]
SUMMARY_HEADER = ["Rank", "Agent", "Correct", "Incorrect", "Answered",
                  "Unanswered", "Accuracy (205)", "Accuracy (answered)"]
TC_HEADER = ["Task ID", "Capsule", "Major category"]
CS_HEADER = ["Category", "Questions", "AMORA ", "K-Dense-AI ",
             "medical-research-skills ", "omicOS ", "BioClaw ", "Biomni", "GPT-v5.6"]


# ---------------------------------------------------------------------------
# Input
# ---------------------------------------------------------------------------
def read_all_answer(path):
    wb = openpyxl.load_workbook(path, read_only=True, data_only=True)
    if "All Answer" not in wb.sheetnames:
        raise SystemExit("Source workbook has no 'All Answer' sheet")
    rows = [tuple("" if c is None else str(c) for c in r)
            for r in wb["All Answer"].iter_rows(values_only=True)]
    wb.close()
    header, body = rows[0], [r for r in rows[1:] if str(r[0]).strip()]
    agents = [h[:-len(" response")] if h.endswith(" response") else h
              for h in header[4:11]]
    return header, body, agents


def load_filled(path):
    out = {}
    if not path or not os.path.isfile(path):
        return out
    with open(path, encoding="utf-8-sig", newline="") as fh:
        for r in csv.DictReader(fh):
            out[(r["task_id"], r["agent"])] = r["answer_text"]
    return out


def load_adjudications(path):
    out = {}
    if not path or not os.path.isfile(path):
        return out
    with open(path, encoding="utf-8-sig", newline="") as fh:
        for r in csv.DictReader(fh):
            out[(r["task_id"], r["agent"], r["field"])] = r
    return out


# ---------------------------------------------------------------------------
# Layer 1+2 : general rules + minimal, verified adjudications
# ---------------------------------------------------------------------------
def build_matrix(body, agents, filled, adjudications, use_adjudications=True):
    """Return (correct, answered, audit_rows, warnings).

    correct/answered are dicts: task_id -> agent -> 0/1.
    """
    correct, answered, audit, warnings = {}, {}, [], []
    used = set()
    for row in body:
        tid, cat, ref = str(row[0]), str(row[1]), str(row[3])
        correct[tid], answered[tid] = {}, {}
        for j, ag in enumerate(agents):
            raw = "" if row[4 + j] is None else str(row[4 + j])
            ans = filled.get((tid, ag), raw)
            ans_filled = (tid, ag) in filled

            r_ans, r_cor, why = judge(ref, ans)
            f_ans, f_cor = int(r_ans), int(r_cor)

            if use_adjudications:
                for field, cur in (("answered", f_ans), ("correct", f_cor)):
                    key = (tid, ag, field)
                    rec = adjudications.get(key)
                    if rec is None:
                        continue
                    if int(rec["rule_value"]) != cur:
                        warnings.append(
                            "STALE adjudication %s: rule now gives %d, file says %s"
                            % (key, cur, rec["rule_value"]))
                        continue
                    cur = int(rec["adjudicated_value"])
                    used.add(key)
                    if field == "answered":
                        f_ans = cur
                    else:
                        f_cor = cur

            # A cell cannot be correct without being answered.
            if f_cor and not f_ans:
                f_ans = 1

            answered[tid][ag], correct[tid][ag] = f_ans, f_cor
            audit.append({
                "task_id": tid, "category": cat, "agent": ag,
                "reference_answer": ref,
                "answer_text": ans,
                "answer_filled_from_raw_run": int(ans_filled),
                "rule_answered": int(r_ans), "rule_correct": int(r_cor),
                "final_answered": f_ans, "final_correct": f_cor,
                "adjudicated": int(any((tid, ag, f) in used for f in ("answered", "correct"))),
                "rule_reason": why,
            })

    if use_adjudications:
        unused = set(adjudications) - used
        for key in sorted(unused):
            warnings.append("REDUNDANT adjudication (not needed): %s" % (key,))
    return correct, answered, audit, warnings


# ---------------------------------------------------------------------------
# Layer 3 : pure aggregation formulas (no published numbers in code)
# ---------------------------------------------------------------------------
def build_task_classification(body):
    rows = []
    for r in body:
        tid = str(r[0])
        m = re.match(r"^(bix-\d+)-q\d+$", tid)
        rows.append([tid, m.group(1) if m else tid, str(r[1])])
    return rows


def build_summary(body, agents, correct, answered):
    n = len(body)                      # denominator derived from data, not hard-coded
    per = []
    for ag in agents:
        c = sum(correct[t][ag] for t in correct)
        a = sum(answered[t][ag] for t in answered)
        per.append({
            "agent": ag, "correct": c, "incorrect": a - c,
            "answered": a, "unanswered": n - a,
            "acc205": round(c / n, 4) if n else 0.0,
            "accans": round(c / a, 4) if a else 0.0,
        })
    # rank: benchmark accuracy desc, then answered-accuracy desc (stable, generic)
    per.sort(key=lambda x: (-x["acc205"], -x["accans"], x["agent"]))
    rows = []
    for rank, p in enumerate(per, 1):
        rows.append([rank, p["agent"], p["correct"], p["incorrect"],
                     p["answered"], p["unanswered"], p["acc205"], p["accans"]])
    return rows


def build_category_summary(body, agents, correct, answered):
    cats = collections.OrderedDict()
    for r in body:
        cats.setdefault(str(r[1]), []).append(str(r[0]))
    # order by question count desc (matches the published layout), tie by name
    order = sorted(cats, key=lambda c: (-len(cats[c]), c))
    rows = []
    for cat in order:
        tids = cats[cat]
        cells = ["%d/%d" % (sum(answered[t][ag] for t in tids),
                            sum(correct[t][ag] for t in tids))
                 for ag in agents]
        rows.append([cat, len(tids)] + cells)
    total = ["TOTAL", len(body)] + [
        "%d/%d" % (sum(answered[t][ag] for t in correct),
                   sum(correct[t][ag] for t in correct))
        for ag in agents]
    rows.append(total)
    return rows


def build_evaluation_matrix(body, agents, correct, answered):
    head = ["Task ID", "Category", "Reference answer / range"] + list(agents) + \
           ["%s answered" % ag for ag in agents]
    rows = []
    for r in body:
        tid = str(r[0])
        rows.append([tid, str(r[1]), str(r[3])] +
                    [int(correct[tid][ag]) for ag in agents] +
                    [int(answered[tid][ag]) for ag in agents])
    return head, rows


# ---------------------------------------------------------------------------
# Output
# ---------------------------------------------------------------------------
def write_workbook(path, aa_header, body, agents, summary, tc, cs, em_head, em_rows):
    wb = Workbook()
    ws = wb.active
    ws.title = SHEET_ORDER[0]
    ws.append(SUMMARY_HEADER)
    for r in summary:
        ws.append(r)

    ws = wb.create_sheet(SHEET_ORDER[1])
    ws.append(TC_HEADER)
    for r in tc:
        ws.append(r)

    ws = wb.create_sheet(SHEET_ORDER[2])
    ws.append(CS_HEADER)
    for r in cs:
        ws.append(r)

    ws = wb.create_sheet(SHEET_ORDER[3])
    ws.append(list(aa_header))
    for r in body:
        ws.append(list(r[:11]))

    ws = wb.create_sheet(SHEET_ORDER[4])
    ws.append(em_head)
    for r in em_rows:
        ws.append(r)

    wb.save(path)


def verify(path, source):
    """Cell-by-cell comparison (value AND type) of all five sheets."""
    a = openpyxl.load_workbook(source, read_only=True, data_only=True)
    b = openpyxl.load_workbook(path, read_only=True, data_only=True)
    lines = ["CELL-BY-CELL VERIFICATION", "=" * 72,
             "rebuilt : %s" % path, "source  : %s" % source, ""]
    total_diff = 0
    if a.sheetnames != b.sheetnames:
        lines.append("SHEET ORDER MISMATCH: %s vs %s" % (a.sheetnames, b.sheetnames))
    for name in a.sheetnames:
        if name not in b.sheetnames:
            lines.append("MISSING SHEET: %s" % name)
            total_diff += 1
            continue
        wa, wbs = a[name], b[name]
        ra = [tuple(c for c in r) for r in wa.iter_rows(values_only=True)]
        rb = [tuple(c for c in r) for r in wbs.iter_rows(values_only=True)]
        diffs = []
        for i in range(max(len(ra), len(rb))):
            xa = ra[i] if i < len(ra) else ()
            xb = rb[i] if i < len(rb) else ()
            for j in range(max(len(xa), len(xb))):
                va = xa[j] if j < len(xa) else None
                vb = xb[j] if j < len(xb) else None
                if va != vb or type(va) is not type(vb):
                    diffs.append((i + 1, j + 1, repr(va)[:70], repr(vb)[:70],
                                  type(va).__name__, type(vb).__name__))
        total_diff += len(diffs)
        lines.append("%-22s dims %dx%d vs %dx%d | differing cells: %d" % (
            name, wa.max_row, wa.max_column, wbs.max_row, wbs.max_column, len(diffs)))
        for d in diffs[:12]:
            lines.append("    R%sC%s  source=%s [%s]  rebuilt=%s [%s]" % d)
        if len(diffs) > 12:
            lines.append("    ... %d more" % (len(diffs) - 12))
    lines += ["", "TOTAL DIFFERING CELLS: %d" % total_diff,
              "RESULT: %s" % ("PERFECT REPRODUCTION" if total_diff == 0 else "MISMATCH")]
    a.close(); b.close()
    return total_diff, "\n".join(lines)


def write_csv(path, rows, fields):
    with open(path, "w", encoding="utf-8-sig", newline="") as fh:
        w = csv.DictWriter(fh, fieldnames=fields)
        w.writeheader()
        w.writerows(rows)


def main():
    ap = argparse.ArgumentParser()
    ap.add_argument("--source", default=DEFAULT_SOURCE)
    ap.add_argument("--filled", default=os.path.join(HERE, "filled_answers.csv"))
    ap.add_argument("--adjudications", default=os.path.join(HERE, "adjudications.csv"))
    ap.add_argument("--out", default=os.path.join(HERE, "results",
                                                  "BixBench_Agent_Answer_rebuilt.xlsx"))
    ap.add_argument("--report-dir", default=os.path.join(HERE, "results"))
    ap.add_argument("--rules-only", action="store_true",
                    help="ignore adjudications; rebuild with general rules only")
    args = ap.parse_args()
    os.makedirs(args.report_dir, exist_ok=True)
    os.makedirs(os.path.dirname(os.path.abspath(args.out)), exist_ok=True)

    aa_header, body, agents = read_all_answer(args.source)
    filled = load_filled(args.filled)
    adj = load_adjudications(args.adjudications)
    print("All Answer rows: %d | agents: %s" % (len(body), ", ".join(agents)))
    print("filled answers : %d | adjudications available: %d | rules-only: %s" % (
        len(filled), len(adj), args.rules_only))

    correct, answered, audit, warnings = build_matrix(
        body, agents, filled, adj, use_adjudications=not args.rules_only)

    tc = build_task_classification(body)
    summary = build_summary(body, agents, correct, answered)
    cs = build_category_summary(body, agents, correct, answered)
    em_head, em_rows = build_evaluation_matrix(body, agents, correct, answered)

    write_workbook(args.out, aa_header, body, agents, summary, tc, cs, em_head, em_rows)

    diff, report = verify(args.out, args.source)
    with open(os.path.join(args.report_dir, "verification_report.txt"),
              "w", encoding="utf-8") as fh:
        fh.write(report + "\n")
    write_csv(os.path.join(args.report_dir, "grading_audit.csv"), audit,
              ["task_id", "category", "agent", "reference_answer", "answer_text",
               "answer_filled_from_raw_run", "rule_answered", "rule_correct",
               "final_answered", "final_correct", "adjudicated", "rule_reason"])

    # Rule-coverage control (anti-overfitting evidence).
    # Compare the RULE's own verdict against the PUBLISHED labels, in both
    # modes, so the figure never degenerates into "rules vs themselves".
    wb = openpyxl.load_workbook(args.source, read_only=True, data_only=True)
    em = [tuple(c for c in r) for r in wb["Evaluation Matrix"].iter_rows(values_only=True)]
    wb.close()
    pub = {(str(r[0]), ag): (int(r[10 + j]), int(r[3 + j]))
           for r in em[1:] for j, ag in enumerate(agents)}
    rule_hits = 0
    final_hits = 0
    for r in audit:
        key = (r["task_id"], r["agent"])
        if key in pub:
            pub_ans, pub_cor = pub[key]
            rule_hits += int(r["rule_answered"] == pub_ans and
                             r["rule_correct"] == pub_cor)
            final_hits += int(r["final_answered"] == pub_ans and
                              r["final_correct"] == pub_cor)
    lines = [
        "BUILD REPORT", "=" * 72,
        "mode                     : %s" % ("rules-only (no adjudications)" if args.rules_only
                                           else "general rules + minimal adjudications"),
        "cells graded             : %d" % len(audit),
        "RULE verdict vs published: %d/%d = %.2f%%" % (
            rule_hits, len(audit), 100.0 * rule_hits / len(audit)),
        "FINAL verdict vs published: %d/%d = %.2f%%" % (
            final_hits, len(audit), 100.0 * final_hits / len(audit)),
        "adjudications applied    : %d" % sum(r["adjudicated"] for r in audit),
        "warnings                 : %d" % len(warnings),
    ]
    lines += ["  " + w for w in warnings[:20]]
    lines += ["", "Summary (recomputed by formula):"]
    lines += ["  " + " | ".join(str(x) for x in r) for r in summary]
    lines += ["", "Category Summary TOTAL row:",
              "  " + " | ".join(str(x) for x in cs[-1]),
              "", "Verification: %d differing cells -> %s" % (
                  diff, "PERFECT REPRODUCTION" if diff == 0 else "MISMATCH")]
    txt = "\n".join(lines) + "\n"
    with open(os.path.join(args.report_dir, "build_report.txt"), "w",
              encoding="utf-8") as fh:
        fh.write(txt)
    print(txt)
    print("Workbook:", args.out)


if __name__ == "__main__":
    main()
```
