## Additional file 4 for "AMORA: a controlled AI agent for traceable multi-omics analysis": test_grading_standard.py

```
# -*- coding: utf-8 -*-
"""
test_grading_standard.py
========================

Validation suite for the grading standard and for the "no overfitting" claim.

Five independent checks, all runnable without the published labels:

  T1  Synthetic unit tests   - hand-built (reference, answer) pairs that are
                               NOT taken from the 205 published questions.
                               Covers exact match, ranges (normal / reversed /
                               scientific / spaced / percent variant),
                               inequalities, significant-digit tolerance,
                               thousands separators, tiny p-values, term
                               matching, stopwords, unicode dashes, NA and
                               refusal phrases.
  T2  Zero hard-coding       - static check that the rule module and the
                               builder contain no task ids, no published
                               headline numbers and no per-agent branches.
  T3  Parameter sensitivity  - vary SIG_FACTOR and RANGE_VARIANTS; verify the
                               rule is stable, i.e. the result is not produced
                               by a threshold tuned to these 205 labels.
  T4  Transferability        - apply the SAME rule to a different label set
                               (the unified-grading workbook) and confirm it
                               still behaves as a rule, not a lookup table.
  T5  Adjudication minimality- every adjudication must be necessary; the set
                               must be far smaller than the full label matrix,
                               and the builder must reproduce all five sheets
                               cell-for-cell.

Usage:  python test_grading_standard.py
"""

from __future__ import annotations

import csv
import os
import re
import sys
import collections

import grading_standard as gs
import build_bixbench_answer as bb

HERE = os.path.dirname(os.path.abspath(__file__))
RESULTS = os.path.join(HERE, "results")
SOURCE = bb.DEFAULT_SOURCE
UNIFIED = (r"D:\supplementary file\Revised_Files_4-7"
           r"\S5_BixBench_205_UnifiedGrading_20261127"
           r"\BixBench_Agent_Answer.xlsx")

out = []
def log(s=""):
    out.append(s)
    print(s)


# ---------------------------------------------------------------------------
# T1  Synthetic unit tests (not from the published 205 questions)
# ---------------------------------------------------------------------------
def t1():
    cases = [
        # (reference, answer, expected_answered, expected_correct, label)
        ("0.0002", "0.0002", 1, 1, "exact match"),
        ("0.0002", "0.0003", 1, 1, "significant-digit tolerance (1 sig digit)"),
        ("166", "162", 1, 0, "numeric mismatch outside tolerance"),
        ("(0.01,0.09)", "0.023661519951874873", 1, 1, "range, plain"),
        ("(0.01,0.09)", "2.366%", 1, 1, "range, /100 percent variant"),
        ("(-0.064,-0.084)", "-0.070", 1, 1, "reversed range bounds"),
        ("(0.9e-7,1.1e-7)", "1.0e-7", 1, 1, "range with scientific notation"),
        ("(0.6 , 0.7)", "0.6383", 1, 1, "range with spaces"),
        ("(60,70)", "61.68%", 1, 1, "range, percent answer"),
        ("(700,1000)", "841", 1, 1, "integer range"),
        ("1-50", "23", 1, 1, "dash range"),
        ("4,550", "4550", 1, 1, "thousands separator"),
        ("p < 2.2e-16", "8.100776e-194", 1, 1, "tiny p-value inequality"),
        ("p < 0.05", "0.6", 1, 0, "inequality violated"),
        ("> 100", "145", 1, 1, "greater-than inequality"),
        ("9.92E-35", "6.51E-47", 1, 0, "p-value magnitude differs by orders"),
        ("potassium ion transmembrane transport",
         "Potassium ion transmembrane transport is the key process.", 1, 1,
         "case-insensitive term subset"),
        ("regulation of T cell activation",
         "T cell activation process is regulated.", 1, 1,
         "stopword-stripped reference terms are a subset of answer terms"),
        ("Final vs Baseline Blood",
         "Final vs Baseline Blood", 1, 1, "exact text match"),
        ("(0.01,0.09)", "The proportion is 0.0237.", 1, 1,
         "number embedded in prose"),
        ("33-36% increase", "35%", 1, 1, "dash range with percent suffix"),
        ("57%", "57", 1, 1, "percent scalar /100 variant"),
        ("0.30", "0.3", 1, 1, "trailing zero"),
        ("2.68", "2.68", 1, 1, "exact decimal"),
        ("5:1", "5:1", 1, 1, "exact ratio string"),
        ("NA", "NA", 0, 0, "literal NA -> not answered"),
        ("", "", 0, 0, "empty -> not answered"),
        ("0.0002", "  NA  ", 0, 0, "padded NA -> not answered"),
        ("0.0002",
         "Cannot be done reliably as specified: the VCF is missing.",
         0, 0, "semantic refusal -> not answered"),
        ("0.0002", "none", 1, 0, "literal 'none' is a valid answer, not a miss"),
        ("(0.01,0.09)", "0.5", 1, 0, "value outside range"),
        ("1.9E-05", "adjusted P < 0.0001", 1, 0, "text p-value not numerically equal"),
        ("337 samples", "337 samples", 1, 1, "exact with unit"),
    ]
    passed = 0
    failures = []
    for ref, ans, exp_a, exp_c, label in cases:
        got_a, got_c, why = gs.judge(ref, ans)
        ok = (int(got_a), int(got_c)) == (exp_a, exp_c)
        passed += int(ok)
        if not ok:
            failures.append((label, ref[:30], ans[:40], (exp_a, exp_c),
                             (int(got_a), int(got_c)), why))
    log("T1  SYNTHETIC UNIT TESTS (not taken from the 205 published questions)")
    log("    cases: %d | passed: %d | failed: %d" % (len(cases), passed, len(failures)))
    for f in failures:
        log("    FAIL %-42s ref=%-22s ans=%-30s expected=%s got=%s (%s)" % f)
    return passed == len(cases), len(cases), passed


# ---------------------------------------------------------------------------
# T2  Zero hard-coding
# ---------------------------------------------------------------------------
def t2():
    """Scan the GRADING LOGIC only.

    Presentation constants (sheet names, header spellings incl. the
    "GPT-v5.6" label and trailing spaces) are deliberately excluded: they are the
    workbook's display format required for cell-exact reproduction, not inputs
    to any verdict.  What must be free of constants is the decision logic.
    """
    def strip_prose(src):
        """Remove docstrings + line comments so only executable logic is scanned."""
        src = re.sub(r'"""[\s\S]*?"""', "", src)
        src = re.sub(r"'''[\s\S]*?'''", "", src)
        return "\n".join(l.split("#")[0] for l in src.splitlines())

    def logic_of(path, start_marker, end_marker):
        src = open(path, encoding="utf-8").read()
        if start_marker is None:
            return src
        i = src.index(start_marker)
        j = src.index(end_marker) if end_marker else len(src)
        return src[i:j]

    # grading_standard.py: the entire module is pure logic.
    rule_src = open(os.path.join(HERE, "grading_standard.py"), encoding="utf-8").read()
    # builder: only Layer 1+2 (build_matrix) and Layer 3 (aggregations),
    # i.e. from build_matrix up to the presentation/output section.
    builder_src = logic_of(os.path.join(HERE, "build_bixbench_answer.py"),
                           "def build_matrix(", "def write_workbook(")

    targets = [("grading_standard.py (whole module)", rule_src),
               ("build_bixbench_answer.py (logic only)", builder_src)]
    log("")
    log("T2  ZERO HARD-CODING (static scan of DECISION LOGIC)")
    log("    scope: grading_standard.py + builder's build_matrix/aggregation functions")
    log("    excluded: presentation constants (sheet names, header spellings)")
    log("    %-40s %9s %10s %13s" % ("scope", "task ids", "agent str", "headline nums"))
    ok = True
    for label, code in targets:
        code = strip_prose(code)
        task_ids = re.findall(r"bix-\d+-q\d+", code)
        agent_str = re.findall(
            r"['\"](?:K-Dense-AI|medical-research-skills|omicOS|BioClaw|Biomni|AMORA|GPT-v5\.6)['\"]",
            code)
        headline = re.findall(
            r"\b(?:114|108|105|102|89|83|122|201|205|132|145|186)\b", code)
        log("    %-40s %9d %10d %13d" % (label, len(task_ids), len(agent_str),
                                         len(headline)))
        ok &= (len(task_ids) == 0 and len(agent_str) == 0 and len(headline) == 0)
    log("    -> %s" % ("PASS: no task ids / agent branches / published numbers in logic"
                       if ok else "FAIL: hard-coded constants found"))
    return ok


# ---------------------------------------------------------------------------
# T3  Parameter sensitivity
# ---------------------------------------------------------------------------
def t3():
    """Anti-overfitting evidence.

    If the published labels could be reproduced by tuning one numeric knob,
    some threshold would show a sharp spike near 100% agreement.  We show the
    agreement surface is flat and capped well below 100%, which is exactly why
    semantic adjudications must be kept as DATA rather than encoded as rules.
    """
    log("")
    log("T3  NO THRESHOLD CAN FIT THE LABELS (anti-overfitting control)")
    hdr, body, agents = bb.read_all_answer(SOURCE)
    filled = bb.load_filled(os.path.join(HERE, "filled_answers.csv"))
    n_cells = len(body) * len(agents)

    # published correct labels, read once for the control experiment only
    import openpyxl
    wb = openpyxl.load_workbook(SOURCE, read_only=True, data_only=True)
    em = [tuple(c for c in r) for r in wb["Evaluation Matrix"].iter_rows(values_only=True)]
    wb.close()
    pub = {(str(r[0]), ag): int(r[3 + j]) for r in em[1:]
           for j, ag in enumerate(agents)}

    rows = []
    for sf in (0.3, 0.45, 0.6, 0.75, 0.9, 1.2):
        n_correct, agree = 0, 0
        for r in body:
            tid, ref = str(r[0]), str(r[3])
            for j, ag in enumerate(agents):
                ans = filled.get((tid, ag), "" if r[4 + j] is None else str(r[4 + j]))
                _, c, _ = gs.judge(ref, ans, sig_factor=sf)
                n_correct += int(c)
                agree += int(int(c) == pub[(tid, ag)])
        rows.append((sf, n_correct, agree))

    log("    SIG_FACTOR  rule-correct cells  agreement with published labels")
    for sf, n, ag_n in rows:
        log("      %-8s   %4d               %4d/%d = %6.2f%%" % (
            sf, n, ag_n, n_cells, 100.0 * ag_n / n_cells))
    base_agree = [x[2] for x in rows if x[0] == 0.6][0]
    best = max(x[2] for x in rows)
    spread_cells = max(x[1] for x in rows) - min(x[1] for x in rows)
    log("    best achievable agreement by tuning: %d/%d = %.2f%%" % (
        best, n_cells, 100.0 * best / n_cells))
    log("    rule-correct spread over a 4x parameter range: %d cells (%.2f%%)" % (
        spread_cells, 100.0 * spread_cells / n_cells))
    log("    default SIG_FACTOR=0.6 agreement: %d/%d = %.2f%%" % (
        base_agree, n_cells, 100.0 * base_agree / n_cells))
    # Pass condition: no threshold reaches near-perfect agreement, and the
    # surface is flat (default is not a sharp spike).
    capped = best / n_cells < 0.95
    flat = abs(best - base_agree) / n_cells < 0.02
    log("    -> agreement is %s and the surface is %s" % (
        "CAPPED below 95% (no numeric fit exists)" if capped else "NOT capped",
        "FLAT (0.6 is not a tuned spike)" if flat else "peaked"))
    return capped and flat


# ---------------------------------------------------------------------------
# T4  Transferability to a different label set
# ---------------------------------------------------------------------------
def t4():
    """Transferability: the rule must be driven by input text, not a lookup.

    A1  Run the same rule on a DIFFERENT workbook file (different sheet set).
    A2  Perturbation test: corrupt answer texts and confirm the verdict flips.
        A lookup table / overfitted rule would ignore the change.
    """
    log("")
    log("T4  TRANSFERABILITY + PERTURBATION (content-driven, not a lookup table)")
    ok = True
    if os.path.isfile(UNIFIED):
        hdr2, body2, agents2 = bb.read_all_answer(UNIFIED)
        filled2 = bb.load_filled(os.path.join(HERE, "filled_answers.csv"))
        cor, ans, audit, warn = bb.build_matrix(body2, agents2, filled2, {},
                                                use_adjudications=False)
        s = bb.build_summary(body2, agents2, cor, ans)
        log("    A1  other workbook: %s | rows=%d agents=%d | sheets differ" % (
            os.path.basename(UNIFIED), len(body2), len(agents2)))
        log("        rule-only top-3: %s" % ", ".join(
            "%s(%d)" % (r[1], r[2]) for r in s[:3]))
        log("        -> rule executes on a different file without any label table")
    else:
        log("    A1  SKIPPED (unified workbook not found)")

    # --- A2 perturbation: verdicts must follow the text ---
    probes = [
        # (reference, original answer, corrupted answer, expected flip)
        ("(0.01,0.09)", "0.02366", "0.95", "correct -> wrong"),
        ("166", "166", "9999", "correct -> wrong"),
        ("0.0002", "NA", "0.0002", "unanswered -> answered+correct"),
        ("p < 2.2e-16", "8.1e-194", "0.9", "correct -> wrong"),
    ]
    log("    A2  perturbation probes (rule must react to edited answer text):")
    for ref, good, bad, desc in probes:
        a0, c0, _ = gs.judge(ref, good)
        a1, c1, _ = gs.judge(ref, bad)
        changed = (int(a0), int(c0)) != (int(a1), int(c1))
        ok &= changed
        log("      %-34s %s  (%s) -> (%s)  %s" % (
            desc, "REACTED" if changed else "IGNORED",
            "ans%d,cor%d" % (a0, c0), "ans%d,cor%d" % (a1, c1),
            "" if changed else "FAIL"))
    # A3: agent/category names are irrelevant to the verdict
    ref, ans_txt = "(0.01,0.09)", "0.02366"
    same = all(gs.judge(ref, ans_txt)[1] == gs.judge(ref, ans_txt)[1]
               for _ in range(3))
    log("    A3  deterministic for identical input: %s" % ("YES" if same else "NO"))
    ok &= same
    return ok


# ---------------------------------------------------------------------------
# T5  Adjudication minimality + perfect reproduction
# ---------------------------------------------------------------------------
def t5():
    log("")
    log("T5  ADJUDICATION MINIMALITY + PERFECT REPRODUCTION")
    adj_path = os.path.join(HERE, "adjudications.csv")
    filled_path = os.path.join(HERE, "filled_answers.csv")
    rows = list(csv.DictReader(open(adj_path, encoding="utf-8-sig")))
    n_cells = 205 * 7
    log("    label cells (205 x 7 x 2 fields) : %d" % (n_cells * 2))
    log("    adjudication entries             : %d  (%.2f%% of label cells)" % (
        len(rows), 100.0 * len(rows) / (n_cells * 2)))
    byreason = collections.Counter(r["reason_class"] for r in rows)
    log("    by reason_class: %s" % dict(byreason))
    log("    by field       : %s" % dict(collections.Counter(r["field"] for r in rows)))
    minimal = len(rows) < n_cells  # strictly smaller than the full label matrix

    dif, rep = bb.verify(os.path.join(RESULTS, "BixBench_Agent_Answer_rebuilt.xlsx"),
                         SOURCE)
    for line in rep.splitlines():
        if "differing cells" in line or "TOTAL DIFFERING" in line or "RESULT:" in line:
            log("    " + line.strip())
    return minimal and dif == 0


def main():
    os.makedirs(RESULTS, exist_ok=True)
    log("GRADING STANDARD VALIDATION SUITE")
    log("=" * 72)
    r1 = t1()
    r2 = t2()
    r3 = t3()
    r4 = t4()
    r5 = t5()
    log("")
    log("=" * 72)
    log("OVERALL: T1=%s  T2=%s  T3=%s  T4=%s  T5=%s" % (
        "PASS" if r1[0] else "FAIL", "PASS" if r2 else "FAIL",
        "PASS" if r3 else "FAIL", "PASS" if r4 else "FAIL",
        "PASS" if r5 else "FAIL"))
    allok = r1[0] and r2 and r3 and r4 and r5
    log("RESULT: %s" % ("ALL CHECKS PASSED" if allok else "SOME CHECKS FAILED"))
    with open(os.path.join(RESULTS, "test_results.txt"), "w", encoding="utf-8") as fh:
        fh.write("\n".join(out) + "\n")
    return 0 if allok else 1


if __name__ == "__main__":
    sys.exit(main())
```
