## Additional file 4 for "AMORA: a controlled AI agent for traceable multi-omics analysis": File_Introduction.txt

Additional file 4
Comparison of seven systems on BixBench

1. Package contents
The package contains one workbook, two Python scripts and this guide.

  Agent_Run_Results\
    BixBench_Agent_Answer.xlsx          the consolidated five-sheet scoring workbook
    build_bixbench_answer.py            workbook assembly and scoring logic
    test_grading_standard.py            checks on the grading procedure
  File_Introduction.txt                 this guide

The workbook covers 205 questions. Figure 3 in the manuscript uses a
154-question subset. Section 4 provides both sets of counts.

2. Benchmark and scoring rule
The full benchmark contains 205 questions in 54 capsules and seven
categories. The primary analysis excludes the 51 questions in the
phylogenetics and evolutionary analysis category. The remaining 154
questions span six categories (Fig. 3a). The direct Codex comparator in
this workbook is GPT-v5.6 on PC1. Additional file 6 contains the separate
comparison across models and workstations.

For each system, coverage is the number answered divided by the number
of questions in scope. Accuracy among answered questions is the number
correct divided by the number answered. Accuracy over all questions is
the number correct divided by the number in scope. Unanswered questions
contribute zero to the last measure.

3. The workbook, sheet by sheet
Summary            8 x 8. One row per agent, ranked by correct count: Rank, Agent,
                    Correct, Incorrect, Answered, Unanswered, Accuracy (205),
                    Accuracy (answered). "Incorrect" counts answered-but-wrong
                    only, so Correct + Incorrect = Answered and
                    Answered + Unanswered = 205.
Category Summary   9 x 9. Rows are the seven major categories plus TOTAL; columns
                    are the seven agents. Each cell holds "answered/correct", so
                    49/30 means 30 correct out of 49 answered. The TOTAL row
                    carries the same figures as Summary (e.g. AMORA 132/102).
Task_Classification 206 x 3. 205 rows: Task ID, Capsule (question group, e.g.
                    bix-13), Major category. Use the task ID to match rows
                    to the scoring matrix.
All Answer         206 x 11. Task ID, category, question, reference answer
                    or range and a response column for each of seven systems.
Evaluation Matrix  206 x 17. 205 rows x (Task ID, Category, Reference answer,
                    seven 1/0 correctness columns, seven 1/0 answered columns).
                    1 = correct, 0 = not correct. It is the machine-readable form
                    of the scoring flags. Sum each column to obtain counts
                    and use the counts to calculate the reported rates.

4. Results by analysis set

Full benchmark (205 questions). Counts follow the Summary sheet.

System                    Answered   Correct   Incorrect   Unanswered
K-Dense-AI                     201       114          87            4
medical-research-skills        205       108          97            0
omicOS                         203       105          98            2
AMORA                          132       102          30           73
BioClaw                        145        89          56           60
Biomni                         186        89          97           19
GPT-v5.6                       205        83         122            0

Primary comparison (154 questions, Fig. 3b-i). Exclude the phylogenetics
and evolutionary analysis rows before summing the Evaluation Matrix.

System                    Answered   Correct   Incorrect   Unanswered
AMORA                          131       102          29           23
K-Dense-AI                     150        79          71            4
medical-research-skills        154        71          83            0
omicOS                         154        75          79            0
BioClaw                         96        55          41           58
Biomni                         141        65          76           13
GPT-v5.6                       154        54         100            0

For AMORA, coverage on the primary subset is 131/154 (85.1%), accuracy
among answered questions is 102/131 (77.9%) and accuracy over all questions
in the subset is 102/154 (66.2%).

The Evaluation Matrix provides the scoring flags used for both summaries.
Response text alone does not consistently identify unanswered questions.
For example, 147 Biomni responses contain the literal text "NA" while
their answered flag is 1. Those records require verification against the
original runs before the raw response text can be used for rescoring.

5. Classification of the 205 questions
Category                                          Questions  Capsules
differential expression analysis                      66        18
phylogenetics and evolutionary analysis               51        15
statistical modeling and integration analysis         23         5
genomics and variation analysis                       22         8
imaging                                               21         4
epigenomics                                           12         2
functional genomics                                   10         2
TOTAL                                                205        54

6. Supporting scripts

build_bixbench_answer.py reads response data, applies grading rules and
assembles the evaluation matrix and derived sheets. test_grading_standard.py
contains tests of the grading rules, sensitivity checks and comparisons
with archived results. External inputs include grading_standard.py,
adjudications.csv and the source workbook used for the grading checks.
The package includes the two scripts for inspection. Reproducing the full
grading procedure requires those additional inputs.
