## Additional file 5 for "AMORA: a controlled AI agent for traceable multi-omics analysis": File_Introduction.txt

Additional file 5
Reproducibility of AMORA on BixBench across workstations and language models

1. Package contents

This package contains 16 files. Five workstation reports, two workbooks,
three CSV tables, three Python scripts, two R scripts and this guide are
organized as follows.

  5_Computer_Configuration/
    PC1/PC1info.txt
    PC2/PC2info.txt
    PC3/PC3info.txt
    PC4/PC4info.txt
    PC5/PC5info.txt
  Summary/
    BixBench_3_Different_Computer_Answer.xlsx
    BixBench_3_Same_Configuration_Computer_Answer.xlsx
    Bixbench_Question_Details.csv
    bixbench_error_attribution.csv
    Answers_Build.py
    Grade_Answers.py
    Different_Computer_Answer_Build.py
    classify_bixbench_questions.R
    bixbench_attribution.R
    Run Results/
      BixBench_fix_results.csv
  File_Introduction.txt

2. Study design

PC1, PC2 and PC3 have different hardware configurations. Each workstation
contributed 12 AMORA runs on the same 205 questions, three runs for each of
four model labels. The Summary sheet uses the following labels.

  Model label         Runs per workstation    Runs across PC1-PC3
  deepseek-v4-pro                        3                     9
  gpt-5.6-sol                            3                     9
  gpt-6-sol                              3                     9
  gpt-6.3-Astra                          3                     9
  Total                                 12                    36

PC4 and PC5 matched the configuration of PC1. Each contributed one run per
model (four runs each), giving eight runs beyond the 36 on PC1-PC3. The 20
answer columns in the matched-configuration workbook are 12 PC1 runs, four
PC4 runs and four PC5 runs; the PC1 columns are reused for comparison and
are counted only once. Additional file 6 describes the separate direct
Codex runs.

3. Workstation reports

Each PC folder contains a system information report for the corresponding
computer. Use the PC identifiers in the workbook headers to locate the
matching hardware and operating system information.

4. Workbooks and question-level records

BixBench_3_Different_Computer_Answer.xlsx contains four sheets. Dimensions
below include the header row.

  Summary (37 x 7) gives the computer, model, repetition and outcome counts
  for each of the 36 runs on PC1-PC3.

  Correct Answers (103 x 39) and Incorrect Answers (31 x 39) contain the
  question ID, category, reference answer and 36 answer columns. Each PC
  holds 12 columns, three runs for each of the four models; within each PC
  block the three GPT-v6.3-Astra columns come last. Individual repetitions
  are listed in Summary.

  Cannot Answer (74 x 9) lists 73 unanswered questions, the status of each
  workstation, one plain-language reason and the reason as recorded in each
  workstation's result file.

BixBench_3_Same_Configuration_Computer_Answer.xlsx contains all 205
questions in Sheet1 (206 x 23). The first three columns identify each
question and its reference answer. The remaining 20 columns compare PC1
(12 runs), PC4 (4 runs) and PC5 (4 runs) for the four models. Sheet2 and
Sheet3 are empty.

Bixbench_Question_Details.csv - one title line "Details of 205 Questions", one
header row and 205 bix-<capsule>-q<question> rows (UTF-8 BOM). Columns:
Question ID, Category, Question Type, Result Category, Explanation, R Result.
Result Category takes three values - Matched (102), Answered but Not Matched
(30) and Not Completed (73) - which partition the 205 tasks and correspond to
the Correct Answers, Incorrect Answers and Cannot Answer sheets of
BixBench_3_Different_Computer_Answer.xlsx. This is a question-level
classification of the 205 tasks, not an answer table, and it is not read by
the three Python scripts.

bixbench_error_attribution.csv - archived attribution of the 52 in-scope failed
or incomplete questions (the 103 non-Matched questions minus the 51
phylogenetics questions excluded by default). Its 14 columns record the source
score, one of five primary attributions, the detailed cause, the evidence level,
a review flag and a follow-up evidence path. The five attributions are Data,
resources or workflow dependencies (19), Question or reference mismatch (12),
Analysis or execution issues (9), Cause not established (8) and Multiple
contributing factors (4). follow_up_evidence_path is populated on ten rows
and points to the checks in section 7.

5. Supporting scripts

The three Python scripts document how archived run outputs were collected,
graded and arranged. They require original run directories or intermediate
files that are external to this package.

Answers_Build.py collects task IDs and answers from task_answers.csv files
and organizes them by run. It fixes the four model labels, three runs per
model on PC1-PC3 and one run per model on PC4-PC5, and writes one answer
column per run. An explicit --out CSV path is required; --force replaces an
existing file.

Grade_Answers.py compares responses with reference values using exact string,
numeric tolerance, range, inequality and text-term matching rules. It also
records the two documented manual adjudications (bix-49-q1 and bix-29-q4).

Different_Computer_Answer_Build.py builds
BixBench_3_Different_Computer_Answer.xlsx from the 36 PC1-PC3 runs. It
reads question IDs, categories and reference answers from
BixBench_3_Same_Configuration_Computer_Answer.xlsx, grades each run through
Grade_Answers.py, and writes the four sheets including the plain-language
reasons for unanswered questions. The archived workbook, when present, is
used only for comparison; --out is required and --force replaces an existing
file. Answers_Build.py and Grade_Answers.py must sit alongside it.

classify_bixbench_questions.R - reproduces (or reviews) the Category labels of
the 205 questions by ordered keyword rules. Usage: Rscript
classify_bixbench_questions.R --input Q.csv --output P.csv
[--labels L.csv] [--audit A.csv] [--mode baseline|review]. Base R; readxl is
needed only for XLSX input.

bixbench_attribution.R - evidence-based attribution of the non-Matched questions
into five primary groups (for example "Data, resources or workflow dependencies"
or "Question or reference mismatch"), keeping the detailed cause codes. Usage:
Rscript bixbench_attribution.R --input DETAILS.csv --output FAILURES.csv
[--evidence E.csv] [--report R.md] [--full S.csv]. It keeps the source scores,
excludes a chosen category (default phylogenetics), and writes a failures CSV,
a scope CSV and a Markdown report. The corresponding archived table is
bixbench_error_attribution.csv (section 4). Base R only.

6. Reading the reproducibility results

Each of the 36 Summary rows records 132 answered questions, 102 correct
answers, 30 incorrect answers and 73 unanswered questions out of 205.
Excluding the 51 phylogenetics and evolutionary analysis questions leaves
131 answered, 102 correct, 29 incorrect and 23 unanswered out of 154, as
in the primary analysis in Additional file 4.

Within each workstation the 12 displayed answer columns agree across the
four models and three repetitions for every answered question. Across
PC1-PC3, 127 of the 131 answered questions in the primary subset have the
same answer. The four differences are in bix-3. The values in the table
follow the order of the workbook columns.

Question     PC1                PC2                PC3
bix-3-q1     833                841                843
bix-3-q2     (0.0307, 0.0351)   (0.0310, 0.0354)   (0.0311, 0.0355)
bix-3-q3     773                767                768
bix-3-q4     421                429                425

All four questions are on the Correct Answers sheet. The differences
therefore leave the scoring verdicts unchanged. In the separate comparison
of PC1, PC4 and PC5, all 20 answer columns agree for all 205 task IDs.

7. Follow-up checks of pathway resources

Summary/Run Results/BixBench_fix_results.csv holds ten follow-up records,
five for questions first classified as "Answered but Not Matched" and five
for "Not Completed". Its eight columns give the question ID, original result,
reference answer, follow-up answer, match basis, evidence type, change tested
and interpretation. Seven answers match the reference exactly at reference
precision and bix-24-q2 is an exact match; bix-24-q1 matches the same term
with its GO identifier (canonical glycolysis, GO:0061621) and bix-32-q3
matches the same two terms (Ribosome; Riboflavin metabolism). Evidence types
are Python (2), AMORA Agent (6) and AMORA statistical module (2). The ten
non-empty follow_up_evidence_path entries in bixbench_error_attribution.csv
refer to these checks. They are separate from the benchmark runs and do not
alter the scores. The package contains this one summary table only.
