## Additional file 5 for "AMORA: a controlled AI agent for traceable multi-omics analysis": Answers_Build.py

```
# -*- coding: utf-8 -*-
"""Collect Supplementary Data4 answers for Grade_Answers.py.

PC1-PC3 have three runs per model. PC4-PC5 have one run per model.
Only the answer field is used for grading. Blank answers stay blank.
An explicit --out CSV path is required. Use --force to replace an existing CSV.
"""
import argparse
import csv
from pathlib import Path
import re
from typing import NamedTuple

HERE = Path(__file__).resolve().parent
DIFFERENT_PCS = ("PC1", "PC2", "PC3")
ALL_PCS = DIFFERENT_PCS + ("PC4", "PC5")
# Directory token -> (answer column label, Summary sheet model name).
MODELS = {
    "DeepSeekv4-pro": ("DeepSeek-v4-pro", "deepseek-v4-pro"),
    "GPTv5.6": ("GPT-5.6-sol", "gpt-5.6-sol"),
    "GPTv6": ("GPT-v6-sol", "gpt-6-sol"),
    "GPTv6.3": ("GPT-v6.3-Astra", "gpt-6.3-Astra"),
}
TASK_COUNT = 205
TASK_ID = re.compile(r"bix-(\d+)-q(\d+)")


class Run(NamedTuple):
    pc: str
    model: str
    version: int

    @property
    def label(self):
        return f"{self.pc} {MODELS[self.model][0]} (run {self.version})"

    def source(self, root):
        suffix = f"_v{self.version}" if self.pc in DIFFERENT_PCS else ""
        base = Path(root) / self.pc / f"{self.pc}_{self.model}{suffix}"
        # PC3_GPTv5.6_v3 stores its collection one level deeper.
        candidates = [d / "02_results" / "task_answers.csv" for d in (base, base / "gpt3")]
        found = [path for path in candidates if path.is_file()]
        if len(found) != 1:
            raise ValueError(f"{self.label}: expected one task_answers.csv under {base}, found {len(found)}")
        return found[0]


def iter_runs(pcs=ALL_PCS):
    for pc in pcs:
        for model in MODELS:
            for version in ((1, 2, 3) if pc in DIFFERENT_PCS else (1,)):
                yield Run(pc, model, version)


def task_key(tid):
    match = TASK_ID.fullmatch(tid)
    if not match:
        raise ValueError(f"Invalid question ID: {tid!r}")
    return tuple(map(int, match.groups()))


def load_run(path, fields=("answer",)):
    rows = {}
    with open(path, encoding="utf-8-sig", newline="") as fh:
        reader = csv.DictReader(fh)
        missing = {"task_id", *fields}.difference(reader.fieldnames or [])
        if missing:
            raise ValueError(f"{path}: missing columns {sorted(missing)}")
        for row in reader:
            tid = (row["task_id"] or "").strip()
            if not TASK_ID.fullmatch(tid) or tid in rows:
                raise ValueError(f"{path}: invalid or duplicate task ID {tid!r}")
            if any(row[key] is None for key in fields):
                raise ValueError(f"{path}: incomplete record for {tid}")
            rows[tid] = {key: row[key].strip() for key in fields}
    if len(rows) != TASK_COUNT:
        raise ValueError(f"{path}: expected {TASK_COUNT} tasks, found {len(rows)}")
    return rows


def load_runs(root, pcs=ALL_PCS, expected_ids=None, fields=("answer",)):
    runs = {}
    for run in iter_runs(pcs):
        rows = load_run(run.source(root), fields)
        if expected_ids is None:
            expected_ids = set(rows)
        if rows.keys() != expected_ids:
            raise ValueError(f"{run.label}: inconsistent IDs, missing {sorted(expected_ids - rows.keys())}, "
                             f"extra {sorted(rows.keys() - expected_ids)}")
        runs[run] = rows
    return runs


def check_output(path, extension, force, inputs):
    if path.suffix.lower() != extension:
        raise ValueError(f"Output must have extension {extension}")
    if path.exists():
        if not force:
            raise ValueError(f"{path} exists. Choose another path or specify --force.")
        if any(path.samefile(src) for src in inputs):
            raise ValueError(f"Cannot overwrite an input file: {path}")


def main():
    parser = argparse.ArgumentParser(description=__doc__)
    parser.add_argument("--root", type=Path, default=HERE.parent)
    parser.add_argument("--out", type=Path, required=True, help="Destination CSV, e.g. AMORA_Answers_Table.csv")
    parser.add_argument("--force", action="store_true")
    args = parser.parse_args()
    try:
        check_output(args.out, ".csv", args.force, (run.source(args.root) for run in iter_runs()))
        runs = load_runs(args.root)
        ids = sorted(next(iter(runs.values())), key=task_key)
        with args.out.open("w" if args.force else "x", encoding="utf-8", newline="") as fh:
            writer = csv.writer(fh)
            writer.writerow(["Question ID"] + [run.label for run in runs])
            for tid in ids:
                writer.writerow([tid] + [rows[tid]["answer"] for rows in runs.values()])
    except (OSError, ValueError, csv.Error) as exc:
        parser.error(str(exc))
    print(f"Saved {len(ids)} questions and {len(runs)} runs to {args.out}")


if __name__ == "__main__":
    main()
```
