## Additional file 5 for "AMORA: a controlled AI agent for traceable multi-omics analysis": bixbench_attribution.R

```
# Evidence-based attribution of BixBench failures. Source scores are preserved.
# See: Rscript bixbench_attribution_v2.R --help
#
# Primary attribution groups related evidence codes for the output and report.
# Detailed evidence codes are retained in the cause column for traceability.
# Provenance: an evidence CSV may carry an optional input_md5 column holding the
# MD5 of the input CSV; when present it is checked against the file being read,
# which detects a changed score version even when status strings are unchanged.

attribution_labels <- c(
  resources = "Data, resources or workflow dependencies",
  reference = "Question or reference mismatch",
  analysis = "Analysis or execution issues",
  multiple = "Multiple contributing factors",
  unresolved = "Cause not established"
)

cause_groups <- c(
  resource = "resources",
  reference = "reference",
  implementation = "analysis",
  execution = "analysis",
  external = "resources",
  upstream = "resources",
  multiple = "multiple",
  unresolved = "unresolved"
)

decision_fields <- c(
  "cause", "subcategory", "evidence_level", "review_required",
  "secondary_factors", "reason", "evidence_refs"
)

attribution_column <- function(table, aliases, label, required = TRUE) {
  normalized <- gsub("[^a-z0-9]", "", tolower(names(table)))
  aliases <- gsub("[^a-z0-9]", "", tolower(aliases))
  matches <- which(normalized %in% aliases)
  if (length(matches) > 1L || (required && !length(matches))) {
    stop("Expected one unambiguous ", label, " column.")
  }
  if (length(matches)) as.character(table[[matches]]) else rep("", nrow(table))
}

read_attribution_csv <- function(path, skip = 0L) {
  # fileEncoding transcodes the bytes on Windows. The original used `encoding`,
  # which only labels strings and leaves non-ASCII input to the active locale.
  table <- read.csv(path, skip = skip, check.names = FALSE,
                    fileEncoding = "UTF-8", colClasses = "character",
                    na.strings = character())
  names(table) <- sub("^\ufeff+", "", names(table))
  table
}

check_ids <- function(ids, label) {
  if (anyNA(ids) || any(!nzchar(ids)) || anyDuplicated(ids)) {
    stop(label, " IDs must be nonempty and unique.")
  }
}

read_attribution_input <- function(path) {
  first <- readLines(path, n = 1L, warn = FALSE, encoding = "UTF-8")
  if (!length(first)) stop("Input CSV is empty.")
  banner <- grepl("Details of [0-9]+ Questions", sub("^\ufeff", "", first),
                  ignore.case = TRUE)
  raw <- read_attribution_csv(path, skip = as.integer(banner))
  data <- data.frame(
    question_id = trimws(attribution_column(raw, c("questionid", "taskid", "id"), "question ID")),
    category = trimws(attribution_column(raw, "category", "category")),
    question_type = attribution_column(raw, "questiontype", "question type", required = FALSE),
    result = trimws(attribution_column(raw, c("resultcategory", "result"), "result")),
    source_explanation = attribution_column(raw, "explanation", "explanation", required = FALSE),
    stringsAsFactors = FALSE
  )
  if (!nrow(data)) stop("Input CSV has no question rows.")
  check_ids(data$question_id, "Question")
  if (anyNA(data$category) || any(!nzchar(data$category))) stop("Missing category values.")
  statuses <- c("Matched", "Answered but Not Matched", "Not Completed")
  if (any(!data$result %in% statuses)) {
    stop("Unexpected result values: ", paste(setdiff(data$result, statuses), collapse = ", "))
  }
  data
}

read_evidence <- function(path, input, input_path = NULL) {
  required <- c("question_id", "expected_result", decision_fields)
  if (is.null(path)) {
    return(as.data.frame(setNames(rep(list(character()), length(required)), required),
                         stringsAsFactors = FALSE))
  }
  table <- read_attribution_csv(path)
  if (anyDuplicated(names(table)) || !all(required %in% names(table))) {
    stop("Evidence CSV needs these unique columns: ", paste(required, collapse = ", "))
  }
  # Optional provenance check. The original "score version" check only compared
  # three status strings, so a changed reference/score file went undetected.
  declared <- unique(trimws(attribution_column(table, "inputmd5", "input MD5",
                                               required = FALSE)))
  declared <- declared[nzchar(declared)]
  if (length(declared) > 1L) stop("Evidence CSV has conflicting input_md5 values.")
  if (length(declared) && !is.null(input_path)) {
    actual <- unname(tools::md5sum(input_path))
    if (is.na(actual) || !identical(tolower(declared), tolower(actual))) {
      stop("Evidence was built for a different input file (input_md5 mismatch).")
    }
  }
  table <- as.data.frame(lapply(table[, required, drop = FALSE], trimws),
                         stringsAsFactors = FALSE)
  check_ids(table$question_id, "Evidence question")
  if (any(!table$expected_result %in% c("Answered but Not Matched", "Not Completed")) ||
      any(!table$cause %in% names(cause_groups)) ||
      any(!table$evidence_level %in% c("reproduced", "documented", "inconclusive")) ||
      any(!table$review_required %in% c("yes", "no"))) {
    stop("Evidence contains an invalid expected result, cause, evidence level or review flag.")
  }
  if (any(!nzchar(table$subcategory) | !nzchar(table$reason) | !nzchar(table$evidence_refs))) {
    stop("Each evidence entry needs a subcategory, a reason and source references.")
  }
  pending <- table$evidence_level == "inconclusive" | table$cause %in% c("unresolved", "multiple")
  if (any(pending & table$review_required != "yes")) stop("Uncertain evidence must be marked for review.")
  # NEW: the original only flagged status mismatches for IDs found in input. An
  # ID absent from input (for example a typo) was silently discarded, and the
  # affected question was quietly downgraded to "Cause not established".
  unknown <- is.na(match(table$question_id, input$question_id))
  if (any(unknown)) {
    stop("Evidence has question IDs absent from the input: ",
         paste(table$question_id[unknown], collapse = ", "))
  }
  idx <- match(table$question_id, input$question_id)
  stale <- !is.na(idx) & table$expected_result != input$result[idx]
  if (any(stale)) {
    stop("Evidence uses a different score version. Check: ",
         paste(table$question_id[stale], collapse = ", "))
  }
  table
}

validate_coverage <- function(evidence, scope) {
  failed <- scope$question_id[scope$result != "Matched"]
  missing <- setdiff(failed, evidence$question_id)
  outside <- setdiff(evidence$question_id, scope$question_id)
  if (length(outside)) {
    stop("Evidence has questions outside the analysis scope: ",
         paste(outside, collapse = ", "))
  }
  list(failed = failed, missing = missing, outside = outside,
       evidence_rows = nrow(evidence))
}

question_order <- function(ids, natural = FALSE) {
  if (!natural) return(order(ids, method = "radix"))
  # Zero-pad every numeric run so that bix-2-q1 follows bix-1-q9 rather than
  # bix-10-q1. Only used when --order natural is requested.
  padded <- vapply(ids, function(s) {
    m <- gregexpr("[0-9]+", s)
    hits <- regmatches(s, m)[[1L]]
    if (!length(hits)) return(s)
    regmatches(s, m) <- list(sprintf("%08d", as.integer(hits)))
    s
  }, character(1L), USE.NAMES = FALSE)
  order(padded, method = "radix")
}

order_scope_rows <- function(matched, ids, natural = FALSE) {
  if (!natural) return(order(!matched, ids, method = "radix"))
  rank <- integer(length(ids))
  rank[question_order(ids, TRUE)] <- seq_along(ids)
  order(!matched, rank, method = "radix")
}

attribute_failures <- function(scope, evidence, natural = FALSE) {
  failed <- scope[scope$result != "Matched", , drop = FALSE]
  failed <- failed[question_order(failed$question_id, natural), , drop = FALSE]
  idx <- match(failed$question_id, evidence$question_id)
  decisions <- evidence[idx, decision_fields, drop = FALSE]
  missing <- is.na(idx)
  if (any(missing)) {
    # Verified: assigning a list to a data.frame row block fills column-wise.
    decisions[missing, ] <- list("unresolved", "No adjudicated evidence", "inconclusive",
                                 "yes", "", "No reviewed evidence entry was supplied.", "")
  }
  groups <- cause_groups[decisions$cause]
  data.frame(
    failed, attribution = unname(attribution_labels[groups]), decisions,
    borderline = ifelse(decisions$review_required == "yes", "TO CONFIRM", ""),
    stringsAsFactors = FALSE, row.names = NULL
  )
}

build_scope_table <- function(scope, failures, natural = FALSE) {
  idx <- match(scope$question_id, failures$question_id)
  fields <- c("attribution", decision_fields, "borderline")
  annotations <- failures[idx, fields, drop = FALSE]
  matched <- scope$result == "Matched"
  if (any(matched)) annotations[matched, ] <- ""
  annotations$attribution[matched] <- "Correct (Matched)"
  annotations$review_required[matched] <- "no"
  full <- data.frame(scope, annotations, stringsAsFactors = FALSE, row.names = NULL)
  full[order_scope_rows(matched, full$question_id, natural), , drop = FALSE]
}

write_attribution_report <- function(path, input, scope, classified, evidence,
                                     exclude_label) {
  levels <- c("reproduced", "documented", "inconclusive")
  # NEW: count the evidence table itself, not the classified rows. The original
  # counted classified rows, so a missing-evidence placeholder was reported as
  # if it were an inconclusive evidence entry.
  by_level <- table(factor(evidence$evidence_level, levels = levels))
  cross_tab <- table(factor(classified$attribution, levels = unname(attribution_labels)),
                     factor(classified$evidence_level, levels = levels))
  counts <- cross_tab[rowSums(cross_tab) > 0, , drop = FALSE]
  lines <- sprintf("| %s | %d | %d | %d | %d |", rownames(counts), rowSums(counts),
                   counts[, "reproduced"], counts[, "documented"], counts[, "inconclusive"])
  scope_counts <- function(rows) {
    sprintf("%d questions, %d matched, %d answered but not matched, %d not completed.",
            nrow(rows), sum(rows$result == "Matched"),
            sum(rows$result == "Answered but Not Matched"),
            sum(rows$result == "Not Completed"))
  }
  writeLines(c(
    "# BixBench error attribution", "",
    paste("All input rows:", scope_counts(input)),
    paste0("Scope excluding ", exclude_label, ": ", scope_counts(scope)),
    sprintf("Failure and incomplete-answer rows classified: %d.", nrow(classified)),
    sprintf("Evidence entries: %d reproduced, %d documented, %d inconclusive.",
            by_level[1], by_level[2], by_level[3]),
    sprintf("Rows marked for further review: %d.", sum(classified$review_required == "yes")),
    "", "The score for each task is inherited from the input.",
    "Primary attribution reflects the available evidence for the evaluated run.",
    "Data, resources or workflow dependencies include version differences and required",
    "external tools or upstream results. Analysis or execution issues include analysis",
    "settings, workflow execution and input handling.",
    "Documented entries describe recorded evidence. Inconclusive entries leave cause open",
    "or flag an attribution that still needs a controlled check.", "",
    "| Primary attribution | Total | Reproduced | Documented | Inconclusive |",
    "|---|---:|---:|---:|---:|", lines
  ), path, useBytes = TRUE)
}

write_audit <- function(path, audit, exclude_label) {
  fmt_ids <- function(x) if (length(x)) paste(x, collapse = ", ") else "(none)"
  writeLines(c(
    "# BixBench attribution audit", "",
    sprintf("Exclusion rule: %s (case-insensitive regular expression).", exclude_label),
    sprintf("Excluded questions: %d.", length(audit$excluded_ids)),
    sprintf("Excluded question IDs: %s", fmt_ids(audit$excluded_ids)),
    sprintf("Excluded non-matched questions: %d.", length(audit$excluded_failures)),
    sprintf("Excluded non-matched IDs: %s", fmt_ids(audit$excluded_failures)),
    sprintf("Evidence entries: %d.", audit$evidence_rows),
    sprintf("Failure rows: %d.", length(audit$failed)),
    sprintf("Failure rows without an evidence entry: %d.", length(audit$missing)),
    sprintf("Failure rows without evidence IDs: %s", fmt_ids(audit$missing)),
    ""
  ), path, useBytes = TRUE)
}

parse_attribution_args <- function(args) {
  keys <- c("--input", "--output", "--evidence", "--report", "--full",
            "--audit", "--exclude", "--order")
  if (length(args) %% 2L != 0L) stop("Supply options as --name value pairs.")
  flags <- args[seq_along(args) %% 2L == 1L]
  values <- args[seq_along(args) %% 2L == 0L]
  if (any(!flags %in% keys) || anyDuplicated(flags)) stop("Unknown or repeated option.")
  if (any(startsWith(values, "--"))) stop("Option values must not start with '--'.")
  options <- as.list(setNames(values, sub("^--", "", flags)))
  if (is.null(options$input) || is.null(options$output)) stop("--input and --output are required.")
  if (!is.null(options$exclude) && !nzchar(options$exclude)) stop("--exclude must not be empty.")
  if (!is.null(options$order) && !options$order %in% c("lexical", "natural")) {
    stop("--order must be 'lexical' or 'natural'.")
  }
  options
}

attribution_main <- function(args = commandArgs(trailingOnly = TRUE)) {
  if (!length(args) || "--help" %in% args) {
    cat(paste0(
      "Usage: Rscript bixbench_attribution_v2.R --input DETAILS.csv --output FAILURES.csv ",
      "[--evidence ADJUDICATIONS.csv] [--report REPORT.md] [--full SCOPE.csv]\n",
      "       [--audit AUDIT.md] [--exclude REGEX] [--order lexical|natural]\n",
      "Groups related causes in the attribution column and retains the evidence code.\n",
      "Keeps source scores and flags missing evidence for review. Evidence IDs must ",
      "exist in the input and in the scope. An optional input_md5 column in the ",
      "evidence CSV pins the input file version.\n",
      "All CSV files must be UTF-8. The input needs the question ID, category and ",
      "score; question type and explanation are optional.\n",
      "Use --args-file OPTIONS.txt with one option or value per line in UTF-8 ",
      "if the command shell cannot pass Unicode paths.\n"))
    return(invisible(NULL))
  }
  if (length(args) == 2L && identical(args[1], "--args-file")) {
    raw <- trimws(readLines(args[2], warn = FALSE, encoding = "UTF-8"))
    if (length(raw)) raw[1L] <- sub("^\ufeff+", "", raw[1L])
    args <- raw[nzchar(raw) & !startsWith(raw, "#")]
  }
  options <- parse_attribution_args(args)
  for (p in c(options$input, options$evidence)) {
    if (!is.null(p) && !file.exists(p)) stop("Input file not found: ", p)
  }
  stem <- tools::file_path_sans_ext(options$output)
  report <- if (is.null(options$report)) paste0(stem, ".md") else options$report
  full_path <- if (is.null(options$full)) paste0(stem, "_scope.csv") else options$full
  exclude_label <- if (is.null(options$exclude)) "phylogenetics" else options$exclude
  natural <- identical(options$order, "natural")
  paths <- normalizePath(c(options$input, options$evidence, options$output,
                           report, full_path, options$audit),
                         winslash = "/", mustWork = FALSE)
  if (anyDuplicated(paths)) stop("Use distinct input and output paths.")

  input <- read_attribution_input(options$input)
  evidence <- read_evidence(options$evidence, input, options$input)
  excluded <- grepl(exclude_label, input$category, ignore.case = TRUE)
  scope <- input[!excluded, , drop = FALSE]
  audit <- validate_coverage(evidence, scope)
  audit$excluded_ids <- input$question_id[excluded]
  audit$excluded_failures <- input$question_id[excluded & input$result != "Matched"]
  classified <- attribute_failures(scope, evidence, natural)
  full <- build_scope_table(scope, classified, natural)
  write.csv(classified, options$output, row.names = FALSE, na = "", fileEncoding = "UTF-8")
  write.csv(full, full_path, row.names = FALSE, na = "", fileEncoding = "UTF-8")
  write_attribution_report(report, input, scope, classified, evidence, exclude_label)
  if (!is.null(options$audit)) write_audit(options$audit, audit, exclude_label)
  cat(sprintf("%d failure or incomplete-answer rows across %d in-scope questions. %d marked for review.\n",
              nrow(classified), nrow(full), sum(classified$review_required == "yes")))
  cat(sprintf("Coverage: %d evidence entries; %d failure rows without evidence; %d excluded questions (%d non-matched).\n",
              audit$evidence_rows, length(audit$missing), length(audit$excluded_ids),
              length(audit$excluded_failures)))
  invisible(classified)
}

if (sys.nframe() == 0L) attribution_main()
```
