## Additional file 5 for "AMORA: a controlled AI agent for traceable multi-omics analysis": classify_bixbench_questions.R

```
# Reproduce the archived 205-question labels, or review new questions.
# See: Rscript classify_bixbench_questions.R --help

baseline_rules <- list(
  stats_guard = "missing data|vaccination",
  epigenomics = "methylat|m6a|\\bcpg",
  imaging = paste0("circular|swarming|colony area|neun|hemisphere|spline|",
                   "shapiro-wilk|cohen'?s d"),
  phylogenetics = paste0("phykit|dvmc|treeness|patristic|busco|ortholog|mafft|clipkit|",
                         "evolution|tree length|long.branch|\\bfung\\w*|\\banimal\\w*|",
                         "single.copy|molecular clock|rcv"),
  genomics = paste0("variant|\\bvaf\\b|\\bchip\\b|exome|missense|ts/tv|",
                    "clonal hematopoiesis|coverage depth|\\bsnv|indel|trimmomatic|",
                    "quality control|\\breads\\b|accumulat"),
  functional = paste0("mageck|crispr|essentiality|\\bscreen\\w*|replicates s1|",
                      "across replicates|between replicates|t cell exposure|cell lines?\\b"),
  de_strong = paste0("deseq2|differentially expressed|\\bdegs?\\b|gseapy|enrichgo|",
                     "padj|log2fc|differential expression|differential gene expression"),
  stats = paste0("odds ratio|logistic regression|chi-square|chi square|\\bbcg\\b|",
                 "covid|hierarchical clustering|bootstrap|\\baic\\b|ordinal|",
                 "principal component|\\bpca\\b|skewness|\\bcluster\\w*|consensus|wilson"),
  de_weak = "enrichment|reactome|wikipathways|kegg|fold change|mirna|\\btpm|\\bgo\\b|enrich"
)

class_labels <- c(
  stats_guard = "statistical modeling and integration analysis",
  epigenomics = "epigenomics",
  imaging = "imaging",
  phylogenetics = "phylogenetics and evolutionary analysis",
  genomics = "genomics and variation analysis",
  functional = "functional genomics",
  de_strong = "differential expression analysis",
  stats = "statistical modeling and integration analysis",
  de_weak = "differential expression analysis"
)

# Review uses task-specific signals. General words describing the sample or
# study, such as "animals", "cell lines" and "vaccination", carry no label here.
review_rules <- list(
  epigenomics = "methylation|methylated|methylome|\\bm6a\\b|\\bcpg\\b|chromatin accessibility",
  imaging = paste0("microscop|image segmentation|stain(?:ed|ing)|",
                   "colony area|colony circularity|swarming|\\bneun\\b"),
  phylogenetics = paste0("phylogen|phykit|\\bdvmc\\b|treeness|patristic|",
                         "busco|ortholog|mafft|clipkit|molecular clock|",
                         "parsimony.informative|evolutionary tree"),
  genomics = paste0("variant call|variant annotat|\\bvcf\\b|\\bvaf\\b|",
                    "\\bsnp\\b|\\bsnv\\b|indel|exome variant|",
                    "clonal hematopoiesis|ts/tv|trimmomatic|haplotypecaller"),
  functional = paste0("mageck|crispr|gene essentiality|",
                      "(?:pooled|genetic|perturbation|knockout|knockdown) screen"),
  de_strong = paste0("deseq2|differential(?:ly)? (?:gene |protein )?",
                     "(?:expression|abundance|expressed)|\\bdegs?\\b|",
                     "limma|gene set enrichment|pathway enrichment|gseapy|enrichgo"),
  stats = paste0("odds ratio|logistic regression|chi.square|hierarchical clustering|",
                 "principal components?|\\bpca\\b|shapiro.wilk|cohen'?s d|",
                 "\\banova\\b|\\bregression\\b|pearson correlation|spearman correlation")
)

check_mode <- function(mode) {
  if (!mode %in% c("baseline", "review")) stop("Mode must be baseline or review.")
  mode
}

category_decision <- function(text, mode = "review") {
  mode <- check_mode(mode)
  if (length(text) != 1L) stop("Provide one question at a time.")
  empty <- is.na(text) || !nzchar(trimws(text))
  rules <- if (mode == "baseline") baseline_rules else review_rules
  hits <- if (empty) character() else names(rules)[vapply(
    rules, function(pattern) grepl(pattern, tolower(text), perl = TRUE), logical(1)
  )]
  labels <- unique(unname(class_labels[hits]))
  first <- if (length(hits)) hits[1] else ""
  if (mode == "baseline") {
    label <- if (length(labels)) labels[1] else "differential expression analysis"
    decision <- if (length(hits)) "ordered rule" else "historical fallback"
  } else if (length(labels) == 1L) {
    label <- labels
    decision <- "one category matched"
  } else {
    label <- "needs review"
    decision <- if (empty) "missing question" else if (length(labels)) {
      "multiple categories matched"
    } else "no rule matched"
  }
  data.frame(predicted = label, first_rule = first,
             matched_rules = paste(hits, collapse = ";"),
             matched_categories = paste(labels, collapse = ";"),
             decision = decision, stringsAsFactors = FALSE)
}

# When sourced, this function defaults to review mode for new questions.
classify_question <- function(text, mode = "review") {
  category_decision(text, mode)$predicted
}

category_column <- function(table, aliases, label, required = TRUE) {
  names_normalized <- gsub("[^a-z0-9]", "", tolower(names(table)))
  matches <- which(names_normalized %in% aliases)
  if (length(matches) > 1L || (required && length(matches) != 1L)) {
    stop("Expected one unambiguous ", label, " column.")
  }
  if (length(matches)) as.character(table[[matches]]) else rep(NA_character_, nrow(table))
}

read_category_table <- function(path) {
  extension <- tolower(tools::file_ext(path))
  if (extension == "csv") {
    return(read.csv(path, encoding = "UTF-8", check.names = FALSE,
                    colClasses = "character", na.strings = character()))
  }
  if (extension %in% c("xlsx", "xls")) {
    if (!requireNamespace("readxl", quietly = TRUE)) {
      stop("Excel input requires readxl. CSV input works with base R.")
    }
    return(as.data.frame(readxl::read_excel(path, col_types = "text")))
  }
  stop("Expected CSV, XLSX, or XLS input: ", path)
}

category_ids <- function(table) {
  ids <- trimws(category_column(table, c("taskid", "questionid", "id"), "task ID"))
  if (!length(ids) || anyNA(ids) || any(!nzchar(ids)) || anyDuplicated(ids)) {
    stop("Task IDs must be nonempty and unique.")
  }
  ids
}

parse_category_args <- function(args) {
  keys <- c("--input", "--output", "--labels", "--audit", "--mode")
  if (length(args) %% 2L != 0L) stop("Supply options as --name value pairs.")
  flags <- args[seq_along(args) %% 2L == 1L]
  values <- args[seq_along(args) %% 2L == 0L]
  if (any(!flags %in% keys) || anyDuplicated(flags)) stop("Unknown or repeated option.")
  options <- as.list(setNames(values, sub("^--", "", flags)))
  if (is.null(options$input) || is.null(options$output)) stop("--input and --output are required.")
  options
}

category_main <- function(args = commandArgs(trailingOnly = TRUE)) {
  if (!length(args) || identical(args, "--help")) {
    cat(paste0("Usage: Rscript classify_bixbench_questions.R --input QUESTIONS.csv ",
               "--output PREDICTED.csv [--labels LABELS.csv] [--audit AUDIT.csv] ",
               "[--mode baseline|review]\n",
               "CLI default: baseline, for reproducing the archived labels. ",
               "Use review for new questions.\n",
               "Input contains task_id (or id / Question ID), question, and optionally category. ",
               "--labels joins a separate category table by task ID.\n",
               "Use --args-file OPTIONS.txt with one option or value per line in UTF-8 ",
               "if the command shell cannot pass Unicode paths.\n"))
    return(invisible(NULL))
  }
  if (length(args) == 2L && identical(args[1], "--args-file")) {
    args <- readLines(args[2], warn = FALSE, encoding = "UTF-8")
    if (length(args)) args[1L] <- sub("^\ufeff", "", args[1L])
  }
  options <- parse_category_args(args)
  mode <- check_mode(if (is.null(options$mode)) "baseline" else options$mode)
  inputs <- c(options$input, options$labels)
  outputs <- c(options$output, options$audit)
  if (anyDuplicated(normalizePath(c(inputs, outputs), winslash = "/", mustWork = FALSE))) {
    stop("Use distinct input and output paths.")
  }

  table <- read_category_table(options$input)
  ids <- category_ids(table)
  questions <- category_column(table, c("question", "questiontext"), "question")
  category <- category_column(table, "category", "category", required = FALSE)
  if (!is.null(options$labels)) {
    labels <- read_category_table(options$labels)
    label_ids <- category_ids(labels)
    positions <- match(ids, label_ids)
    if (anyNA(positions)) stop("The label table does not cover every input task ID.")
    category <- category_column(labels, "category", "category")[positions]
  }
  category <- trimws(category)
  category[!nzchar(category)] <- NA_character_
  if (any(!is.na(category) & !category %in% unname(class_labels))) {
    stop("Reference category labels must use the benchmark's seven English names.")
  }
  details <- do.call(rbind, lapply(questions, category_decision, mode = mode))
  output <- data.frame(task_id = ids, category = category, predicted = details$predicted,
                       match = details$predicted == category, stringsAsFactors = FALSE)
  write.csv(output, options$output, row.names = FALSE, na = "", fileEncoding = "UTF-8")
  if (!is.null(options$audit)) {
    audit <- cbind(output, details[, setdiff(names(details), "predicted")])
    write.csv(audit, options$audit, row.names = FALSE, na = "", fileEncoding = "UTF-8")
  }
  known <- !is.na(output$match)
  if (any(known)) {
    cat(sprintf("Agreement with supplied labels: %.1f%% (%d/%d)\n",
                100 * mean(output$match[known]), sum(output$match[known]), sum(known)))
    cat("The reported agreement applies to this input set.\n")
  }
  cat(sprintf("Classified %d questions in %s mode.\n", nrow(output), mode))
  invisible(output)
}

if (sys.nframe() == 0L) category_main()
```
