## Additional file 5 for "AMORA: a controlled AI agent for traceable multi-omics analysis": Different_Computer_Answer_Build.py

```
# -*- coding: utf-8 -*-
"""Build the Supplementary Data4 different-computer workbook from 36 runs.

Keep Answers_Build.py and Grade_Answers.py alongside this script. Supply --out
explicitly to write an XLSX. Existing output files require --force. The
reference supplies only question IDs, categories and reference answers.
The archived workbook, if present, is used only for comparison.
"""
import argparse
import csv
from pathlib import Path

import openpyxl

from Answers_Build import (DIFFERENT_PCS, MODELS, TASK_COUNT, Run,
                           check_output, load_runs, task_key)
from Grade_Answers import OVERRIDES, grade, is_answer

HERE = Path(__file__).resolve().parent
ARCHIVE = HERE / "BixBench_3_Different_Computer_Answer.xlsx"
REFERENCE = HERE / "BixBench_3_Same_Configuration_Computer_Answer.xlsx"
BASELINE = Run("PC1", "DeepSeekv4-pro", 1)


# Plain-language reasons for the Cannot Answer sheet (editorial notes)
# ---------------------------------------------------------------------------
PLAIN_DEFAULT = ("No reviewed general solver matched this request: the workflow "
                 "is not implemented for this question/schema, so no answer was produced.")
PLAIN_EXTERNAL = ("Requires an external gene-set library (gseapy / Reactome-GO) or a "
                  "DESeq2 + lfc-shrinkage workflow that is not installed on the "
                  "workstation; the enrichment background is also unspecified.")
PLAIN_DENOMINATOR = ("No reviewed local solver covers this workflow; the requested "
                     "percentage also does not define its denominator population.")
PLAIN_BY_METHOD = {
    'external_or_unmapped_pathway_enrichment': PLAIN_EXTERNAL,
}
PLAIN_BY_TASK = {
    # denominator-population note
    'bix-12-q2': PLAIN_DENOMINATOR,
    'bix-12-q3': PLAIN_DENOMINATOR,
    'bix-12-q4': PLAIN_DENOMINATOR,
    'bix-45-q6': PLAIN_DENOMINATOR,
    'bix-57-q1': PLAIN_DENOMINATOR,
    'bix-58-q1': PLAIN_DENOMINATOR,
    # task-specific notes
    'bix-1-q2': ("The named GO term ('neutrophil activation') was not retained after "
                 "question-directed term selection and simplification, so no value "
                 "could be reported."),
    'bix-7-q1': ("Question under-specified: the comparison model/test and which "
                 "control cohort (children, parents, or pooled) to use were not stated."),
    'bix-24-q2': ("The requested final value depends on a downstream method/extraction "
                  "rule that was not completed; only intermediate results were preserved."),
    'bix-31-q2': ("Analysis conflicts with the question as written: the design is not "
                  "traceable to the request and a required gene is annotated differently "
                  "in the supplied metadata."),
    'bix-43-q3': ("The supported part of the task failed before producing a reusable "
                  "result (NumPy float conversion error on missing values)."),
}


def plain_reason(tid, method):
    if tid in PLAIN_BY_TASK:
        return PLAIN_BY_TASK[tid]
    return PLAIN_BY_METHOD.get((method or '').strip(), PLAIN_DEFAULT)


# ---------------------------------------------------------------------------
def reference_rows(path):
    if path.suffix.lower() in (".xlsx", ".xlsm"):
        wb = openpyxl.load_workbook(path, read_only=True, data_only=True)
        try:
            ws = wb["Sheet1"] if "Sheet1" in wb.sheetnames else wb.worksheets[0]
            yield from ws.iter_rows(min_row=2, max_col=3, values_only=True)
        finally:
            wb.close()
    else:
        with path.open(encoding="utf-8-sig", newline="") as fh:
            reader = csv.DictReader(fh)
            names = {name.strip().lower().replace(" ", "_"): name for name in reader.fieldnames or []}
            id_col = names.get("question_id") or names.get("task_id") or names.get("id")
            ref_col = names.get("reference_answer") or names.get("reference") or names.get("answer")
            if not id_col or not ref_col:
                raise ValueError("Reference CSV needs Question ID and Reference answer columns")
            for row in reader:
                yield row[id_col], row.get(names.get("category", ""), ""), row[ref_col]


def load_ref(path):
    refs = {}
    for raw_id, category, answer in reference_rows(Path(path)):
        if raw_id is None and category is None and answer is None:
            continue
        tid = str(raw_id or "").strip()
        task_key(tid)
        if tid in refs:
            raise ValueError(f"Duplicate reference ID: {tid}")
        if answer is None or not str(answer).strip():
            raise ValueError(f"Missing reference answer for {tid}")
        refs[tid] = (str(category or ""), str(answer))
    if len(refs) != TASK_COUNT:
        raise ValueError(f"Expected {TASK_COUNT} reference IDs, found {len(refs)}")
    return refs


def verdict(ref_answer, answer, tid):
    if not is_answer(answer):
        return None
    if tid in OVERRIDES:
        return OVERRIDES[tid]
    return grade(ref_answer, answer)[0]


def build_workbook(args):
    refs = load_ref(args.ref)
    ids = sorted(refs, key=task_key)
    runs = load_runs(args.root, DIFFERENT_PCS, set(ids),
                     fields=("answer", "status", "method", "limitations"))
    wb = openpyxl.Workbook()
    ws = wb.active
    ws.title = "Summary"
    ws.column_dimensions["A"].width = 16.53515625
    ws.append(["Computer", "Model", "Run", "Correct", "Answered", "Unanswered", "Total tasks"])
    groups = {True: [], False: [], None: []}
    for run, rows in runs.items():
        results = [verdict(refs[tid][1], rows[tid]["answer"], tid) for tid in ids]
        unanswered = results.count(None)
        ws.append([run.pc, MODELS[run.model][1], run.version, results.count(True),
                   len(ids) - unanswered, unanswered, len(ids)])
        # The archive groups questions by the first PC1 DeepSeek run only.
        # Each column below still uses its own run's answer, including blanks.
        if run == BASELINE:
            for tid, result in zip(ids, results):
                groups[result].append(tid)

    header = ["Question ID", "Category", "Reference answer"] + [run.label for run in runs]
    for title, outcome, width in (("Correct Answers", True, 27.53515625),
                                  ("Incorrect Answers", False, 18.0)):
        ws = wb.create_sheet(title)
        ws.column_dimensions["A"].width = width
        ws.append(header)
        for tid in groups[outcome]:
            ws.append([tid, *refs[tid]] + [rows[tid]["answer"] or None for rows in runs.values()])

    ws = wb.create_sheet("Cannot Answer")
    ws.column_dimensions["A"].width = 21.53515625
    ws.append(["Question ID", "Category", "PC1 status", "PC2 status", "PC3 status",
               "Reason, in plain terms (same for all three)",
               "PC1 - reason as recorded in its result file",
               "PC2 - reason as recorded in its result file",
               "PC3 - reason as recorded in its result file"])
    for tid in groups[None]:
        records = [runs[Run(pc, BASELINE.model, 1)][tid] for pc in DIFFERENT_PCS]
        statuses = [r["status"] for r in records]
        recorded = ["[{}] {}".format(r["method"], r["limitations"]) for r in records]
        ws.append([tid, refs[tid][0], *statuses, plain_reason(tid, records[0]["method"]), *recorded])
    return wb, (len(groups[True]), len(groups[False]), len(groups[None]))


def compare(wb, reference_path):
    """Cell-by-cell comparison against an existing workbook."""
    wb2 = openpyxl.load_workbook(reference_path, data_only=True)
    if wb.sheetnames != wb2.sheetnames:
        print("VERIFY: sheet names differ: %s vs %s" % (wb.sheetnames, wb2.sheetnames))
        wb2.close()
        return False
    total = diff = 0
    examples = []
    for name in wb.sheetnames:
        a, b = wb[name], wb2[name]
        nr = max(a.max_row, b.max_row)
        nc = max(a.max_column, b.max_column)
        for r in range(1, nr + 1):
            for c in range(1, nc + 1):
                total += 1
                va, vb = a.cell(r, c).value, b.cell(r, c).value
                if va != vb:
                    diff += 1
                    if len(examples) < 5:
                        examples.append((name, a.cell(r, c).coordinate,
                                         repr(va)[:70], repr(vb)[:70]))
    wb2.close()
    print("VERIFY: %d/%d cells identical, %d differences" % (total - diff, total, diff))
    for e in examples:
        print("   %s!%s  got=%s  ref=%s" % e)
    return diff == 0


def main():
    parser = argparse.ArgumentParser(description=__doc__)
    parser.add_argument("--root", type=Path, default=HERE.parent)
    parser.add_argument("--ref", type=Path, default=REFERENCE)
    parser.add_argument("--out", type=Path, required=True, help="Destination XLSX")
    parser.add_argument("--force", action="store_true", help="Allow replacing an existing output")
    parser.add_argument("--summary-mode", choices=["computed"], default="computed",
                        help="Only computed per-run counts are supported")
    parser.add_argument("--no-verify", action="store_true", help="Skip comparison with the archive")
    args = parser.parse_args()
    try:
        check_output(args.out, ".xlsx", args.force, [args.ref])
        wb, counts = build_workbook(args)
        if not args.no_verify and ARCHIVE.is_file():
            compare(wb, ARCHIVE)
        with args.out.open("wb" if args.force else "xb") as fh:
            wb.save(fh)
    except (OSError, ValueError, csv.Error) as exc:
        parser.error(str(exc))
    print(f"Saved {wb['Summary'].max_row - 1} runs and {sum(counts)} tasks to {args.out}")
    print("PC1 DeepSeek run 1: correct %d, wrong %d, unanswered %d" % counts)


if __name__ == "__main__":
    main()
```
