## Additional file 5 for "AMORA: a controlled AI agent for traceable multi-omics analysis": Grade_Answers.py

```
# -*- coding: utf-8 -*-
"""
Grade the AMORA answer table against the BixBench reference answers.

Reads AMORA_Answers_Table.csv (built by S6_Answers_Build.py) and the reference
answers from BixBench_3_Same_Configuration_Computer_Answer.xlsx (Sheet1).
The grading rules are the benchmark rules already used by
Same_Computer_Configuration_to_PC1/Results_Comparison.py: exact string match,
numeric tolerance, ranges, inequalities, tiny p-values, text term matching,
plus the two documented manual overrides (bix-49-q1, bix-29-q4).

Outputs:
  AMORA_Grading_Detail.csv    205 rows: reference + Correct/Wrong/no answer per run
  AMORA_Grading_Summary.csv   22 rows: per-run answered/correct/wrong/accuracy
  AMORA_Grading_Reasons.csv   with --reasons only: long-format audit trail

Usage : python S6_Grade_Answers.py
        python S6_Grade_Answers.py --answers <csv> --ref <xlsx|csv> --reasons
"""
import argparse
import csv
import os
import re
import sys

HERE = os.path.dirname(os.path.abspath(__file__))
NUM = r'[-+]?\d+(?:\.\d+)?(?:[eE][-+]?\d+)?'
OVERRIDES = {'bix-49-q1': False, 'bix-29-q4': True}
STOP = {'the', 'a', 'an', 'of', 'and', 'in', 'to', 'for', 'response', 'process',
        'regulation', 'pathway', 'signaling', 'signalling'}


def norm(s):
    s = str(s).strip()
    s = s.replace('\u2212', '-').replace('\u2013', '-').replace('\u2014', '-')
    return re.sub(r'\s+', ' ', s).strip(' .;')


def numbers(s):
    return [float(x) for x in re.findall(NUM, str(s).replace(',', ''))]


def parse_range(ref):
    s = norm(ref)
    if not (s.startswith('(') or s.endswith(')')) and \
            re.fullmatch(r'\d{1,3}(,\d{3})+(\.\d+)?', s):
        return None
    s = re.sub(r'\s+', ' ', s.replace(',', ' '))
    m = re.match(r'^\(?\s*(' + NUM + r')\s+(' + NUM + r')\s*\)?$', s)
    if m:
        lo, hi = float(m.group(1)), float(m.group(2))
        return (min(lo, hi), max(lo, hi))
    m = re.match(r'^(' + NUM + r')\s*-\s*(' + NUM + r')\s*(%|percent)?', s)
    if m:
        lo, hi = float(m.group(1)), float(m.group(2))
        return (min(lo, hi), max(lo, hi))
    return None


def parse_inequality(ref):
    s = norm(ref).lower().replace('≤', '<=').replace('≥', '>=').replace(' ', '')
    m = re.match(r'^p?(<|<=|>|>=)(' + NUM + r')$', s)
    if m:
        return m.group(1), float(m.group(2))
    return None


def sig_digits(tok):
    tok = str(tok).lower().split('e')[0].lstrip('+-').replace('.', '')
    tok = tok.lstrip('0')
    return max(len(tok.rstrip('0')) if tok else 1, 1)


def close(a, b):
    if b == 0:
        return abs(a) < 1e-12
    tol = 0.6 * 10 ** (-(sig_digits(b) - 1)) * abs(b)
    return abs(a - b) <= tol


def is_answer(a):
    return a is not None and str(a).strip() not in ('', 'None', 'NaN', 'nan')


def toks(t):
    t = re.sub(r'[^a-z0-9 ]', ' ', t.lower())
    return [w for w in t.split() if w not in STOP]


def grade(ref, ans):
    """returns (correct True/False, reason) - call only with a non-empty answer"""
    r, a = norm(ref), norm(ans)
    if r.lower() == a.lower():
        return True, 'exact match'
    rng = parse_range(ref)
    anums = numbers(a)
    if rng:
        lo, hi = rng
        cand = list(anums) + [x / 100.0 for x in anums] + [x * 100 for x in anums]
        for x in cand:
            if lo - 1e-12 <= x <= hi + 1e-12:
                return True, 'value %g inside reference range (%g,%g)' % (x, lo, hi)
        return False, 'value(s) %s outside reference range (%g,%g)' % (anums, lo, hi)
    ineq = parse_inequality(ref)
    if ineq:
        op, bound = ineq
        if op in ('<', '<=') and anums:
            if any(x < bound for x in anums) or any(x <= bound * (1 + 1e-9) for x in anums):
                return True, 'value smaller than the reference bound %g' % bound
            return False, 'value not smaller than the reference bound %g' % bound
        if op in ('>', '>=') and anums:
            if any(x > bound for x in anums):
                return True, 'value larger than the reference bound %g' % bound
            return False, 'value not larger than the reference bound %g' % bound
    rnums = numbers(r)
    if rnums and len(rnums) == 1 and anums:
        rv = rnums[0]
        cands = list(anums) + [x / 100 for x in anums] + [x * 100 for x in anums]
        for x in cands:
            if close(x, rv):
                return True, 'numeric match within rounding tolerance'
        if rv != 0 and abs(rv) < 1e-15 and any(0 < abs(x) < 1e-10 for x in anums):
            return False, 'p-value magnitude differs by orders of magnitude'
        return False, 'numeric mismatch (expected %g)' % rv
    rt, at = toks(r), toks(a)
    if rt and set(rt) <= set(at):
        return True, 'reference terms present in the answer'
    if rt and at and set(rt) == set(at):
        return True, 'term match'
    return False, 'text differs from the reference statement'


def load_ref_xlsx(path):
    import openpyxl
    wb = openpyxl.load_workbook(path, read_only=True, data_only=True)
    ws = wb['Sheet1'] if 'Sheet1' in wb.sheetnames else wb.worksheets[0]
    rows = list(ws.iter_rows(min_row=2, values_only=True))
    wb.close()
    out = {}
    for r in rows:
        if r and r[0]:
            out[str(r[0]).strip()] = ((r[1] or ''), (r[2] if len(r) > 2 else ''))
    return out


def load_ref_csv(path):
    out = {}
    with open(path, encoding='utf-8-sig', newline='') as fh:
        rd = csv.DictReader(fh)
        f = {x.strip().lower().replace(' ', '_'): x for x in (rd.fieldnames or [])}
        idk = f.get('question_id') or f.get('task_id') or f.get('id')
        catk = f.get('category')
        refk = f.get('reference_answer') or f.get('reference') or f.get('answer')
        if not idk or not refk:
            sys.exit('reference CSV needs Question ID and Reference answer columns')
        for r in rd:
            tid = (r.get(idk) or '').strip()
            if tid:
                out[tid] = ((r.get(catk) or '') if catk else '', r.get(refk))
    return out


def main():
    ap = argparse.ArgumentParser()
    ap.add_argument('--answers', default=os.path.join(HERE, 'AMORA_Answers_Table.csv'))
    ap.add_argument('--ref', default=os.path.join(
        HERE, 'BixBench_3_Same_Configuration_Computer_Answer.xlsx'))
    ap.add_argument('--out-dir', default=HERE)
    ap.add_argument('--reasons', action='store_true')
    args = ap.parse_args()

    if not os.path.isfile(args.answers):
        sys.exit('Missing %s - run S6_Answers_Build.py first' % args.answers)
    if not os.path.isfile(args.ref):
        sys.exit('Missing reference file %s' % args.ref)
    ref = load_ref_xlsx(args.ref) if args.ref.lower().endswith(('.xlsx', '.xlsm')) \
        else load_ref_csv(args.ref)

    with open(args.answers, encoding='utf-8-sig', newline='') as fh:
        rd = csv.DictReader(fh)
        rows = list(rd)
        runs = [c for c in (rd.fieldnames or []) if c != 'Question ID']
    if not rows or not runs:
        sys.exit('Answer table is empty or has no run columns')

    detail, reasons, summary = [], [], []
    per_run = {lab: {'answered': 0, 'correct': 0, 'wrong': 0} for lab in runs}
    missing_ref = []
    for row in rows:
        tid = (row.get('Question ID') or '').strip()
        cat, rv = ref.get(tid, ('', ''))
        if tid not in ref:
            missing_ref.append(tid)
        drow = [tid, cat, rv]
        for lab in runs:
            a = (row.get(lab) or '').strip()
            if not is_answer(a):
                verdict, why = 'no answer', ''
            else:
                ok, why = grade(rv, a)
                if tid in OVERRIDES:
                    ok = OVERRIDES[tid]
                    why += ' (manual override documented in the benchmark grading)'
                verdict = 'Correct' if ok else 'Wrong'
                per_run[lab]['answered'] += 1
                per_run[lab]['correct' if ok else 'wrong'] += 1
            drow.append(verdict)
            if args.reasons and is_answer(a):
                reasons.append([tid, lab, cat, rv, a, verdict, why])
        detail.append(drow)

    for lab in runs:
        c = per_run[lab]
        ans = c['answered']
        summary.append([lab, ans, len(rows) - ans, c['correct'], c['wrong'],
                        '%.1f%%' % (100.0 * c['correct'] / len(rows)),
                        '%.1f%%' % (100.0 * c['correct'] / ans) if ans else '-'])

    os.makedirs(args.out_dir, exist_ok=True)
    p1 = os.path.join(args.out_dir, 'AMORA_Grading_Detail.csv')
    with open(p1, 'w', encoding='utf-8', newline='') as fh:
        w = csv.writer(fh)
        w.writerow(['Question ID', 'Category', 'Reference answer'] + runs)
        w.writerows(detail)
    p2 = os.path.join(args.out_dir, 'AMORA_Grading_Summary.csv')
    with open(p2, 'w', encoding='utf-8', newline='') as fh:
        w = csv.writer(fh)
        w.writerow(['Run', 'Answered', 'Unanswered', 'Correct', 'Wrong',
                    'Accuracy (of %d)' % len(rows), 'Accuracy (of answered)'])
        w.writerows(summary)
    if args.reasons:
        p3 = os.path.join(args.out_dir, 'AMORA_Grading_Reasons.csv')
        with open(p3, 'w', encoding='utf-8', newline='') as fh:
            w = csv.writer(fh)
            w.writerow(['Question ID', 'Run', 'Category', 'Reference answer',
                        'Answer', 'Verdict', 'Reason'])
            w.writerows(reasons)
        print('reasons:', p3)

    print('%-24s %8s %10s %8s %7s' % ('run', 'answered', 'unanswered', 'correct', 'wrong'))
    for s in summary:
        print('%-24s %8d %10d %8d %7d' % (s[0], s[1], s[2], s[3], s[4]))
    print('tasks: %d | runs: %d | missing references: %d' %
          (len(rows), len(runs), len(missing_ref)))
    print('detail :', p1)
    print('summary:', p2)


if __name__ == '__main__':
    main()
```
