## Additional file 6 for "AMORA: a controlled AI agent for traceable multi-omics analysis": File_Introduction.txt

Additional file 6
Direct execution in Codex across three workstations on BixBench

1. Package contents

  GPT Results/BixBench_GPT_Answers.xlsx
  File_Introduction.txt

The workbook contains nine runs of direct execution in Codex. Each of
three model versions was evaluated once on each of PC1, PC2 and PC3.
The model labels below match the workbook. Additional file 5 describes
the corresponding experiments within AMORA.

2. Workbook structure

The five worksheets refer to the same 205 BixBench questions. Sheet
dimensions include the header row.

  Summary (10 x 8) lists each model and workstation, answered and
  unanswered counts, correct and incorrect counts, and two measures of
  accuracy.

  Category Statistics (25 x 9) gives seven category rows and one total
  row for each model. Each pair of workstation columns gives the numbers
  answered and correct, in that order.

  GPT-v5.6, GPT-v6 and GPT-6.3 (206 x 6 each) list the question ID,
  category, reference answer and recorded responses on PC1, PC2 and PC3.
  Match the rows by question ID when comparing models.

3. Full benchmark

The following counts and percentages are from Summary. The last two
columns give correct answers as a percentage of all 205 questions and
as a percentage of answered questions, respectively.

Model      PC    Answered  Unanswered  Correct  Incorrect  All 205  Among answered
GPT-v5.6   PC1        205           0       83        122   40.5%     40.5%
GPT-v5.6   PC2        205           0       81        124   39.5%     39.5%
GPT-v5.6   PC3        205           0       90        115   43.9%     43.9%
GPT-v6     PC1        134          71       78         56   38.0%     58.2%
GPT-v6     PC2        116          89       78         38   38.0%     67.2%
GPT-v6     PC3        205           0       90        115   43.9%     43.9%
GPT-6.3    PC1        205           0      104        101   50.7%     50.7%
GPT-6.3    PC2        205           0       92        113   44.9%     44.9%
GPT-6.3    PC3        205           0       92        113   44.9%     44.9%

4. Primary analysis of 154 questions

For each model and workstation, subtract the phylogenetics and evolutionary
analysis row (51 questions) from the Total row in Category Statistics.
The cells below give the number answered followed by the number correct.

Model                 PC1             PC2             PC3
GPT-v5.6            154 / 54        154 / 58        154 / 66
GPT-v6              107 / 59         89 / 58        154 / 66
GPT-6.3             154 / 67        154 / 66        154 / 62

On PC1, GPT-6.3 recorded 67 correct answers out of 154 (43.5%). GPT-v6
recorded 59 correct answers out of 107 answered (55.1%) and GPT-v5.6
recorded 54 correct answers out of 154 answered (35.1%). The primary
comparison in Fig. 3 uses the GPT-v5.6 run on PC1.

5. Interpreting the counts

The workbook counts nonempty responses as answered. A response may
express uncertainty or state that a result cannot be determined. For
example, the GPT-6.3 PC1 column includes 26 entries reading "Cannot be
determined". These entries contribute to the workbook's answered count.
The GPT-v6 columns contain 71 empty responses on PC1 and 89 on PC2.

The GPT-v5.6 and GPT-v6 sheets contain identical PC3 response strings
for all 205 questions. This describes the stored columns only. The
workbook does not include the original execution logs or a separate
per-question scoring sheet.
