## Additional file 7 for "AMORA: a controlled AI agent for traceable multi-omics analysis": File_Introduction.txt

Additional file 7
Cross-workstation comparison of differential expression results for eight GEO datasets

1. Package contents
The workbook summarizes comparisons across PC1, PC2 and PC3. The script
and checksum manifest document how the summary was generated and checked.

  Results_Summary\
    Results_sum.xlsx        the cross-computer summary workbook
    Results_sum_build.py    rebuilds the workbook from the DEG exports
    SHA256SUMS.txt          26 checksums (24 external DEG exports plus the two
                            Results_Summary files listed above)
  File_Introduction.txt     this guide

Four files in total.

2. The eight analyses and the checksummed exports
Eight analyses were run on each of three computers (PC1, PC2, PC3):
  - five limma-style microarray datasets: GSE18842, GSE30784, GSE31210,
    GSE33356, GSE50081;
  - three raw-count datasets: GSE138202, GSE196006 and GSE10799.

SHA256SUMS.txt lists 24 DEG exports (eight per computer) plus
Results_Summary/Results_sum.xlsx and Results_Summary/Results_sum_build.py, in
"<hash>  <relpath>" format. PC1 and PC2 use full names
(GSE<accession>_limma_DEG.csv / GSE<accession>_Count_DEG.csv); PC3's five limma
files use short names (18842limmaDEG.csv, 30784limmaDEG.csv, 31210limmaDEG.csv,
33356limmaDEG.csv, 50081limmaDEG.csv) and its three count files use full names.
The delivered workbook and rebuild script use the DEG exports only.

3. Results_sum.xlsx
One sheet, Significant_Genes (9 rows x 13 columns: one header row and eight
analysis rows). Columns:
  A Analysis                          B Workflow (limma / count)
  C PC1 significant genes             D PC2 significant genes
  E PC3 significant genes             F Shared by all three
  G Genes not on all PCs              H Max delta pvalue (max-min)
  I Gene (max dP; first if tied)      J Max delta padj (max-min)
  K Gene (max dPadj; first if tied)   L Max delta log2fc (max-min)
  M Gene (max dL2FC; first if tied)

For each analysis a gene is significant when padj < 0.05. C/D/E are the sizes of
the three per-computer significant-gene sets, F is their three-way intersection,
and G lists genes missing on at least one computer. H/J/L are the largest
(max - min) difference of pvalue / padj / log2fc across PC1/PC2/PC3 over the
shared genes, with the corresponding gene ID in I/K/M (ties resolved by gene ID).
All text is Times New Roman; column widths are set by the build script.

4. Analysis inventory and cross-computer agreement
All eight analyses give identical significant-gene counts on the three computers,
and column G is empty on every row: the three gene sets coincide, so no gene is
missing on any computer. Table values are rounded to three significant figures;
full precision is stored in the workbook.

| Analysis  | Workflow | PC1 / PC2 / PC3 / shared | Max delta pvalue | Max delta padj | Max delta log2fc |
|-----------|----------|--------------------------|------------------|----------------|------------------|
| GSE18842  | limma    | 6144 / 6144 / 6144 / 6144 | 5.59e-16         | 1.95e-15       | 5.33e-15         |
| GSE30784  | limma    | 4987 / 4987 / 4987 / 4987 | 1.28e-16         | 5.34e-16       | 3.55e-15         |
| GSE31210  | limma    | 3941 / 3941 / 3941 / 3941 | 3.82e-16         | 1.08e-15       | 3.33e-15         |
| GSE33356  | limma    | 3556 / 3556 / 3556 / 3556 | 2.13e-16         | 3.43e-16       | 3.11e-15         |
| GSE50081  | limma    | 1995 / 1995 / 1995 / 1995 | 2.95e-16         | 9.23e-16       | 2.33e-15         |
| GSE138202 | count    | 9395 / 9395 / 9395 / 9395 | 6.29e-10         | 1.25e-09       | 5.25e-10         |
| GSE196006 | count    | 5305 / 5305 / 5305 / 5305 | 1.06e-09         | 2.29e-08       | 2.70e-10         |
| GSE10799  | count    |  696 /  696 /  696 /  696 | 1.17e-09         | 4.44e-06       | 1.81e-09         |

Across the five limma-style analyses, the largest differences in P values,
adjusted P values and log2 fold changes were 5.59e-16, 1.95e-15 and
5.33e-15, respectively. For the three count analyses the corresponding
maxima were 1.17e-09, 4.44e-06 and 1.81e-09. Columns I, K and M identify
the genes associated with the maxima. The comparisons cover significant
genes shared by the three computers.

5. Results_sum_build.py
Reads the 24 DEG exports from PC1/PC2/PC3 (SOURCE_ROOT is the parent of
Results_Summary) and writes the single-sheet workbook. It needs the full archive
at run time because the exports are not shipped in this compact package; it also
requires openpyxl and the Python standard library only.

Method. ANALYSES fixes the eight (GSE, workflow) pairs in workbook row order,
with GSE10799 last. find_pc_file() matches a "*deg.csv" whose name contains the
GSE digits, so both the full names and PC3's short names are accepted.
read_significant_genes() keeps rows with padj < PADJ_CUTOFF (0.05) and records
gene_id -> {pvalue, padj, log2fc}. max_diff() computes (max - min) across
PC1/PC2/PC3 over the genes shared by all three, with ties resolved by sorted
gene ID. excel_float() applies .15g to match the precision stored in the
workbook, and keep_blank_strings() post-processes the XLSX archive so blank
workbook. Options include --output and --author. The script requires
the original PC1, PC2 and PC3 export folders.

6. SHA256SUMS.txt
26 lines in "<hash>  <relpath>" format: eight DEG exports for PC1, eight for
PC2 and eight for PC3, followed by Results_Summary/Results_sum.xlsx and
Results_sum_build.py. The 24 external paths allow the delivered DEG tables to be
verified against the full archive; the two local entries verify this package's
workbook and script in place. File_Introduction.txt and the manifest itself are
not checksummed.
