## Additional file 7 for "AMORA: a controlled AI agent for traceable multi-omics analysis": Results_sum_build.py

```
# -*- coding: utf-8 -*-
# Reproduces Results_sum.xlsx exactly: one workbook, one sheet, no other
# outputs. All text is Times New Roman.
# Author: yilin
# Usage: python Results_sum_build.py [--output <xlsx path>] [--author <name>]
import argparse
import csv
import os
import sys
import zipfile

import openpyxl
from openpyxl.styles import Font
from openpyxl.worksheet.dimensions import ColumnDimension

HERE = os.path.dirname(os.path.abspath(__file__))
# This script lives in <Data8>\Results_Summary; its parent holds PC1/PC2/PC3.
SOURCE_ROOT = os.path.dirname(HERE)
DEFAULT_OUTPUT = os.path.join(HERE, "Results_sum.xlsx")

PCS = ["PC1", "PC2", "PC3"]
METRICS = ["pvalue", "padj", "log2fc"]
PADJ_CUTOFF = 0.05

FONT_NAME = "Times New Roman"
HEADER_FONT = Font(name=FONT_NAME, size=11, bold=True)
BODY_FONT = Font(name=FONT_NAME, size=11, bold=False)
DEFAULT_AUTHOR = "yilin"
# Excel stamps the local Office account into lastModifiedBy on save; kept only
# to match the final workbook byte-for-byte on static metadata (not content).
LAST_MODIFIED_BY = "NLG丶AZMoon"

# Row order matches the final workbook (GSE10799 last).
ANALYSES = [
    ("GSE18842", "limma"),
    ("GSE30784", "limma"),
    ("GSE31210", "limma"),
    ("GSE33356", "limma"),
    ("GSE50081", "limma"),
    ("GSE138202", "count"),
    ("GSE196006", "count"),
    ("GSE10799", "count"),
]

HEADERS = [
    "Analysis", "Workflow",
    "PC1 significant genes", "PC2 significant genes", "PC3 significant genes",
    "Shared by all three", "Genes not on all PCs",
    "Max delta pvalue (max-min)", "Gene (max dP; first if tied)",
    "Max delta padj (max-min)", "Gene (max dPadj; first if tied)",
    "Max delta log2fc (max-min)", "Gene (max dL2FC; first if tied)",
]
# C:F is stored as one merged column range in the final workbook.
WIDTHS = {"A": 14, "B": 10, "G": 20, "H": 22, "I": 20,
          "J": 22, "K": 20, "L": 22, "M": 20}
C_TO_F_WIDTH = 18


def find_pc_file(pc, gse):
    """Locate one DEG export; PC3 uses short names such as 18842limmaDEG.csv."""
    folder = os.path.join(SOURCE_ROOT, pc)
    digits = gse[3:]
    hits = [os.path.join(folder, fn) for fn in os.listdir(folder)
            if fn.lower().endswith("deg.csv") and digits in fn]
    if not hits:
        sys.exit("missing DEG export: {0}/{1}".format(pc, gse))
    return sorted(hits)[0]


def read_significant_genes(path):
    """{gene_id: {metric: float}} for rows with padj < PADJ_CUTOFF."""
    out = {}
    with open(path, newline="", encoding="utf-8-sig") as f:
        for row in csv.DictReader(f):
            gid = (row.get("gene_id") or "").strip()
            if not gid:
                continue
            vals = {m: float(row[m]) for m in METRICS}
            if vals["padj"] >= PADJ_CUTOFF:
                continue
            out[gid] = vals
    return out


def max_diff(data, common, metric):
    """Largest (max - min) across PC1/PC2/PC3; ties resolved by gene ID."""
    best, gene = 0.0, ""
    for g in sorted(common):
        v = [data[pc][g][metric] for pc in PCS]
        d = max(v) - min(v)
        if d > best:
            best, gene = d, g
    return best, gene


def excel_float(v):
    """Match the 15-significant-digit precision stored in the final workbook."""
    return float(format(v, ".15g"))


def keep_blank_strings(path):
    """Store the blank G-column cells as empty strings, as in the final file."""
    target = "xl/worksheets/sheet1.xml"
    tmp = path + ".tmp"
    with zipfile.ZipFile(path) as zin, zipfile.ZipFile(tmp, "w", zipfile.ZIP_DEFLATED) as zout:
        for item in zin.infolist():
            data = zin.read(item.filename)
            if item.filename == target:
                data = data.replace(b't="inlineStr"></c>',
                                    b't="inlineStr"><is><t></t></is></c>')
            zout.writestr(item, data)
    os.replace(tmp, path)


def build(output_path, author):
    rows = []
    for gse, wf in ANALYSES:
        data = {pc: read_significant_genes(find_pc_file(pc, gse)) for pc in PCS}
        sets = {pc: set(d) for pc, d in data.items()}
        common = set.intersection(*(sets[pc] for pc in PCS))
        best = {m: max_diff(data, common, m) for m in METRICS}
        not_shared = sorted(set.union(*(sets[pc] for pc in PCS)) - common)
        rows.append([
            gse, wf,
            len(sets["PC1"]), len(sets["PC2"]), len(sets["PC3"]),
            len(common),
            ", ".join(not_shared) if not_shared else "",
            excel_float(best["pvalue"][0]), best["pvalue"][1],
            excel_float(best["padj"][0]), best["padj"][1],
            excel_float(best["log2fc"][0]), best["log2fc"][1],
        ])

    wb = openpyxl.Workbook()
    wb.properties.creator = author
    wb.properties.lastModifiedBy = LAST_MODIFIED_BY
    ws = wb.active
    ws.title = "Significant_Genes"
    ws.append(HEADERS)
    for row in rows:
        ws.append(row)

    for col, w in WIDTHS.items():
        ws.column_dimensions[col].width = w
    ws.column_dimensions["C"] = ColumnDimension(
        ws, index="C", min=3, max=6, width=C_TO_F_WIDTH)
    for cell in ws[1]:
        cell.font = HEADER_FONT
    for row in ws.iter_rows(min_row=2):
        for cell in row:
            cell.font = BODY_FONT
    if wb._fonts:
        wb._fonts[0].name = FONT_NAME

    wb.save(output_path)
    keep_blank_strings(output_path)
    print("written: " + output_path)


def main():
    parser = argparse.ArgumentParser(
        description="Reproduce Results_sum.xlsx (single-sheet workbook, only output)")
    parser.add_argument("--output", default=DEFAULT_OUTPUT)
    parser.add_argument("--author", default=DEFAULT_AUTHOR)
    args = parser.parse_args()
    if not all(os.path.isdir(os.path.join(SOURCE_ROOT, pc)) for pc in PCS):
        sys.exit("source root does not contain PC1/PC2/PC3: " + SOURCE_ROOT)
    build(args.output, args.author)


if __name__ == "__main__":
    main()
```
